# Mechanosensing machinery in human bladder tumors is a myeloid program

**DOI:** 10.64898/2026.12.01.770523

**Authors:** Weiya Chen, Chunlian Zhong, Lifeng Yin, Yanni Zhuge, Zhaoqing Cong

**Affiliations:** Department of Urology, Stony Brook University, Stony Brook, NY 11794, USA; Stony Brook Cancer Center, Renaissance School of Medicine, Stony Brook University, Stony Brook, NY 11794, USA

**Keywords:** mechanotransduction, bladder cancer, tumor-associated macrophages, *PIEZO1*, YAP/TAZ, galectin-9, single-cell RNA sequencing, meta-analysis

## Abstract

Mechanical force is treated as an instructive input to immune cells, yet whether the apparatus that transduces it is present in human tumors is rarely asked. We asked it in bladder cancer, a cyclically loaded organ whose standard immunotherapy acts at a mechanically distinctive surface. A GEO scan (772 series screened, 174 qualifying) yielded 21 bulk matrices (2,474 samples) and 13 single-cell or spatial datasets (1,227,041 cells and spots), interrogated for a 24-gene panel of channels, YAP/TAZ output, the adhesome, nuclear mechanics and galectins. Four of five modules rose with stage, but only one rise is specific. Against 5,000 size-matched random gene sets, only the YAP-target module cleared the background: pooled Hedges’ g = +1.08 (95% CI +0.88 to +1.28), k = 7, I² = 0%, empirical p = 0.015, reproduced in TCGA-BLCA. It alone survived adjustment for stromal content (+0.33), subtype and proliferation; the other three rises fell to zero. The channel module did not move because its genes oppose one another: PIEZO1 rose (+0.36) while PIEZO2 (-0.29) and TRPV4 (-0.33) fell; at fixed stromal content it falls (-0.42). In bulk tissue the machinery tracked stromal rather than lymphoid content, and among immune compartments the monocyte and macrophage lineage led (galectins, ρ = +0.46, against +0.27 for T cells). Paired across 144 libraries, myeloid cells carried more machinery than T and NK cells for LGALS9 (+1.05, in 142 of 144), THBS1, LGALS1, LGALS3, ZYX, ITGAV, LMNA and TRPV4, led by dendritic cells, monocytes and macrophages. PIEZO1 was the exception, flat between myeloid and lymphoid cells, consistent only in endothelium. Polarization lean shifted panel expression reproducibly but weakly (|ρ| ≤ 0.13), anatomy mattered more, LMNA differing by +1.95 log2 CPM between tumor tissue and blood. Two axes returned nulls: across 2,512 library-level tests no panel feature separated BCG-naive from BCG-recurrent or BCG-unresponsive disease (minimum q = 0.30), and none was prognostic. The machinery is present and myeloid-biased, and its YAP-target output is stage-graded, though the panel as a whole is not and most of the gradient tracks composition. It is not a readout of BCG response at the power available.

## 1 Introduction

The idea that mechanical cues instruct cell fate has moved from a biophysical curiosity to a working assumption of tumor and immune biology. Substrate stiffness, confinement and applied force change macrophage activation state, T cell activation thresholds and dendritic cell migration (1–3). The molecular routes are well defined. Mechanically gated cation channels of the PIEZO and TRP families convert membrane tension into calcium flux (4, 5). Integrin adhesions coupled through talin and vinculin carry force from the extracellular matrix to the cytoskeleton (6–8). YAP and TAZ turn that force into transcription (9–11). The LINC complex and the lamins set how much of it reaches chromatin (12–14), and lamin level sets the mechanical cost of moving a nucleus through tissue (15). Galectins organize the same surfaces from outside the cell, clustering integrins and holding receptors at the immune synapse (16, 17).

Almost all of this evidence comes from engineered substrates and cell lines. That is the right place to establish mechanism, but it leaves a prior question open: in a human tumor, is the machinery that would transduce force actually there, and is it deployed differently in different disease states and different cell types? A mechanical hypothesis about tumor immunology is testable in patients only if the transducers are expressed in the compartments the hypothesis concerns. Hundreds of human tumor transcriptomes and a growing number of single-cell atlases are public, so the question is answerable now. It is usually skipped in favor of projecting an in vitro signature onto clinical data, which assumes the answer rather than measuring it.

Bladder cancer is an unusually informative place to ask. The tumor’s own matrix stiffens as it progresses, which is the input the machinery would read (18). The organ is cyclically and substantially loaded: the urothelium is stretched and relaxed with every filling and voiding cycle, and urothelial cells are themselves classical mechanotransducers, releasing ATP on distension through a *PIEZO1*- and *TRPV4*-dependent route (19–22). The disease is staged by the variable a mechanical hypothesis should care about, depth of invasion, from non-invasive papillary Ta through lamina propria-invasive T1 to muscle-invasive T2 and beyond (23). And the standard of care for high-risk non-muscle-invasive disease, intravesical bacillus Calmette-Guerin (24, 25), is an immunotherapy delivered to a surface whose mechanics decide whether it works: urine flow, the glycosaminoglycan barrier, repeated instrumentation. If mechanical input were an instructive variable in bladder tumor immunology, the machinery should be present, should vary with invasion depth, should sit in identifiable immune populations, and might be remodeled by repeated BCG exposure.

We test those four expectations directly, and we project no in vitro signature onto patient data. We first established, by a systematic scan of the Gene Expression Omnibus, how much human bladder tumor transcriptome data exists and how much of it carries the clinical annotation the question needs. We then measured a fixed, prespecified 24-gene panel of the mechanosensing machinery across 21 bulk cohorts and 13 single-cell, single-nucleus and spatial datasets, restricting the analysis to the machinery’s own transcripts. Two expectations are met: a strong, homogeneous stage gradient in YAP-target output, and a clear myeloid bias inside the immune compartment. Two are not. The channel module dissociates instead of rising, macrophage polarization state explains a few percent of the variance at most, and the BCG axis that motivated the question clinically is a null at the sample sizes public data currently supply.

## 2 Materials and Methods

### 2.1 Systematic identification of human bladder-tumor transcriptomes

NCBI GEO DataSets (db=gds) was searched through the E-utilities interface (26) on 2 November 2026, restricted to series (gse[ETYP]) and *Homo sapiens*. Four queries were run and their results unioned: (i) bladder/urothelial/urothelium AND (carcinoma OR cancer OR tumor OR tumor OR neoplasm OR NMIBC OR MIBC) AND “expression profiling by array”[DataSet Type]; (ii) the same with “expression profiling by high throughput sequencing”[DataSet Type], retrieved in two publication-date windows (to 2020 and from 2021) to stay within the esummary batch limit; (iii) bladder/urothelial AND single-cell terms; (iv) BCG / Bacillus Calmette-Guerin AND bladder/urothelial. The union contained 772 unique series.

Every series was triaged on its title, summary and DataSet type for specimen type (patient tissue, cell line, organoid, xenograft, animal, urine/blood), modality, and whether human bladder tissue was actually profiled. Series profiling only cell lines, organoids, xenografts, animals, urine, blood, miRNA, methylation, chromatin or proteomics were excluded, as were pan-cancer sets with no bladder samples. Of the 772, 246 passed. A size filter (all single-cell and spatial series retained, bulk series required n >= 10) left 203 for sample-level metadata retrieval, of which 202 were retrieved. GSE2109, the expO pan-cancer tissue bank, exceeded the SOFT-header route and is reported but not annotated. Dropping series in which no human bladder tissue proved to be profiled left **174 qualifying series** (143 bulk, 31 single-cell/spatial). The complete triage decision for all 772 series is given in Supplementary Table S1 and the qualifying-series inventory in Supplementary Table S2.

### 2.2 The mechanosensing gene panel

Analyses were restricted a priori to a fixed 24-gene panel describing the mechanosensing machinery itself, grouped into five modules: mechanosensitive channels (*PIEZO1*, *PIEZO2*, *TRPV4*); YAP/TAZ transcriptional output (*CCN2*/*CTGF*, *CCN1*/*CYR61*, *ANKRD1*, *AMOTL2*, *THBS1*); the adhesome and force-transmission apparatus (*ITGB1*, *ITGA5*, *ITGAV*, *TLN1*, *VCL*, *PXN*, *ZYX*); nuclear mechanics (*LMNA*, *LMNB1*, *LMNB2*, *SUN1*, *SUN2*, *SYNE1*); and galectins (*LGALS1*, *LGALS3*, *LGALS9*). Both current and legacy symbols were carried through probe mapping. No signature derived from in vitro mechanical-versus-chemical activation experiments was projected onto these data at any point; the present study measures the machinery’s own transcripts only.

Coherence is the mean pairwise Spearman correlation among a module’s genes, averaged over the 21 GEO analysis matrices and TCGA-BLCA. For the three non-coherent modules the gene-level estimates are the primary readout.

### 2.3 Bulk cohorts

The 23 bulk series meeting all tier-1 criteria (patient tissue, public processed matrix, stage or BCG annotation, adequate n) were downloaded, preferring the GEO series-matrix file and falling back to submitter supplementary matrices. Probes were collapsed to HGNC symbols keeping, per gene, the probe with the largest interquartile range; platform annotation tables from GEO were used for the mapping. Series spanning several platforms were kept as separate matrices. This yielded 27 gene-level log2 matrices; the transform of each is recorded in the cache manifest and in Supplementary Table S3, and all cross-cohort pooling was performed on within-cohort z-scores, never on raw values. TCGA-BLCA expression and clinical data were added through cBioPortal (27, 28) as an independent validation cohort. UROMOL2021 could not be included: its RNA-seq is under EGA controlled access (EGAS00001004693) (29) and no processed matrix is public; no substitute cohort was used in its place.

Panel coverage differs by platform and was tabulated rather than assumed: all 24 genes are measurable in 21 of those 27 matrices. We excluded two cohorts from all panel statistics for insufficient coverage: GSE5479 (GPL4060, a 3,072-feature custom array carrying 3 of 24 panel genes, 808 arrays) and GSE244895, whose only deposited matrix is pre-filtered to 4,640 genes, 4 of 24. Four further matrices carry 19-23 of the 24 genes and the missing genes are reported as missing rather than imputed.

Sample-level clinical annotation was harmonized from the GEO sample characteristics into a single table (stage group normal / Ta / T1 / T2+, grade, BCG status, recurrence, progression, survival, sex, age); values not stated in GEO are missing, never inferred (Supplementary Table S4). Redundancy was addressed in two directions. Across cohorts, duplicated patients were identified from sample titles, identical clinical-field combinations and between-sample expression correlation, yielding 97 candidate duplicate pairs (72 at high confidence) and the exclusion of 108 samples; GSE146870 was dropped entirely as a subset of GSE32548, and six samples of GSE294703 as duplicates of GSE294705. Within cohorts, several series deposit multiple samples per patient, and all inferential statistics were computed after collapsing to patient level. Two submitter errors were handled explicitly. GSM340542 in GSE37815 is a mouse hematopoietic sample mis-filed in a human bladder series, and we removed it. The 26-sample validation arm of GSE154261 has a malformed header whose column identity cannot be recovered from the deposit; we dropped it and kept that cohort’s clean 73-sample discovery arm (Supplementary Table S5).

### 2.4 Single-cell, single-nucleus and spatial data

Thirteen accessions were processed: the three series carrying per-sample BCG annotation (GSE269877, GSE322495, GSE270296), six further tumor series for compartment depth (GSE169379, GSE293189, GSE293860, GSE222315, GSE211388, GSE277524), three healthy-donor bladder references (GSE270225, GSE270224, GSE267964) and one Visium series of muscle-invasive tumors (GSE171351). Author-deposited Seurat objects were exported in R and all datasets converted to AnnData (30, 31); authors’ own cell-type annotations were preserved verbatim. After quality control 1,227,041 of 1,345,010 cells and spots were retained across 276 libraries. Doublets were flagged, not removed. (32) Per-dataset quality control and panel coverage are given in Supplementary Table S18.

Every cell was assigned to one of seven compartments (urothelial/tumor, fibroblast/CAF, endothelial, myeloid, T/NK, B/plasma, mast) using the authors’ annotation where available, cross-checked against canonical marker scoring; where the two disagreed the disagreement was recorded rather than overridden, and agreement ranged from 55.2% to 98.1% in the seven datasets shipping a usable author annotation. Each cell additionally carries an annotation-confidence level, and compartment-resolved statistics are reported primarily on high-confidence cells with the unrestricted result shown alongside. Myeloid and T/NK compartments were subclustered to TAM-like, monocyte, cDC, pDC, neutrophil, CD8 effector, CD8 exhausted, CD4 helper, Treg, NK and proliferating states, and myeloid cells scored for M1-like and M2-like polarization lean (33).

Three limitations of these deposits are carried through the analysis. GSE267964, GSE270224 and GSE270225 are deposited log-normalized rather than as counts, so their values are not pooled with count-based datasets and doublet detection was not possible. GSE293860 and GSE211388 are sorted-fraction datasets whose compartment proportions describe the sort rather than the tumor, and they are therefore excluded from compositional analyses while retained for within-compartment expression. The control libraries of GSE269877 are annotated normal **ureter**, not normal bladder, so that series supports the BCG-naive versus recurrent contrast only, and the normal-bladder baseline is taken from GSE270225, GSE270224 and GSE267964.

### 2.5 Module scores and effect sizes

Within each cohort, every panel gene was z-scored across that cohort’s samples, and a module score was taken as the per-sample mean z of the genes of that module. All pooling is therefore of within-cohort standardized quantities. Several cohorts deposit more than one sample per patient. All inferential statistics were therefore computed after collapsing to the patient level within the contrast group being tested, so that paired designs are not averaged across the groups being compared. Patient identifiers were recoverable for six of the replicated cohorts (GSE128959 192 to 70 patients, GSE293398 186 to 97, GSE19915 182 to 158, GSE120736 145 to 132, GSE69795 46 to 31, GSE199471 28 to 14). The remaining cohorts carry no patient field in GEO and are flagged in every result table.

Module internal consistency was quantified as the mean pairwise Spearman correlation among a module’s genes, averaged over cohorts (values in Table 1). Where a module failed that test we report the gene-level estimates as the primary readout and retain the module score only as a summary.

**Table 1.** The 24-gene mechanosensing panel.

| **Module** | **Genes** | **Coherent module?** |
|---|---|---|
| Mechanosensitive channels | *PIEZO1*, *PIEZO2*, *TRPV4* | No (mean pairwise ρ = 0.04) |
| YAP/TAZ transcriptional output | *CCN2* (*CTGF*), *CCN1* (*CYR61*), *ANKRD1*, *AMOTL2*, *THBS1* | Yes (0.33) |
| Adhesome and force transmission | *ITGB1*, *ITGA5*, *ITGAV*, *TLN1*, *VCL*, *PXN*, *ZYX* | Yes (0.28) |
| Nuclear mechanics | *LMNA*, *LMNB1*, *LMNB2*, *SUN1*, *SUN2*, *SYNE1* | No (0.09) |
| Galectins | *LGALS1*, *LGALS3*, *LGALS9* | No (0.05) |

Stage contrasts (T2+ versus Ta, T1 versus Ta, tumor versus normal) were expressed as Hedges’ g per cohort and pooled by DerSimonian-Laird random effects (34, 35), reporting pooled g, 95% confidence interval, tau-squared, I-squared, Cochran’s Q and leave-one-cohort-out ranges. The primary analysis uses only samples whose deposited stage field states a single T category; 206 samples whose stage label was ambiguous (three cohorts depositing “NMIBC, Ta/T1 not resolved” or equivalent, and one sample labeled “Metastasis”) are reported in a separate, labeled sensitivity arm. Benjamini-Hochberg correction was applied within contrast and level. (36)

### 2.6 Immune composition and prognostic association

Per-sample immune and stromal composition was estimated with MCP-counter (37) (ten populations, 111 published markers) and with ESTIMATE immune, stromal and combined scores computed as single-sample GSEA over the published 141-gene signatures (38, 39). Panel genes were removed from the signatures before scoring - *LGALS9* occurs in the ESTIMATE immune signature and was dropped - so that no reported correlation can arise from a gene sitting on both sides of the comparison. Module-composition association was computed as a within-cohort partial Spearman correlation controlling for stage group, in tumor samples at the patient level, and pooled across cohorts on Fisher-z with DerSimonian-Laird random effects.

Prognostic association used the module score as a continuous predictor per within-cohort standard deviation, in Cox models for overall and disease-specific survival and logistic models for recurrence and progression, adjusted for stage group where estimable, pooled within endpoint. Model-assumption diagnostics were not run. Two cohorts were excluded from the prognostic analysis because their deposited recurrence field encodes the type of the profiled sample rather than a patient follow-up outcome.

### 2.7 Single-cell, immune-subset and spatial statistics

Panel values were read per cell from the log-normalized matrix, and “scaled expression” denotes the within-dataset z-score of that value, so that every cross-dataset comparison is of relative position inside its own dataset and is insensitive to differences in submitted normalization. Wherever cells are the measurement, the inferential unit was collapsed to the library, either as pseudobulk (summed panel counts over summed total counts, log2 counts per million) or as a per-library statistic subsequently meta-analyzed. No test treats cells from one library as independent observations. The single exception is the spatial region contrast, whose p-values are spot-level and consequently anti-conservative; for that analysis the number of sections agreeing in sign and the mean area under the curve are reported as the trustworthy statistics.

Compartment-resolved results are reported primarily on high-confidence annotated cells with the unrestricted version shown alongside in the same table. Sorted-fraction datasets were excluded from compositional analyses. The myeloid versus T/NK contrast was computed as a paired per-library difference in mean scaled expression across 144 libraries with at least 20 high-confidence cells in both compartments. Macrophage polarization association was computed per library as the Spearman correlation of each feature against the difference between M1-like and M2-like scores across high-confidence myeloid cells, then meta-analyzed on Fisher-z; the panel genes and the polarization-scoring genes are disjoint sets. An independent library-level contrast between M1-leaning and M2-leaning cells was computed as a check on the same question.

Polarization lean and anatomical context are measured in different units, a correlation coefficient against a log2 expression difference, and cannot be compared as they stand. For the comparison in section 3.9 both were restated as a paired Cohen’s dz, the mean paired difference divided by the standard deviation of those differences: M1-leaning minus M2-leaning cells within a library over 109 libraries (99 for *ANKRD1* and *PIEZO2*), and tumor tissue minus blood within a sample and compartment over 63 pairs. The underlying mean differences are the same ones reported in Supplementary Tables S24 and S25; only the standardization is added.

BCG contrasts were run as library-level pseudobulk comparisons in the three datasets carrying a per-sample BCG annotation, for every panel gene, every module score and every compartment, and corrected across the full family of 2,512 tests. The authors’ own doublet and low-quality flag in GSE269877 was applied as a sensitivity analysis. Statistical analysis used Python 3 with numpy, scipy, pandas and statsmodels; single-cell handling used scanpy and anndata (31, 40–42); the exact versions are recorded in the analysis scripts deposited with this work.

### 2.8 Confounding, specificity and covariate sensitivity

Composition-adjusted stage effects were fitted as an analysis of covariance on the within-cohort z score inside each matrix, taking the stage coefficient and its standard error and pooling by the same DerSimonian-Laird model used for the unadjusted contrasts. The adjusted stage coefficient is standardized by the unadjusted pooled within-stage standard deviation of the same samples, not by the residual standard deviation of the adjusted model. Adjusting for a covariate shrinks the residual standard deviation, so standardizing by it would express adjusted and unadjusted effects in different units and understate the attenuation; on the common scale used here the difference between the two is attenuation and nothing else. With no covariate the two standardizers are identical, and the engine then reproduces the published per-cohort Hedges’ g to 2 x 10^-15, which we assert at run time. Three adjustment sets were used and are reported separately: the ESTIMATE stromal score, the MCP-counter fibroblast estimate, and the ESTIMATE stromal and immune scores together. Each adjusted estimate carries a matched unadjusted fit on exactly the patients the covariate is available for, and attenuation is read against that row. Two matrices (the GSE19915 platform arms) carry no ESTIMATE score because the signature genes are not covered on those arrays.

Specificity was assessed against an empirical null. For each module we drew 5,000 random gene sets of the same nominal size from the genes measured and non-flat in every contributing matrix, excluding the panel genes and their aliases, scored each set exactly as the real modules are scored and pooled it by the same meta-analysis. The reported empirical p is the two-sided fraction of draws whose pooled g is at least as far from the null mean as the observed value. The same procedure was run on the composition-adjusted estimates, against a background that is itself adjusted.

The luminal-minus-basal axis was scored per sample as the difference of two within-cohort z-scored marker-set means, using published luminal (GATA3, FOXA1, PPARG, UPK1A, UPK2, UPK3A, KRT20, ERBB2, XBP1) and basal/squamous (KRT5, KRT6A, KRT6B, KRT14, CD44, COL17A1, DSC3, SERPINB3, SERPINB4, TP63) markers, and kept continuous rather than thresholded into classes. Twenty of the 21 matrices carry at least five markers on each side. A proliferation score (MKI67, TOP2A, CCNB1, BUB1, AURKA, PLK1, TYMS, RRM2) was built the same way. Sex and age were taken from the harmonized sample annotation, and their coverage is reported rather than imputed.

For the single-cell data, per-library stage was extracted from the GEO sample records of all 13 accessions and recorded with its evidence, separating a per-sample T category from a series-level NMIBC or MIBC class. Where a contrast could not be supported we report the minimum effect detectable at 80% power rather than a null.

## 3 Results

### 3.1 How much human bladder tumor transcriptome data exists, and what the panel can measure in it

A systematic scan of GEO returned 772 unique human bladder or urothelial series (26). Of these, 174 profile patient bladder tissue with genome-wide mRNA measurement (Figure 1a). We then excluded cohorts whose platform cannot measure the panel, resolved cross- and within-cohort patient duplication, and removed two submitter errors. That left 21 bulk analysis matrices, 2,474 samples from 2,221 patients, with TCGA-BLCA (407 patients) as the single external cohort (Figure 1b). Thirteen single-cell, single-nucleus and spatial datasets contributed 1,227,041 quality-controlled cells and spots across 276 libraries (Figure 1c).

**Figure 1.**
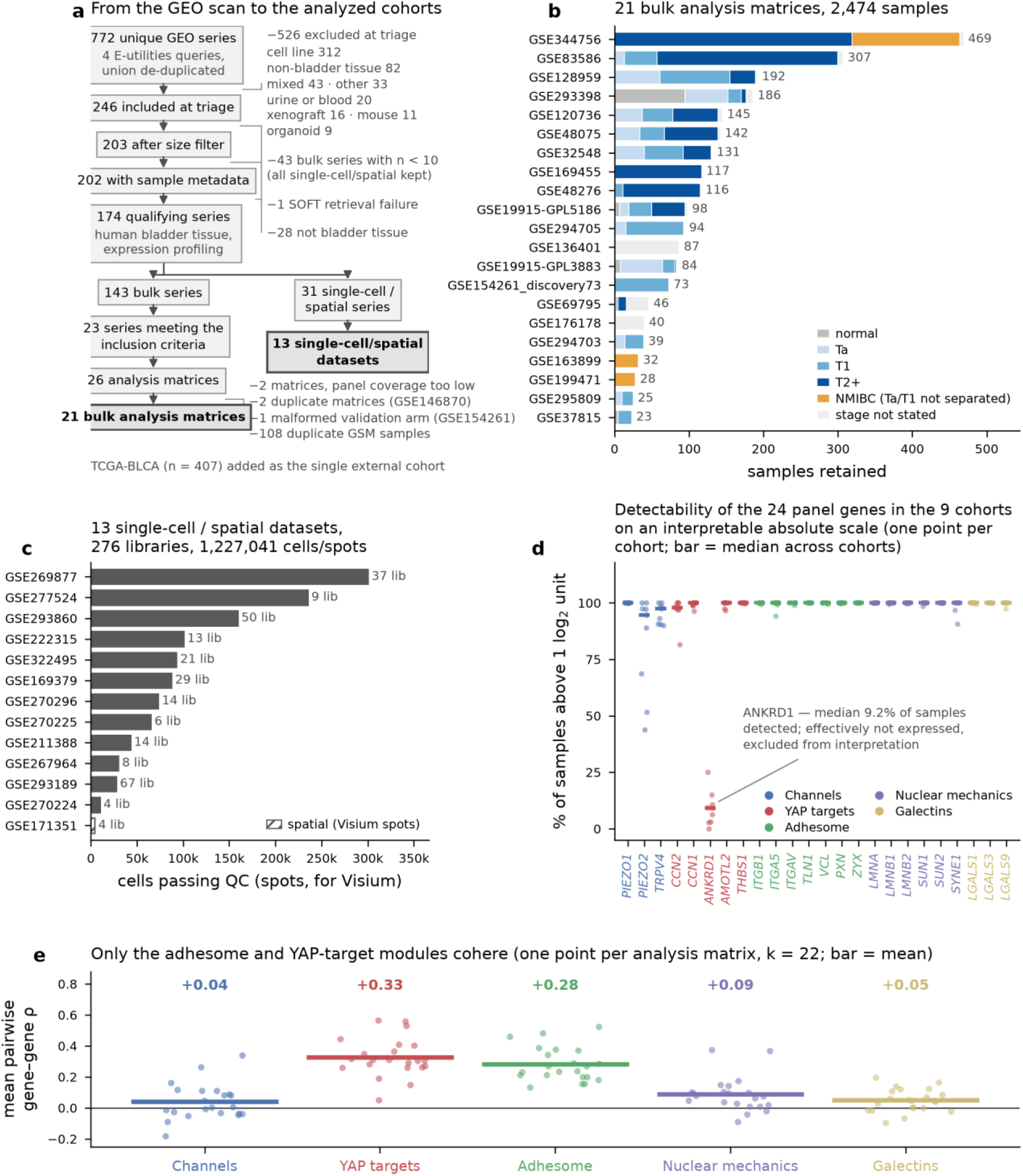
Study design, cohort landscape, and what the 24-gene panel can measure. (a) Screening and selection, from 772 unique human bladder or urothelial GEO series to the 21 bulk analysis matrices and the 13 single-cell, single-nucleus and spatial datasets analyzed, with the two branches drawn separately: of 143 bulk series, 23 qualify and split into 26 matrices, of which 21 remain after excluding two of low panel coverage, two duplicates and one mis-formatted validation arm, with 108 duplicate GSM samples removed across the retained matrices; of 31 single-cell series, 13 qualify. TCGA-BLCA (407 patients) enters separately as the external validation cohort. (b) Stage composition of each bulk analysis matrix. The 205 samples of GSE344756, GSE163899 and GSE199471 are labeled NMIBC with no Ta or T1 call and are drawn as their own class; they are outside the stage analysis. (c) Quality-controlled cells and spots per single-cell or spatial dataset, 276 libraries and 1,227,041 cells and spots in total. (d) Detectability of each panel gene, as the percentage of samples above one log2 unit in the nine cohorts on an interpretable absolute scale; *ANKRD1* is effectively not expressed. (e) Mean pairwise gene-gene Spearman correlation within each module, one point per analysis matrix (k = 22); only the adhesome and YAP-target modules cohere, so gene-level estimates are the primary readout for the other three.

Two measurement properties govern how everything below should be read. 23 of the 24 panel genes are robustly expressed in bladder tumor tissue, clearing one log2 unit in at least 90% of samples in the cohorts quantified on an interpretable absolute scale. *ANKRD1* is the exception. It exceeds that threshold in a cohort-median 9.2% of samples, which makes it close to noise as a YAP-target readout in this tissue (Figure 1d; Supplementary Table S6). Coherence is the second property, and only two of the five groupings behave as modules: mean pairwise gene-gene Spearman correlation is 0.33 for YAP targets and 0.28 for the adhesome, against 0.04, 0.05 and 0.09 for channels, galectins and nuclear mechanics (Figure 1e; Supplementary Table S7). For those three we report gene-level estimates as the primary readout and keep the module score only as a summary.

### 3.2 The machinery is stage-graded, and the YAP-target module carries the signal

Four of the five modules increased with invasion depth (Figure 2a). Comparing muscle-invasive (T2+) with non-invasive papillary (Ta) disease at the patient level, the YAP-target module gave a pooled Hedges’ g = +1.08 (95% CI +0.88 to +1.28; k = 7 matrices, 498 versus 219 patients, I² = 0%, p = 2 x 10^-26), with a leave-one-cohort-out range of +1.02 to +1.13 (Figure 2b; Supplementary Tables S8-S10). Galectins (+0.64, 95% CI +0.27 to +1.01, I² = 72%), nuclear mechanics (+0.52, +0.24 to +0.81, I² = 53%) and the adhesome (+0.46, +0.12 to +0.79, I² = 66%) also rose, but heterogeneously.

**Figure 2.**
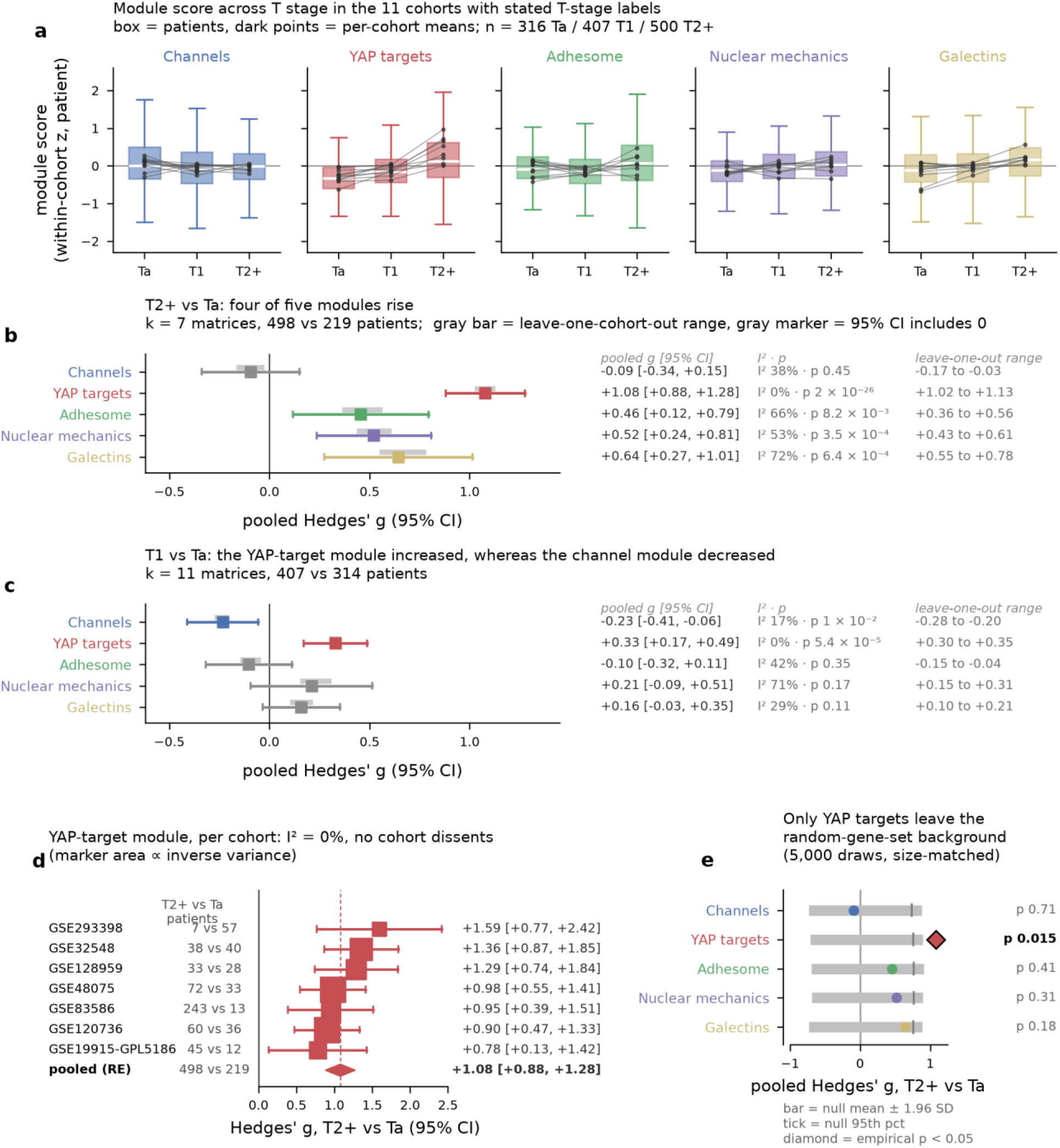
Four modules rise with stage, and only the YAP-target module does so specifically. (a) Module scores by T stage across the 11 cohorts with stated T-stage labels, as within-cohort z at patient level, with per-cohort means overlaid. (b) Random-effects meta-analysis of T2+ versus Ta for the five modules, with I², p and the leave-one-cohort-out range. (c) The same for T1 versus Ta. (d) Per-cohort forest for the YAP-target module. (e) Each module’s observed pooled g against the empirical null built from 5,000 size-matched random gene sets drawn from the same matrices; only the YAP-target module falls outside its null. The display n in (a) (316 Ta / 407 T1 / 500 T2+ patient-stratum observations over 11 cohorts) differs from the meta-analytic n in (b) (498 versus 219 patients over 7 matrices) because the T2+ versus Ta contrast pools only the matrices containing both arms.

The gradient does not wait for muscle invasion. At T1 versus Ta the YAP-target module was already elevated (+0.33, 95% CI +0.17 to +0.49; k = 11, I² = 0%, p = 5.4 x 10^-5), roughly a third of the T2+ effect, so the signal climbs with invasion depth rather than switching on at one step (Figure 2c).

More informative than the size of the T2+ effect is its homogeneity. Seven platforms contribute, no between-cohort heterogeneity is detectable, and every one of the seven estimates the effect in the same direction (Figure 2d).

Only one of those four rises is specific to the panel. Much of a tumor transcriptome shifts with stage, so a module score built from any genes will drift, and the question is whether ours drifts further. We built the comparison explicitly: 5,000 random gene sets of the same size, drawn from the genes measured in every contributing matrix, scored and pooled exactly as the real modules are (Figure 2e; Supplementary Table S29). A random 5-gene set has a pooled stage g with a standard deviation of 0.41 and a 95th percentile of +0.76. The YAP-target module clears that background (empirical p = 0.015). The galectin, nuclear and adhesome rises do not (p = 0.18, 0.31 and 0.41), and neither does the channel module (p = 0.71). A module-level stage shift of about 0.5 is what any same-size set of genes does in these cohorts, which is why we treat the YAP-target result, and not the other three, as a finding about mechanosensing. At T1 versus Ta no module clears its background, the YAP-target module included (p = 0.12).

### 3.3 The channel module dissociates: PIEZO1 up, PIEZO2 and TRPV4 down

The channel module showed no stage effect (g = -0.09, 95% CI -0.34 to +0.15, p = 0.45). At gene level the three channels move in opposite directions: *PIEZO1* rises with stage (g = +0.36, 95% CI +0.17 to +0.55, FDR = 6.8 x 10^-4) while *PIEZO2* (-0.29, FDR = 0.010) and *TRPV4* (-0.33, FDR = 0.008) fall (Figure 3a, 3b). Of the 24 genes, 17 reached FDR < 0.05, 13 increasing and 4 decreasing. The strongest increases were *LGALS1* (+1.05), *CCN1* (+1.03), *CCN2* (+0.99), *ITGA5* (+0.95) and *LMNB1* (+0.67); the decreases were *TRPV4*, *PXN* (-0.31), *PIEZO2* and *SUN2* (-0.22).

**Figure 3.**
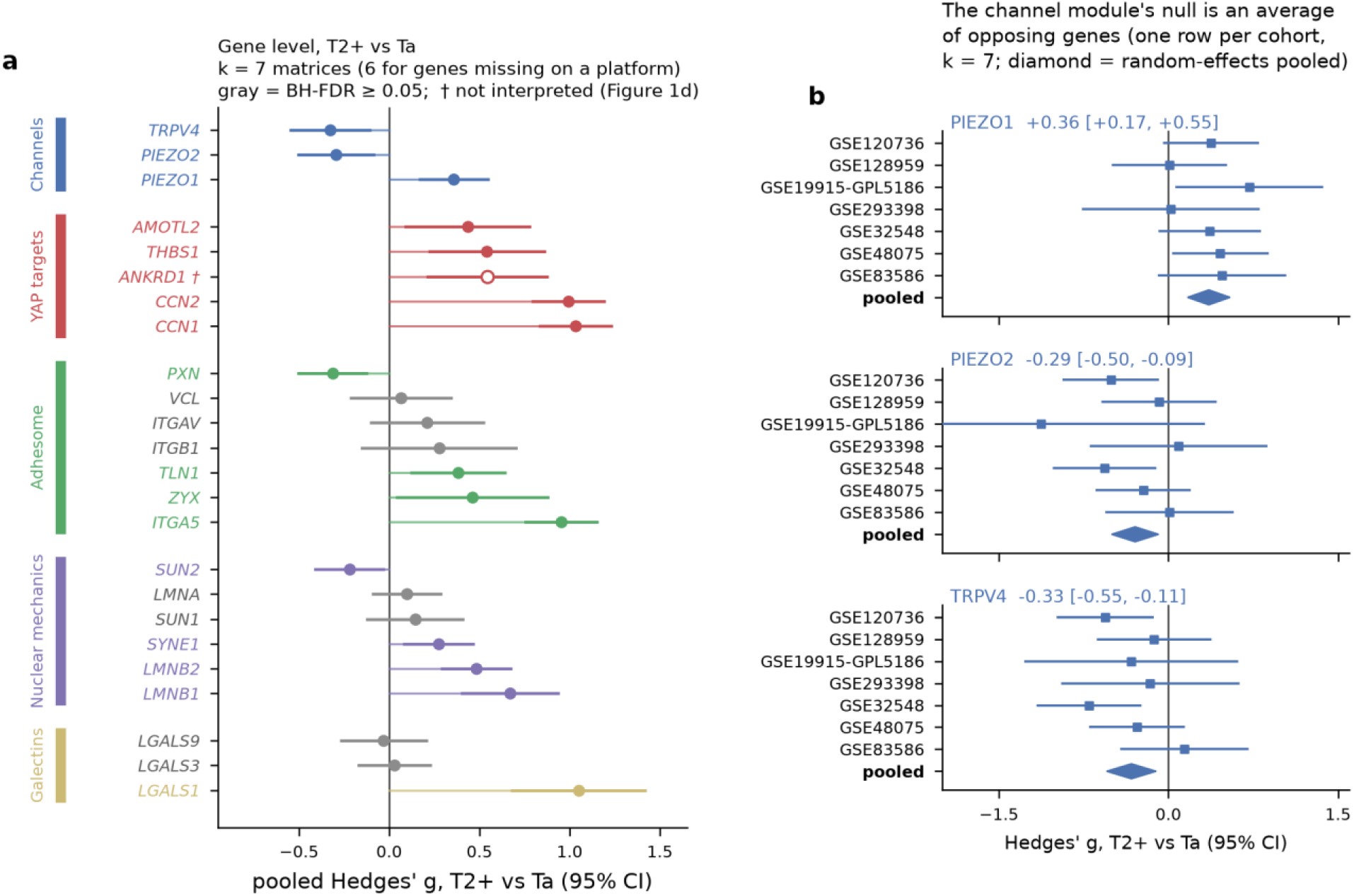
Gene-level resolution: the channel module dissociates. (a) Pooled Hedges’ g for all 24 genes, T2+ versus Ta, grouped and colored by module, with FDR < 0.05 marked; *ANKRD1* is drawn with an open marker because it is formally significant but not interpretably expressed (Figure 1d). (b) Per-cohort estimates for *PIEZO1*, *PIEZO2* and *TRPV4*, showing the opposing directions that the module score averages away.

One gene in that list we do not interpret. *ANKRD1* is formally among the 13 increasing genes (+0.54, FDR = 0.003) but sits below one log2 unit in roughly 91% of samples (section 3.1; Figure 1d).

Two components of the urothelial distension-sensing apparatus, *TRPV4* and *PIEZO2*, are progressively lost as tumors invade. *PIEZO1* moves the other way. Although that channel also contributes to urothelial stretch sensing (19–21), it is the one most associated with substrate stiffness sensing and with myeloid and endothelial mechanoresponse. A single mechanosensing score would have averaged the two programs to zero. The module does acquire a direction once tumor composition is held constant, and it is downward (section 3.4).

### 3.4 Most of the stage gradient tracks tumor composition; the YAP-target module is the exception

Bulk tissue reports a mixture. A rising module score can mean that each cell carries more machinery or that the tumor has acquired more of the cells that carry it, and our own single-cell data name fibroblasts as the compartment where YAP targets peak (section 3.7). We therefore repeated the stage meta-analysis with tumor composition in the model, using three adjustment sets: the ESTIMATE stromal score, the MCP-counter fibroblast estimate, and stromal and immune scores together (Figure 4a; Supplementary Table S30). Each adjusted estimate is read against an unadjusted fit on exactly the patients the covariate is available for, and both are standardized by the same unadjusted within-stage variance, so adjusted and unadjusted effects are on one scale (section 2.8).

**Figure 4.**
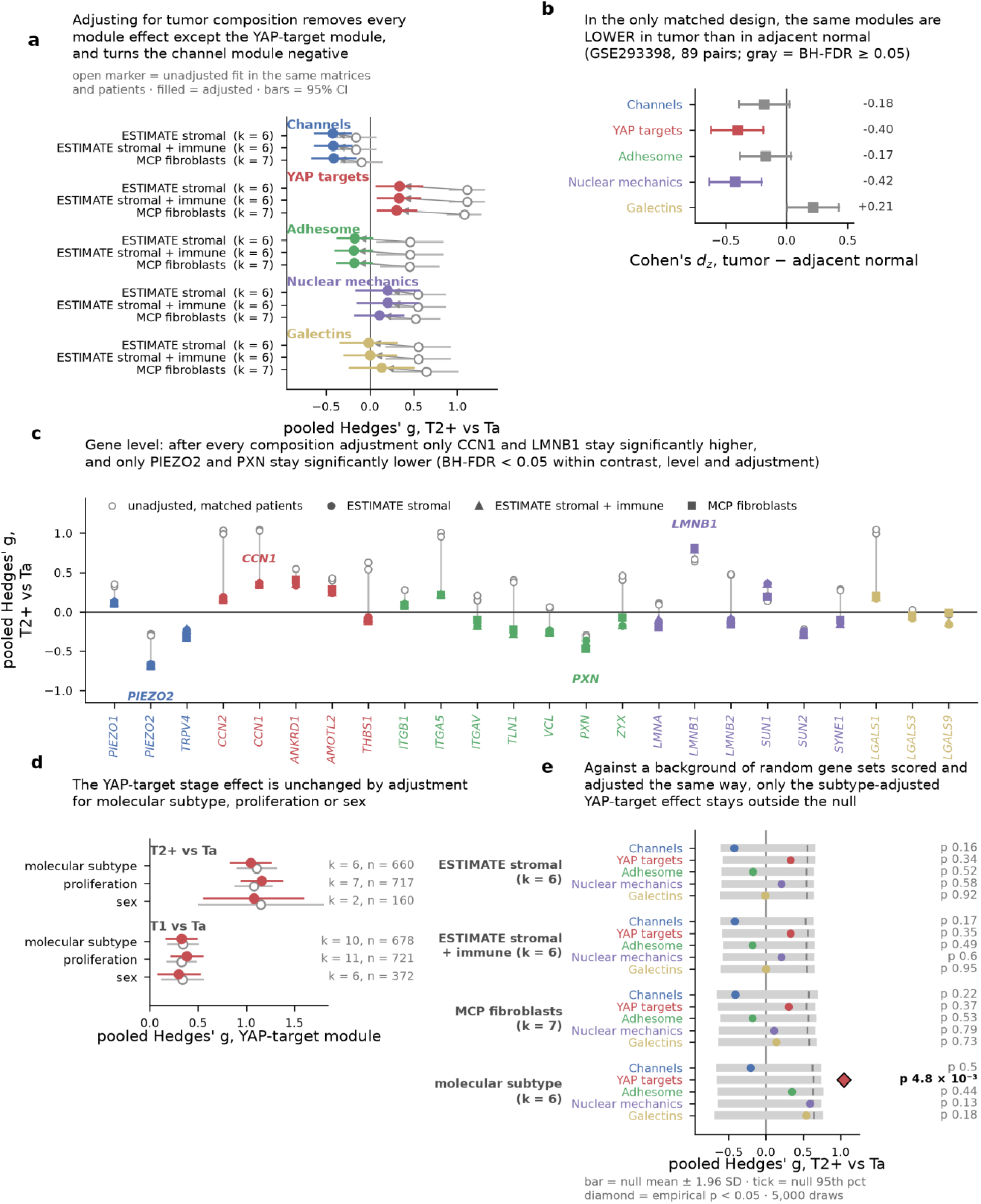
What survives adjustment for tumor composition, subtype, proliferation and sex. (a) The five module effects for T2+ versus Ta with and without adjustment, under three adjustment sets (ESTIMATE stromal score; MCP-counter fibroblasts; ESTIMATE stromal and immune together). Each unadjusted reference point is fitted on exactly the patients and matrices its adjusted estimate uses, and both are standardized by the same unadjusted within-stage variance. Only the YAP-target module stays significantly positive; the channel module becomes significantly negative. (b) The only matched design, 89 tumor and adjacent-normal pairs in GSE293398, per module, which needs no covariate. (c) The same three adjustments at gene level: of the 13 genes rising at T2+ versus Ta, only *CCN1* and *LMNB1* stay significantly up under all three, and only *PIEZO2* and *PXN* turn significantly down under all three. (d) The YAP-target effect before and after adjustment for molecular subtype, proliferation and sex, each against its matched unadjusted fit. (e) Adjusted module effects against a background of 5,000 size-matched random gene sets carried through the same adjustment. Composition adjustment shrinks the null faster than it shrinks the panel, so the adjusted YAP-target effect no longer stands outside its background (empirical p = 0.34, 0.35 and 0.37 for the three sets); after subtype adjustment, which barely moves the effect, it still does (p = 4.8 x 10^-3).

A second handle on the same question needs no covariate at all. In the only matched tumor-versus-normal design available, 89 tumor and adjacent-normal pairs in GSE293398, the tumor side scores lower for YAP targets (d_z = -0.40, p = 2.5 x 10^-4) and nuclear mechanics (-0.42, p = 1.5 x 10^-4) (Figure 4b; Supplementary Table S11). Normal bladder wall is muscle- and stroma-rich, and the panel scores highest in stromal cells, so a higher bulk score outside the tumor is the expected direction and sits comfortably beside the within-tumor gradient. The unpaired tumor-versus-normal pool across cohorts reaches I² = 96% and we use it for nothing.

The YAP-target gradient is the only module that survives. It falls from +1.08 to +0.33 (95% CI +0.06 to +0.61, FDR = 0.040) under stromal adjustment and to +0.31 and +0.33 under the other two, so it loses about 70% of its magnitude and keeps its sign and significance in all three. The other three rises do not survive: the adhesome moves to -0.17, galectins to -0.01 and nuclear mechanics to +0.20, none of them significant under any adjustment. At gene level the same filter is severe (Figure 4c). Of the 13 genes significantly up at T2+ versus Ta, exactly two survive all three adjustment sets, *CCN1* and *LMNB1*, and exactly two turn significantly down under all three, *PIEZO2* and *PXN*; *TLN1* falls under the two ESTIMATE models and *TRPV4* and *SUN2* under the fibroblast model.

The channel module changes meaning rather than disappearing. Null at T2+ versus Ta before adjustment (and already modestly negative at T1 versus Ta, -0.23; Figure 2c), it becomes significantly negative after it, in both contrasts and under all three adjustment sets (T2+ versus Ta: -0.42, 95% CI -0.64 to -0.20, FDR = 0.001, I² = 0%, leave-one-out -0.47 to -0.37). At fixed stromal content, channel expression falls as tumors invade. This is an adjustment-dependent claim.

Molecular subtype is not driving the YAP-target gradient. We scored a continuous luminal-minus-basal axis from published markers in the 20 matrices that carry enough of them, and in this collection that axis is barely stage-associated (pooled Spearman with ordinal stage rho = -0.063, 95% CI -0.155 to +0.031, p = 0.19, k = 13). Adding it to the model moves the T2+ YAP-target effect from +1.11 to +1.06, where it still stands outside a subtype-adjusted random-gene-set background (empirical p = 4.8 x 10^-3), and leaves the module-by-immune correlations of section 3.6 essentially where they were (YAP targets by fibroblasts 0.645 to 0.642; galectins by monocytic lineage 0.459 to 0.475; Figure 4d; Supplementary Table S31). Proliferation is not driving it either. An eight-gene proliferation score is uncorrelated with the YAP-target score (pooled rho = +0.057, p = 0.30, k = 17, and -0.024 once stage is partialled out), and adjusting for it leaves the stage gradient slightly larger at +1.18, so *CCN1* and *CCN2* are not reading cell-cycle activity here. The module that does track proliferation is the nuclear one (+0.315, and +0.292 with stage partialled out), which fits *LMNB1*.

One adjustment is impossible with these data. Sex is recorded in 3 of the 7 matrices carrying the T2+ versus Ta contrast and age in 1, and in that one matrix age is recorded only for the T2+ samples and sex only for the T1 and Ta samples, so each variable is collinear with the contrast within the cohort. The T2+ versus Ta effects cannot be age-adjusted at all with these data and can be sex-adjusted in two matrices, where the YAP-target effect moves from +1.15 to +1.08 (Supplementary Table S32). For T1 versus Ta, where six matrices carry sex and three carry age, neither covariate changes the picture.

The adjustment cuts both ways. Against a background that is itself composition-adjusted, the adjusted YAP-target effect is no longer exceptional (+0.33 against a null of mean +0.04 and SD 0.32, empirical p = 0.34; Figure 4e). Adjustment shrinks the null, and it shrinks the observed effect faster. As an unadjusted stage association the YAP-target module is specific to the panel and the largest effect in it; the part of that association independent of stromal content is real but small.

### 3.5 The stage gradient reproduces in TCGA-BLCA

TCGA-BLCA contains no Ta group and no normal samples, so it cannot replicate the Ta-referenced contrasts. What it can test is whether the same pattern appears along a within-muscle-invasive sub-gradient. Largely, it does (Figure 5a). Comparing pT3/pT4 with pT2 (252 versus 118 patients) returned YAP targets +0.53 (95% CI +0.31 to +0.75), adhesome +0.34, nuclear +0.30, galectins +0.13 (ns) and channels +0.02 (ns). The AJCC III/IV versus II contrast gave the same ordering as the pT contrast at +0.60 / +0.48 / +0.41 / +0.24 / +0.09 (Supplementary Table S17). In both contrasts the YAP-target module again leads and the channel module is again flat, at roughly half the GEO magnitude, which is what a sub-gradient of a real effect should look like. The one departure is the galectin module, second in the GEO pool but the weakest of the four rising modules in TCGA (+0.13, not significant, and +0.24).

**Figure 5.**
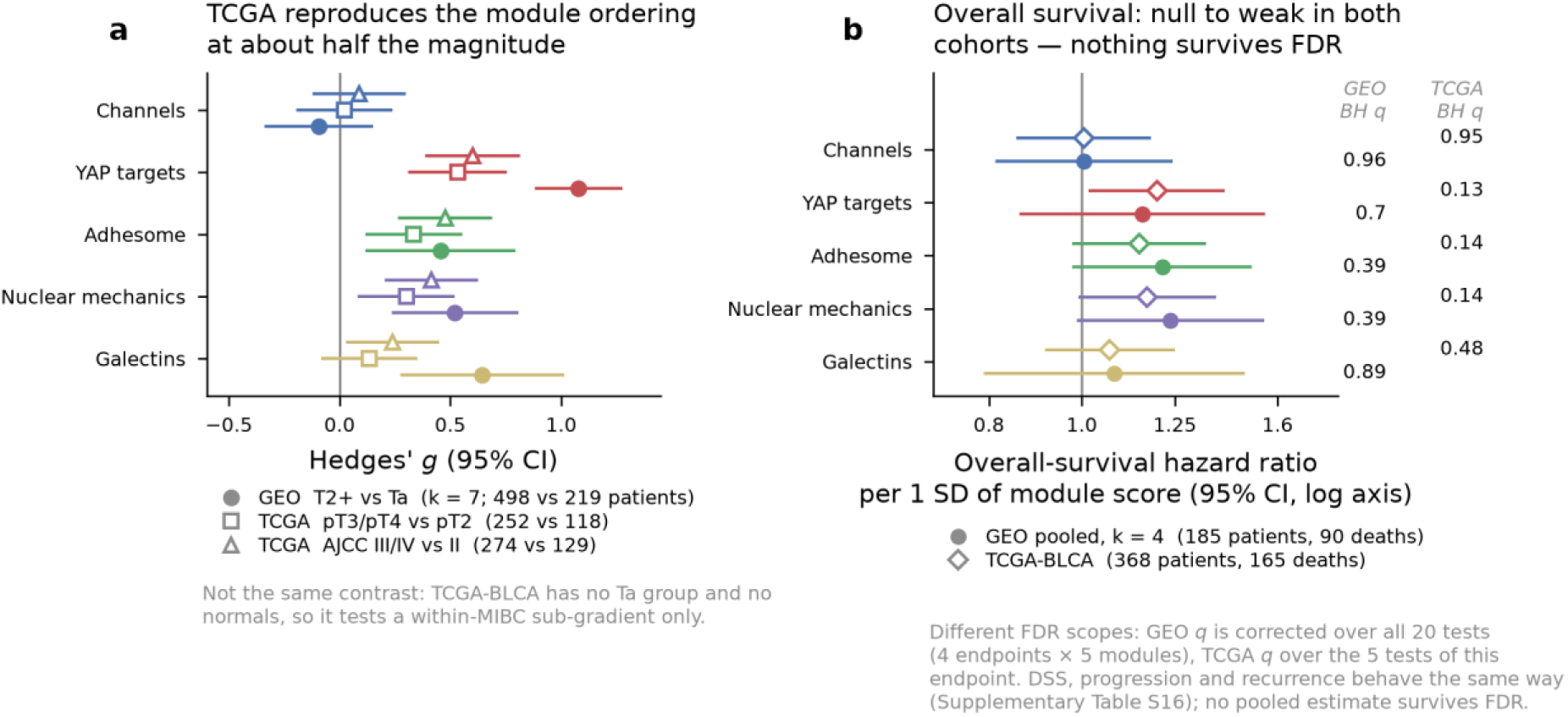
External validation in TCGA-BLCA, and the prognostic null. (a) Module effect sizes in the GEO pool (T2+ versus Ta) beside the two TCGA contrasts (pT3/pT4 versus pT2; AJCC III/IV versus II). These are not the same contrast: TCGA-BLCA contains no Ta group and no normal samples, so it tests a within-muscle-invasive sub-gradient. (b) Overall survival as hazard ratio per within-cohort standard deviation of module score, on a log axis, in the GEO pool (k = 4) and in TCGA-BLCA; the association is null to weak in both. The two sets of q values are corrected over different families, 20 tests in the GEO pool (four endpoints by five modules) against 5 in TCGA, and the GEO estimate rests on cohorts outside TCGA, so this panel is a null result rather than part of the replication.

### 3.6 In bulk tissue the machinery co-varies with stromal and monocytic, not lymphoid, composition

We correlated module scores with deconvolved composition within each cohort, controlling for stage, and pooled across up to 21 matrices, contributing between 2,049 and 2,256 patient-level records depending on the cell (a patient present in two matrices is counted in each). The machinery sits in the stromal and myeloid neighborhood (Figure 6a; Supplementary Tables S14-S15). The strongest association in the entire 5 x 13 matrix is YAP targets with fibroblasts (ρ = +0.64, 95% CI +0.60 to +0.69, k = 21), then the adhesome with fibroblasts (+0.55). Among immune compartments the monocyte and macrophage lineage leads: galectins with monocytic cells ρ = +0.46 (95% CI +0.37 to +0.54) and YAP targets with monocytic cells +0.40, both well above the same modules’ correlations with T cells (+0.27, +0.26) and CD8 T cells (+0.18, +0.17) (Figure 6a). The nuclear-mechanics module is the least immune-associated of the five (CD8 T cells +0.00) while still tracking fibroblasts (+0.32), which fits a stage gradient carried by tumor and stromal cells rather than by infiltrate. All 65 module-population correlations agree in sign between the GEO pool and TCGA-BLCA, and 59 of 65 are stronger in TCGA, which is one uniformly processed cohort against a Fisher-z pool over 18 to 21 platforms (Figure 6b). Dropping any one cohort moves the two strongest associations hardly at all, to +0.64 to +0.66 for YAP targets with fibroblasts and +0.44 to +0.48 for galectins with monocytic cells (Figure 6c).

**Figure 6.**
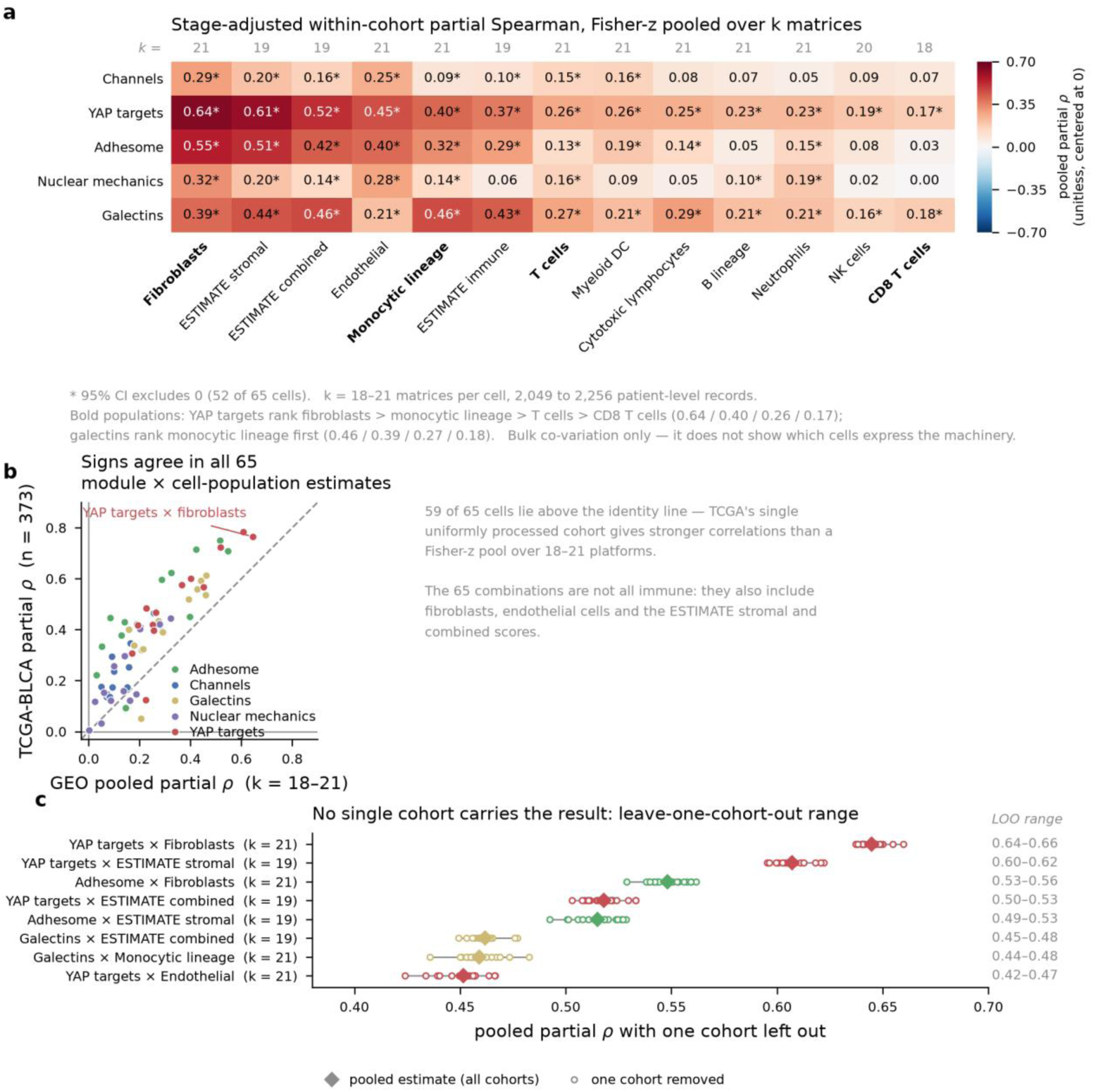
The machinery co-varies with stromal and monocytic, not lymphoid, composition. (a) Within-cohort partial Spearman correlations between module scores and deconvolved cell-population estimates, controlling for stage group, pooled on Fisher-z; a star marks the 52 of 65 combinations whose 95% CI excludes zero. (b) The same 65 combinations in the GEO pool against TCGA-BLCA: all 65 agree in sign and 59 lie above the identity line, TCGA’s single uniformly processed cohort giving the stronger correlations. (c) Leave-one-cohort-out range for the eight strongest combinations. The populations are not all immune; they include fibroblasts, endothelial cells and the ESTIMATE stromal and composite scores. These are bulk-tissue co-variations and do not establish which cells express the machinery.

These are bulk co-variations. They cannot say which cells express the machinery, and they hand that question to the single-cell data.

### 3.7 At single-cell resolution the machinery is present in every compartment, with reproducible gradients

All 24 panel genes are detected in all seven compartments in every dataset, so the biology lies in the gradient rather than in presence or absence (Figure 7a). Five genes have a top-expressing compartment identical in 10 of 11 evaluable datasets: *LGALS9* and *ZYX* in myeloid cells, *SUN2* in T/NK, *VCL* and *CCN1* in fibroblasts and CAFs. *PIEZO1* tops endothelium in 9 of 11 (Figure 7b).

**Figure 7.**
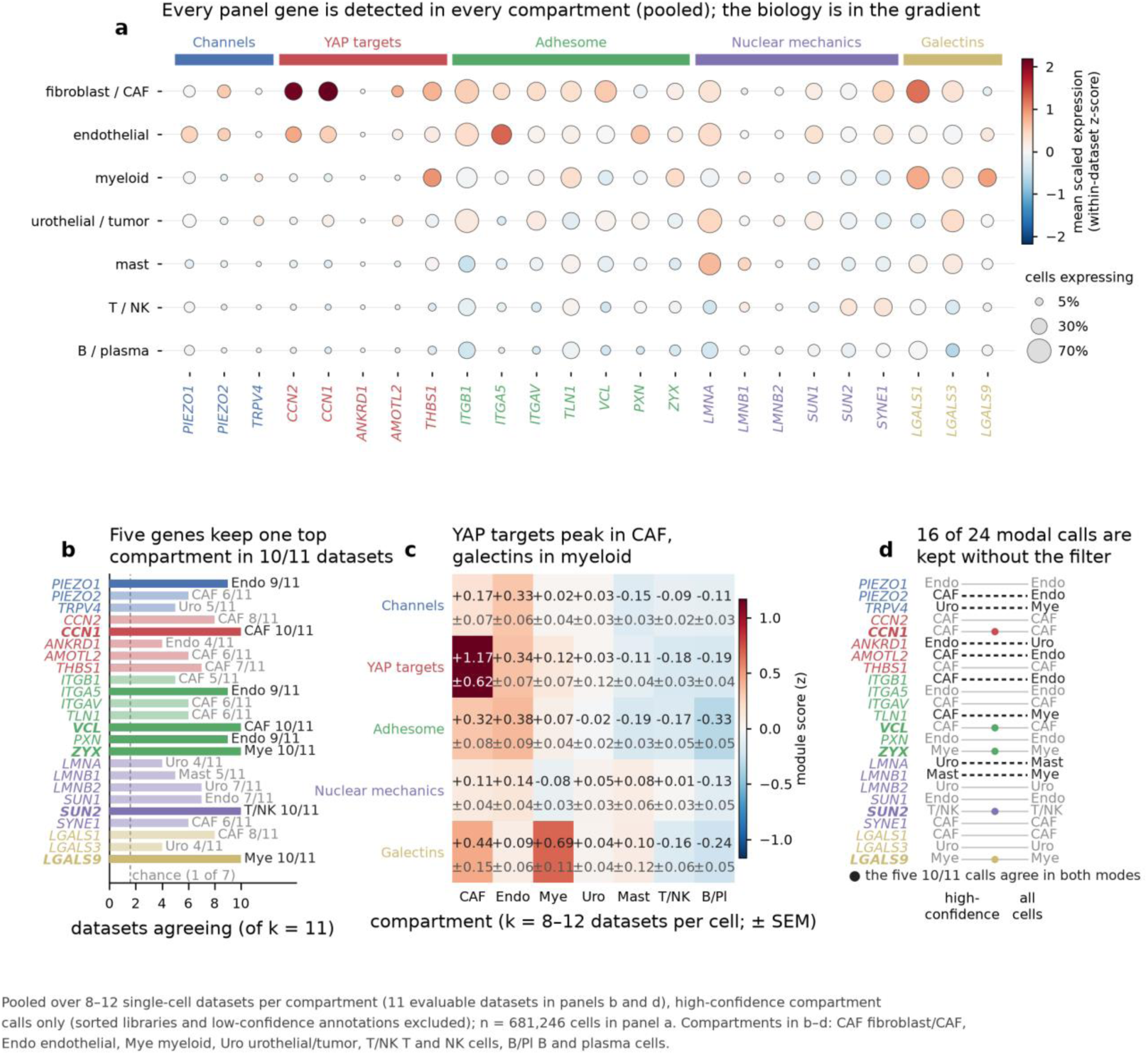
Which cells carry the machinery. (a) Fraction of cells expressing (dot size) and mean scaled expression (color) for the 24 panel genes across seven compartments, pooled over 8 to 12 datasets per compartment, high-confidence annotated cells. (b) Cross-dataset consistency of the top-expressing compartment per gene, over the 11 datasets evaluable for every gene. (c) Module-by-compartment pooled means with between-dataset SEM. (d) Robustness of the modal compartment call to the annotation-confidence filter.

Pooled over datasets, YAP-target output is highest in fibroblasts and CAFs (+1.17 SD), which is where mechanically activated YAP signaling is best characterized (43); galectins are highest in myeloid cells (+0.69); the adhesome and channel modules are highest in endothelium (+0.38, +0.33). T/NK and B/plasma cells fall below dataset average for every module (Figure 7c). Using all cells, 16 of 24 genes keep the same modal compartment, and all five of the 10-of-11 calls are identical either way (Figure 7d; Supplementary Tables S19-S20).

### 3.8 Inside the immune compartment the machinery is a myeloid program

Within each library we took the difference in mean scaled expression between myeloid and T/NK cells (Figure 8a). Across 144 libraries from 12 datasets, 21 of the 30 features tested are significantly higher in myeloid cells: *LGALS9* +1.05 (95% CI +0.96 to +1.14; positive in 142 of 144 libraries; q = 3.6 x 10^-50), *THBS1* +0.97, *LGALS1* +0.93, *LGALS3* +0.74 (139 of 144), *ZYX* +0.47, *ITGAV* +0.44, *LMNA* +0.35 (+0.28 to +0.43; q = 5.6 x 10^-17) and *TRPV4* +0.24 (Supplementary Table S23). Three run the other way, higher in T/NK cells: *SYNE1* -0.52, *SUN2* -0.43 and the nuclear module as a whole -0.10. The rest do not differ. The bias is strong and directional without being uniform, and the two nuclear-mechanics exceptions are themselves informative.

**Figure 8.**
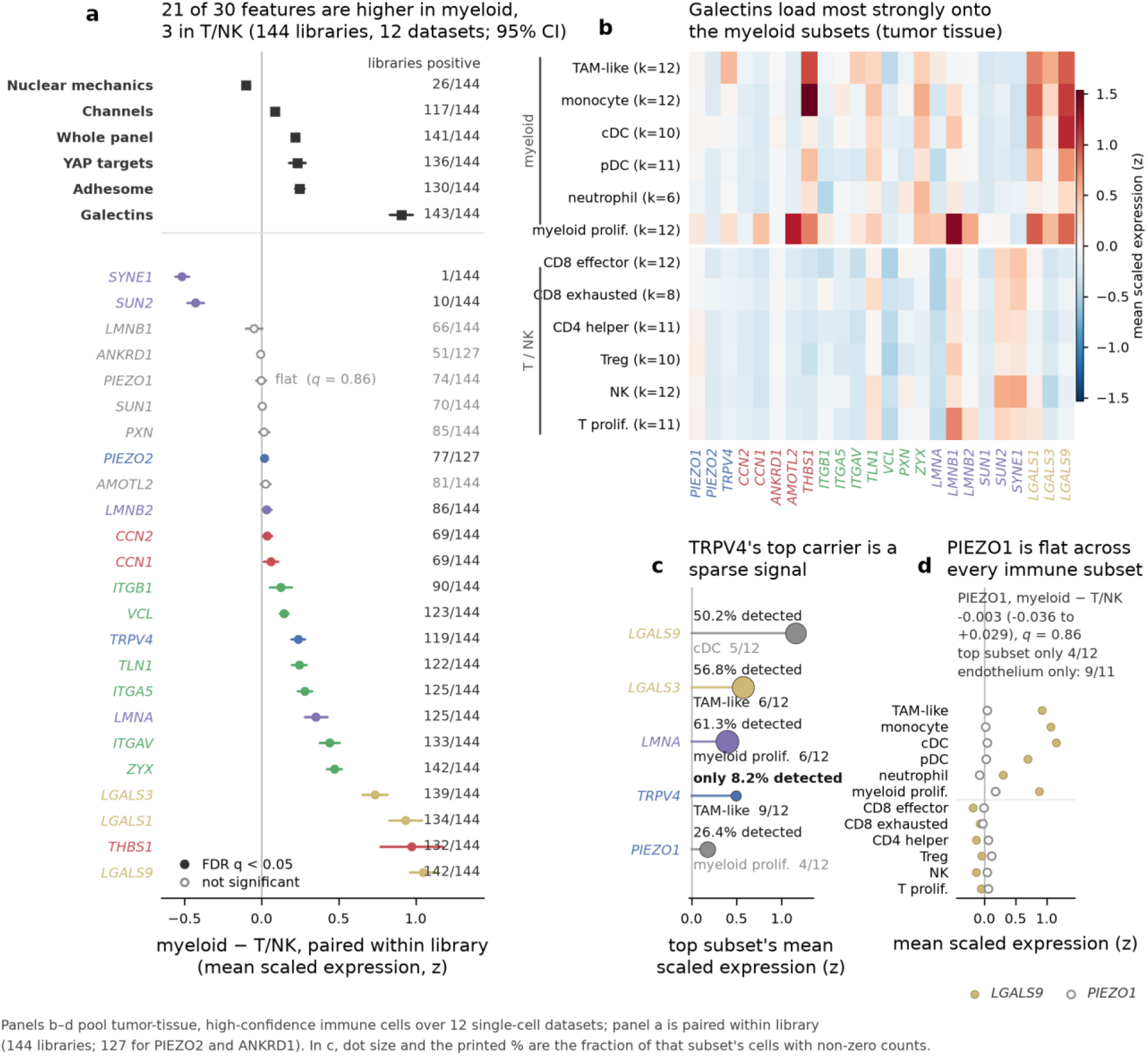
Inside the immune compartment the machinery is a myeloid program. (a) Paired within-library difference in mean scaled expression between myeloid and T/NK cells across 144 libraries from 12 datasets, with the number of libraries positive; *PIEZO1* is flat. (b) Panel genes across 12 immune subsets, tumor tissue, high-confidence cells; the galectins load most strongly onto the myeloid subsets. (c) Principal carrier subset for selected genes shown together with the fraction of cells in that subset expressing the gene, which is what makes *TRPV4*’s TAM ranking a sparse signal. (d) The *PIEZO1* exception.

Resolving further, the principal carriers are the mononuclear phagocyte system. *LGALS9* peaks in conventional dendritic cells (+1.15), then monocytes (+1.07) and tumor-associated macrophages (+0.93). *LGALS3* peaks in TAMs (+0.57, expressed in 57% of TAM cells). *LMNA* peaks in proliferating myeloid cells (Figure 8b, 8c; Supplementary Tables S21-S22). Every lymphoid subset sits below dataset average for *LGALS3*, *LGALS9* and *LMNA*.

*TRPV4*, a channel with an established role in macrophage function (44), has its highest subset mean in TAMs, where it tops the ranking in 9 of 12 datasets, but it is detected in only 8.2% of TAM cells; the mean sits on a sparse signal and says little about typical cells. *PIEZO1* is the gene a mechanical hypothesis would most want to find in macrophages, and it has a demonstrated role in human T cell activation (45), and it is flat between myeloid and lymphoid cells (-0.003, 95% CI -0.036 to +0.029, q = 0.86), has no stable top subset (modal in only 4 of 12 datasets), and is consistent only in endothelium (Figure 8d). *PIEZO1* does not mark an immune population here.

### 3.9 Polarization lean is reproducible but small; tissue context is usually larger

Within myeloid cells, panel expression tracks macrophage polarization lean in a direction that reproduces across libraries. *ITGAV* (ρ = -0.119, 95% CI -0.143 to -0.094, q = 8.6 x 10^-16, negative in 107 of 138 libraries), *LMNA* (-0.071), *TRPV4* (-0.060) and *LGALS3* (-0.037) lean M2; *LMNB1* (+0.132, q = 1.6 x 10^-27, positive in 123 of 142), *LGALS1* (+0.073) and *VCL* (+0.065) lean M1 (Figure 9a). The library-level contrast agrees in sign with the per-cell estimate for all 12 features significant in both analyses, and for 25 of all 30; the five that disagree are null in at least one analysis (Figure 9b; Supplementary Table S24). The panel genes and the polarization-scoring genes are disjoint sets, so the association is not circular. It is small. A pooled correlation of at most 0.13 in absolute value leaves polarization state accounting for about 2% of the variance in any panel gene.

**Figure 9.**
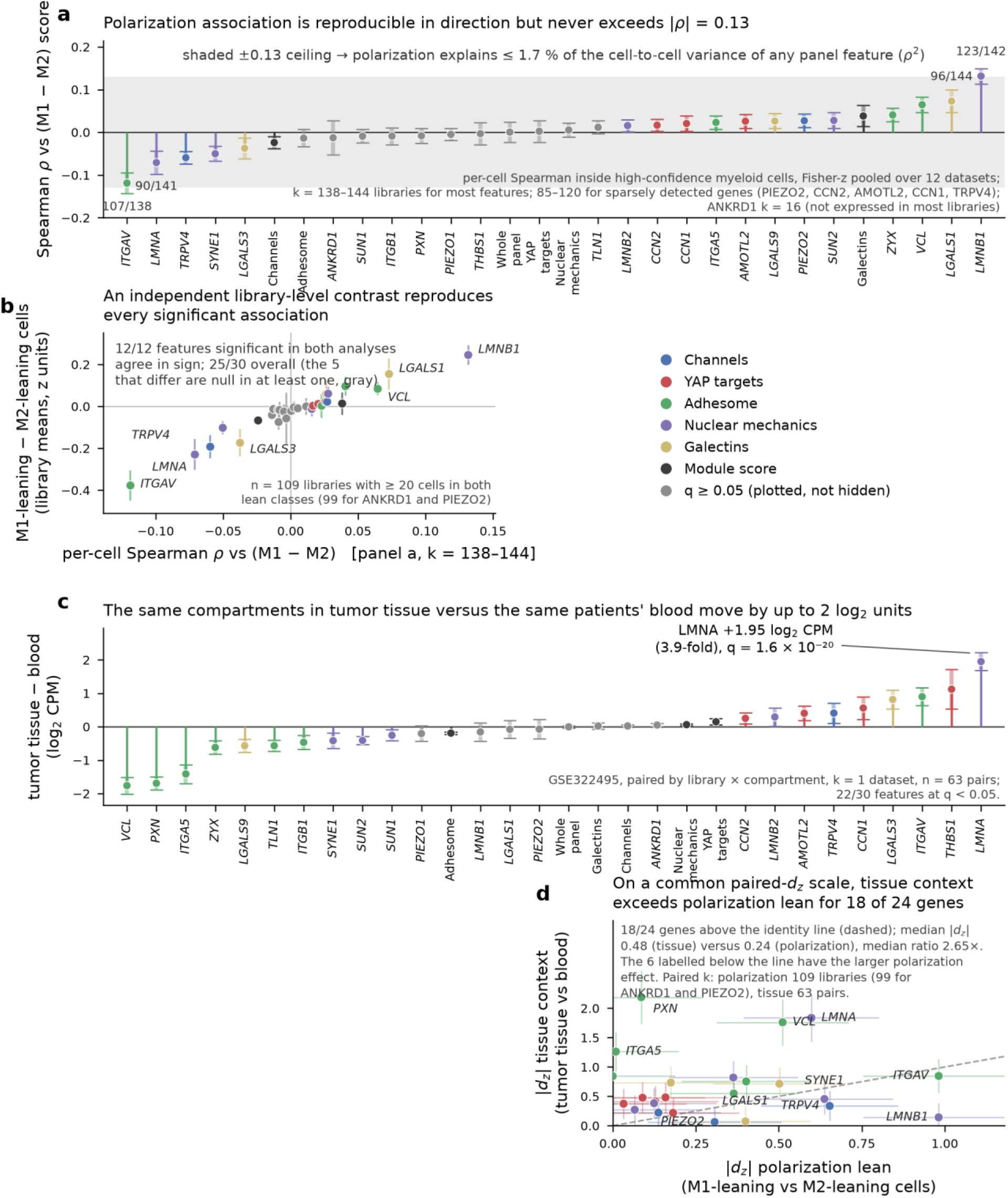
Polarization lean is reproducible but small; tissue context is usually larger. (a) Fisher-z pooled per-cell Spearman correlation of each feature with the difference between M1-like and M2-like scores, with the ±0.13 ceiling marked; k is 138 to 144 libraries for most features, 85 to 120 for the sparsely detected genes and 16 for *ANKRD1*. (b) The independent library-level contrast between M1-leaning and M2-leaning cells plotted against (a). (c) Tumor tissue minus blood in the same patients, 63 paired library-by-compartment comparisons in GSE322495. (d) Both contrasts restated as a paired Cohen’s dz, the only scale on which they can be compared: tissue context (63 pairs) against polarization lean (109 libraries, 99 for *ANKRD1* and *PIEZO2*), with the identity line. Anatomy is the larger effect for 18 of the 24 genes measurable both ways; six genes, among them *TRPV4*, *ITGAV* and *LMNB1*, separate M1-leaning from M2-leaning cells more sharply than they separate tissue from blood.

The comparison that produces large effects is anatomical. GSE322495 sequenced tumor tissue and blood from the same patients, and tissue residence shifts the machinery substantially, in both directions, across 63 paired library-by-compartment comparisons: 22 of 30 features differ at q < 0.05, 11 higher and 11 lower in tissue. *LMNA* (+1.95 log2 CPM, 95% CI +1.68 to +2.22, q = 1.6 x 10^-20), *THBS1* (+1.12), *ITGAV* (+0.90), *LGALS3* (+0.82), *CCN1* (+0.56) and *TRPV4* (+0.41) are higher in tissue, whereas *VCL* (-1.76), *PXN* (-1.69) and *ITGA5* (-1.41) are lower (Figure 9c; Supplementary Table S25). The two contrasts are measured in different units, a log2 expression difference against a correlation coefficient, so we restated both as a paired Cohen’s dz: polarization lean over 109 libraries, tissue over the 63 paired comparisons (Figure 9d; Supplementary Table S35). On that common scale anatomy is the larger effect for 18 of the 24 genes measurable both ways, with a median |dz| of 0.48 against 0.24 and a median ratio of 2.6. The exceptions are informative rather than negligible: *ITGAV*, *SYNE1*, *TRPV4*, *LMNB1*, *LGALS1* and *PIEZO2* separate M1-leaning from M2-leaning cells more consistently than they separate tissue from blood.

### 3.10 Relative compartment positioning shifts in tumor; the machinery does not track infiltration in space

We built a healthy-donor bladder baseline from three independent donor series, 104,528 cells after quality control of which 51,815 carry a confident compartment call, and asked how far tumor datasets sit from it. The relative position of the machinery shifts reproducibly: of 168 compartment-by-gene deviations tested across 6 to 9 independent tumor datasets, 79 are non-zero at q < 0.05 and 32 of those also exceed 0.4 SD (Figure 10a, 10b; Supplementary Table S26). The largest consistent shifts are *ITGA5* up in every compartment (urothelial +0.53, myeloid +0.61, T/NK +0.48), *SYNE1* up in myeloid (+0.54) and T/NK (+0.61), *LMNB1* down in T/NK (-0.48), B/plasma (-0.55) and endothelium (-0.31), *PIEZO1* up in urothelial cells (+0.22) and CAFs (+0.20), and *TRPV4* down in urothelial cells (-0.45). The last two recapitulate at single-cell resolution the opposing bulk stage directions of section 3.3. A single-nucleus-only sub-analysis agrees in sign for all of them.

**Figure 10.**
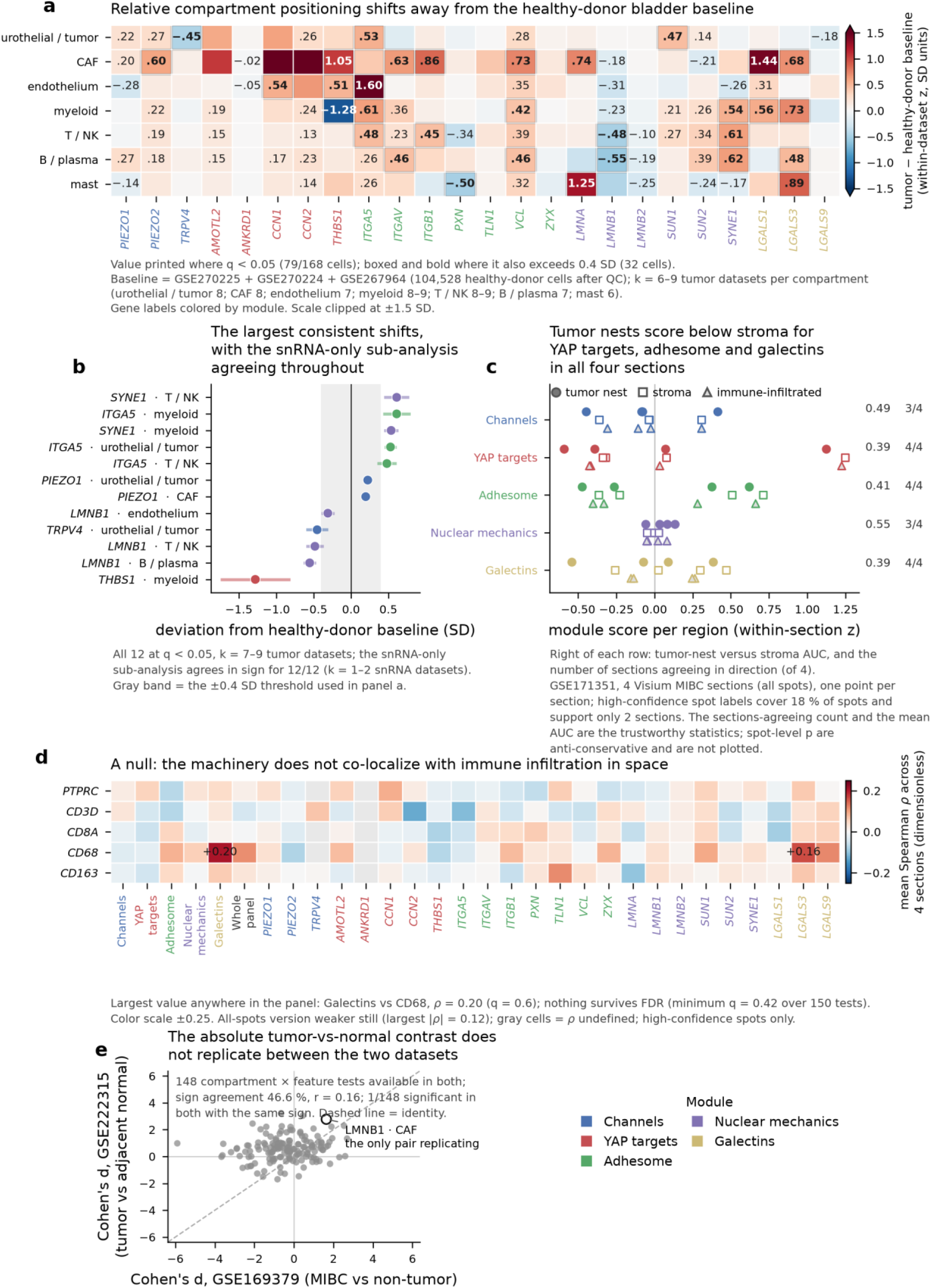
Relative compartment positioning shifts in tumor; the machinery does not track infiltration in space. (a) Deviation of each compartment-by-gene combination from the healthy-donor bladder baseline. (b) The largest consistent shifts with their single-nucleus-only agreement. (c) Module scores per spatial region in each of four Visium sections of muscle-invasive tumor, with the number of sections agreeing in sign; computed over all spots, because tumor-nest spots survive the confidence filter in only two sections. (d) Correlation of module and gene scores with immune markers across sections: no co-localization survives correction. (e) The absolute tumor-versus-normal contrast, Cohen’s d in the two datasets that carry internal non-tumor libraries, which do not agree. Panels (a) and (b) are relative positioning: each value is a within-dataset z score, so a shift means a compartment moved relative to the other compartments of its own dataset. Panel (e) asks the absolute question on the only two datasets that can answer it, and they disagree, so no absolute tumor-versus-normal increase is claimed anywhere in this work. Panels (c) and (d) are spot-level Visium; spot p-values are anti-conservative and are not plotted, the per-section direction count and the mean AUC are.

In the four Visium sections of muscle-invasive tumor, region contrasts are reproducible. YAP targets, galectins and the adhesome are lower in tumor nests than in stroma in all four sections, and the nuclear-mechanics module is higher in three of four, driven by *SUN1* and *LMNB2* (Figure 10c). These contrasts are computed over all spots, because tumor-nest spots survive the high-confidence annotation filter in only two of the four sections. Spatial co-localization with immune infiltration is absent at this resolution: the largest mean correlation between any module score and *PTPRC*, *CD3D*, *CD8A*, *CD68* or *CD163* across the four sections is ρ = 0.20, and nothing survives correction (Figure 10d; Supplementary Table S28).

Every claim in this section is about relative positioning. The absolute version of the question, pseudobulk tumor versus non-tumor within the two datasets that contain both, does not replicate between them (sign agreement 46.6%, correlation of Cohen’s d r = 0.16, one of 148 tests significant in both with the same sign), so we make no claim about absolute level (Figure 10e).

### 3.11 The BCG axis is null at currently available power

The clinical motivation for this study was the possibility that repeated intravesical BCG remodels the mechanical machinery of the tumor and its infiltrate. We cannot detect such remodelling in the data that exist, and we can bound how large an effect would have escaped us (Figure 11). We ran 2,512 library-level pseudobulk tests across the three datasets carrying per-sample BCG annotation: GSE269877 (14 BCG-naive versus 13 BCG-recurrent libraries) (46), GSE322495 (naive, responsive and unresponsive, in tumor tissue and blood) and GSE270296 (5 treated versus 7 untreated); the provenance of each BCG label is given in Supplementary Table S12. The smallest q-value anywhere is 0.303 (Supplementary Table S27). In GSE269877 the recurrent-versus-naive comparison yielded a minimum q of 0.92 with 2 of 205 tests nominally significant, fewer than chance (Figure 11a, 11b). Applying the authors’ own doublet and low-quality flag changes nothing (high-confidence cells: effect sizes r = 0.81, 89% sign agreement, minimum q = 0.95; all cells: r = 0.82, 90%, minimum q = 0.92).

**Figure 11.**
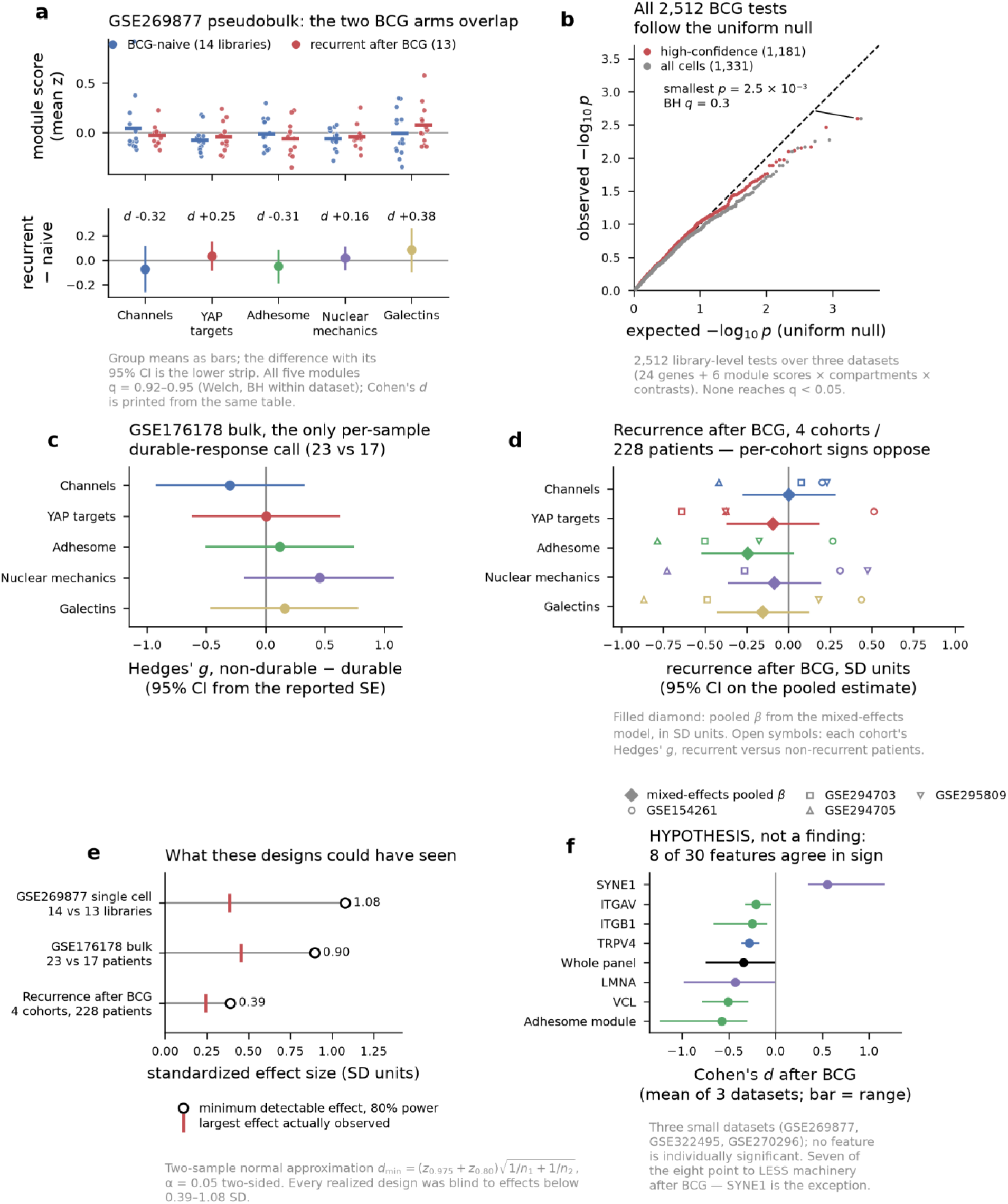
The BCG axis is null at currently available power. (a) Per-library pseudobulk module scores in GSE269877, 14 BCG-naive versus 13 BCG-recurrent libraries; the plotted interval is the CI of the mean difference, with Cohen’s d printed. (b) The 2,512 single-cell BCG test p-values against the uniform expectation; the minimum Benjamini-Hochberg q over the family is 0.303. (c) Bulk: GSE176178 non-durable versus durable responders, 23 against 17 patients. (d) Recurrence after BCG across four cohorts and 228 patients. The diamond is the pooled mixed-effects β, in standard-deviation units; the open symbols are each cohort’s Hedges’ g between recurrent and non-recurrent patients. The two are close in meaning but not computed the same way, and their per-cohort signs oppose. (e) Minimum effect detectable at 80% power for each realized design, with the largest observed effect marked. (f) The eight features whose direction is concordant across the three BCG datasets, shown as a hypothesis and not a finding; seven point to less machinery after BCG, *SYNE1* to more.

The bulk data agree. In GSE176178, the only cohort with a true per-sample durable-response call, no module separates 17 durable from 23 non-durable responders (largest effect, nuclear mechanics, g = +0.45 ± 0.32) (Figure 11c), and a mixed-effects model of recurrence after BCG across four cohorts and 228 patients is null for all five modules, with per-cohort estimates in opposite directions (largest, adhesome, β = -0.24 SD, 95% CI -0.51 to +0.03) (Figure 11d; Supplementary Table S13).

The null is bounded. At the realized sample sizes, standardized effects below g = 1.08 (14 versus 13 libraries), g = 0.90 (23 versus 17 patients) and g = 0.39 (the 228-patient pooled recurrence model) could not have been detected at 80% power with a two-sided alpha of 0.05 (Figure 11e). One directional hint is worth recording as a hypothesis: 8 of 30 features are sign-concordant across the three BCG datasets. Seven point the same way, to *less* machinery after BCG exposure (adhesome module mean d = -0.58, *VCL* -0.51, *LMNA* -0.43, the whole-panel score -0.34, *TRPV4* -0.28, *ITGB1* -0.25, *ITGAV* -0.21). The eighth, *SYNE1*, is concordantly positive (+0.56) (Figure 11f). Testing that hypothesis needs a purpose-built cohort, not a reanalysis.

### 3.12 The panel is not prognostic in these data

No module was associated with recurrence, progression, disease-specific survival or overall survival after correction for multiple testing, in the GEO cohorts or in TCGA-BLCA. The strongest estimates were overall survival for nuclear mechanics (HR 1.24 per SD, 95% CI 0.99 to 1.54, 4 cohorts, 185 patients, 90 deaths) and the adhesome (1.21, 0.98 to 1.50), and disease-specific survival for the adhesome in a single cohort (1.46, 1.04 to 2.05, 85 patients, 25 events). None survives FDR correction (Supplementary Table S16). TCGA overall survival points the same way and is equally weak (YAP targets HR 1.20, 1.02 to 1.40, FDR 0.13) (Figure 5b). The stage dependence of the machinery does not translate into independent prognostic information at these sample sizes.

### 3.13 Public single-cell data cannot say whether the myeloid program is stage-graded

The two halves of this paper do not meet, and the reason is annotation rather than biology. We extracted per-library clinical annotation from the GEO sample records of all 13 single-cell and spatial accessions, recording for each library the evidence behind its stage call (Supplementary Table S33). Of 185 tumor libraries, 36 in three accessions carry a per-sample T category (35 of them a stated stage, 19 T1, 13 T2+, 2 Ta and 1 CIS); a further 91 carry only a series-level non-muscle-invasive or muscle-invasive class, and 58 carry nothing usable. Two series look more informative than they are: the T1, T2 and T3 tokens in GSE293189 library names are tumor-piece indices rather than T categories, and the stage field of GSE277524 holds primary or recurrence.

Within the myeloid compartment this leaves 87 pseudobulk libraries from 7 datasets, 27 of them staged. At three or more libraries per group, no dataset contains both a non-muscle-invasive and a muscle-invasive myeloid sample, so the contrast is not estimable within datasets; relaxed to two, the smallest Benjamini-Hochberg q across 30 features is 0.90, and the minimum detectable Hedges’ g at 80% power is 2.62. A Ta to T1 to T2+ trend pooled over the two datasets that permit it (17 myeloid libraries) leaves nothing below a q of 0.42, with a power floor of |r| = 0.82 (Supplementary Table S34). In the fibroblast compartment, where YAP targets peak, the ordinal-stage trend is not estimable at all, since no dataset reaches six CAF libraries spanning two stage levels; the coarser muscle-invasive contrast can be fitted within two datasets of five libraries each and returns nothing (smallest q = 0.96).

An effect would have to be implausibly large to be visible here, so the absence of one is a statement about public data coverage and not about the biology. Answering the question needs a cohort with per-sample stage, outcome and single-cell resolution together.

## 4 Discussion

### 4.1 What the data establish

Three statements survive this analysis. The first is that one component of the machinery, YAP/TAZ transcriptional output, is quantitatively stage-graded in human bladder tumors: pooled g = +1.08 between muscle-invasive and non-invasive papillary disease, I² = 0% across seven platforms, already a third of its full size at the Ta-to-T1 step, and reproduced as a within-muscle-invasive sub-gradient in TCGA-BLCA. An effect that large with no detectable heterogeneity across independently collected cohorts is unusual, and it is the only module in the panel that a size-matched random gene set does not reproduce. Three other modules also rise. None survives a random-set comparison or adjustment for stromal content, so we describe them as tracking tumor composition. Even for YAP targets, roughly 70% of the gradient is composition, leaving a smaller but significant stroma-independent component (+0.33). Whether stromal content is a confounder or a step in the same process is not decidable from these data: tumors recruit and activate stroma as they invade, and fibroblasts are where YAP targets peak at single-cell resolution, so adjusting for stroma may remove part of the biology along with the artifact. We report both the adjusted and the unadjusted estimate throughout.

The second is that within the immune compartment the machinery is a myeloid program. Two independent routes say so. Bulk deconvolution places the modules nearer to monocytic than to T-cell content after controlling for stage, and a paired within-library comparison across 144 single-cell libraries shows myeloid cells carrying more of most panel features than T/NK cells, with dendritic cells, monocytes and TAMs the principal carriers of the galectins and *LMNA*. For a mechanically framed hypothesis about tumor immunology, this is the compartment to study, and galectin-9, galectin-3 and lamin A/C are the transcripts that carry the signal, galectin-9 being the one with an established immunoregulatory role in this setting (47).

The third is that the panel is neither a BCG-response readout nor prognostic at the sample sizes public data currently supply. We report both as nulls with their detectable-effect bounds. Public single-cell data cannot say whether the myeloid program itself is stage-graded, because only three accessions record a per-sample T category and no dataset holds both non-muscle-invasive and muscle-invasive libraries in the myeloid compartment at usable depth (section 3.13).

### 4.2 The channel dissociation and why a single score would have hidden it

The channel module’s flat pooled estimate averages *PIEZO1* rising with stage against *PIEZO2* and *TRPV4* falling. The direction makes sense. *TRPV4* and *PIEZO2* are part of the urothelial distension-sensing apparatus that releases ATP during bladder filling (21, 22), a differentiated function invasive tumors would be expected to lose, and *TRPV4* also falls in the urothelial compartment at single-cell resolution against a healthy-donor baseline. *PIEZO1* runs the other way. Although it too contributes to urothelial stretch sensing (19–21), it is the channel most associated with sensing substrate stiffness (1) and mechanical force in innate immune cells (48), and with myeloid and endothelial mechanoresponse, and it rises both with stage in bulk and in urothelial cells and CAFs relative to healthy bladder. Collapse that gene set into one score, as is common practice, and the report reads “no change in mechanosensitive channels” for a tissue in which the channels are diverging. Holding tumor composition constant sharpens the point: the module is not flat but falling (-0.42 at fixed stromal content), so what looks like stability is a stromal dilution of a declining epithelial channel program. The same caution applies to the galectin and nuclear modules, whose genes are close to mutually uncorrelated in these cohorts.

*PIEZO1* needs a specific comment, because it is the gene a mechanical hypothesis would most like to find in macrophages. In these data it does not mark an immune population. It is flat between myeloid and lymphoid cells, has no stable top immune subset, and its only reproducible compartment signal is endothelial (49, 50). That does not contradict reports of *PIEZO1*-dependent macrophage mechanosensing (1, 48): transcript abundance is a poor proxy for channel activity, and a channel can be decisive at low and uniform expression. It does mean transcriptional data cannot be used to argue that *PIEZO1* is enriched in tumor myeloid cells.

### 4.3 Context usually beats phenotype

For experimental design, the most actionable result is the comparison between polarization lean and anatomical context. Polarization lean is associated with panel expression reproducibly and in a sensible direction, *ITGAV*, *LMNA*, *TRPV4* and *LGALS3* toward M2 and *LMNB1*, *LGALS1* and *VCL* toward M1, but it explains at most about 2% of the variance. Moving the same patient’s immune cells from blood into tumor tissue changes *LMNA* by nearly two log2 CPM, and on a common paired-dz scale anatomy is the larger effect for 18 of 24 genes, by a median factor of 2.6. An experiment that sorts macrophages into M1 and M2 and asks how their mechanical machinery differs is, for most of this panel, measuring a smaller effect sitting on a larger one, and the larger one is tissue residence (51). The six genes that run the other way, among them *TRPV4*, *ITGAV* and *LMNB1*, are the ones for which polarization is the better-powered comparison. When the question is mechanical, the tissue a macrophage sits in deserves at least as much experimental attention as the polarizing cytokines it is given.

### 4.4 Why the BCG axis is empty, and what would fill it

The BCG null describes the available data, not the biology. One public bulk cohort (n = 40) carries a true per-sample durable-response call, and the three single-cell datasets with per-sample BCG annotation contribute 27, 21 and 14 libraries. At those sizes only very large standardized effects were detectable. Seven sign-concordant features point to less machinery after BCG: the adhesome module, *VCL*, *LMNA*, *TRPV4*, *ITGB1*, *ITGAV* and the whole-panel score. That is a hypothesis of the right shape, since repeated inflammation and healing might reduce adhesion transcripts in residual tumor, but the eighth concordant feature, *SYNE1*, moves the other way and the account does not cover it. The experiment it motivates is a purpose-built cohort of paired pre- and post-BCG tissue with per-sample response adjudication and single-cell resolution of the myeloid compartment (52).

### 4.5 Limitations

The cohorts pooled here are heterogeneous by construction, spanning array and sequencing platforms with different normalizations, so all pooling was performed on within-cohort standardized values and platform-specific probe coverage is reported rather than imputed. Patient-level independence could be established for only six of the replicated cohorts; the remainder carry no patient field in GEO, and 93 Lund patient identifiers are shared between two of the pooled matrices, which leave-one-cohort-out bounds but does not eliminate. UROMOL2021 would have supplied an independent non-muscle-invasive validation cohort with Ta and T1 disease, but it is under controlled access and we did not obtain it. We used no substitute, so the Ta-referenced contrasts have no external replication, TCGA-BLCA having no Ta group. Cell-type annotation in the single-cell datasets carries variable confidence, which we report per dataset and use as a primary filter. The spatial conclusions rest on four sections of muscle-invasive disease with spot-level p-values that are anti-conservative, and we treat only the direction counts across sections as trustworthy. Bulk tissue reports a mixture, and we cannot separate a per-cell change from a change in cell composition within it. We report every stage effect with and without composition adjustment for that reason, and note that the adjustment itself may be removing biology, since stromal recruitment accompanies invasion. Sex and age could not be used as covariates for the muscle-invasive contrast: three of the seven contributing matrices record sex and one records age, and in that one matrix each variable is collinear with the contrast because the series recorded age only for the T2+ samples and sex only for the T1 and Ta samples. Public single-cell data cannot answer whether the myeloid program is stage-graded, for the coverage reasons set out in section 3.13. Everything reported here is transcript abundance. That is a necessary condition for a mechanical hypothesis, not a demonstration of mechanotransduction, and it says nothing about channel gating, adhesion maturation or nuclear force transmission as processes.

### 4.6 Conclusion

Human bladder tumors express the mechanosensing machinery throughout, deploy its YAP/TAZ output progressively with invasion depth in the one module-level signal that a random gene set does not reproduce, lose the *TRPV4* and *PIEZO2* channels while gaining *PIEZO1* as they invade, and concentrate galectin and lamin components in the mononuclear phagocyte compartment. Macrophage polarization state modulates this weakly. Residence in tumor tissue modulates it strongly. Response to intravesical BCG, the clinical axis that motivated the question, is not resolvable with public data at present, and we report it as a bounded null.

## Supporting information

Analysis code

## Data Availability Statement

All data analyzed in this study are publicly available. Bulk cohorts: GSE120736, GSE128959, GSE136401, GSE154261, GSE163899, GSE169455, GSE176178, GSE19915, GSE199471, GSE293398, GSE294703, GSE294705, GSE295809, GSE32548, GSE344756, GSE37815, GSE48075, GSE48276, GSE69795, GSE83586, together with GSE146870, GSE244895 and GSE5479, which were retrieved and are reported in the scope tables but excluded from the panel statistics for the reasons given in Methods. TCGA-BLCA was obtained through cBioPortal. Single-cell, single-nucleus and spatial datasets: GSE169379, GSE171351, GSE211388, GSE222315, GSE267964, GSE269877, GSE270224, GSE270225, GSE270296, GSE277524, GSE293189, GSE293860, GSE322495. UROMOL2021 (EGAS00001004693) is under controlled access and was not used. Analysis scripts and all result tables are provided as Supplementary Material (Tables S1-S35).

## Ethics Statement

This study is a secondary analysis of de-identified human transcriptome data already in the public domain. No new human material was collected and no identifiable participant information was accessed, so review by an institutional review board was not required. Each contributing study obtained its own ethical approval and participant consent, as stated in the respective original publications and database submissions; the accessions are listed in the Data Availability Statement.

## Author Contributions

W.C.: validation, investigation, and writing — review and editing. C.Z.: investigation. L.Y.: writing — review and editing. Y.Z.: data curation. Z.C.: conceptualization, methodology, software, visualization, supervision, and funding acquisition. The authors read and approved the submitted version.

## Funding

This work was supported by a Research Grant from the Feldstein Medical Foundation, and by a Stony Brook Cancer Center Pilot Award to ZC.

## Acknowledgements

We thank the investigators and the patients of every contributing study for depositing their data publicly, without which this analysis would not exist.

## Conflict of Interest

The authors declare that the research was conducted in the absence of any commercial or financial relationships that could be construed as a potential conflict of interest.

## Generative AI Statement

The authors declare that generative AI was used in the preparation of this work. An AI research assistant (Claude, Anthropic) was used within a sandboxed computational environment to execute the systematic GEO screen. All search strategies, inclusion and exclusion criteria, analytical decisions and interpretations were specified and reviewed by the authors, who verified every reported statistic against the deposited result tables and every citation against its source record, and who take full responsibility for the content of the publication.

## Supplementary Material

Supplementary Tables S1-S35 are provided as a separate archive with an index (‘SUPPLEMENTARY_TABLES_INDEX.md’). They comprise the triage decision for all 772 screened series (S1), the inventory of qualifying series (S2), the bulk cohort manifest and panel coverage (S3), the harmonized per-sample clinical annotation and its mapping rules (S4), the duplicate map and analysis scope (S5), panel-gene expression levels and module coherence (S6–S7), the stage meta-analysis with per-cohort estimates and leave-one-out sensitivity (S8–S11), the BCG annotation provenance and all BCG models (S12–S13, S27), deconvolution and module-composition correlations (S14–S15), prognostic models (S16), the TCGA-BLCA validation (S17), the single-cell manifest and quality control (S18), compartment and immune-subset profiles (S19–S23), polarization and tissue-context analyses (S24–S25), the healthy-donor baseline comparison (S26), the spatial analyses (S28), the background calibration against size-matched random gene sets (S29), the composition-adjusted stage meta-analysis (S30), the molecular-subtype scores and subtype-adjusted models (S31), the sex, age and proliferation sensitivity (S32), and the single-cell per-library clinical annotation with the stage contrasts it supports (S33-S34), and the polarization-versus-tissue comparison on a common paired-dz scale (S35). The analysis scripts that regenerate every table are deposited alongside.

## Notes

### Competing Interest Statement

The authors have declared no competing interest.

