## Supplementary Tables S1- S35 for "Mechanosensing machinery in human bladder tumors is a myeloid program": SUPPLEMENTARY_TABLES_INDEX.md

# Supplementary Material — Project H

Supplementary Tables S1–S35 accompany the manuscript. Each table is a plain-text CSV (or Markdown, where the
content is a report rather than a table); where a numbered table comprises several files they are lettered a, b, c.
All values were produced by the analysis scripts deposited with this work and are the same values the main-text
figures are drawn from; no figure recomputes a statistic.

| Table | Contents | File | Size (KB) |
|---|---|---|---|
| S1 | Triage decision for all 772 screened GEO series | `Table_S1__audit_triage_772series_v1.csv` | 156.1 |
| S2 | Inventory of the 174 qualifying human bladder-tissue expression series | `Table_S2_GEO_scan_bladder_inventory_v1.csv` | 133.7 |
| S3 | Bulk analysis matrices: platform, normalisation transform, sample count and panel-gene coverage | `Table_S3_a_MANIFEST.csv` | 10.0 |
|  |  | `Table_S3_b_cohort_panel_coverage_retained.csv` | 5.2 |
| S4 | Harmonised per-sample clinical annotation | `Table_S4_a_samples.csv` | 369.1 |
|  |  | `Table_S4_b_metadata_harmonisation_rules.md` | 6.2 |
| S5 | Cross-cohort duplicate map, exclusions and analysis scope | `Table_S5_a_overlap_map.csv` | 24.3 |
|  |  | `Table_S5_b_analysis_scope_and_exclusions.csv` | 2.5 |
|  |  | `Table_S5_c_cohort_inventory.csv` | 4.6 |
| S6 | Panel-gene expression level and detectability per cohort | `Table_S6_panel_expression_levels.csv` | 83.3 |
| S7 | Module internal consistency | `Table_S7_module_internal_consistency.csv` | 6.0 |
| S8 | Stage effect sizes per cohort | `Table_S8_stage_effectsizes_per_cohort.csv` | 173.4 |
| S9 | Pooled stage meta-analysis, module and gene level | `Table_S9_stage_meta_pooled.csv` | 57.4 |
| S10 | Leave-one-cohort-out sensitivity of the stage meta-analysis | `Table_S10_stage_meta_leave_one_out.csv` | 216.2 |
| S11 | Paired tumour versus adjacent-normal analysis, GSE293398 | `Table_S11_paired_tumour_normal_GSE293398.csv` | 6.9 |
| S12 | Provenance of the BCG annotation in each cohort | `Table_S12_bcg_annotation_provenance.csv` | 1.4 |
| S13 | BCG effect sizes per cohort and pooled mixed-effects models | `Table_S13_a_bcg_effectsizes_per_cohort.csv` | 9.1 |
|  |  | `Table_S13_b_bcg_mixed_effects.csv` | 2.4 |
|  |  | `Table_S13_c_bcg_meta_pooled.csv` | 4.4 |
| S14 | Deconvolved immune and stromal composition per patient | `Table_S14_a_deconvolution_per_patient.csv` | 890.9 |
|  |  | `Table_S14_b_deconvolution_signature_overlap.csv` | 0.5 |
|  |  | `Table_S14_c_deconvolution_marker_coverage.csv` | 10.8 |
| S15 | Module by immune-population partial correlations, pooled and per cohort | `Table_S15_a_module_immune_correlation_pooled.csv` | 33.0 |
|  |  | `Table_S15_b_module_immune_correlation_per_cohort.csv` | 238.8 |
|  |  | `Table_S15_c_module_immune_correlation_leave_one_out.csv` | 157.1 |
| S16 | Prognostic models per cohort and pooled | `Table_S16_a_prognosis_per_cohort.csv` | 16.1 |
|  |  | `Table_S16_b_prognosis_pooled.csv` | 5.4 |
|  |  | `Table_S16_c_prognosis_excluded_endpoints.csv` | 0.5 |
| S17 | TCGA-BLCA validation | `Table_S17_a_tcga_stage_effectsizes.csv` | 9.8 |
|  |  | `Table_S17_b_tcga_vs_geo_stage_sidebyside.csv` | 11.8 |
|  |  | `Table_S17_c_tcga_vs_geo_module_immune_sidebyside.csv` | 13.1 |
|  |  | `Table_S17_d_tcga_survival.csv` | 0.9 |
|  |  | `Table_S17_e_tcga_validation_limitations.csv` | 0.4 |
| S18 | Single-cell dataset manifest, quality control and panel-gene coverage | `Table_S18_a_MANIFEST.csv` | 5.3 |
|  |  | `Table_S18_b_QC_report.md` | 25.0 |
|  |  | `Table_S18_c_panel_coverage.csv` | 0.9 |
| S19 | Panel gene by compartment, pooled across datasets | `Table_S19_a_compartment_x_gene_pooled.csv` | 41.9 |
|  |  | `Table_S19_b_compartment_x_module_pooled.csv` | 8.5 |
| S20 | Cross-dataset consistency of the top-expressing compartment | `Table_S20_compartment_consistency_by_gene.csv` | 14.6 |
| S21 | Panel gene by immune subset | `Table_S21_a_immune_subset_x_gene_pooled.csv` | 33.9 |
|  |  | `Table_S21_b_immune_subset_x_module.csv` | 159.3 |
| S22 | Principal carrier subset per gene | `Table_S22_immune_subset_principal_carriers.csv` | 24.5 |
| S23 | Paired myeloid minus T/NK difference across 144 libraries | `Table_S23_myeloid_vs_TNK_library_paired.csv` | 3.6 |
| S24 | Macrophage polarisation association | `Table_S24_a_polarisation_association_meta.csv` | 3.1 |
|  |  | `Table_S24_b_polarisation_lean_contrast.csv` | 3.3 |
| S25 | Tumour tissue versus blood, GSE322495 | `Table_S25_GSE322495_tissue_vs_blood.csv` | 2.7 |
| S26 | Deviation from the healthy-donor bladder baseline, and failure of the absolute contrast to replicate | `Table_S26_a_tumour_vs_normal_baseline_deviation.csv` | 19.2 |
|  |  | `Table_S26_b_tumour_vs_nontumour_replication.csv` | 10.8 |
| S27 | All 2,512 library-level BCG contrasts, with doublet-filter sensitivity and cross-dataset concordance | `Table_S27_a_bcg_pseudobulk_contrasts.csv` | 419.1 |
|  |  | `Table_S27_b_bcg_GSE269877_doublet_sensitivity.csv` | 72.5 |
|  |  | `Table_S27_c_bcg_cross_dataset_meta.csv` | 6.3 |
|  |  | `Table_S27_d_GSE269877_sample_map.csv` | 6.8 |
| S28 | Spatial region contrasts and module-immune correlations, GSE171351 | `Table_S28_a_spatial_region_contrasts.csv` | 31.3 |
|  |  | `Table_S28_b_spatial_region_module_scores.csv` | 9.1 |
|  |  | `Table_S28_c_spatial_module_immune_correlation.csv` | 58.7 |
| S29 | Background calibration: each module's pooled effect against 5,000 size-matched random gene sets, unadjusted and composition-adjusted | `Table_S29_background_panel_calibration.csv` | 35.0 |
| S30 | Composition-adjusted stage effects, module and gene level, three adjustment sets with matched unadjusted fits | `Table_S30_stage_composition_adjusted.csv` | 346.5 |
| S31 | Molecular subtype: luminal-minus-basal score per sample, and subtype association and adjustment | `Table_S31_a_subtype_score_per_sample.csv` | 412.2 |
|  |  | `Table_S31_b_subtype_association_and_adjustment.csv` | 439.9 |
| S32 | Covariate sensitivity: proliferation, sex and age, with matched unadjusted fits | `Table_S32_covariate_sensitivity.csv` | 174.9 |
| S33 | Per-library clinical annotation of the 13 single-cell and spatial accessions | `Table_S33_sc_library_clinical_annotation.csv` | 75.9 |
| S34 | Single-cell stage contrasts: myeloid, by compartment, and composition versus expression | `Table_S34_a_sc_stage_myeloid_contrasts.csv` | 347.3 |
|  |  | `Table_S34_b_sc_stage_by_compartment.csv` | 883.0 |
|  |  | `Table_S34_c_sc_stage_composition_vs_expression.csv` | 23.1 |
| S35 | Polarization lean and tissue context restated as paired Cohen's dz on one scale | `Table_S35_polarisation_vs_tissue_common_scale.csv` | 3.3 |
