## Supplementary Tables S1- S35 for "Mechanosensing machinery in human bladder tumors is a myeloid program": Table_S4_b_metadata_harmonisation_rules.md

# Clinical metadata harmonisation rules — Project H bulk cache

Built 2026-11-03 from `H/数据/_audit_geo_detail.json` (per-sample GEO
characteristics captured during the two-week GEO scan) plus, for GSE5479 only, the series
supplementary file `GSE5479_clinical_information.txt`. **No value was inferred from the
publication text or from any other cohort.** Anything a series does not state is NA /
`other_NA` / `"NA"`.

Output: `cache_matrices/samples.csv` — one row per GEO sample of the 23 Tier-1 bulk series
(3,555 rows). `in_cached_matrix` = 1 when that GSM is a column of one of the cached
gene-level matrices (3,452 rows; the 103 missing are the aCGH-DNA samples of GSE19915 on
GPL4723, which carry no expression data).

## Column rules

| column | rule |
|---|---|
| `cohort` | GEO series accession |
| `gsm` | GEO sample accession — the join key to every cached matrix column |
| `sample_title` | `!Sample_title` verbatim |
| `platform_id` | GPL of that sample |
| `in_cached_matrix` | 1 if the GSM appears as a column of a cached `*_gene_log2.tsv.gz` |
| `tissue_type` | `normal` if the tissue/histology/source field says normal; `tumour` if it says tumour / carcinoma / cancer / NMIBC; `other` otherwise (5 metastatic GSE344756 samples, 1 non-bladder sample — see Caveats) |
| `stage_raw` | the stage string exactly as GEO gives it (field name differs per series: `tumor stage`, `stage`, `cstage`, `pstage`, `clinical tnm-staging`, `stage and grade`, `t stage`, `cell type`) |
| `stage_group` | `normal` when `tissue_type==normal`; else first `T`-token of `stage_raw`: `Ta`→**Ta**, `T1`→**T1**, `T2/T3/T4`→**T2plus**, `Tis/T0/Tx/absent`→**other_NA**. c- and p-prefixes are stripped before matching; the N and M components are ignored. |
| `grade_raw` | verbatim grade string |
| `grade_group` | `high` if the string contains G3 or "high"; `low` if it contains G1 or "low" (and not "high"); `G2_WHO1973` if it contains G2 (kept separate — WHO-1973 G2 is not assignable to the WHO-2004 low/high dichotomy); else `NA` |
| `bcg_status` | `naive` / `treated` / `responder` / `nonresponder` / `NA` — per-cohort rules below |
| `outcome_recurrence` | 1/0 where the series states recurrence; NA otherwise |
| `outcome_progression` | 1/0 where the series states progression; NA otherwise |
| `outcome_survival_time` | months of follow-up / survival as given (GSE19915 follow-up months, GSE48075 & GSE48276 `survival (mo)`, GSE69795 `survival`, GSE37815 `survival month`, GSE154261 `months_follow_up`) |
| `outcome_survival_event` | 1 = death / uncensored; 0 = alive / censored |
| `sex` | M / F from `sex`, `gender`, `gender (female = 0)`; anything else NA |
| `age` | first number in the age field (years; GSE48075/GSE48276 give one decimal) |

## bcg_status per cohort (this is the field most easily over-read, so it is enumerated)

* **GSE176178** — `bcg response: Yes/No`, all patients BCG-treated → `responder` (17) / `nonresponder` (23).
* **GSE244895** — `treatment: Primary tumor` → `naive` (13); `treatment: BCG` → `treated` (22).
* **GSE199471** — `disease state: Primary tumor` → `naive` (14); `Recurrent tumor` / `Post-treatment` → `treated` (14).
* **GSE154261** — `treatment: BCG` or `maintenance_bcg: 1` → `treated` (73). The 26 radical-cystectomy samples get `NA`, not `naive`: the series does not say they were BCG-naive.
* **GSE295809** — `treatment: BCG` → `treated` (22). The 3 mitomycin samples are `NA` (intravesical therapy, but not BCG).
* **GSE294705 / GSE294703** — the series summaries state that the whole high-risk NMIBC cohort received intravesical BCG; no per-sample tag exists. Coded `treated` **at cohort level** (94 + 45). Responder status is NOT available; `recurrence(2>=)` is a recurrence flag, not a BCG-response call.
* **GSE37815** — `intravesical therapy: Yes/No` does not name the agent → `NA` for all, despite 15 "Yes".
* **GSE5479** — treatment is a covariate in the paper's Cox model but is not in any per-sample field → `NA`.
* **all other cohorts** → `NA` (no BCG field of any kind).

## Known per-cohort quirks handled explicitly

* **GSE294705 / GSE294703** — the submitter's characteristic *tags* are misassigned: `tissue` holds
  the sex, `cell line` holds the age in years, `cell type` holds the T stage. Parsed by position of
  the value, not by the tag name; the `tissue` tag is ignored for `tissue_type`.
* **GSE5479** — sample characteristics carry no clinical data ("can be found in a Series
  supplementary file"). Stage / grade / sex / age were joined from
  `GSE5479_clinical_information.txt` on the parenthesised array id inside the sample title
  (e.g. title `Bladder tumor 112-10 (45g1)` ↔ clinical `sample name` `112-10 (45g1)`);
  804/808 matched.
* **GSE344756** — stage is only given as the binary `tumor stage_(is_t2_higher)`; `1` → `T2plus`,
  `0` → `other_NA` (it means "Ta or T1", which the Ta/T1 split needs but does not resolve).
  Grade is the binary `tumor grade_(is_high_grade)`.
* **GSE83586** — stage and grade share one field (`pT2   G3`); both columns are parsed from it.
* **GSE163899 / GSE199471** — NMIBC cohorts with no T-stage field → `stage_group = other_NA`.
* **GSE19915** — `tat1 progress^to minv/cystectomy/dead` collapsed to `outcome_progression`
  (any `YES*` → 1, `NO` → 0).
* **GSE128959** — `primary, recurrence, or progression` collapsed to recurrence (rec=1,
  primary=0) and progression (prog=1, primary=0) flags; "rec" samples are NA for progression.

## Caveats a reader should carry forward

1. **GSM340542 in GSE37815 is not a bladder sample.** Its title is `Vav-Control MPP RNA-seq 1`
   and its characteristics describe mouse C57BL/6 Vav-CRE multipotent progenitor cells. It is a
   curation error inside that GEO series. Marked `tissue_type = other`; exclude it.
2. **5 GSE344756 samples are metastases** (mesentery, para-aortic node, iliopsoas, pancreas,
   liver), marked `tissue_type = other`.
3. `grade_group = G2_WHO1973` is a real category (n>0), not a missing value. Do not fold it into
   low or high without saying so.
4. Survival time units are months everywhere, but the endpoints differ (OS in GSE48075/GSE48276/
   GSE69795/GSE37815, disease-specific follow-up in GSE19915, follow-up only in GSE154261). Do not
   pool them.
