## Supplementary Tables S1- S35 for "Mechanosensing machinery in human bladder tumors is a myeloid program": Table_S18_b_QC_report.md

# Project H — single-cell / single-nucleus / spatial cache: QC report

Generated 2026-11-03. 13 datasets, 1,227,041 cells/spots after QC (from 1,345,010 loaded), 276 libraries.

## Method

Every submission was converted to `.h5ad` with raw counts in `.layers['counts']` (where the authors supplied counts), log1p(CP10K) in `.X`, and the authors' own annotation preserved verbatim under `obs['author_celltype']` / `obs['author_celltype_coarse']` (and `meta_*` for the clinical columns).

QC: cells with <200 detected genes or >20% mitochondrial counts (>5% for single-nucleus data, >30% for Visium spots) were removed, then genes detected in <3 cells. Doublets were flagged per library with scanpy's Scrublet (`obs['predicted_doublet']`, `obs['doublet_score']`) and are **flagged, not removed**, so later analyses can choose. Three submissions ship log-normalised matrices rather than counts; for those, normalisation and doublet detection were skipped and this is recorded in the manifest.

Compartment calling: Leiden clustering (resolution 1.0) on the top 2000 HVGs, then every marker gene standardised across cells, averaged within a signature, and averaged within a cluster; each cluster takes the signature it is most enriched for. Clusters with no positive marker evidence fall back to the majority per-cell argmax and are marked `cellwise_fallback` in `obs['compartment_confidence']`. Markers: EPCAM/KRT/UPK/PSCA (urothelial_tumour), COL1A1/COL1A2/DCN/LUM/PDGFRA/PDGFRB/FAP plus mural ACTA2/RGS5/MYH11 (fibroblast_CAF), PECAM1/VWF/CDH5/CLDN5 (endothelial), LYZ/CD68/ITGAM/CD14/C1QA-C/CSF1R (myeloid), CD3D/CD3E/CD2/TRAC/IL7R/NKG7/GNLY (T_NK), MS4A1/CD79A/CD79B/BANK1/MZB1/DERL3 (B_plasma; secreted Ig deliberately excluded as ambient-prone), TPSAB1/TPSB2/CPA3/MS4A2/KIT (mast).

Author-vs-marker agreement is the fraction of cells whose author label maps to the same compartment as the marker call, over cells whose author label could be mapped. The full cross-tabulation for each dataset is in `_qc/<GSE>_author_vs_marker.csv`; disagreements are recorded there, not overridden.

## Immune subclustering

Myeloid and T/NK compartments were re-clustered independently and labelled with the same enrichment rule:

- **TAM_like** — C1QA, C1QB, C1QC, APOE, APOC1, TREM2, MRC1, SELENOP, SLC40A1, MSR1, CD163, MAF
- **monocyte** — FCN1, S100A8, S100A9, S100A12, VCAN, EREG, LYZ, CD300E
- **cDC** — CD1C, FCER1A, CLEC10A, CLEC9A, XCR1, BATF3, LAMP3, CCR7, FSCN1
- **pDC** — LILRA4, IL3RA, CLEC4C, GZMB, IRF7, JCHAIN, TCF4
- **neutrophil** — FCGR3B, CSF3R, CXCR2, S100A8, SLC25A37
- **myeloid_proliferating** — MKI67, TOP2A, STMN1, TUBB
- **CD8_effector** — CD8A, CD8B, GZMK, GZMB, GZMH, PRF1, NKG7, IFNG, KLRG1, CCL4
- **CD8_exhausted** — PDCD1, HAVCR2, LAG3, TIGIT, CTLA4, TOX, ENTPD1, LAYN, CXCL13, CD8A, TNFRSF9
- **CD4_helper** — CD4, IL7R, CCR7, SELL, TCF7, LTB, ANXA1, CD40LG
- **Treg** — FOXP3, IL2RA, IKZF2, TNFRSF4, TNFRSF18, CTLA4, BATF
- **NK** — KLRF1, KLRD1, NCAM1, FCGR3A, GNLY, NKG7, TYROBP, FCER1G, KLRC1, SPON2
- **T_proliferating** — MKI67, TOP2A, STMN1, TYMS

Macrophage polarisation lean is the difference of two scores stored per myeloid cell, `score_M1_like` (CXCL9, CXCL10, CXCL11, IL1B, TNF, IDO1, CD80, CD86, NOS2, SOCS3, STAT1, GBP1, IL6) minus `score_M2_like` (MRC1, CD163, MSR1, STAB1, F13A1, SELENOP, FOLR2, CCL18, TGFB1, IL10, MAF, LYVE1), discretised into M1_leaning / intermediate / M2_leaning in `obs['polarisation_lean']`.

## Panel coverage

Presence of each of the 24 panel genes in `var_names` per dataset (full matrix in `panel_coverage.csv`):

- present in every dataset (22/24): PIEZO1, TRPV4, CCN2, CCN1, AMOTL2, THBS1, ITGB1, ITGA5, ITGAV, TLN1, VCL, PXN, ZYX, LMNA, LMNB1, LMNB2, SUN1, SUN2, SYNE1, LGALS1, LGALS3, LGALS9
- **PIEZO2** absent from: GSE293860
- **ANKRD1** absent from: GSE293860

## Per-dataset

### GSE169379

- modality: snRNA; libraries: 29; source: https://ftp.ncbi.nlm.nih.gov/geo/series/GSE169nnn/GSE169379/suppl/
- input: GSE169379_MIBC_snSeq.h5ad.gz + GSE169379_non_tumor_snSeq.h5ad.gz
- cells 93,090 loaded → 87,390 after QC (5,700 removed); 31,621 genes retained
- median 2471 genes and 3528 counts per cell, median 0.71% mitochondrial; thresholds ≥200 genes, ≤5.0% mt
- doublets flagged: not run (pre-normalised submission)
- Leiden clusters: 33; compartments: urothelial_tumour 34,292, endothelial 13,850, myeloid 10,607, fibroblast_CAF 9,155, B_plasma 7,986, mast 4,856, T_NK 3,671, unassigned 2,973
- call confidence: low_margin 42,463, high 41,954, no_marker_evidence 2,973 (`obs['compartment_confidence']`; `low_margin` = positively enriched but a narrow win, `no_marker_evidence` = left unassigned)
- author annotation `author_celltype` vs marker call: **55.2% agreement** over 87,214 mappable cells (cross-tab: `_qc/GSE169379_author_vs_marker.csv`)
  - author labels that do not map onto the seven compartments: Normal_Neuronal, Normal_Unk
- immune subsets: unassigned 3,583, myeloid_proliferating 3,237, TAM_like 1,545, neutrophil 1,245, cDC 1,176, T_proliferating 1,007, CD8_effector 968, CD4_helper 610, monocyte 377, Treg 283, CD8_exhausted 154, pDC 58, NK 35
- macrophage/TAM polarisation lean: M2_leaning 4,448, M1_leaning 3,379, intermediate 2,780
- panel genes present: 24/24
- log: GSE169379: scrublet failed (ValueError: threshold is None and thus scrublet requires skimage, but skimage is not installed.) - doublets not flagged
- file: `GSE169379/GSE169379_processed.h5ad` (1663 MB); re-opened and verified: {'n_obs': 87390, 'n_vars': 31621, 'obs_cols': 35, 'author_cols': True, 'immune_subset': True}

### GSE171351

- modality: spatial_visium; libraries: 4; source: https://ftp.ncbi.nlm.nih.gov/geo/series/GSE171nnn/GSE171351/suppl/
- input: GSE171351_combined_visium.h5ad.gz
- cells 4,086 loaded → 4,086 after QC (0 removed); 22,404 genes retained
- median 2806 genes and 5546 counts per cell, median 2.58% mitochondrial; thresholds ≥200 genes, ≤30.0% mt
- doublets flagged: not run (pre-normalised submission)
- Leiden clusters: 35; compartments: stroma 1,361, tumour_nest 1,115, immune_infiltrated 931, other 447, unassigned 232
- call confidence: low_margin 3,107, high 747, no_marker_evidence 232 (`obs['compartment_confidence']`; `low_margin` = positively enriched but a narrow win, `no_marker_evidence` = left unassigned)
- no usable author cell-type annotation in the submission; marker call only
- section A1: immune_infiltrated 190, stroma 408, tumour_nest 170
- section B1: immune_infiltrated 257, stroma 272, tumour_nest 488
- section C1: immune_infiltrated 346, other 221, stroma 392, tumour_nest 278, unassigned 232
- section D1: immune_infiltrated 138, other 226, stroma 289, tumour_nest 179
- panel genes present: 24/24
- note: Visium; obsm['spatial'] holds spot coordinates, obs['region'] the call.
- log: GSE171351: dropped 0 spots outside tissue
- file: `GSE171351/GSE171351_processed.h5ad` (88 MB); re-opened and verified: {'n_obs': 4086, 'n_vars': 22404, 'obs_cols': 23, 'author_cols': False, 'immune_subset': False}

### GSE211388

- modality: scRNA; libraries: 14; source: https://ftp.ncbi.nlm.nih.gov/geo/series/GSE211nnn/GSE211388/suppl/
- input: GSE211388_count_matrix.txt.gz + cell_info + gene_info
- cells 42,909 loaded → 42,827 after QC (82 removed); 23,154 genes retained
- median 958 genes and 2429 counts per cell, median 2.55% mitochondrial; thresholds ≥200 genes, ≤20.0% mt
- doublets flagged: not run (pre-normalised submission)
- Leiden clusters: 32; compartments: T_NK 23,895, urothelial_tumour 5,873, myeloid 5,841, B_plasma 4,800, fibroblast_CAF 1,411, endothelial 759, mast 248
- call confidence: high 34,897, low_margin 7,930 (`obs['compartment_confidence']`; `low_margin` = positively enriched but a narrow win, `no_marker_evidence` = left unassigned)
- author annotation `author_celltype` vs marker call: **96.9% agreement** over 40,803 mappable cells (cross-tab: `_qc/GSE211388_author_vs_marker.csv`)
  - author labels that do not map onto the seven compartments: Mac_C1QC, Mac_CD163, Mac_CXCL11, Mac_SPINK1
- immune subsets: CD4_helper 7,895, CD8_effector 6,404, Treg 4,020, unassigned 2,865, monocyte 2,816, NK 2,087, TAM_like 1,737, cDC 585, CD8_exhausted 478, T_proliferating 388, pDC 220, myeloid_proliferating 155, neutrophil 86
- macrophage/TAM polarisation lean: M1_leaning 4,271, M2_leaning 1,221, intermediate 349
- panel genes present: 24/24
- note: CD45+ / CD45- sorted fractions -- compartment proportions reflect the sort.
- log: GSE211388: scrublet failed (ValueError: threshold is None and thus scrublet requires skimage, but skimage is not installed.) - doublets not flagged
- file: `GSE211388/GSE211388_processed.h5ad` (346 MB); re-opened and verified: {'n_obs': 42827, 'n_vars': 23154, 'obs_cols': 30, 'author_cols': True, 'immune_subset': True}

### GSE222315

- modality: scRNA; libraries: 13; source: https://ftp.ncbi.nlm.nih.gov/geo/series/GSE222nnn/GSE222315/suppl/
- input: 13 per-sample *_expression.(txt|xls).gz
- cells 103,349 loaded → 100,559 after QC (2,790 removed); 32,406 genes retained
- median 1530 genes and 3618 counts per cell, median 1.32% mitochondrial; thresholds ≥200 genes, ≤20.0% mt
- doublets flagged: not run (pre-normalised submission)
- Leiden clusters: 34; compartments: urothelial_tumour 31,751, T_NK 27,194, fibroblast_CAF 13,612, B_plasma 11,522, myeloid 8,455, endothelial 7,538, mast 487
- call confidence: high 100,048, low_margin 511 (`obs['compartment_confidence']`; `low_margin` = positively enriched but a narrow win, `no_marker_evidence` = left unassigned)
- no usable author cell-type annotation in the submission; marker call only
- immune subsets: CD4_helper 9,397, CD8_effector 7,694, TAM_like 3,850, Treg 3,377, NK 3,182, CD8_exhausted 2,380, monocyte 1,980, T_proliferating 1,164, neutrophil 996, unassigned 743, cDC 442, pDC 299, myeloid_proliferating 145
- macrophage/TAM polarisation lean: M1_leaning 5,085, M2_leaning 2,719, intermediate 651
- panel genes present: 24/24
- log: GSE222315: scrublet failed (ValueError: threshold is None and thus scrublet requires skimage, but skimage is not installed.) - doublets not flagged
- file: `GSE222315/GSE222315_processed.h5ad` (1504 MB); re-opened and verified: {'n_obs': 100559, 'n_vars': 32406, 'obs_cols': 27, 'author_cols': False, 'immune_subset': True}

### GSE267964

- modality: scRNA+snRNA; libraries: 8; source: https://ftp.ncbi.nlm.nih.gov/geo/series/GSE267nnn/GSE267964/suppl/
- input: 24 compartment-split trios; submitted cell_type column is mis-populated with sample identity and was not used
- cells 29,834 loaded → 29,834 after QC (0 removed); 32,478 genes retained
- median 3452 genes and 3576 counts per cell, median 1.15% mitochondrial; thresholds ≥200 genes, ≤20.0% mt
- doublets flagged: not run (pre-normalised submission)
- Leiden clusters: 34; compartments: urothelial_tumour 13,515, fibroblast_CAF 8,907, endothelial 4,206, mast 1,361, myeloid 1,114, T_NK 615, B_plasma 116
- call confidence: high 27,715, low_margin 2,119 (`obs['compartment_confidence']`; `low_margin` = positively enriched but a narrow win, `no_marker_evidence` = left unassigned)
- author annotation `compartment encoded in matrix file name` vs marker call: **80.8% agreement** over 27,740 mappable cells (cross-tab: `_qc/GSE267964_author_vs_marker.csv`)
  - author labels that do not map onto the seven compartments: Immune
- immune subsets: TAM_like 503, monocyte 434, CD8_effector 269, myeloid_proliferating 132, CD4_helper 125, T_proliferating 78, Treg 74, NK 69, pDC 45
- macrophage/TAM polarisation lean: M2_leaning 809, M1_leaning 183, intermediate 122
- panel genes present: 24/24
- note: author matrices are supplied already split into immune / stromal / urothelial and are log-normalised, not counts.
- log: GSE267964: submitted matrix is not integer counts (already normalised by the authors); normalisation and doublet detection skipped, QC metrics are relative not absolute
- file: `GSE267964/GSE267964_processed.h5ad` (847 MB); re-opened and verified: {'n_obs': 29834, 'n_vars': 32478, 'obs_cols': 32, 'author_cols': True, 'immune_subset': True}

### GSE269877

- modality: scRNA; libraries: 37; source: https://ftp.ncbi.nlm.nih.gov/geo/series/GSE269nnn/GSE269877/suppl/
- input: series-level Seurat objects exported via sc_export_seurat.R: normal,cancer
- cells 300,201 loaded → 300,201 after QC (0 removed); 32,073 genes retained
- median 3096 genes and 8314 counts per cell, median 0.00% mitochondrial; thresholds ≥200 genes, ≤20.0% mt
- doublets flagged: not run (pre-normalised submission)
- Leiden clusters: 43; compartments: urothelial_tumour 221,499, T_NK 43,424, B_plasma 17,100, myeloid 9,227, fibroblast_CAF 5,832, endothelial 1,803, mast 1,316
- call confidence: high 198,909, low_margin 101,292 (`obs['compartment_confidence']`; `low_margin` = positively enriched but a narrow win, `no_marker_evidence` = left unassigned)
- author annotation `cell.names` vs marker call: **94.1% agreement** over 278,292 mappable cells (cross-tab: `_qc/GSE269877_author_vs_marker.csv`)
  - author labels that do not map onto the seven compartments: GMDSC, MAIT, MMDSC, removed.during.subclustering
- immune subsets: CD8_effector 13,688, CD4_helper 13,335, Treg 6,802, TAM_like 5,315, NK 3,538, unassigned 3,212, monocyte 1,896, T_proliferating 1,557, CD8_exhausted 1,292, myeloid_proliferating 1,141, cDC 838, neutrophil 37
- macrophage/TAM polarisation lean: M2_leaning 4,680, M1_leaning 3,729, intermediate 818
- panel genes present: 24/24
- note: BCG axis: obs['bcg_arm'] = Naive_wo / Naive_w / Recurrent, plus the authors' own doublet/low-quality flag in meta_is_doublet_or_low_quality_cell.
- log: GSE269877: scrublet failed (ValueError: threshold is None and thus scrublet requires skimage, but skimage is not installed.) - doublets not flagged
- file: `GSE269877/GSE269877_processed.h5ad` (6666 MB); re-opened and verified: {'n_obs': 300201, 'n_vars': 32073, 'obs_cols': 40, 'author_cols': True, 'immune_subset': True}

### GSE270224

- modality: snRNA; libraries: 4; source: https://ftp.ncbi.nlm.nih.gov/geo/series/GSE270nnn/GSE270224/suppl/
- input: 4 per-sample trios + author barcode metadata (matched 100.0%)
- cells 9,713 loaded → 9,713 after QC (0 removed); 29,111 genes retained
- median 2400 genes and 3333 counts per cell, median 0.84% mitochondrial; thresholds ≥200 genes, ≤5.0% mt
- doublets flagged: not run (pre-normalised submission)
- Leiden clusters: 25; compartments: fibroblast_CAF 7,277, urothelial_tumour 779, endothelial 566, myeloid 551, T_NK 389, mast 143, B_plasma 8
- call confidence: low_margin 5,617, high 4,096 (`obs['compartment_confidence']`; `low_margin` = positively enriched but a narrow win, `no_marker_evidence` = left unassigned)
- author annotation `author_celltype` vs marker call: **98.1% agreement** over 9,713 mappable cells (cross-tab: `_qc/GSE270224_author_vs_marker.csv`)
- immune subsets: TAM_like 349, CD4_helper 222, CD8_effector 115, monocyte 72, pDC 68, NK 52, cDC 41, myeloid_proliferating 21
- macrophage/TAM polarisation lean: M2_leaning 538, intermediate 7, M1_leaning 6
- panel genes present: 24/24
- note: author matrices are log-normalised, not counts.
- log: GSE270224: submitted matrix is not integer counts (already normalised by the authors); normalisation and doublet detection skipped, QC metrics are relative not absolute
- file: `GSE270224/GSE270224_processed.h5ad` (186 MB); re-opened and verified: {'n_obs': 9713, 'n_vars': 29111, 'obs_cols': 30, 'author_cols': True, 'immune_subset': True}

### GSE270225

- modality: snRNA; libraries: 6; source: https://ftp.ncbi.nlm.nih.gov/geo/series/GSE270nnn/GSE270225/suppl/
- input: 6 per-sample trios + author barcode metadata (matched 100.0%)
- cells 64,981 loaded → 64,981 after QC (0 removed); 32,659 genes retained
- median 2412 genes and 3370 counts per cell, median 0.66% mitochondrial; thresholds ≥200 genes, ≤5.0% mt
- doublets flagged: not run (pre-normalised submission)
- Leiden clusters: 29; compartments: fibroblast_CAF 28,590, urothelial_tumour 18,465, unassigned 8,683, endothelial 4,301, myeloid 3,072, T_NK 1,232, mast 388, B_plasma 250
- call confidence: low_margin 36,268, high 20,030, no_marker_evidence 8,683 (`obs['compartment_confidence']`; `low_margin` = positively enriched but a narrow win, `no_marker_evidence` = left unassigned)
- author annotation `author_celltype` vs marker call: **64.7% agreement** over 64,981 mappable cells (cross-tab: `_qc/GSE270225_author_vs_marker.csv`)
- immune subsets: TAM_like 1,343, unassigned 799, monocyte 539, pDC 474, CD4_helper 417, T_proliferating 230, CD8_effector 214, NK 135, myeloid_proliferating 106, Treg 25, cDC 13, CD8_exhausted 9
- macrophage/TAM polarisation lean: M2_leaning 3,006, intermediate 35, M1_leaning 31
- panel genes present: 24/24
- note: author matrices are log-normalised, not counts.
- log: GSE270225: submitted matrix is not integer counts (already normalised by the authors); normalisation and doublet detection skipped, QC metrics are relative not absolute
- file: `GSE270225/GSE270225_processed.h5ad` (1231 MB); re-opened and verified: {'n_obs': 64981, 'n_vars': 32659, 'obs_cols': 30, 'author_cols': True, 'immune_subset': True}

### GSE270296

- modality: snRNA; libraries: 14; source: https://ftp.ncbi.nlm.nih.gov/geo/series/GSE270nnn/GSE270296/suppl/
- input: 14 per-sample cellranger trios (integrated .rds skipped, 19 GB)
- cells 91,608 loaded → 73,030 after QC (18,578 removed); 33,290 genes retained
- median 2870 genes and 5444 counts per cell, median 0.58% mitochondrial; thresholds ≥200 genes, ≤5.0% mt
- doublets flagged: not run (pre-normalised submission)
- Leiden clusters: 27; compartments: urothelial_tumour 37,982, mast 12,808, unassigned 7,057, T_NK 6,073, B_plasma 3,238, fibroblast_CAF 2,447, myeloid 2,353, endothelial 1,072
- call confidence: high 44,339, low_margin 21,634, no_marker_evidence 7,057 (`obs['compartment_confidence']`; `low_margin` = positively enriched but a narrow win, `no_marker_evidence` = left unassigned)
- no usable author cell-type annotation in the submission; marker call only
- immune subsets: CD8_exhausted 1,489, unassigned 1,295, CD4_helper 1,111, TAM_like 982, Treg 976, T_proliferating 896, monocyte 471, CD8_effector 381, NK 363, cDC 270, myeloid_proliferating 165, pDC 27
- macrophage/TAM polarisation lean: M2_leaning 1,088, M1_leaning 931, intermediate 334
- panel genes present: 24/24
- note: per-sample cellranger output; the 19 GB author-integrated Seurat object exceeds this machine's memory and was not used, so no author labels.
- log: GSE270296: scrublet failed (ValueError: threshold is None and thus scrublet requires skimage, but skimage is not installed.) - doublets not flagged
- file: `GSE270296/GSE270296_processed.h5ad` (1536 MB); re-opened and verified: {'n_obs': 73030, 'n_vars': 33290, 'obs_cols': 26, 'author_cols': False, 'immune_subset': True}

### GSE277524

- modality: scRNA; libraries: 9; source: https://ftp.ncbi.nlm.nih.gov/geo/series/GSE277nnn/GSE277524/suppl/
- input: 9 per-sample cellranger trios
- cells 285,748 loaded → 234,899 after QC (50,849 removed); 36,613 genes retained
- median 423 genes and 697 counts per cell, median 10.51% mitochondrial; thresholds ≥200 genes, ≤20.0% mt
- doublets flagged: not run (pre-normalised submission)
- Leiden clusters: 24; compartments: urothelial_tumour 116,967, unassigned 35,328, T_NK 27,809, mast 23,221, B_plasma 9,573, myeloid 8,770, fibroblast_CAF 8,673, endothelial 4,558
- call confidence: high 120,016, low_margin 79,555, no_marker_evidence 35,328 (`obs['compartment_confidence']`; `low_margin` = positively enriched but a narrow win, `no_marker_evidence` = left unassigned)
- no usable author cell-type annotation in the submission; marker call only
- immune subsets: CD8_effector 8,285, Treg 6,580, CD4_helper 6,033, unassigned 4,232, NK 3,613, TAM_like 2,639, monocyte 1,910, cDC 1,293, neutrophil 977, CD8_exhausted 554, T_proliferating 262, myeloid_proliferating 122, pDC 79
- macrophage/TAM polarisation lean: M1_leaning 4,901, M2_leaning 3,330, intermediate 539
- panel genes present: 24/24
- note: GSM8523967 (P03_R2) is corrupt at source (decompresses to null bytes) and was excluded; 9 of 10 libraries loaded.
- log: GSE277524: scrublet failed (ValueError: threshold is None and thus scrublet requires skimage, but skimage is not installed.) - doublets not flagged
- file: `GSE277524/GSE277524_processed.h5ad` (1622 MB); re-opened and verified: {'n_obs': 234899, 'n_vars': 36613, 'obs_cols': 26, 'author_cols': False, 'immune_subset': True}

### GSE293189

- modality: scRNA_SeqWell; libraries: 67; source: https://ftp.ncbi.nlm.nih.gov/geo/series/GSE293nnn/GSE293189/suppl/
- input: 67 per-library dge.txt.gz
- cells 56,192 loaded → 27,522 after QC (28,670 removed); 32,427 genes retained
- median 2009 genes and 3974 counts per cell, median 4.71% mitochondrial; thresholds ≥200 genes, ≤20.0% mt
- doublets flagged: not run (pre-normalised submission)
- Leiden clusters: 37; compartments: urothelial_tumour 5,541, fibroblast_CAF 5,257, myeloid 4,853, mast 3,403, unassigned 2,524, T_NK 2,263, B_plasma 1,861, endothelial 1,820
- call confidence: high 20,594, low_margin 4,404, no_marker_evidence 2,524 (`obs['compartment_confidence']`; `low_margin` = positively enriched but a narrow win, `no_marker_evidence` = left unassigned)
- no usable author cell-type annotation in the submission; marker call only
- immune subsets: TAM_like 2,263, monocyte 1,424, cDC 599, CD8_effector 598, CD4_helper 528, Treg 386, unassigned 344, pDC 299, T_proliferating 216, NK 191, neutrophil 191, myeloid_proliferating 77
- macrophage/TAM polarisation lean: M1_leaning 3,159, M2_leaning 1,414, intermediate 280
- panel genes present: 24/24
- log: GSE293189: scrublet failed (ValueError: threshold is None and thus scrublet requires skimage, but skimage is not installed.) - doublets not flagged
- file: `GSE293189/GSE293189_processed.h5ad` (441 MB); re-opened and verified: {'n_obs': 27522, 'n_vars': 32427, 'obs_cols': 27, 'author_cols': False, 'immune_subset': True}

### GSE293860

- modality: scRNA; libraries: 50; source: https://ftp.ncbi.nlm.nih.gov/geo/series/GSE293nnn/GSE293860/suppl/
- input: 50 per-library cellranger trios (GEX only; TCR csv not loaded)
- cells 161,336 loaded → 159,103 after QC (2,233 removed); 20,293 genes retained
- median 512 genes and 1219 counts per cell, median 2.39% mitochondrial; thresholds ≥200 genes, ≤20.0% mt
- doublets flagged: not run (pre-normalised submission)
- Leiden clusters: 12; compartments: unassigned 79,936, T_NK 63,134, B_plasma 13,557, myeloid 2,476
- call confidence: no_marker_evidence 79,936, low_margin 49,538, high 29,629 (`obs['compartment_confidence']`; `low_margin` = positively enriched but a narrow win, `no_marker_evidence` = left unassigned)
- no usable author cell-type annotation in the submission; marker call only
- immune subsets: CD4_helper 18,897, CD8_effector 15,423, unassigned 11,896, NK 6,110, CD8_exhausted 5,581, T_proliferating 2,826, Treg 2,401, monocyte 1,338, TAM_like 637, pDC 424, cDC 47, myeloid_proliferating 30
- macrophage/TAM polarisation lean: M2_leaning 1,129, M1_leaning 942, intermediate 405
- panel genes present: 24/24
- note: FACS-sorted CD4/CD8 T cells plus sorted tumour fractions -- compartment proportions are a property of the sort, not of the tissue.
- log: GSE293860: scrublet failed (ValueError: threshold is None and thus scrublet requires skimage, but skimage is not installed.) - doublets not flagged
- file: `GSE293860/GSE293860_processed.h5ad` (734 MB); re-opened and verified: {'n_obs': 159103, 'n_vars': 20293, 'obs_cols': 26, 'author_cols': False, 'immune_subset': True}

### GSE322495

- modality: scRNA_BD_Rhapsody; libraries: 21; source: https://ftp.ncbi.nlm.nih.gov/geo/series/GSE322nnn/GSE322495/suppl/
- input: 21 per-sample Seurat .rds exported via sc_export_seurat.R
- cells 101,963 loaded → 92,896 after QC (9,067 removed); 35,591 genes retained
- median 1403 genes and 3709 counts per cell, median 4.21% mitochondrial; thresholds ≥200 genes, ≤20.0% mt
- doublets flagged: not run (pre-normalised submission)
- Leiden clusters: 38; compartments: T_NK 30,092, myeloid 26,604, endothelial 21,140, unassigned 8,384, B_plasma 3,386, mast 2,004, urothelial_tumour 1,064, fibroblast_CAF 222
- call confidence: high 46,344, low_margin 38,168, no_marker_evidence 8,384 (`obs['compartment_confidence']`; `low_margin` = positively enriched but a narrow win, `no_marker_evidence` = left unassigned)
- author annotation `Cell_Type_Experimental` vs marker call: **63.0% agreement** over 87,006 mappable cells (cross-tab: `_qc/GSE322495_author_vs_marker.csv`)
  - author labels that do not map onto the seven compartments: Natural_killer, T_gamma_delta
- immune subsets: neutrophil 17,019, CD4_helper 11,070, CD8_effector 7,112, NK 4,352, CD8_exhausted 4,047, monocyte 3,739, TAM_like 3,071, unassigned 1,803, cDC 1,717, Treg 1,294, myeloid_proliferating 589, pDC 469, T_proliferating 414
- macrophage/TAM polarisation lean: M1_leaning 17,529, M2_leaning 4,697, intermediate 4,378
- panel genes present: 24/24
- note: BD Rhapsody; tissue vs blood resolved from the per-library sample tag.
- log: GSE322495: scrublet failed (ValueError: threshold is None and thus scrublet requires skimage, but skimage is not installed.) - doublets not flagged
- file: `GSE322495/GSE322495_processed.h5ad` (1308 MB); re-opened and verified: {'n_obs': 92896, 'n_vars': 35591, 'obs_cols': 32, 'author_cols': True, 'immune_subset': True}
