## Supplementary material for "Mechanosensing machinery in human bladder tumors is a myeloid program": Analysis code: fig1_study_design_and_panel.py

```
#!/usr/bin/env python3
"""Project H, Figure 1 — Study design, cohort landscape, and what the panel can measure.

Reads ONLY Phase-1/Phase-2 result tables. No statistic is recomputed; the only
derived values are display aggregations (median / mean across the per-cohort
values already stored in the tables), and counts reconstructed by filtering the
audit tables (every such count is asserted against the table it comes from).

Sources, per panel
  a  数据/_audit_triage_772series_v1.csv (union, triage decision and reason,
     per-series n), 数据/_audit_compact.json (series with sample metadata),
     数据/_audit_geo_detail.json (SOFT failures), 数据/GEO_scan_bladder_inventory_v1.csv
     (174 qualifying series; modality_class; mechano_usability tier),
     results_bulk/analysis_scope_and_exclusions.csv (matrix-level exclusions),
     results_bulk/cohort_inventory.csv, cache_sc/MANIFEST.csv
  b  results_bulk/cohort_inventory.csv  (n_normal, n_Ta, n_T1, n_T2plus,
     n_stage_NA, n_stage_label_ambiguous) + analysis_scope_and_exclusions.csv
     (which cohorts carry NMIBC labels that do not separate Ta from T1)
  c  cache_sc/MANIFEST.csv              (n_cells_post_qc, n_samples, modality)
  d  results_bulk/panel_expression_levels.csv (pct_samples_above_1_log2unit,
     absolute_scale_interpretable == True)
  e  results_bulk/module_internal_consistency.csv (mean_pairwise_spearman)

Panel order follows the text of Results 3.1: detectability first, coherence second.
"""
import json
import os
import re
import sys

import matplotlib as mpl
import matplotlib.pyplot as plt
import numpy as np
import pandas as pd
from matplotlib.patches import Rectangle
from matplotlib.transforms import Bbox

ROOT = "/Users/zhaoqingcong/Documents/My Mac/Documents/Stony Brook/Code/Claude/bioinfo project/H/"
DATA = ROOT + "数据/"
OUT = ROOT + "图/Figure1.png"
SCRIPTS = os.path.dirname(os.path.abspath(__file__)) if "__file__" in globals() else ROOT + "脚本"
if SCRIPTS not in sys.path:
    sys.path.insert(0, SCRIPTS)
from figure_style_helpers import (apply_figure_style, panel_letter,  # noqa: E402
                                  MOD_ORDER, MOD_LABEL, MOD_LABEL_WRAP)

apply_figure_style(frame="open", sizes=(8, 7, 6))

MOD_COL = {"channels": "#4C72B0", "yap_targets": "#C44E52", "adhesome": "#55A868",
           "nuclear": "#8172B2", "galectins": "#CCB974"}
GREY = "#8C8C8C"
DARK = "#4D4D4D"

# ---------------------------------------------------------------- load tables
inv = pd.read_csv(DATA + "results_bulk/cohort_inventory.csv")
geo_inv = inv[inv.matrix_key != "TCGA-BLCA"].copy()
scm = pd.read_csv(DATA + "cache_sc/MANIFEST.csv")
pex = pd.read_csv(DATA + "results_bulk/panel_expression_levels.csv")
mic = pd.read_csv(DATA + "results_bulk/module_internal_consistency.csv")
panel = pd.read_csv(DATA + "gene_panel_v1.csv")
scope = pd.read_csv(DATA + "results_bulk/analysis_scope_and_exclusions.csv")
tri = pd.read_csv(DATA + "_audit_triage_772series_v1.csv")
binv = pd.read_csv(DATA + "GEO_scan_bladder_inventory_v1.csv")

N_BULK_MATRIX = len(geo_inv)
N_BULK_SAMPLE = int(geo_inv.n_samples_retained.sum())
N_SC = len(scm)
N_SC_LIB = int(scm.n_samples.sum())
N_SC_CELL = int(scm.n_cells_post_qc.sum())
N_TCGA = int(inv.loc[inv.matrix_key == "TCGA-BLCA", "n_samples_retained"].iloc[0])

# ------------------------------------------------- panel a: triage cascade
N_UNION = len(tri)
inc = tri[tri.include]
N_TRIAGE = len(inc)
spec = tri[~tri.include].specimen.value_counts()
N_DROP_TRIAGE = N_UNION - N_TRIAGE
_is_sc = inc.modality.isin(["scRNA", "snRNA", "spatial"])
N_SIZE = int((_is_sc | (inc.n_samples >= 10)).sum())
N_DROP_SIZE = N_TRIAGE - N_SIZE
_detail = json.load(open(DATA + "_audit_geo_detail.json"))
N_META = len(json.load(open(DATA + "_audit_compact.json")))
N_SOFT_FAIL = len(_detail["fails"])
N_QUALIFY = len(binv)
N_DROP_NOT_BLADDER = N_META - N_QUALIFY
N_BULK_SERIES = int((binv.modality_class == "bulk").sum())
N_SC_SERIES = int((binv.modality_class == "single_cell_spatial").sum())
N_BULK_TIER1 = int(((binv.modality_class == "bulk")
                    & (binv.mechano_usability == "high")).sum())
assert N_META == N_SIZE - N_SOFT_FAIL
assert N_BULK_SERIES + N_SC_SERIES == N_QUALIFY

# matrix-level exclusions, counted as matrices, from analysis_scope_and_exclusions.csv
_sc_item = scope.set_index("item")
EXCL_MATRICES = {        # item in the table -> number of analysis matrices it removes
    "GSE5479": 1, "GSE244895": 1,
    "GSE146870 (both platform matrices)": 2,
    "GSE154261 validation arm (n=26)": 1,
}
for _it in EXCL_MATRICES:
    assert _it in _sc_item.index, _it
N_EXCL_MATRIX = sum(EXCL_MATRICES.values())
N_MATRIX_BUILT = N_BULK_MATRIX + N_EXCL_MATRIX
N_DUP_GSM = int(_sc_item.loc[[i for i in _sc_item.index if "overlap_drop_list" in i][0],
                             "n_samples"])
# the three cohorts whose NMIBC labels do not separate Ta from T1
_amb_item = [i for i in _sc_item.index if i.endswith("Ta labels")][0]
AMB_COHORTS = re.findall(r"GSE\d+", _amb_item)
N_AMB = int(_sc_item.loc[_amb_item, "n_samples"])
assert int(geo_inv.loc[geo_inv.cohort.isin(AMB_COHORTS),
                       "n_stage_label_ambiguous"].sum()) == N_AMB

fig = plt.figure(figsize=(180 / 25.4, 215 / 25.4))
gs = fig.add_gridspec(3, 2, height_ratios=[1.34, 0.92, 0.58],
                      width_ratios=[0.455, 0.545], hspace=0.46, wspace=0.50,
                      left=0.098, right=0.985, top=0.958, bottom=0.062)

# ============================================================ (a) triage flow
axa = fig.add_subplot(gs[0, 0])
axa.set_xlim(0, 1)
axa.set_ylim(0, 1)
axa.axis("off")
fig.canvas.draw()
_rend = fig.canvas.get_renderer()


def _axes_bbox(artists):
    bb = Bbox.union([a.get_window_extent(_rend) for a in artists])
    return bb.transformed(axa.transAxes.inverted())


def flowbox(xc, ytop, main, sub=None, bold=False, fs=6.2, fss=6.0,
            fc="#F2F2F2", ec="#9A9A9A", lw=0.7, padx=0.022, pady=0.012):
    """Draw a box sized to its text. Returns (y_bottom, x_left, x_right, y_top)."""
    ts = [axa.text(xc, ytop - pady, main, ha="center", va="top", fontsize=fs,
                   fontweight="bold" if bold else "normal", zorder=4,
                   linespacing=1.22, transform=axa.transAxes)]
    if sub:
        fig.canvas.draw()
        bb = _axes_bbox(ts[:1])
        ts.append(axa.text(xc, bb.y0 - 0.006, sub, ha="center", va="top", fontsize=fss,
                           color=DARK, zorder=4, linespacing=1.22,
                           transform=axa.transAxes))
    fig.canvas.draw()
    bb = _axes_bbox(ts)
    rect = Rectangle((bb.x0 - padx, bb.y0 - pady), bb.width + 2 * padx,
                     bb.height + 2 * pady, transform=axa.transAxes,
                     facecolor=fc, edgecolor=ec, linewidth=lw, zorder=2)
    axa.add_patch(rect)
    return bb.y0 - pady, bb.x0 - padx, bb.x1 + padx, bb.y1 + pady


def arrow(x, y_from, y_to):
    axa.annotate("", xy=(x, y_to), xytext=(x, y_from), xycoords=axa.transAxes,
                 textcoords=axa.transAxes,
                 arrowprops=dict(arrowstyle="-|>", color=DARK, lw=0.8,
                                 shrinkA=0, shrinkB=0))


def sidenote(x_text, y_top, text, x_from, y_at, fs=6.0):
    """Left-aligned note stacked in the right-hand column, with a leader line."""
    t = axa.text(x_text, y_top, text, ha="left", va="top", fontsize=fs, color=DARK,
                 linespacing=1.30, zorder=4, transform=axa.transAxes)
    fig.canvas.draw()
    bb = _axes_bbox([t])
    y_mid = (bb.y0 + bb.y1) / 2
    axa.plot([x_from, x_text - 0.015], [y_at, y_at], color=GREY, lw=0.55,
             transform=axa.transAxes, zorder=1, clip_on=False)
    axa.plot([x_text - 0.015, x_text - 0.015], [y_at, y_mid], color=GREY, lw=0.55,
             transform=axa.transAxes, zorder=1, clip_on=False)
    return bb.y0


XT = 0.215                      # trunk centre
XN = 0.520                      # right-hand note column
trunk = [
    ("%d unique GEO series" % N_UNION, "4 E-utilities queries,\nunion de-duplicated"),
    ("%d included at triage" % N_TRIAGE, None),
    ("%d after size filter" % N_SIZE, None),
    ("%d with sample metadata" % N_META, None),
    ("%d qualifying series" % N_QUALIFY, "human bladder tissue,\nexpression profiling"),
]
notes = [
    ("\u2212%d excluded at triage\ncell line %d\nnon-bladder tissue %d\nmixed %d \u00b7 other %d\n"
     "urine or blood %d\nxenograft %d \u00b7 mouse %d\norganoid %d"
     % (N_DROP_TRIAGE, spec["cell_line"], spec["patient_tissue"], spec["mixed"],
        spec["unclear"] + spec["other"], spec["urine_or_blood"],
        spec["xenograft_pdx"], spec["mouse_or_other"], spec["organoid"])),
    ("\u2212%d bulk series with n < 10\n(all single-cell/spatial kept)" % N_DROP_SIZE),
    ("\u2212%d SOFT retrieval failure" % N_SOFT_FAIL),
    ("\u2212%d not bladder tissue" % N_DROP_NOT_BLADDER),
]

y = 1.0
gap = 0.028
note_y = 1.0
bottoms = []
for i, (lab, sub) in enumerate(trunk):
    yb, xl, xr, yt = flowbox(XT, y, lab, sub)
    bottoms.append(yb)
    if i < len(trunk) - 1:
        y_next = yb - gap
        arrow(XT, yb, y_next)
        note_y = sidenote(XN, min(note_y, yt - 0.004), notes[i], xr, (yb + y_next) / 2)
        note_y -= 0.030
        y = y_next
    else:
        y_branch = yb

# ---- branch: bulk (left) and single-cell / spatial (right)
XB, XS = 0.185, 0.760
y_split = y_branch - 0.030
axa.plot([XB, XS], [y_split, y_split], color=DARK, lw=0.8, transform=axa.transAxes,
         zorder=1)
axa.plot([XT, XT], [y_branch, y_split], color=DARK, lw=0.8, transform=axa.transAxes,
         zorder=1)

yb, xl, xr, yt = flowbox(XS, y_split - 0.012, "%d single-cell /\nspatial series" % N_SC_SERIES)
arrow(XS, y_split, y_split - 0.012)
arrow(XS, yb, yb - gap)
yb_sc, xl_sc, xr_sc, _ = flowbox(
    XS, yb - gap, "%d single-cell/spatial\ndatasets" % N_SC, bold=True,
    fc="#E3E3E3", ec="#4D4D4D", lw=1.1)

bulk_boxes = [
    ("%d bulk series" % N_BULK_SERIES, None),
    ("%d series meeting the\ninclusion criteria" % N_BULK_TIER1, None),
    ("%d analysis matrices" % N_MATRIX_BUILT, None),
]
arrow(XB, y_split, y_split - 0.012)
yy = y_split - 0.012
for lab, sub in bulk_boxes:
    yb, xl, xr, yt = flowbox(XB, yy, lab, sub)
    arrow(XB, yb, yb - gap)
    yy = yb - gap
    bulk_last = (yb, xr)
yb, xl, xr, _ = flowbox(XB, yy, "%d bulk analysis matrices" % N_BULK_MATRIX, bold=True,
                        fc="#E3E3E3", ec="#4D4D4D", lw=1.1)

excl_txt = ("\u22122 matrices, panel coverage too low\n"
            "\u22122 duplicate matrices (GSE146870)\n"
            "\u22121 malformed validation arm (GSE154261)\n"
            "\u2212%d duplicate GSM samples" % N_DUP_GSM)
assert EXCL_MATRICES["GSE5479"] + EXCL_MATRICES["GSE244895"] == 2
assert EXCL_MATRICES["GSE146870 (both platform matrices)"] == 2
sidenote(0.467, yb_sc - 0.015, excl_txt, bulk_last[1], bulk_last[0] - gap / 2, fs=6.0)

axa.text(0.0, -0.075,
         "TCGA-BLCA (n = %d) added as the single external cohort" % N_TCGA,
         fontsize=6.0, color=DARK, va="top", ha="left", transform=axa.transAxes)
axa.set_title("From the GEO scan to the analyzed cohorts", fontsize=8, loc="left", pad=6)
panel_letter(axa, "a", dx=-0.055, dy=1.01)

# ================================================= (b) bulk cohorts by stage
axb = fig.add_subplot(gs[0, 1])
b = geo_inv.sort_values("n_samples_retained", ascending=True).reset_index(drop=True)
b["n_nmibc_unsep"] = np.where(b.cohort.isin(AMB_COHORTS), b.n_stage_label_ambiguous, 0)
b["n_Ta_stated"] = b.n_Ta - b.n_nmibc_unsep
assert (b.n_Ta_stated >= 0).all()
STAGE = [("n_normal", "normal", "#BDBDBD"), ("n_Ta_stated", "Ta", "#C6DBEF"),
         ("n_T1", "T1", "#6BAED6"), ("n_T2plus", "T2+", "#08519C"),
         ("n_nmibc_unsep", "NMIBC (Ta/T1 not separated)", "#E8A33D"),
         ("n_stage_NA", "stage not stated", "#EDEDED")]
ypos = np.arange(len(b))
left = np.zeros(len(b))
for col, lab, c in STAGE:
    v = b[col].fillna(0).values
    axb.barh(ypos, v, left=left, color=c, edgecolor="white", linewidth=0.4,
             height=0.74, label=lab)
    left = left + v
axb.set_yticks(ypos)
axb.set_yticklabels(b.matrix_key, fontsize=6)
for yy, n in zip(ypos, b.n_samples_retained):
    axb.text(n + 6, yy, str(int(n)), va="center", ha="left", fontsize=6, color=DARK)
axb.set_xlabel("samples retained")
axb.set_xlim(0, b.n_samples_retained.max() * 1.16)
axb.set_ylim(-0.7, len(b) - 0.3)
axb.legend(frameon=False, fontsize=6.0, loc="lower right", ncol=1,
           handlelength=1.0, handletextpad=0.5, borderaxespad=0.3, labelspacing=0.32)
axb.set_title("%d bulk analysis matrices, %s samples"
              % (N_BULK_MATRIX, f"{N_BULK_SAMPLE:,}"), fontsize=8, loc="left", pad=6)
panel_letter(axb, "b", dx=-0.165, dy=1.01)

# ========================================== (c) single-cell / spatial datasets
axc = fig.add_subplot(gs[1, 0])
s = scm.sort_values("n_cells_post_qc", ascending=True).reset_index(drop=True)
is_sp = s.modality.str.contains("spatial")
cols = ["none" if sp else "#595959" for sp in is_sp]
axc.barh(np.arange(len(s)), s.n_cells_post_qc, height=0.72,
         color=cols, edgecolor="#595959", linewidth=0.7,
         hatch=["////" if sp else "" for sp in is_sp])
axc.set_yticks(np.arange(len(s)))
axc.set_yticklabels(s.accession, fontsize=6)
for i, (n, lib) in enumerate(zip(s.n_cells_post_qc, s.n_samples)):
    axc.text(n + 4000, i, f"{lib} lib", va="center", ha="left", fontsize=6, color=DARK)
axc.set_xlabel("cells passing QC (spots, for Visium)")
axc.set_xlim(0, s.n_cells_post_qc.max() * 1.22)
axc.set_ylim(-0.7, len(s) - 0.3)
axc.xaxis.set_major_formatter(mpl.ticker.FuncFormatter(
    lambda v, p: "0" if v == 0 else f"{v/1000:.0f}k"))
axc.add_patch(Rectangle((0, 0), 0, 0, facecolor="none", edgecolor="#595959",
                        hatch="////", label="spatial (Visium spots)"))
axc.legend(frameon=False, fontsize=6, loc="lower right", handlelength=1.2,
           handletextpad=0.5, borderaxespad=0.3)
axc.set_title("%d single-cell / spatial datasets,\n%d libraries, %s cells/spots"
              % (N_SC, N_SC_LIB, f"{N_SC_CELL:,}"), fontsize=7.6, loc="left", pad=5)
panel_letter(axc, "c", dx=-0.205, dy=1.01)

# ========================================= (d) gene detectability, 24 genes
axd = fig.add_subplot(gs[1, 1])
rng = np.random.default_rng(0)
abs_ok = pex[pex.absolute_scale_interpretable].copy()
k_abs = abs_ok.matrix_key.nunique()
gene_order, gene_mod = [], {}
for m in MOD_ORDER:
    gs_ = panel.loc[panel.module == m, "symbol"].tolist()
    gene_order += gs_
    for g_ in gs_:
        gene_mod[g_] = m
for i, g_ in enumerate(gene_order):
    v = abs_ok.loc[abs_ok.symbol == g_, "pct_samples_above_1_log2unit"].dropna().values
    c = MOD_COL[gene_mod[g_]]
    axd.scatter(np.full(len(v), i) + rng.uniform(-0.17, 0.17, len(v)), v,
                s=7, color=c, alpha=0.55, linewidths=0, zorder=2)
    med = float(np.median(v))
    axd.plot([i - 0.33, i + 0.33], [med, med], color=c, lw=1.8, zorder=3,
             solid_capstyle="butt")
axd.set_xticks(range(len(gene_order)))
axd.set_xticklabels(gene_order, rotation=90, fontsize=6, style="italic")
for t in axd.get_xticklabels():
    t.set_color(MOD_COL[gene_mod[t.get_text()]])
axd.set_ylabel("% of samples above 1 log$_2$ unit")
axd.set_ylim(-5, 118)
axd.set_yticks([0, 25, 50, 75, 100])
axd.set_xlim(-0.8, len(gene_order) - 0.2)
i_ank = gene_order.index("ANKRD1")
med_ank = float(np.median(abs_ok.loc[abs_ok.symbol == "ANKRD1",
                                     "pct_samples_above_1_log2unit"].dropna().values))
axd.annotate(f"ANKRD1 \u2014 median {med_ank:.1f}% of samples\ndetected; effectively not "
             "expressed,\nexcluded from interpretation",
             xy=(i_ank + 0.30, med_ank + 2), xytext=(i_ank + 2.0, 44),
             fontsize=6, color=DARK, va="center", linespacing=1.3,
             arrowprops=dict(arrowstyle="-", color=GREY, lw=0.7))
handles = [mpl.lines.Line2D([], [], marker="o", ls="", ms=3.2, color=MOD_COL[m],
                            label=MOD_LABEL[m]) for m in MOD_ORDER]
axd.legend(handles=handles, frameon=False, fontsize=6, ncol=2, loc="lower right",
           bbox_to_anchor=(1.01, -0.02), handletextpad=0.3, columnspacing=1.0,
           labelspacing=0.30)
axd.set_title("Detectability of the 24 panel genes in the %d cohorts\non an "
              "interpretable absolute scale (one point per\ncohort; bar = median "
              "across cohorts)" % k_abs, fontsize=7.4, loc="left", pad=5)
panel_letter(axd, "d", dx=-0.205, dy=1.01)

# ============================================= (e) module internal consistency
axe = fig.add_subplot(gs[2, :])
for i, m in enumerate(MOD_ORDER):
    v = mic.loc[mic.module == m, "mean_pairwise_spearman"].values
    axe.scatter(np.full(len(v), i) + rng.uniform(-0.26, 0.26, len(v)), v,
                s=10, color=MOD_COL[m], alpha=0.55, linewidths=0, zorder=2)
    mu = float(np.mean(v))
    axe.plot([i - 0.42, i + 0.42], [mu, mu], color=MOD_COL[m], lw=2.2, zorder=3,
             solid_capstyle="butt")
    axe.text(i, 0.74, f"{mu:+.2f}", ha="center", va="bottom", fontsize=7,
             color=MOD_COL[m], fontweight="bold")
axe.axhline(0, color=DARK, lw=0.7, zorder=1)
axe.set_xticks(range(5))
axe.set_xticklabels([MOD_LABEL[m] for m in MOD_ORDER], fontsize=7)
for t, m in zip(axe.get_xticklabels(), MOD_ORDER):
    t.set_color(MOD_COL[m])
axe.set_ylabel("mean pairwise\ngene–gene ρ")
axe.set_xlim(-0.65, 4.65)
axe.set_ylim(-0.25, 0.88)
axe.set_title("Only the adhesome and YAP-target modules cohere "
              "(one point per analysis matrix, k = %d; bar = mean)"
              % mic.matrix_key.nunique(), fontsize=8, loc="left", pad=6)
panel_letter(axe, "e", dx=-0.062, dy=1.03)

tb = fig.get_tightbbox(fig.canvas.get_renderer())
print("canvas %.1f x %.1f mm | content %.1f .. %.1f x %.1f .. %.1f mm"
      % (fig.get_size_inches()[0] * 25.4, fig.get_size_inches()[1] * 25.4,
         tb.x0 * 25.4, tb.x1 * 25.4, tb.y0 * 25.4, tb.y1 * 25.4))
fig.savefig(OUT, dpi=300,
            bbox_inches=mpl.transforms.Bbox([[0, 0], list(fig.get_size_inches())]),
            pad_inches=0)   # exactly 180 mm wide, like the other project figures
print("saved", OUT)
print("flow:", N_UNION, N_TRIAGE, N_SIZE, N_META, N_QUALIFY,
      "| bulk", N_BULK_SERIES, "->", N_BULK_TIER1, "->", N_MATRIX_BUILT,
      "->", N_BULK_MATRIX, "| sc", N_SC_SERIES, "->", N_SC)
print("b: NMIBC-unseparated", AMB_COHORTS, int(b.n_nmibc_unsep.sum()),
      "| Ta stated", int(b.n_Ta_stated.sum()))
print("c:", N_SC, "datasets", N_SC_LIB, "libraries", N_SC_CELL, "cells")
print("d: cohorts", k_abs, "| ANKRD1 median pct", round(med_ank, 2))
print("e: k =", mic.matrix_key.nunique(),
      {m: round(float(mic.loc[mic.module == m, "mean_pairwise_spearman"].mean()), 3)
       for m in MOD_ORDER})
```
