## Supplementary material for "Mechanosensing machinery in human bladder tumors is a myeloid program": Analysis code: fig2_stage_gradient.py

```
#!/usr/bin/env python3
"""Project H, Figure 2 — The mechanosensing machinery is stage-graded in human bladder tumors.

Reads ONLY Phase-2 result tables; no statistic is recomputed. Panel a shows the
stored per-patient module scores (already within-cohort z); its boxes and
per-cohort means are displays of those stored values. Panels b-d read pooled and
per-cohort effect sizes verbatim.

Sources, per panel
  a  results_bulk/module_scores_patient_stratum.csv  (score_<module>, stage_group,
     tissue_type == 'tumor'), restricted to the 11 matrices listed in the
     `cohorts` field of the primary-arm T1_vs_Ta rows of stage_meta_pooled.csv
  b  results_bulk/stage_meta_pooled.csv  arm == 'primary_stated_stage_only',
     level == 'module', contrast == 'T2plus_vs_Ta'
     (pooled_g, ci_low, ci_high, k, I2, p, n_group1_total, n_group2_total)
     + results_bulk/stage_meta_leave_one_out.csv (min/max of pooled_g_loo)
  c  same tables, contrast == 'T1_vs_Ta'
  d  results_bulk/stage_effectsizes_per_cohort.csv (g, se_g, n_group1, n_group2)
     for variable == 'yap_targets', contrast == 'T2plus_vs_Ta', primary arm;
     pooled diamond from stage_meta_pooled.csv
  e  results_bulk/background_panel_calibration.csv, adjustment == 'none',
     contrast == 'T2plus_vs_Ta' (observed_pooled_g, null_mean, null_sd,
     null_p95, p_empirical_two_sided)

The composition-adjustment comparison that used to be panel f now lives in
Figure 4a, where the unadjusted reference is the matched same-patient fit.
"""
import os
import sys

import matplotlib as mpl
import matplotlib.pyplot as plt
import numpy as np
import pandas as pd
from matplotlib.patches import Polygon
from matplotlib.transforms import blended_transform_factory

ROOT = "/Users/zhaoqingcong/Documents/My Mac/Documents/Stony Brook/Code/Claude/bioinfo project/H/"
DATA = ROOT + "数据/"
OUT = ROOT + "图/Figure2.png"
SCRIPTS = os.path.dirname(os.path.abspath(__file__)) if "__file__" in globals() else ROOT + "脚本"
if SCRIPTS not in sys.path:
    sys.path.insert(0, SCRIPTS)
from figure_style_helpers import (apply_figure_style, panel_letter,  # noqa: E402
                                  MOD_ORDER, MOD_LABEL, fmt_p)

apply_figure_style(frame="open", sizes=(8, 7, 6))

ARM = "primary_stated_stage_only"

MOD_COL = {"channels": "#4C72B0", "yap_targets": "#C44E52", "adhesome": "#55A868",
           "nuclear": "#8172B2", "galectins": "#CCB974"}
GREY = "#8C8C8C"

pool = pd.read_csv(DATA + "results_bulk/stage_meta_pooled.csv")
loo = pd.read_csv(DATA + "results_bulk/stage_meta_leave_one_out.csv")
per = pd.read_csv(DATA + "results_bulk/stage_effectsizes_per_cohort.csv")
scores = pd.read_csv(DATA + "results_bulk/module_scores_patient_stratum.csv")

pm = pool[(pool.arm == ARM) & (pool.level == "module")]
lm = loo[(loo.arm == ARM) & (loo.level == "module")]

COH11 = sorted(set(pm[(pm.contrast == "T1_vs_Ta")].cohorts.iloc[0].split("|")))

fig = plt.figure(figsize=(180 / 25.4, 200 / 25.4))
gs_a = fig.add_gridspec(1, 1, left=0.105, right=0.985, top=0.930, bottom=0.775)
gs_b = fig.add_gridspec(1, 1, left=0.135, right=0.985, top=0.690, bottom=0.590)
gs_c = fig.add_gridspec(1, 1, left=0.135, right=0.985, top=0.480, bottom=0.380)
gs_d = fig.add_gridspec(1, 1, left=0.045, right=0.560, top=0.240, bottom=0.075)
gs_e = fig.add_gridspec(1, 1, left=0.730, right=0.985, top=0.240, bottom=0.110)


def _xlim_for(d0, d1, f0, f1):
    """x-limits that place the data range [d0, d1] in axes fractions [f0, f1],
    leaving the rest of the axes free for text columns."""
    unit = (d1 - d0) / (f1 - f0)
    return (d0 - f0 * unit, d1 + (1 - f1) * unit)

# ========================================= (a) module score by stage, 5 modules
gsa = gs_a[0, 0].subgridspec(1, 5, wspace=0.16)
STAGES = ["Ta", "T1", "T2plus"]
STAGE_LAB = {"Ta": "Ta", "T1": "T1", "T2plus": "T2+"}
sub = scores[(scores.matrix_key.isin(COH11)) & (scores.tissue_type == "tumour")
             & (scores.stage_group.isin(STAGES))]
n_by_stage = sub.groupby("stage_group").size()
axes_a = []
for j, m in enumerate(MOD_ORDER):
    ax = fig.add_subplot(gsa[0, j], sharey=axes_a[0] if axes_a else None)
    axes_a.append(ax)
    col = MOD_COL[m]
    data = [sub.loc[sub.stage_group == s, "score_" + m].dropna().values for s in STAGES]
    ax.boxplot(data, positions=[0, 1, 2], widths=0.60, showfliers=False,
               patch_artist=True, medianprops=dict(color="white", lw=1.2),
               whiskerprops=dict(color=col, lw=0.8), capprops=dict(color=col, lw=0.8),
               boxprops=dict(facecolor=col, edgecolor=col, alpha=0.55, lw=0.8))
    for c in COH11:  # per-cohort means, one connected line per cohort
        mu = [sub.loc[(sub.matrix_key == c) & (sub.stage_group == s), "score_" + m].mean()
              for s in STAGES]
        xs = [k for k, v in enumerate(mu) if not np.isnan(v)]
        ys = [mu[k] for k in xs]
        ax.plot(xs, ys, color="#4D4D4D", lw=0.45, alpha=0.55, zorder=3)
        ax.scatter(xs, ys, s=4.5, color="#2F2F2F", alpha=0.75, linewidths=0, zorder=4)
    ax.axhline(0, color=GREY, lw=0.6, zorder=1)
    ax.set_xticks([0, 1, 2])
    ax.set_xticklabels([STAGE_LAB[s] for s in STAGES], fontsize=6)
    ax.set_title(MOD_LABEL[m], fontsize=7, color=col, loc="center", pad=3)
    ax.set_xlim(-0.6, 2.6)
    if j == 0:
        ax.set_ylabel("module score\n(within-cohort z, patient)")
        panel_letter(ax, "a", dx=-0.47, dy=1.14)
    else:
        ax.tick_params(labelleft=False)
axes_a[0].set_ylim(-2.3, 2.6)
fig.text(0.105, 0.956,
         "Module score across T stage in the %d cohorts with stated T-stage labels\n"
         "box = patients, dark points = per-cohort means; n = %d Ta / %d T1 / %d T2+"
         % (len(COH11), n_by_stage["Ta"], n_by_stage["T1"], n_by_stage["T2plus"]),
         fontsize=7.2, ha="left", va="bottom")


# ------------------------------------------------------------------ forests b, c
# Data occupy the left DFRAC of each forest; the three numeric columns sit to the
# right of the largest CI, so no label can cross a point or an error bar.
DLO, DHI, DFRAC = -0.62, 1.45, 0.455
XLIM = _xlim_for(DLO, DHI, 0.0, DFRAC)
COLX = (0.500, 0.672, 0.845)       # axes-fraction x of the three text columns


def forest(ax, rows, letter, title):
    btr = blended_transform_factory(ax.transAxes, ax.transData)
    ypos = np.arange(len(rows))[::-1]
    for y, r in zip(ypos, rows):
        sig = not (r["lo"] <= 0 <= r["hi"])
        c = MOD_COL[r["variable"]] if sig else GREY
        ax.plot([r["loo_lo"], r["loo_hi"]], [y + 0.22] * 2, color=GREY, lw=2.6,
                alpha=0.45, solid_capstyle="butt", zorder=1)
        ax.plot([r["lo"], r["hi"]], [y, y], color=c, lw=1.3, zorder=3)
        for xx in (r["lo"], r["hi"]):
            ax.plot([xx, xx], [y - 0.13, y + 0.13], color=c, lw=1.0, zorder=3)
        ax.scatter([r["g"]], [y], s=26, color=c, zorder=4, marker="s")
        ax.text(COLX[0], y, "%+.2f [%+.2f, %+.2f]" % (r["g"], r["lo"], r["hi"]),
                transform=btr, ha="left", va="center", fontsize=6, color="#2F2F2F")
        ax.text(COLX[1], y, "I\u00b2 %.0f%% \u00b7 p %s" % (r["I2"], fmt_p(r["p"])),
                transform=btr, ha="left", va="center", fontsize=6, color="#6E6E6E")
        ax.text(COLX[2], y, "%+.2f to %+.2f" % (r["loo_lo"], r["loo_hi"]),
                transform=btr, ha="left", va="center", fontsize=6, color="#6E6E6E")
    for x, lab in zip(COLX, ["pooled g [95% CI]", "I\u00b2 \u00b7 p",
                             "leave-one-out range"]):
        ax.text(x, len(rows) - 0.40, lab, transform=btr, ha="left", va="center",
                fontsize=6.0, color="#8C8C8C", style="italic")
    ax.axvline(0, color="#4D4D4D", lw=0.7, zorder=2)
    ax.set_yticks(ypos)
    ax.set_yticklabels([MOD_LABEL[r["variable"]] for r in rows], fontsize=6.4)
    for t, r in zip(ax.get_yticklabels(), rows):
        t.set_color(MOD_COL[r["variable"]])
    ax.set_ylim(-0.75, len(rows) - 0.15)
    ax.set_xlim(*XLIM)
    ax.set_xticks([-0.5, 0.0, 0.5, 1.0])
    ax.spines["bottom"].set_bounds(DLO, DHI)
    ax.set_xlabel("pooled Hedges' g (95% CI)")
    ax.xaxis.set_label_coords(DFRAC / 2, -0.34)
    ax.set_title(title, fontsize=7.2, loc="left", pad=12)
    panel_letter(ax, letter, dx=-0.155, dy=1.06)


def build_rows(contrast):
    out = []
    for m in MOD_ORDER:
        p = pm[(pm.contrast == contrast) & (pm.variable == m)].iloc[0]
        lrange = lm[(lm.contrast == contrast) & (lm.variable == m)].pooled_g_loo
        out.append(dict(variable=m, g=p.pooled_g, lo=p.ci_low, hi=p.ci_high, k=int(p.k),
                        I2=p.I2, p=p.p, n1=int(p.n_group1_total), n2=int(p.n_group2_total),
                        loo_lo=float(lrange.min()), loo_hi=float(lrange.max())))
    return out


rb = build_rows("T2plus_vs_Ta")
axb = fig.add_subplot(gs_b[0, 0])
forest(axb, rb, "b",
       "T2+ vs Ta: four of five modules rise\n"
       "k = %d matrices, %d vs %d patients;  gray bar = leave-one-cohort-out range, "
       "gray marker = 95%% CI includes 0"
       % (rb[0]["k"], rb[0]["n1"], rb[0]["n2"]))

rc = build_rows("T1_vs_Ta")
axc = fig.add_subplot(gs_c[0, 0])
forest(axc, rc, "c",
       "T1 vs Ta: the YAP-target module increased, whereas the channel module "
       "decreased\nk = %d matrices, %d vs %d patients"
       % (rc[0]["k"], rc[0]["n1"], rc[0]["n2"]))

# ==================================== (d) per-cohort forest, YAP targets, T2+ vs Ta
axd = fig.add_subplot(gs_d[0, 0])
pc = per[(per.arm == ARM) & (per.level == "module") & (per.contrast == "T2plus_vs_Ta")
         & (per.variable == "yap_targets")].copy()
pc["lo"] = pc.g - 1.96 * pc.se_g
pc["hi"] = pc.g + 1.96 * pc.se_g
pc = pc.sort_values("g", ascending=False).reset_index(drop=True)
pool_y = pm[(pm.contrast == "T2plus_vs_Ta") & (pm.variable == "yap_targets")].iloc[0]
col = MOD_COL["yap_targets"]
XLIM_D = _xlim_for(0.0, 2.55, 0.380, 0.730)
btr_d = blended_transform_factory(axd.transAxes, axd.transData)
n = len(pc)
ypos = np.arange(n)[::-1] + 1
for y, r in zip(ypos, pc.itertuples()):
    axd.plot([r.lo, r.hi], [y, y], color=col, lw=1.2, zorder=3)
    for xx in (r.lo, r.hi):
        axd.plot([xx, xx], [y - 0.14, y + 0.14], color=col, lw=0.9, zorder=3)
    w = 1.0 / r.se_g ** 2
    axd.scatter([r.g], [y], s=9 + 130 * w / (1.0 / pc.se_g.pow(2)).max(), color=col,
                marker="s", zorder=4)
    axd.text(0.0, y, r.matrix_key, transform=btr_d, ha="left", va="center", fontsize=6)
    axd.text(0.300, y, "%d vs %d" % (r.n_group1, r.n_group2), transform=btr_d,
             ha="center", va="center", fontsize=6, color="#4D4D4D")
    axd.text(1.0, y, "%+.2f [%+.2f, %+.2f]" % (r.g, r.lo, r.hi), transform=btr_d,
             ha="right", va="center", fontsize=6, color="#2F2F2F")
g0, lo0, hi0 = pool_y.pooled_g, pool_y.ci_low, pool_y.ci_high
axd.add_patch(Polygon([[lo0, 0], [g0, 0.30], [hi0, 0], [g0, -0.30]], closed=True,
                      facecolor=col, edgecolor=col, zorder=5))
axd.text(0.0, 0, "pooled (RE)", transform=btr_d, ha="left", va="center", fontsize=6,
         fontweight="bold")
axd.text(0.300, 0, "%d vs %d" % (pool_y.n_group1_total, pool_y.n_group2_total),
         transform=btr_d, ha="center", va="center", fontsize=6, color="#4D4D4D")
axd.text(1.0, 0, "%+.2f [%+.2f, %+.2f]" % (g0, lo0, hi0), transform=btr_d, ha="right",
         va="center", fontsize=6, color="#2F2F2F", fontweight="bold")
axd.text(0.260, n + 0.85, "T2+ vs Ta\npatients", transform=btr_d, ha="center",
         va="center", fontsize=6, color="#4D4D4D", linespacing=1.2)
axd.axvline(0, color="#4D4D4D", lw=0.7, zorder=2)
axd.axvline(g0, color=col, lw=0.6, ls=(0, (3, 2)), zorder=1)
axd.set_yticks([])
axd.set_ylim(-0.80, n + 1.95)
axd.set_xlim(*XLIM_D)
axd.set_xticks([0, 0.5, 1, 1.5, 2, 2.5])
axd.spines["bottom"].set_bounds(0, 2.5)
axd.spines["left"].set_visible(False)
axd.set_xlabel("Hedges' g, T2+ vs Ta (95% CI)")
axd.xaxis.set_label_coords(0.555, -0.175)
axd.set_title("YAP-target module, per cohort: I\u00b2 = %.0f%%, no cohort dissents\n"
              "(marker area \u221d inverse variance)" % pool_y.I2, fontsize=7.2,
              loc="left", pad=14)
panel_letter(axd, "d", dx=-0.030, dy=1.09)

# ================================================ (e) background calibration
bg = pd.read_csv(DATA + "results_bulk/background_panel_calibration.csv")
bgu = bg[(bg.arm == ARM) & (bg.contrast == "T2plus_vs_Ta") & (bg.adjustment == "none")]
bgu = bgu.set_index("module").loc[MOD_ORDER].reset_index()
axe = fig.add_subplot(gs_e[0, 0])
ypos_e = np.arange(len(bgu))[::-1]
btr_e = blended_transform_factory(axe.transAxes, axe.transData)
for y, r in zip(ypos_e, bgu.itertuples()):
    c = MOD_COL[r.module]
    axe.plot([r.null_mean - 1.96 * r.null_sd, r.null_mean + 1.96 * r.null_sd], [y, y],
             color="#BFBFBF", lw=5, solid_capstyle="butt", zorder=1)
    axe.plot([r.null_p95, r.null_p95], [y - 0.20, y + 0.20], color="#7F7F7F", lw=1.0,
             zorder=2)
    out = r.p_empirical_two_sided < 0.05
    axe.plot([r.observed_pooled_g], [y], marker="D" if out else "o", ms=6 if out else 5,
             color=c, mec="black" if out else c, mew=0.8 if out else 0, zorder=3)
    axe.text(1.0, y, "p %s" % fmt_p(r.p_empirical_two_sided), transform=btr_e,
             va="center", ha="right", fontsize=6,
             color="black" if out else "#666666",
             fontweight="bold" if out else "normal")
axe.axvline(0, color="#999999", lw=0.8, zorder=0)
axe.set_yticks(ypos_e)
axe.set_yticklabels([MOD_LABEL[m] for m in bgu.module], fontsize=6.4)
for tl, m in zip(axe.get_yticklabels(), bgu.module):
    tl.set_color(MOD_COL[m])
axe.set_xlim(*_xlim_for(-1.10, 1.30, 0.0, 0.615))
axe.set_ylim(-0.60, len(bgu) - 0.30)
axe.set_xticks([-1, 0, 1])
axe.spines["bottom"].set_bounds(-1, 1.25)
axe.set_xlabel("pooled Hedges' g, T2+ vs Ta")
axe.xaxis.set_label_coords(0.31, -0.22)
axe.tick_params(axis="x", labelsize=6)
axe.set_title("Only YAP targets leave the\nrandom-gene-set background\n(%s draws, size-matched)" % f"{int(bgu.n_draws.iloc[0]):,}",
              fontsize=7.2, loc="left", pad=14)
axe.text(0.0, -0.37, "bar = null mean \u00b1 1.96 SD\ntick = null 95th pct\n"
         "diamond = empirical p < 0.05", transform=axe.transAxes,
         fontsize=6.0, color="#666666", ha="left", va="top")
panel_letter(axe, "e", dx=-0.30, dy=1.12)

tb = fig.get_tightbbox(fig.canvas.get_renderer())
print("canvas %.1f x %.1f mm | content %.1f .. %.1f x %.1f .. %.1f mm"
      % (fig.get_size_inches()[0] * 25.4, fig.get_size_inches()[1] * 25.4,
         tb.x0 * 25.4, tb.x1 * 25.4, tb.y0 * 25.4, tb.y1 * 25.4))
fig.savefig(OUT, dpi=300,
            bbox_inches=mpl.transforms.Bbox([[0, 0], list(fig.get_size_inches())]),
            pad_inches=0)   # exactly 180 mm wide, like the other project figures
print("saved", OUT)
print("a: cohorts", len(COH11), "n", dict(n_by_stage))
print("b T2+vsTa:", [(r["variable"], round(r["g"], 3), round(r["loo_lo"], 2),
                      round(r["loo_hi"], 2), round(r["I2"], 1), fmt_p(r["p"]))
                     for r in rb])
print("c T1vsTa:", [(r["variable"], round(r["g"], 3), round(r["I2"], 1), fmt_p(r["p"]))
                    for r in rc])
print("d pooled yap:", round(g0, 3), round(lo0, 3), round(hi0, 3), "I2", pool_y.I2,
      "k", int(pool_y.k), "| per-cohort g range",
      round(pc.g.min(), 2), round(pc.g.max(), 2))
print("e:", [(r.module, round(r.observed_pooled_g, 3), fmt_p(r.p_empirical_two_sided))
             for r in bgu.itertuples()])
```
