## Supplementary material for "Mechanosensing machinery in human bladder tumors is a myeloid program": Analysis code: fig3_gene_level_resolution.py

```
#!/usr/bin/env python3
"""Project H, Figure 3 — Gene-level resolution: the channel module dissociates.

Reads ONLY Phase-2 result tables; no statistic is recomputed. Per-cohort CIs in
panel b are drawn as g ± 1.96·se_g from the stored g and se_g.

Sources, per panel
  a  results_bulk/stage_meta_pooled.csv, arm == 'primary_stated_stage_only',
     level == 'gene', contrast == 'T2plus_vs_Ta'
     (pooled_g, ci_low, ci_high, k, p_fdr_within_contrast_level)
     gene -> module mapping from 数据/gene_panel_v1.csv
  b  results_bulk/stage_effectsizes_per_cohort.csv (g, se_g), same arm and
     contrast, variable in {PIEZO1, PIEZO2, TRPV4}; pooled diamond from
     stage_meta_pooled.csv

The paired tumour/adjacent-normal panel moved to Figure 4b; the ANKRD1
detectability panel is Figure 1d and is no longer repeated here.
"""
import os
import sys

import matplotlib as mpl
import matplotlib.pyplot as plt
import numpy as np
import pandas as pd
from matplotlib.patches import Polygon

ROOT = "/Users/zhaoqingcong/Documents/My Mac/Documents/Stony Brook/Code/Claude/bioinfo project/H/"
DATA = ROOT + "数据/"
OUT = ROOT + "图/Figure3.png"
SCRIPTS = os.path.dirname(os.path.abspath(__file__)) if "__file__" in globals() else ROOT + "脚本"
if SCRIPTS not in sys.path:
    sys.path.insert(0, SCRIPTS)
from figure_style_helpers import (apply_figure_style, panel_letter,  # noqa: E402
                                  MOD_ORDER, MOD_LABEL)

apply_figure_style(frame="open", sizes=(8, 7, 6))

ARM = "primary_stated_stage_only"
MOD_COL = {"channels": "#4C72B0", "yap_targets": "#C44E52", "adhesome": "#55A868",
           "nuclear": "#8172B2", "galectins": "#CCB974"}
GREY = "#8C8C8C"

pool = pd.read_csv(DATA + "results_bulk/stage_meta_pooled.csv")
per = pd.read_csv(DATA + "results_bulk/stage_effectsizes_per_cohort.csv")
panel = pd.read_csv(DATA + "gene_panel_v1.csv")
GENE_MOD = dict(zip(panel.symbol, panel.module))

fig = plt.figure(figsize=(180 / 25.4, 122 / 25.4))
gs_a = fig.add_gridspec(1, 1, left=0.165, right=0.505, top=0.845, bottom=0.075)
gs_b = fig.add_gridspec(3, 1, left=0.690, right=0.985, top=0.820, bottom=0.115,
                        hspace=0.28)

# ============================== (a) all 24 genes, pooled g, T2+ vs Ta, by module
ga = pool[(pool.arm == ARM) & (pool.level == "gene")
          & (pool.contrast == "T2plus_vs_Ta")].copy()
ga["module"] = ga.variable.map(GENE_MOD)
ga["fdr"] = ga.p_fdr_within_contrast_level
axa = fig.add_subplot(gs_a[0, 0])
y = 0
yticks, ylabels, ycols, band_edges = [], [], [], []
for m in MOD_ORDER:
    blk = ga[ga.module == m].sort_values("pooled_g")
    start = y
    for r in blk.itertuples():
        sig = r.fdr < 0.05
        c = MOD_COL[m] if sig else GREY
        excluded = r.variable == "ANKRD1"
        axa.plot([0, r.pooled_g], [y, y], color=c, lw=0.8, alpha=0.75, zorder=2)
        axa.plot([r.ci_low, r.ci_high], [y, y], color=c, lw=1.1, zorder=3)
        axa.scatter([r.pooled_g], [y], s=20, zorder=4,
                    facecolor="white" if excluded else c, edgecolor=c,
                    linewidths=0.9 if excluded else 0)
        yticks.append(y)
        ylabels.append(r.variable + (" †" if excluded else ""))
        ycols.append(c if sig else "#5A5A5A")
        y += 1
    band_edges.append((start - 0.5, y - 0.5, m))
    y += 0.9
btr = mpl.transforms.blended_transform_factory(axa.transAxes, axa.transData)
for y0, y1, m in band_edges:
    axa.add_patch(mpl.patches.Rectangle((-0.345, y0), 0.022, y1 - y0, clip_on=False,
                                        transform=btr, facecolor=MOD_COL[m],
                                        edgecolor="none"))
    axa.text(-0.365, (y0 + y1) / 2, MOD_LABEL[m], rotation=90, ha="right", va="center",
             transform=btr, fontsize=6, color=MOD_COL[m], clip_on=False)
axa.axvline(0, color="#4D4D4D", lw=0.7, zorder=1)
axa.set_yticks(yticks)
axa.set_yticklabels(ylabels, fontsize=6, style="italic")
for t, c in zip(axa.get_yticklabels(), ycols):
    t.set_color(c)
axa.set_ylim(y - 0.4, -0.9)   # MOD_ORDER reads top to bottom
axa.set_xlim(-0.95, 1.65)
axa.set_xticks([-0.5, 0, 0.5, 1.0, 1.5])
axa.set_xlabel("pooled Hedges' g, T2+ vs Ta (95% CI)")
axa.set_title("Gene level, T2+ vs Ta\nk = %d matrices (6 for genes missing on a "
              "platform)\ngray = BH-FDR ≥ 0.05;  † not interpreted (Figure 1d)"
              % int(ga.k.max()), fontsize=6.8, loc="left", pad=4)
panel_letter(axa, "a", dx=-0.46, dy=1.045)

# ======================= (b) per-cohort forests for the three channel genes
chan = per[(per.arm == ARM) & (per.level == "gene") & (per.contrast == "T2plus_vs_Ta")
           & (per.variable.isin(["PIEZO1", "PIEZO2", "TRPV4"]))].copy()
chan["lo"] = chan.g - 1.96 * chan.se_g
chan["hi"] = chan.g + 1.96 * chan.se_g
order = sorted(chan.matrix_key.unique())
col = MOD_COL["channels"]
axes_b = []
for j, gene in enumerate(["PIEZO1", "PIEZO2", "TRPV4"]):
    ax = fig.add_subplot(gs_b[j, 0])
    axes_b.append(ax)
    d = chan[chan.variable == gene].set_index("matrix_key").reindex(order)
    ypos = np.arange(len(order))[::-1] + 1
    for yy, k_ in zip(ypos, order):
        r = d.loc[k_]
        if np.isnan(r.g):
            ax.text(0, yy, "n.d.", ha="center", va="center", fontsize=6.0, color=GREY)
            continue
        ax.plot([r.lo, r.hi], [yy, yy], color=col, lw=0.9, zorder=3)
        ax.scatter([r.g], [yy], s=9, color=col, marker="s", zorder=4)
    p = pool[(pool.arm == ARM) & (pool.level == "gene")
             & (pool.contrast == "T2plus_vs_Ta") & (pool.variable == gene)].iloc[0]
    ax.add_patch(Polygon([[p.ci_low, 0], [p.pooled_g, 0.34], [p.ci_high, 0],
                          [p.pooled_g, -0.34]], closed=True, facecolor=col,
                         edgecolor=col, zorder=5))
    ax.axvline(0, color="#4D4D4D", lw=0.7, zorder=1)
    ax.set_xlim(-2.0, 1.6)
    ax.set_xticks([-1.5, 0, 1.5])
    ax.set_ylim(-0.85, len(order) + 0.55)
    ax.set_yticks(ypos.tolist() + [0])
    ax.set_yticklabels(order + ["pooled"], fontsize=6)
    ax.get_yticklabels()[-1].set_fontweight("bold")
    ax.text(0.02, 0.99, "%s  %+.2f [%+.2f, %+.2f]"
            % (gene, p.pooled_g, p.ci_low, p.ci_high), transform=ax.transAxes,
            fontsize=6.6, ha="left", va="bottom",
            color=col if p.p_fdr_within_contrast_level < 0.05 else "#5A5A5A")
    if j < 2:
        ax.tick_params(labelbottom=False)
axes_b[2].set_xlabel("Hedges' g, T2+ vs Ta (95% CI)", fontsize=7)
fig.text(0.690, 0.880, "The channel module's null is an average\nof opposing genes "
         "(one row per cohort,\nk = %d; diamond = random-effects pooled)" % len(order),
         fontsize=7.2, ha="left", va="bottom", linespacing=1.3)
panel_letter(axes_b[0], "b", dx=-0.33, dy=1.11)

tb = fig.get_tightbbox(fig.canvas.get_renderer())
print("canvas %.1f x %.1f mm | content %.1f .. %.1f x %.1f .. %.1f mm"
      % (fig.get_size_inches()[0] * 25.4, fig.get_size_inches()[1] * 25.4,
         tb.x0 * 25.4, tb.x1 * 25.4, tb.y0 * 25.4, tb.y1 * 25.4))
fig.savefig(OUT, dpi=300,
            bbox_inches=mpl.transforms.Bbox([[0, 0], list(fig.get_size_inches())]),
            pad_inches=0)   # exactly 180 mm wide, like the other project figures
print("saved", OUT)
print("a genes", len(ga), "| sig", int((ga.fdr < 0.05).sum()),
      "| ANKRD1 g", round(float(ga.loc[ga.variable == "ANKRD1", "pooled_g"].iloc[0]), 3))
print("b pooled:", [(g_, round(float(pool[(pool.arm == ARM) & (pool.level == "gene")
      & (pool.contrast == "T2plus_vs_Ta") & (pool.variable == g_)].pooled_g.iloc[0]), 3))
      for g_ in ["PIEZO1", "PIEZO2", "TRPV4"]])
print("b cohorts:", order)
```
