## Supplementary material for "Mechanosensing machinery in human bladder tumors is a myeloid program": Analysis code: fig4_composition_adjustment.py

```
#!/usr/bin/env python3
"""Project H, Figure 4 — What survives adjustment for tumor composition and clinical covariates.

Reads ONLY Phase-4 result tables; no statistic is recomputed. Every adjusted
effect is shown against the unadjusted fit in the SAME matrices and patients
(the `unadjusted_matched_*` rows), not against the full-cohort unadjusted
meta-analysis, because two of the three adjustment schemes are scorable in only
6 of the 7 matrices.

Sources, per panel
  a  results_bulk/stage_composition_adjusted.csv, arm == 'primary_stated_stage_only',
     level == 'module', contrast == 'T2plus_vs_Ta'; for each scheme the adjusted
     row and its 'unadjusted_matched_<scheme>' row (pooled_g, ci_low, ci_high, k,
     p_fdr_within_contrast_level_adjustment)
  b  results_bulk/paired_tumour_normal_GSE293398.csv, level == 'module'
     (cohens_dz, ci_low, ci_high, n_pairs, p_fdr_within_level)
  c  same table as a, level == 'gene'; gene -> module from 数据/gene_panel_v1.csv
  d  results_bulk/covariate_sensitivity.csv (analysis == 'stage_effect',
     variable == 'yap_targets', level == 'pooled', adjustment in
     {proliferation, sex} with their matched unadjusted rows) and
     results_bulk/subtype_association_and_adjustment.csv
     (analysis == 'stage_effect_subtype_adjusted', same variable/level,
     adjustment == 'subtype' with its matched unadjusted row)
  e  results_bulk/background_panel_calibration.csv, arm == 'primary_stated_stage_only',
     contrast == 'T2plus_vs_Ta', the four adjusted schemes (observed_pooled_g,
     null_mean, null_sd, null_p95, p_empirical_two_sided)
"""
import os
import sys

import matplotlib as mpl
import matplotlib.pyplot as plt
import numpy as np
import pandas as pd
from matplotlib.lines import Line2D
from matplotlib.transforms import blended_transform_factory

ROOT = "/Users/zhaoqingcong/Documents/My Mac/Documents/Stony Brook/Code/Claude/bioinfo project/H/"
DATA = ROOT + "数据/"
OUT = ROOT + "图/Figure4.png"
SCRIPTS = os.path.dirname(os.path.abspath(__file__)) if "__file__" in globals() else ROOT + "脚本"
if SCRIPTS not in sys.path:
    sys.path.insert(0, SCRIPTS)
from figure_style_helpers import (apply_figure_style, panel_letter,  # noqa: E402
                                  MOD_ORDER, MOD_LABEL, MOD_LABEL_WRAP, fmt_p)

apply_figure_style(frame="open", sizes=(8, 7, 6))

ARM = "primary_stated_stage_only"
CONTRAST = "T2plus_vs_Ta"
MOD_COL = {"channels": "#4C72B0", "yap_targets": "#C44E52", "adhesome": "#55A868",
           "nuclear": "#8172B2", "galectins": "#CCB974"}
GREY = "#8C8C8C"
LGREY = "#B5B5B5"
DARK = "#4D4D4D"

# scheme key -> label shown in the figure
SCHEMES = [("estimate_stromal", "ESTIMATE stromal"),
           ("estimate_stromal_immune", "ESTIMATE stromal + immune"),
           ("mcp_fibroblasts", "MCP fibroblasts")]

ca = pd.read_csv(DATA + "results_bulk/stage_composition_adjusted.csv")
ca = ca[(ca.arm == ARM) & (ca.contrast == CONTRAST)]
cam = ca[ca.level == "module"].set_index(["variable", "adjustment"])
cag = ca[ca.level == "gene"].set_index(["variable", "adjustment"])
paired = pd.read_csv(DATA + "results_bulk/paired_tumour_normal_GSE293398.csv")
cov = pd.read_csv(DATA + "results_bulk/covariate_sensitivity.csv")
sbt = pd.read_csv(DATA + "results_bulk/subtype_association_and_adjustment.csv")
bg = pd.read_csv(DATA + "results_bulk/background_panel_calibration.csv")
panel = pd.read_csv(DATA + "gene_panel_v1.csv")
GENE_MOD = dict(zip(panel.symbol, panel.module))

fig = plt.figure(figsize=(180 / 25.4, 232 / 25.4))
gs_a = fig.add_gridspec(1, 1, left=0.288, right=0.500, top=0.858, bottom=0.645)
gs_b = fig.add_gridspec(1, 1, left=0.700, right=0.900, top=0.880, bottom=0.775)
gs_c = fig.add_gridspec(1, 1, left=0.085, right=0.985, top=0.560, bottom=0.400)
gs_d = fig.add_gridspec(1, 1, left=0.150, right=0.440, top=0.293, bottom=0.163)
gs_e = fig.add_gridspec(1, 1, left=0.700, right=0.985, top=0.300, bottom=0.062)
COL_L, COL_R = 0.072, 0.588       # left edge of the two title columns


def _xlim_for(d0, d1, f0, f1):
    """x-limits placing data range [d0, d1] in axes fractions [f0, f1]."""
    unit = (d1 - d0) / (f1 - f0)
    return (d0 - f0 * unit, d1 + (1 - f1) * unit)


def before_after(ax, y, r_un, r_adj, colour, lw=1.1, ms=4.4):
    """Open marker = unadjusted fit in the matched patients, filled = adjusted."""
    ax.plot([r_un["ci_low"], r_un["ci_high"]], [y + 0.16] * 2, color=LGREY, lw=1.0,
            solid_capstyle="butt", zorder=2)
    ax.plot([r_un["g"]], [y + 0.16], "o", ms=ms, mfc="white", mec=GREY, mew=0.9,
            zorder=4)
    ax.annotate("", xy=(r_adj["g"], y - 0.16), xytext=(r_un["g"], y + 0.16),
                arrowprops=dict(arrowstyle="-|>", color=GREY, lw=0.6,
                                shrinkA=2.2, shrinkB=2.2), zorder=3)
    ax.plot([r_adj["ci_low"], r_adj["ci_high"]], [y - 0.16] * 2, color=colour, lw=lw,
            solid_capstyle="butt", zorder=4)
    ax.plot([r_adj["g"]], [y - 0.16], "o", ms=ms, mfc=colour, mec=colour, zorder=5)


# ============================ (a) five modules, three composition-adjustment schemes
axa = fig.add_subplot(gs_a[0, 0])
rows_a, yt_a, ytl_a, bands = [], [], [], []
y = 0.0
for m in MOD_ORDER:
    start = y
    for key, lab in SCHEMES:
        adj = cam.loc[(m, key)]
        un = cam.loc[(m, "unadjusted_matched_" + key)]
        rows_a.append((m, key, float(un.pooled_g), float(adj.pooled_g),
                       int(adj.k), float(adj.p_fdr_within_contrast_level_adjustment)))
        before_after(axa, y,
                     dict(g=un.pooled_g, ci_low=un.ci_low, ci_high=un.ci_high),
                     dict(g=adj.pooled_g, ci_low=adj.ci_low, ci_high=adj.ci_high),
                     MOD_COL[m])
        yt_a.append(y)
        ytl_a.append("%s  (k = %d)" % (lab, int(adj.k)))
        y += 1
    bands.append((start, y - 1, m))
    y += 1.25
btr_a = blended_transform_factory(axa.transAxes, axa.transData)
for y0, y1, m in bands:
    axa.text(0.0, y0 - 0.80, MOD_LABEL[m], transform=btr_a, ha="left", va="center",
             fontsize=6.6, color=MOD_COL[m], fontweight="bold")
axa.axvline(0, color=DARK, lw=0.7, zorder=1)
axa.set_yticks(yt_a)
axa.set_yticklabels(ytl_a, fontsize=6.0)
axa.set_ylim(y - 1.25 + 0.6, -1.5)
axa.set_xlim(-0.95, 1.45)
axa.set_xticks([-0.5, 0, 0.5, 1.0])
axa.set_xlabel("pooled Hedges' g, T2+ vs Ta")
fig.text(COL_L, 0.900, "Adjusting for tumor composition removes every\n"
         "module effect except the YAP-target module,\n"
         "and turns the channel module negative", fontsize=7.2, ha="left", va="bottom")
fig.text(COL_L, 0.895, "open marker = unadjusted fit in the same matrices\n"
         "and patients \u00b7 filled = adjusted \u00b7 bars = 95% CI",
         fontsize=6.0, color="#666666", ha="left", va="top")
panel_letter(axa, "a", dx=-1.23, dy=1.245)

# ================================ (b) paired tumor vs adjacent normal, GSE293398
axb = fig.add_subplot(gs_b[0, 0])
pm = paired[paired.level == "module"].set_index("variable").loc[MOD_ORDER].reset_index()
ypos_b = np.arange(len(pm))
btr_b = blended_transform_factory(axb.transAxes, axb.transData)
for yy, r in zip(ypos_b, pm.itertuples()):
    sig = r.p_fdr_within_level < 0.05
    c = MOD_COL[r.variable] if sig else GREY
    axb.plot([r.ci_low, r.ci_high], [yy, yy], color=c, lw=1.2, zorder=3)
    for xx in (r.ci_low, r.ci_high):
        axb.plot([xx, xx], [yy - 0.13, yy + 0.13], color=c, lw=0.9, zorder=3)
    axb.scatter([r.cohens_dz], [yy], s=22, color=c, marker="s", zorder=4)
    axb.text(1.0, yy, "%+.2f" % r.cohens_dz, transform=btr_b, ha="right", va="center",
             fontsize=6, color="#2F2F2F")
axb.axvline(0, color=DARK, lw=0.7, zorder=2)
axb.set_yticks(ypos_b)
axb.set_yticklabels([MOD_LABEL[m] for m in pm.variable], fontsize=6.2)
for t, m in zip(axb.get_yticklabels(), pm.variable):
    t.set_color(MOD_COL[m])
axb.set_ylim(len(pm) - 0.4, -0.6)
axb.set_xlim(*_xlim_for(-0.75, 0.55, 0.0, 0.80))
axb.set_xticks([-0.5, 0, 0.5])
axb.spines["bottom"].set_bounds(-0.75, 0.55)
axb.set_xlabel("Cohen's $d_z$, tumor \u2212 adjacent normal")
axb.xaxis.set_label_coords(0.40, -0.23)
fig.text(COL_R, 0.900, "In the only matched design, the same modules are\n"
         "LOWER in tumor than in adjacent normal\n"
         "(GSE293398, %d pairs; gray = BH-FDR \u2265 0.05)" % int(pm.n_pairs.iloc[0]),
         fontsize=7.2, ha="left", va="bottom")
panel_letter(axb, "b", dx=-0.775, dy=1.52)

# ================== (c) 24 genes, unadjusted vs composition-adjusted effect sizes
axc = fig.add_subplot(gs_c[0, 0])
gene_order, gene_mod = [], {}
for m in MOD_ORDER:
    gs_ = [g for g in panel.loc[panel.module == m, "symbol"] if (g, "none") in cag.index]
    gene_order += gs_
    for g_ in gs_:
        gene_mod[g_] = m
MK = {"estimate_stromal": "o", "estimate_stromal_immune": "^", "mcp_fibroblasts": "s"}
sig_up, sig_dn = [], []
for i, g_ in enumerate(gene_order):
    m = gene_mod[g_]
    uns = [float(cag.loc[(g_, "unadjusted_matched_" + k), "pooled_g"]) for k, _ in SCHEMES]
    adjs = [float(cag.loc[(g_, k), "pooled_g"]) for k, _ in SCHEMES]
    fdrs = [float(cag.loc[(g_, k), "p_fdr_within_contrast_level_adjustment"])
            for k, _ in SCHEMES]
    n_up = sum(1 for a, f in zip(adjs, fdrs) if f < 0.05 and a > 0)
    n_dn = sum(1 for a, f in zip(adjs, fdrs) if f < 0.05 and a < 0)
    if n_up == len(SCHEMES):
        sig_up.append(g_)
    if n_dn == len(SCHEMES):
        sig_dn.append(g_)
    axc.plot([i, i], [np.mean(uns), np.mean(adjs)], color=LGREY, lw=0.8, zorder=1)
    for u in uns:
        axc.plot([i], [u], "o", ms=3.4, mfc="white", mec=GREY, mew=0.7, zorder=3)
    for (k, _), a in zip(SCHEMES, adjs):
        axc.plot([i], [a], MK[k], ms=3.2, color=MOD_COL[m], zorder=4)
    if n_up == len(SCHEMES) or n_dn == len(SCHEMES):
        axc.annotate(g_, xy=(i, max(adjs) if n_up else min(adjs)),
                     xytext=(0, 9 if n_up else -13), textcoords="offset points",
                     ha="center", va="bottom" if n_up else "top", fontsize=6,
                     style="italic", fontweight="bold", color=MOD_COL[m])
axc.axhline(0, color=DARK, lw=0.7, zorder=2)
axc.set_xticks(range(len(gene_order)))
axc.set_xticklabels(gene_order, rotation=90, fontsize=6, style="italic")
for t in axc.get_xticklabels():
    t.set_color(MOD_COL[gene_mod[t.get_text()]])
axc.set_xlim(-0.8, len(gene_order) - 0.2)
axc.set_ylim(-1.15, 1.45)
axc.set_yticks([-1.0, -0.5, 0, 0.5, 1.0])
axc.set_ylabel("pooled Hedges' g,\nT2+ vs Ta")
hl = [Line2D([], [], marker="o", ls="", ms=3.4, mfc="white", mec=GREY, mew=0.7,
             label="unadjusted, matched patients")]
hl += [Line2D([], [], marker=MK[k], ls="", ms=3.2, color="#555555", label=lab)
       for k, lab in SCHEMES]
axc.legend(handles=hl, frameon=False, fontsize=6, ncol=4, loc="upper left",
           bbox_to_anchor=(0.005, 1.035), handletextpad=0.35, columnspacing=1.4)
axc.set_title("Gene level: after every composition adjustment only %s stay "
              "significantly higher,\nand only %s stay significantly lower "
              "(BH-FDR < 0.05 within contrast, level and adjustment)"
              % (" and ".join(sig_up), " and ".join(sig_dn)),
              fontsize=7.2, loc="left", pad=16)
panel_letter(axc, "c", dx=-0.061, dy=1.265)

# ================= (d) YAP-target module under subtype, proliferation, sex adjustment
axd = fig.add_subplot(gs_d[0, 0])
cv = cov[(cov.analysis == "stage_effect") & (cov.variable == "yap_targets")
         & (cov.level == "pooled") & (cov.arm == ARM)]
sb = sbt[(sbt.analysis == "stage_effect_subtype_adjusted") & (sbt.variable == "yap_targets")
         & (sbt.level == "pooled") & (sbt.arm == ARM)]


def _cov_row(tab, contrast, adjustment):
    r = tab[(tab.contrast == contrast) & (tab.adjustment == adjustment)]
    if not len(r):
        return None
    r = r.iloc[0]
    return dict(g=float(r.estimate), ci_low=float(r.ci_low), ci_high=float(r.ci_high),
                k=int(r.k), n=int(r.n), fdr=float(r.p_fdr))


COVS = [("subtype", "molecular subtype", sb), ("proliferation", "proliferation", cv),
        ("sex", "sex", cv)]
y, yt_d, ytl_d, bands_d, rows_d = 0.0, [], [], [], []
for contrast, clab in [("T2plus_vs_Ta", "T2+ vs Ta"), ("T1_vs_Ta", "T1 vs Ta")]:
    start = y
    for key, lab, tab in COVS:
        adj = _cov_row(tab, contrast, key)
        un = _cov_row(tab, contrast, "unadjusted_matched_" + key)
        if adj is None or un is None:
            continue
        before_after(axd, y, un, adj, MOD_COL["yap_targets"])
        rows_d.append((contrast, key, un["g"], adj["g"], adj["k"], adj["n"]))
        yt_d.append(y)
        ytl_d.append(lab)
        axd.text(0.92, y, "k = %d, n = %d" % (adj["k"], adj["n"]),
                 transform=blended_transform_factory(axd.transAxes, axd.transData),
                 ha="right", va="center", fontsize=6.0, color="#777777")
        y += 1
    bands_d.append((start, y - 1, clab))
    y += 1.25
btr_d = blended_transform_factory(axd.transAxes, axd.transData)
for y0, y1, clab in bands_d:
    axd.text(0.0, y0 - 0.80, clab, transform=btr_d, ha="left", va="center",
             fontsize=6.6, color=DARK, fontweight="bold")
axd.axvline(0, color=DARK, lw=0.7, zorder=1)
axd.set_yticks(yt_d)
axd.set_yticklabels(ytl_d, fontsize=6.2)
axd.set_ylim(y - 1.25 + 0.6, -1.5)
axd.set_xlim(*_xlim_for(0.0, 1.85, 0.0, 0.62))
axd.set_xticks([0, 0.5, 1.0, 1.5])
axd.spines["bottom"].set_bounds(0, 1.85)
axd.set_xlabel("pooled Hedges' g, YAP-target module")
axd.xaxis.set_label_coords(0.31, -0.145)
fig.text(COL_L, 0.315, "The YAP-target stage effect is unchanged by adjustment\n"
         "for molecular subtype, proliferation or sex", fontsize=7.2, ha="left",
         va="bottom")
panel_letter(axd, "d", dx=-0.414, dy=1.40)

# ============== (e) adjusted module effects against the matching adjusted background
axe = fig.add_subplot(gs_e[0, 0])
bge = bg[(bg.arm == ARM) & (bg.contrast == CONTRAST)].set_index(["adjustment", "module"])
SCHEMES_E = SCHEMES + [("subtype", "molecular subtype")]
y, yt_e, ytl_e, bands_e, rows_e = 0.0, [], [], [], []
for key, lab in SCHEMES_E:
    start = y
    for m in MOD_ORDER:
        r = bge.loc[(key, m)]
        c = MOD_COL[m]
        axe.plot([r.null_mean - 1.96 * r.null_sd, r.null_mean + 1.96 * r.null_sd],
                 [y, y], color="#D2D2D2", lw=4.2, solid_capstyle="butt", zorder=1)
        axe.plot([r.null_p95, r.null_p95], [y - 0.22, y + 0.22], color="#7F7F7F",
                 lw=0.9, zorder=2)
        out = r.p_empirical_two_sided < 0.05
        axe.plot([r.observed_pooled_g], [y], marker="D" if out else "o",
                 ms=5.0 if out else 4.2, color=c, mec="black" if out else c,
                 mew=0.7 if out else 0, zorder=3)
        axe.text(1.0, y, "p %s" % fmt_p(r.p_empirical_two_sided),
                 transform=blended_transform_factory(axe.transAxes, axe.transData),
                 ha="right", va="center", fontsize=6.0,
                 color="black" if out else "#777777",
                 fontweight="bold" if out else "normal")
        rows_e.append((key, m, float(r.observed_pooled_g),
                       float(r.p_empirical_two_sided)))
        yt_e.append(y)
        ytl_e.append(MOD_LABEL[m])
        y += 1
    bands_e.append((start, y - 1, lab, int(r.k_matrices)))
    y += 1.15
axe.axvline(0, color="#999999", lw=0.8, zorder=0)
axe.set_yticks(yt_e)
axe.set_yticklabels(ytl_e, fontsize=6.0)
for t, lb in zip(axe.get_yticklabels(), ytl_e):
    t.set_color([c for m, c in MOD_COL.items() if MOD_LABEL[m] == lb][0])
axe.set_ylim(y - 1.15 + 0.6, -1.5)
axe.set_xlim(*_xlim_for(-0.95, 1.25, 0.0, 0.58))
axe.set_xticks([-0.5, 0, 0.5, 1.0])
axe.spines["bottom"].set_bounds(-0.95, 1.25)
axe.set_xlabel("pooled Hedges' g, T2+ vs Ta")
axe.xaxis.set_label_coords(0.29, -0.075)
btr_e = blended_transform_factory(axe.transAxes, axe.transData)
for y0, y1, lab, km in bands_e:
    head = lab.replace(" + immune", "\n+ immune")
    axe.text(-0.47, (y0 + y1) / 2,
             (head + "\n(k = %d)" % km) if "\n" not in head
             else head.replace("\n+ immune", "\n+ immune (k = %d)" % km),
             transform=btr_e,
             ha="right", va="center", fontsize=6.2, color=DARK, fontweight="bold",
             linespacing=1.25)
fig.text(COL_R, 0.315, "Against a background of random gene sets scored and\n"
         "adjusted the same way, only the subtype-adjusted\n"
         "YAP-target effect stays outside the null", fontsize=7.2, ha="left",
         va="bottom")
fig.text(COL_R, 0.008, "bar = null mean \u00b1 1.96 SD \u00b7 tick = null 95th pct\n"
         "diamond = empirical p < 0.05 \u00b7 %s draws"
         % f"{int(bge.n_draws.iloc[0]):,}", fontsize=6.0, color="#666666", ha="left",
         va="bottom")
panel_letter(axe, "e", dx=-0.544, dy=1.175)

tb = fig.get_tightbbox(fig.canvas.get_renderer())
print("canvas %.1f x %.1f mm | content %.1f .. %.1f x %.1f .. %.1f mm"
      % (fig.get_size_inches()[0] * 25.4, fig.get_size_inches()[1] * 25.4,
         tb.x0 * 25.4, tb.x1 * 25.4, tb.y0 * 25.4, tb.y1 * 25.4))
fig.savefig(OUT, dpi=300,
            bbox_inches=mpl.transforms.Bbox([[0, 0], list(fig.get_size_inches())]),
            pad_inches=0)   # exactly 180 mm wide, like the other project figures
print("saved", OUT)
print("a:", [(m, k, round(u, 3), round(a, 3), kk, round(f, 4))
             for m, k, u, a, kk, f in rows_a])
print("b:", pm[["variable", "n_pairs", "cohens_dz", "ci_low", "ci_high",
                "p_fdr_within_level"]].round(3).to_string())
print("c: up in all schemes", sig_up, "| down in all schemes", sig_dn,
      "| genes", len(gene_order))
print("d:", [(c, k, round(u, 3), round(a, 3), kk, nn) for c, k, u, a, kk, nn in rows_d])
print("e:", [(k, m, round(g_, 3), round(p_, 4)) for k, m, g_, p_ in rows_e])
```
