## Supplementary material for "Mechanosensing machinery in human bladder tumors is a myeloid program": Analysis code: fig5_tcga_external_validation.py

```
#!/usr/bin/env python3
"""Project H, Figure 5 — External validation in TCGA-BLCA.

Reads ONLY Phase-2 result CSVs. No statistic is recomputed.

(a) tcga_vs_geo_stage_sidebyside.csv  +  tcga_stage_effectsizes.csv
(b) prognosis_pooled.csv              +  tcga_survival.csv

The former panel (b) — module x cell-population estimates, GEO vs TCGA — has
moved to Figure 6b (section 3.6); its drawing code now lives in
fig6_module_immune_covariation.py.
"""
import os
import sys

import matplotlib as mpl
import matplotlib.pyplot as plt
import pandas as pd
from matplotlib.lines import Line2D

ROOT = os.path.join(os.path.dirname(os.path.abspath(__file__)), "..")
BULK = os.path.join(ROOT, "数据", "results_bulk")
OUT = os.path.join(ROOT, "图", "Figure5.png")

sys.path.insert(0, os.path.dirname(os.path.abspath(__file__)))
from figure_style_helpers import (apply_figure_style, panel_letter,   # noqa: E402
                                  MOD_ORDER, MOD_LABEL, fmt_p)

apply_figure_style(sizes=(8, 7, 6))
mpl.rcParams["savefig.bbox"] = "standard"      # fixed 180 mm canvas, no tight crop

MODCOL = {"channels": "#4C72B0", "yap_targets": "#C44E52", "adhesome": "#55A868",
          "nuclear": "#8172B2", "galectins": "#CCB974"}
GREY = "#8C8C8C"
MM = 1 / 25.4

# ----------------------------------------------------------------- data ----
side = pd.read_csv(os.path.join(BULK, "tcga_vs_geo_stage_sidebyside.csv"))
side_mod = side[side.level == "module"].set_index("variable")
tcga_st = pd.read_csv(os.path.join(BULK, "tcga_stage_effectsizes.csv"))
ajcc = tcga_st[(tcga_st.contrast == "TCGA_AJCC_III_IV_vs_II")
               & (tcga_st.level == "module")].set_index("variable")
pooled = pd.read_csv(os.path.join(BULK, "prognosis_pooled.csv"))
geo_os = pooled[(pooled.endpoint == "OS") & (pooled.model == "Cox")].set_index("module")
tcga_os = pd.read_csv(os.path.join(BULK, "tcga_survival.csv")).set_index("module")

assert not side.contrasts_are_identical.any(), "source declares the contrasts identical"
# one module order everywhere in the figure (figure_style_helpers.MOD_ORDER)
order = [m for m in MOD_ORDER if m in side_mod.index]
corder = [m for m in MOD_ORDER if m in geo_os.index]
# BH scope actually used in each source table
n_geo_tests = int(len(pooled))                       # 4 endpoints x 5 modules
n_tcga_tests = int(len(tcga_os))                     # 1 endpoint x 5 modules
n_geo_endpoints = int(pooled.endpoint.nunique())

# --------------------------------------------------------------- figure ----
FIG_W, FIG_H = 180.0, 91.0
fig = plt.figure(figsize=(FIG_W * MM, FIG_H * MM))
axa = fig.add_axes([0.140, 0.521, 0.275, 0.387])
axb = fig.add_axes([0.580, 0.521, 0.245, 0.387])

# ---- (a) stage effect sizes, GEO vs two TCGA contrasts ---------------------
SER = [("GEO  T2+ vs Ta  (k = 7; 498 vs 219 patients)", "o", True, +0.26),
       ("TCGA  pT3/pT4 vs pT2  (252 vs 118)", "s", False, 0.0),
       ("TCGA  AJCC III/IV vs II  (274 vs 129)", "^", False, -0.26)]
for i, mod in enumerate(order):
    s = side_mod.loc[mod]
    a = ajcc.loc[mod]
    vals = [(s.GEO_pooled_g, s.GEO_ci_low, s.GEO_ci_high),
            (s.TCGA_g, s.TCGA_ci_low, s.TCGA_ci_high),
            (a.g, a.ci_low, a.ci_high)]
    for (g, lo, hi), (_, mk, filled, dy) in zip(vals, SER):
        y, c = i + dy, MODCOL[mod]
        axa.plot([lo, hi], [y, y], color=c, lw=1.0, solid_capstyle="butt", zorder=2)
        axa.plot([g], [y], marker=mk, ms=4.2, mfc=c if filled else "white",
                 mec=c, mew=1.0, ls="none", zorder=3)
axa.axvline(0, color=GREY, lw=0.8, zorder=1)
axa.set_yticks(range(len(order)))
axa.set_yticklabels([MOD_LABEL[m] for m in order])
axa.set_ylim(-0.60, len(order) - 0.40)
axa.invert_yaxis()
axa.set_xlim(-0.60, 1.45)
axa.set_xlabel("Hedges' $g$ (95% CI)")
axa.set_title("TCGA reproduces the module ordering\nat about half the magnitude")
handles = [Line2D([], [], marker=mk, ms=4.2, ls="none", color=GREY,
                  mfc=GREY if f else "white", mec=GREY, label=lab)
           for lab, mk, f, _ in SER]
axa.legend(handles=handles, loc="upper left", bbox_to_anchor=(-0.01, -0.26),
           handletextpad=0.4, labelspacing=0.22, borderpad=0.0, fontsize=6)
axa.text(-0.01, -0.58, "Not the same contrast: TCGA-BLCA has no Ta group and no\n"
                       "normals, so it tests a within-MIBC sub-gradient only.",
         transform=axa.transAxes, fontsize=6, color=GREY, va="top", ha="left")

# ---- (b) overall-survival forest ------------------------------------------
SURV = [("GEO pooled, k = 4  (185 patients, 90 deaths)", "o", True, +0.22),
        ("TCGA-BLCA  (368 patients, 165 deaths)", "D", False, -0.22)]
QX_G, QX_T = 1.12, 1.36   # axes fraction on x, data on y
for i, mod in enumerate(corder):
    g, t = geo_os.loc[mod], tcga_os.loc[mod]
    rows = [(g.pooled_HR_or_OR, g.HR_ci_low, g.HR_ci_high, g.p_fdr, QX_G),
            (t.HR_per_SD, t.ci_low, t.ci_high, t.p_fdr, QX_T)]
    for (hr, lo, hi, q, qx), (_, mk, filled, dy) in zip(rows, SURV):
        y, c = i + dy, MODCOL[mod]
        axb.plot([lo, hi], [y, y], color=c, lw=1.0, zorder=2)
        axb.plot([hr], [y], marker=mk, ms=4.0, mfc=c if filled else "white",
                 mec=c, mew=1.0, ls="none", zorder=3)
        axb.text(qx, y, fmt_p(q), fontsize=6, va="center", ha="right",
                 transform=axb.get_yaxis_transform())
axb.axvline(1, color=GREY, lw=0.8, zorder=1)
axb.set_xscale("log")                       # hazard ratios on a log axis
axb.set_xticks([0.8, 1.0, 1.25, 1.6])
axb.set_xticklabels(["0.8", "1.0", "1.25", "1.6"])
axb.xaxis.set_minor_formatter(mpl.ticker.NullFormatter())
axb.xaxis.set_minor_locator(mpl.ticker.NullLocator())
axb.set_xlim(0.70, 1.85)
axb.set_yticks(range(len(corder)))
axb.set_yticklabels([MOD_LABEL[m] for m in corder])
axb.set_ylim(-1.45, len(corder) - 0.35)
axb.invert_yaxis()
axb.set_xlabel("Overall-survival hazard ratio\nper 1 SD of module score (95% CI, log axis)")
axb.set_title("Overall survival: null to weak in both\ncohorts — nothing survives FDR")
axb.text(QX_G, -1.40, "GEO\nBH $q$", fontsize=6, ha="right", va="top", style="italic",
         color=GREY, linespacing=1.3, transform=axb.get_yaxis_transform())
axb.text(QX_T, -1.40, "TCGA\nBH $q$", fontsize=6, ha="right", va="top", style="italic",
         color=GREY, linespacing=1.3, transform=axb.get_yaxis_transform())
handles = [Line2D([], [], marker=mk, ms=4.0, ls="none", color=GREY,
                  mfc=GREY if f else "white", mec=GREY, label=lab)
           for lab, mk, f, _ in SURV]
axb.legend(handles=handles, loc="upper left", bbox_to_anchor=(-0.01, -0.38),
           handletextpad=0.4, labelspacing=0.22, borderpad=0.0, fontsize=6)
axb.text(-0.01, -0.70,
         f"Different FDR scopes: GEO $q$ is corrected over all {n_geo_tests} tests\n"
         f"({n_geo_endpoints} endpoints × {len(corder)} modules), TCGA $q$ over the "
         f"{n_tcga_tests} tests of this\nendpoint. DSS, progression and recurrence behave the "
         "same way\n(Supplementary Table S16); no pooled estimate survives FDR.",
         transform=axb.transAxes, fontsize=6, color=GREY, va="top", ha="left")

panel_letter(axa, "a", dx=-0.215, dy=1.08)
panel_letter(axb, "b", dx=-0.225, dy=1.08)

fig.savefig(OUT, dpi=300, facecolor="white")
print("wrote", OUT, "size_mm", FIG_W, FIG_H,
      "| GEO BH tests:", n_geo_tests, "| TCGA BH tests:", n_tcga_tests)

# --------------------------------------------------------- bbox QA check ---
fig.canvas.draw()
r = fig.canvas.get_renderer()
texts = [(t, t.get_window_extent(r)) for t in fig.findobj(mpl.text.Text)
         if t.get_text().strip() and t.get_visible()]
ov = [(a.get_text()[:28], b.get_text()[:28]) for i, (a, ba) in enumerate(texts)
      for b, bb in texts[i + 1:]
      if ba.overlaps(bb) and a.get_rotation() == 0 and b.get_rotation() == 0]
out_of_canvas = [t.get_text()[:30] for t, b in texts
                 if b.x0 < -1 or b.y0 < -1 or b.x1 > fig.bbox.x1 + 1 or b.y1 > fig.bbox.y1 + 1]
print("text-text overlaps:", ov)
print("outside canvas:", out_of_canvas)
```
