## Supplementary material for "Mechanosensing machinery in human bladder tumors is a myeloid program": Analysis code: fig6_module_immune_covariation.py

```
#!/usr/bin/env python3
"""Project H, Figure 6 — The machinery co-varies with stromal and monocytic,
not lymphoid, composition.

Reads ONLY Phase-2 result CSVs; no statistic is recomputed.
(a) module_immune_correlation_pooled.csv        — pooled_rho, rho_ci_low/high, k
    (the former panel (b) dot-and-CI plot of the same numbers was dropped;
     cells whose 95% CI excludes 0 are now starred in the heatmap)
(b) tcga_vs_geo_module_immune_sidebyside.csv    — migrated here from Figure 5b
(c) module_immune_correlation_leave_one_out.csv — pooled_rho_loo, left_out
"""
import os
import sys

import matplotlib as mpl
import matplotlib.pyplot as plt
import numpy as np
import pandas as pd
from matplotlib.lines import Line2D

ROOT = os.path.join(os.path.dirname(os.path.abspath(__file__)), "..")
BULK = os.path.join(ROOT, "数据", "results_bulk")
OUT = os.path.join(ROOT, "图", "Figure6.png")

sys.path.insert(0, os.path.dirname(os.path.abspath(__file__)))
from figure_style_helpers import (apply_figure_style, panel_letter,   # noqa: E402
                                  MOD_ORDER, MOD_LABEL)

apply_figure_style(sizes=(8, 7, 6))
mpl.rcParams["savefig.bbox"] = "standard"      # fixed 180 mm canvas, no tight crop

MODCOL = {"channels": "#4C72B0", "yap_targets": "#C44E52", "adhesome": "#55A868",
          "nuclear": "#8172B2", "galectins": "#CCB974"}
GREY = "#8C8C8C"
POP = {"MCP_Fibroblasts": "Fibroblasts", "MCP_Endothelial_cells": "Endothelial",
       "MCP_Monocytic_lineage": "Monocytic lineage",
       "MCP_Myeloid_dendritic_cells": "Myeloid DC", "MCP_T_cells": "T cells",
       "MCP_CD8_T_cells": "CD8 T cells", "MCP_Cytotoxic_lymphocytes": "Cytotoxic lymphocytes",
       "MCP_B_lineage": "B lineage", "MCP_NK_cells": "NK cells",
       "MCP_Neutrophils": "Neutrophils", "ESTIMATE_ImmuneScore": "ESTIMATE immune",
       "ESTIMATE_StromalScore": "ESTIMATE stromal",
       "ESTIMATE_ESTIMATEScore": "ESTIMATE combined"}
HILITE = ["MCP_Fibroblasts", "MCP_Monocytic_lineage", "MCP_T_cells", "MCP_CD8_T_cells"]
MM = 1 / 25.4

# ----------------------------------------------------------------- data ----
po = pd.read_csv(os.path.join(BULK, "module_immune_correlation_pooled.csv"))
loo = pd.read_csv(os.path.join(BULK, "module_immune_correlation_leave_one_out.csv"))
imm = pd.read_csv(os.path.join(BULK, "tcga_vs_geo_module_immune_sidebyside.csv"))

mod_order = [m for m in MOD_ORDER if m in set(po.module)]
pop_order = (po[po.module == "yap_targets"].sort_values("pooled_rho", ascending=False)
             .immune_estimate.tolist())
rho = po.pivot(index="module", columns="immune_estimate",
               values="pooled_rho").loc[mod_order, pop_order]
ci_lo = po.pivot(index="module", columns="immune_estimate",
                 values="rho_ci_low").loc[mod_order, pop_order]
ci_hi = po.pivot(index="module", columns="immune_estimate",
                 values="rho_ci_high").loc[mod_order, pop_order]
star = (ci_lo.values > 0) | (ci_hi.values < 0)          # 95% CI excludes 0
n_star = int(star.sum())
kcol = po.groupby("immune_estimate").k.first()
assert po.groupby("immune_estimate").k.nunique().max() == 1, "k varies within a column"

# ordering quoted in the note under (a) — ranked from the table, never typed
RANKPOP = ["MCP_Fibroblasts", "MCP_Monocytic_lineage", "MCP_T_cells", "MCP_CD8_T_cells"]
RANKLAB = {"MCP_Fibroblasts": "fibroblasts", "MCP_Monocytic_lineage": "monocytic lineage",
           "MCP_T_cells": "T cells", "MCP_CD8_T_cells": "CD8 T cells"}


def _rank_text(mod):
    """Descending ranking of the four highlighted populations, names and values
    in the same (descending) order so the two never disagree."""
    d = po[po.module == mod].set_index("immune_estimate").pooled_rho.loc[RANKPOP]
    d = d.sort_values(ascending=False)
    return (" > ".join(RANKLAB[p] for p in d.index),
            " / ".join(f"{v:.2f}" for v in d.values))


yap_names, yap_nums = _rank_text("yap_targets")
gal_names, gal_nums = _rank_text("galectins")
n_pat_lo, n_pat_hi = int(po.n_patients_total.min()), int(po.n_patients_total.max())
k_lo, k_hi = int(po.k.min()), int(po.k.max())

# --------------------------------------------------------------- figure ----
FIG_W, FIG_H = 180.0, 176.0
fig = plt.figure(figsize=(FIG_W * MM, FIG_H * MM))
axa = fig.add_axes([0.175, 0.790, 0.695, 0.155])
cax = fig.add_axes([0.890, 0.790, 0.013, 0.155])
axb = fig.add_axes([0.095, 0.330, 0.210, 0.215])
axc = fig.add_axes([0.300, 0.105, 0.600, 0.140])

# ---- (a) pooled partial-correlation heatmap, starred where the CI excludes 0
im = axa.imshow(rho.values, cmap="RdBu_r", vmin=-0.7, vmax=0.7, aspect="auto")
axa.set_xticks(range(len(pop_order)))
axa.set_xticklabels([POP[p] for p in pop_order],
                    rotation=45, ha="right", rotation_mode="anchor")
for lab, p in zip(axa.get_xticklabels(), pop_order):
    if p in HILITE:
        lab.set_fontweight("bold")
axa.set_yticks(range(len(mod_order)))
axa.set_yticklabels([MOD_LABEL[m] for m in mod_order])
axa.tick_params(length=0)
for sp in axa.spines.values():
    sp.set_visible(False)
for i in range(rho.shape[0]):
    for j in range(rho.shape[1]):
        v = rho.values[i, j]
        axa.text(j, i, f"{v:.2f}" + ("*" if star[i, j] else ""),
                 ha="center", va="center", fontsize=6,
                 color="white" if abs(v) > 0.45 else "black")
for j, p in enumerate(pop_order):
    axa.text(j, 1.035, str(kcol[p]), transform=axa.get_xaxis_transform(),
             ha="center", va="bottom", fontsize=6, color=GREY)
axa.text(-0.012, 1.035, "$k$ =", transform=axa.transAxes, ha="right", va="bottom",
         fontsize=6, color=GREY)
axa.set_title("Stage-adjusted within-cohort partial Spearman, Fisher-z pooled over k matrices",
              pad=14)
cb = fig.colorbar(im, cax=cax, ticks=[-0.7, -0.35, 0, 0.35, 0.7])
cb.set_label("pooled partial $\\rho$\n(unitless, centered at 0)", fontsize=6)
cb.ax.tick_params(labelsize=6)
cb.outline.set_visible(False)
fig.text(0.085, 0.650,
         f"* 95% CI excludes 0 ({n_star} of {rho.size} cells).   "
         f"k = {k_lo}–{k_hi} matrices per cell, {n_pat_lo:,} to {n_pat_hi:,} patient-level "
         f"records.\nBold populations: YAP targets rank {yap_names} ({yap_nums});\n"
         f"galectins rank {gal_names.split(' > ')[0]} first ({gal_nums}).   "
         "Bulk co-variation only — it does not show which cells express the machinery.",
         fontsize=6, color=GREY, va="top", ha="left", linespacing=1.5)

# ---- (b) GEO vs TCGA, module x cell-population estimates  (from Figure 5b) --
n_above = int((imm.TCGA_rho_partial > imm.GEO_pooled_rho).sum())
n_cells = int(len(imm))
n_sign = int(imm.sign_agrees.sum())
for mod, d in imm.groupby("module"):
    axb.plot(d.GEO_pooled_rho, d.TCGA_rho_partial, "o", ms=3.4, mfc=MODCOL[mod],
             mec="white", mew=0.4, ls="none", label=MOD_LABEL[mod], zorder=3)
lim = (-0.03, 0.90)
axb.plot(lim, lim, color=GREY, lw=0.8, ls="--", zorder=1)
axb.axhline(0, color=GREY, lw=0.6, zorder=1)
axb.axvline(0, color=GREY, lw=0.6, zorder=1)
axb.set_xlim(*lim)
axb.set_ylim(*lim)
axb.set_xticks([0, 0.2, 0.4, 0.6, 0.8])
axb.set_yticks([0, 0.2, 0.4, 0.6, 0.8])
axb.set_xlabel(f"GEO pooled partial $\\rho$  (k = {k_lo}–{k_hi})")
axb.set_ylabel(f"TCGA-BLCA partial $\\rho$  (n = {int(imm.TCGA_n.iloc[0])})")
axb.set_title(f"Signs agree in all {n_sign}\nmodule × cell-population estimates")
top = imm.loc[imm.GEO_pooled_rho.idxmax()]
axb.annotate(f"{MOD_LABEL[top.module]} × {POP[top.immune_estimate].lower()}",
             xy=(top.GEO_pooled_rho, top.TCGA_rho_partial), xytext=(0.62, 0.855),
             fontsize=6, color=MODCOL[top.module], ha="right", va="center",
             arrowprops=dict(arrowstyle="-", lw=0.6, color=MODCOL[top.module]))
axb.legend(loc="lower right", bbox_to_anchor=(1.02, -0.03), handletextpad=0.1,
           labelspacing=0.18, borderpad=0.0, fontsize=6)
fig.text(0.400, 0.545,
         f"{n_above} of {n_cells} cells lie above the identity line — TCGA's single\n"
         f"uniformly processed cohort gives stronger correlations than a\n"
         f"Fisher-z pool over {k_lo}–{k_hi} platforms.\n\n"
         f"The {n_cells} combinations are not all immune: they also include\n"
         "fibroblasts, endothelial cells and the ESTIMATE stromal and\n"
         "combined scores.",
         fontsize=6, color=GREY, va="top", ha="left", linespacing=1.5)

# ---- (c) leave-one-cohort-out stability ----------------------------------
top8 = po.reindex(po.pooled_rho.abs().sort_values(ascending=False).index).head(8)
rows = list(zip(top8.module, top8.immune_estimate, top8.pooled_rho))[::-1]
for i, (mod, pop, r0) in enumerate(rows):
    v = loo[(loo.module == mod) & (loo.immune_estimate == pop)].pooled_rho_loo.values
    axc.plot([v.min(), v.max()], [i, i], color=GREY, lw=0.7, zorder=1)
    axc.plot(v, np.full(v.size, i), "o", ms=2.6, mfc="white", mec=MODCOL[mod],
             mew=0.7, ls="none", zorder=2)
    axc.plot([r0], [i], marker="D", ms=4.2, mfc=MODCOL[mod], mec=MODCOL[mod],
             ls="none", zorder=3)
    axc.text(1.005, i, f"{v.min():.2f}–{v.max():.2f}", transform=axc.get_yaxis_transform(),
             fontsize=6, va="center", ha="left", color=GREY)
axc.set_yticks(range(len(rows)))
axc.set_yticklabels([f"{MOD_LABEL[m]} × {POP[p]}  (k = {kcol[p]})" for m, p, _ in rows])
axc.set_ylim(-0.6, len(rows) - 0.4)
axc.set_xlim(0.38, 0.70)
axc.set_xlabel("pooled partial $\\rho$ with one cohort left out")
axc.set_title("No single cohort carries the result: leave-one-cohort-out range")
axc.legend(handles=[
    Line2D([], [], marker="D", ms=4.2, ls="none", color=GREY, label="pooled estimate (all cohorts)"),
    Line2D([], [], marker="o", ms=2.6, ls="none", mfc="white", mec=GREY, mew=0.7,
           label="one cohort removed")],
    loc="upper left", bbox_to_anchor=(0.0, -0.52), ncol=2, handletextpad=0.3,
    columnspacing=1.6, borderpad=0.0, fontsize=6)
axc.text(1.005, 1.04, "LOO range", transform=axc.transAxes,
         fontsize=6, va="bottom", ha="left", color=GREY, style="italic")

panel_letter(axa, "a", dx=-0.215, dy=1.22)
panel_letter(axb, "b", dx=-0.330, dy=1.08)
panel_letter(axc, "c", dx=-0.410, dy=1.14)

fig.savefig(OUT, dpi=300, facecolor="white")
print("wrote", OUT, "size_mm", FIG_W, FIG_H, "| starred cells:", n_star,
      "| above identity:", n_above, "of", n_cells, "| signs agree:", n_sign)

fig.canvas.draw()
r = fig.canvas.get_renderer()
texts = [(t, t.get_window_extent(r)) for t in fig.findobj(mpl.text.Text)
         if t.get_text().strip() and t.get_visible()]
# rotated labels are excluded: their axis-aligned bbox overlaps while the ink does not
ov = [(a.get_text()[:26], b.get_text()[:26]) for i, (a, ba) in enumerate(texts)
      for b, bb in texts[i + 1:]
      if ba.overlaps(bb) and a.get_rotation() == 0 and b.get_rotation() == 0]
out_of_canvas = [t.get_text()[:30] for t, b in texts
                 if b.x0 < -1 or b.y0 < -1 or b.x1 > fig.bbox.x1 + 1 or b.y1 > fig.bbox.y1 + 1]
print("text-text overlaps (unrotated):", ov)
print("outside canvas:", out_of_canvas)
```
