## Supplementary material for "Mechanosensing machinery in human bladder tumors is a myeloid program": Analysis code: fig7_compartment_carriers.py

```
"""Project H, Figure 6 — "Which cells carry the mechanosensing machinery".

Reads ONLY Phase-2 single-cell result CSVs (H/数据/results_sc/). No statistic is
recomputed here: every number drawn is a column of those tables.

  a  compartment_x_gene_pooled.csv       mode=high_confidence
                                        size  = mean_frac_expressing
                                        color= mean_scaled_across_datasets
  b  compartment_consistency_by_gene.csv mode=high_confidence
                                        n_datasets_agreeing / n_datasets_evaluated,
                                        modal_top_compartment
  c  compartment_x_module_pooled.csv     mode=high_confidence
                                        mean_module_score (+/- sem_across_datasets)
  d  compartment_consistency_by_gene.csv modal_top_compartment, high_confidence vs all_cells
"""
import pandas as pd, numpy as np
import matplotlib as mpl
import matplotlib.pyplot as plt
from matplotlib.lines import Line2D
from matplotlib.patches import Rectangle

import os, sys
sys.path.insert(0, os.path.dirname(os.path.abspath(__file__)))
from figure_style_helpers import (apply_figure_style, panel_letter, panel_crops,  # figure-style skill
                                  MOD_ORDER, MOD_LABEL)

H    = os.path.join(os.path.dirname(os.path.abspath(__file__)), "..")
SC   = f"{H}/数据/results_sc"
OUT  = f"{H}/图/Figure7.png"

MODCOL = {"channels":"#4C72B0","yap_targets":"#C44E52","adhesome":"#55A868",
          "nuclear":"#8172B2","galectins":"#CCB974"}
GREY   = "#8C8C8C"
# compartment display names / abbreviations (same entities throughout the figure)
CNAME = {"fibroblast_CAF":"fibroblast / CAF","endothelial":"endothelial","myeloid":"myeloid",
         "urothelial_tumour":"urothelial / tumor","mast":"mast","T_NK":"T / NK","B_plasma":"B / plasma"}
CABBR = {"fibroblast_CAF":"CAF","endothelial":"Endo","myeloid":"Mye",
         "urothelial_tumour":"Uro","mast":"Mast","T_NK":"T/NK","B_plasma":"B/Pl"}
CORDER = ["fibroblast_CAF","endothelial","myeloid","urothelial_tumour","mast","T_NK","B_plasma"]

panel  = pd.read_csv(f"{H}/数据/gene_panel_v1.csv")
MODS   = list(MOD_ORDER)
genes  = [g for m in MODS for g in panel.loc[panel.module == m, "symbol"]]
gmod   = dict(zip(panel.symbol, panel.module))

cg  = pd.read_csv(f"{SC}/compartment_x_gene_pooled.csv").query("mode == 'high_confidence'")
cc  = pd.read_csv(f"{SC}/compartment_consistency_by_gene.csv")
cm  = pd.read_csv(f"{SC}/compartment_x_module_pooled.csv").query("mode == 'high_confidence'")
hc  = cc.query("mode == 'high_confidence'").set_index("gene")
ac  = cc.query("mode == 'all_cells'").set_index("gene")

apply_figure_style(sizes=(8, 7, 6))
mpl.rcParams["savefig.dpi"] = 300
mpl.rcParams["savefig.bbox"] = "standard"   # fixed 180 mm canvas, no tight crop

MM = 1 / 25.4
fig = plt.figure(figsize=(180 * MM, 165 * MM))          # 180 mm wide, fixed canvas
gs_top = fig.add_gridspec(1, 1, left=0.150, right=0.885, top=0.945, bottom=0.645)
gs_bot = fig.add_gridspec(1, 3, left=0.105, right=0.935, top=0.455, bottom=0.165,
                          width_ratios=[0.86, 1.30, 0.84], wspace=0.72)
ax_a = fig.add_subplot(gs_top[0, 0])
ax_b = fig.add_subplot(gs_bot[0, 0])
ax_c = fig.add_subplot(gs_bot[0, 1])
ax_d = fig.add_subplot(gs_bot[0, 2])

# ---------------------------------------------------------------- panel a
piv_col = cg.pivot(index="compartment", columns="gene", values="mean_scaled_across_datasets")
piv_frc = cg.pivot(index="compartment", columns="gene", values="mean_frac_expressing")
piv_k   = cg.pivot(index="compartment", columns="gene", values="n_datasets")
vmax = float(np.nanmax(np.abs(piv_col.values)))
ncell = int(cg.query("gene == 'LGALS1'")["total_cells"].sum())

xs, ys, cs, ss = [], [], [], []
for j, g in enumerate(genes):
    for i, comp in enumerate(CORDER):
        v = piv_col.loc[comp, g]
        if np.isnan(v):
            continue
        xs.append(j); ys.append(i); cs.append(v)
        ss.append(4 + 150 * piv_frc.loc[comp, g])
sc = ax_a.scatter(xs, ys, c=cs, s=ss, cmap="RdBu_r", vmin=-vmax, vmax=vmax,
                  linewidths=0.25, edgecolors="#333333", zorder=3)
ax_a.set_yticks(range(len(CORDER)), [CNAME[c] for c in CORDER])
ax_a.set_xticks(range(len(genes)), genes, rotation=90, style="italic")
for t, g in zip(ax_a.get_xticklabels(), genes):
    t.set_color(MODCOL[gmod[g]])
ax_a.set_xlim(-0.8, len(genes) - 0.2)
ax_a.set_ylim(len(CORDER) - 0.5, -0.9)
ax_a.tick_params(axis="both", length=2)
for s in ax_a.spines.values():
    s.set_visible(False)
ax_a.set_axisbelow(True)
for i in range(len(CORDER)):
    ax_a.axhline(i, color="#E8E8E8", lw=0.4, zorder=0)
# module strip above the gene axis
start = 0
for m in MODS:
    n = sum(1 for g in genes if gmod[g] == m)
    ax_a.add_patch(Rectangle((start - 0.4, -0.85), n - 0.2, 0.22, color=MODCOL[m],
                             clip_on=False, zorder=4))
    ax_a.text(start + (n - 1) / 2, -0.95, MOD_LABEL[m], ha="center", va="bottom",
              fontsize=6, color=MODCOL[m])
    start += n
ax_a.set_title("Every panel gene is detected in every compartment (pooled); the biology is in the gradient",
               loc="left", pad=16)

cax = ax_a.inset_axes([1.008, 0.40, 0.013, 0.58])
cb = fig.colorbar(sc, cax=cax)
cb.set_label("mean scaled expression\n(within-dataset z-score)", fontsize=6, labelpad=2)
cb.ax.tick_params(labelsize=6, length=2)
cb.outline.set_linewidth(0.4)
leg = [Line2D([], [], marker="o", ls="", markerfacecolor="#DDDDDD", markeredgecolor="#333333",
              markeredgewidth=0.25, markersize=np.sqrt(4 + 150 * f),
              label=f"{int(f*100)}%") for f in (0.05, 0.30, 0.70)]
ax_a.legend(handles=leg, loc="upper left", bbox_to_anchor=(1.002, 0.34), frameon=False,
            fontsize=6, labelspacing=0.8, handletextpad=0.4, borderpad=0.1,
            title="cells expressing", title_fontsize=6, alignment="left")

# ---------------------------------------------------------------- panel b
K = int(cc["n_datasets_evaluated"].iloc[0])
gorder_b = genes[::-1]
top5 = [g for g in genes if hc.loc[g, "n_datasets_agreeing"] == 10]
for i, g in enumerate(gorder_b):
    n = hc.loc[g, "n_datasets_agreeing"]
    ax_b.barh(i, n, color=MODCOL[gmod[g]], height=0.68,
              alpha=1.0 if n >= 9 else 0.45, lw=0, zorder=3)
    ax_b.text(n + 0.25, i, f"{CABBR[hc.loc[g,'modal_top_compartment']]} {n}/{K}",
              va="center", ha="left", fontsize=6,
              color="#222222" if n >= 9 else GREY, zorder=3)
ax_b.axvline(K / 7, color=GREY, lw=0.6, ls=(0, (3, 2)), zorder=2)
ax_b.text(K / 7 + 0.15, -1.45, "chance (1 of 7)", fontsize=6, color=GREY,
          va="center", ha="left")
ax_b.set_yticks(range(len(gorder_b)), gorder_b, style="italic", fontsize=6)
for t, g in zip(ax_b.get_yticklabels(), gorder_b):
    t.set_color(MODCOL[gmod[g]])
    if g in top5:
        t.set_fontweight("bold")
ax_b.set_xlim(0, K + 3.2)
ax_b.set_ylim(-2.0, len(genes) - 0.2)
ax_b.set_xticks([0, 2, 4, 6, 8, 10])
ax_b.set_xlabel(f"datasets agreeing (of k = {K})")
ax_b.tick_params(axis="y", length=0)
ax_b.set_title("Five genes keep one top\ncompartment in 10/11 datasets", loc="left", pad=5)

# ---------------------------------------------------------------- panel c
pc_ = cm[cm.module.isin(MODS)]
M   = pc_.pivot(index="module", columns="compartment", values="mean_module_score").loc[MODS, CORDER]
S   = pc_.pivot(index="module", columns="compartment", values="sem_across_datasets").loc[MODS, CORDER]
vm  = float(np.nanmax(np.abs(M.values)))
im  = ax_c.imshow(M.values, cmap="RdBu_r", vmin=-vm, vmax=vm, aspect="auto")
for i in range(M.shape[0]):
    for j in range(M.shape[1]):
        v = M.values[i, j]
        ax_c.text(j, i - 0.13, f"{v:+.2f}", ha="center", va="center", fontsize=6,
                  color="white" if abs(v) > 0.62 * vm else "#222222")
        ax_c.text(j, i + 0.26, f"±{S.values[i, j]:.2f}", ha="center", va="center", fontsize=6,
                  color="white" if abs(v) > 0.62 * vm else "#555555")
ax_c.set_xticks(range(len(CORDER)), [CABBR[c] for c in CORDER], fontsize=6)
ax_c.set_yticks(range(len(MODS)), [MOD_LABEL[m] for m in MODS], fontsize=6)
for t, m in zip(ax_c.get_yticklabels(), MODS):
    t.set_color(MODCOL[m])
ax_c.tick_params(length=0)
for s in ax_c.spines.values():
    s.set_visible(False)
kmin, kmax = int(pc_.n_datasets.min()), int(pc_.n_datasets.max())
ax_c.set_xlabel(f"compartment (k = {kmin}–{kmax} datasets per cell; ± SEM)")
cax2 = ax_c.inset_axes([1.015, 0.08, 0.028, 0.84])
cb2  = fig.colorbar(im, cax=cax2, orientation="vertical")
cb2.set_label("module score (z)", fontsize=6, labelpad=1)
cb2.ax.tick_params(labelsize=6, length=2)
cb2.outline.set_linewidth(0.4)
ax_c.set_title("YAP targets peak in CAF,\ngalectins in myeloid", loc="left", pad=5)

# ---------------------------------------------------------------- panel d
same = 0
for i, g in enumerate(gorder_b):
    a_, b_ = hc.loc[g, "modal_top_compartment"], ac.loc[g, "modal_top_compartment"]
    unchanged = (a_ == b_)
    same += unchanged
    col = GREY if unchanged else "#222222"
    ax_d.plot([0.30, 0.70], [i, i], color=col, lw=1.0 if not unchanged else 0.6,
              ls="-" if unchanged else (0, (2, 1.5)), zorder=2,
              alpha=0.55 if unchanged else 1.0)
    ax_d.text(0.28, i, CABBR[a_], ha="right", va="center", fontsize=6, color=col)
    ax_d.text(0.72, i, CABBR[b_], ha="left", va="center", fontsize=6, color=col)
    if g in top5:
        ax_d.plot([0.5], [i], marker="o", ms=3.2, color=MODCOL[gmod[g]], zorder=4,
                  markeredgewidth=0)
ax_d.set_yticks(range(len(gorder_b)), gorder_b, style="italic", fontsize=6)
for t, g in zip(ax_d.get_yticklabels(), gorder_b):
    t.set_color(MODCOL[gmod[g]])
    if g in top5:
        t.set_fontweight("bold")
ax_d.set_xlim(0.02, 0.98)
ax_d.set_ylim(-2.0, len(genes) - 0.2)
ax_d.set_xticks([0.30, 0.70], ["high-\nconfidence", "all\ncells"], fontsize=6)
ax_d.tick_params(length=0)
for s in ax_d.spines.values():
    s.set_visible(False)
ax_d.text(0.50, -1.45, "● the five 10/11 calls agree in both modes",
          ha="center", va="center", fontsize=6, color="#222222")
ax_d.set_title(f"{same} of {len(genes)} modal calls are\nkept without the filter", loc="left", pad=5)

_pd = ax_d.get_position()
ax_d.set_position([_pd.x0 + 0.022, _pd.y0, _pd.width - 0.022, _pd.height])
for ax, L, dx in ((ax_a, "a", -0.055), (ax_b, "b", -0.26), (ax_c, "c", -0.17), (ax_d, "d", -0.24)):
    panel_letter(ax, L, dx=dx, dy=1.04)

fig.text(0.012, 0.010,
         f"Pooled over {kmin}–{kmax} single-cell datasets per compartment ({K} evaluable datasets in "
         f"panels b and d), high-confidence compartment\ncalls only (sorted libraries and "
         f"low-confidence annotations excluded); n = {ncell:,} cells in panel a. "
         f"Compartments in b–d: CAF fibroblast/CAF,\n"
         f"Endo endothelial, Mye myeloid, Uro urothelial/tumor, T/NK T and NK cells, "
         f"B/Pl B and plasma cells.",
         fontsize=6, color="#444444", linespacing=1.5)

fig.savefig(OUT)
print("wrote", OUT, "| unchanged:", same, "| top5:", top5, "| n cells:", ncell)
```
