## Supplementary material for "Mechanosensing machinery in human bladder tumors is a myeloid program": Analysis code: fig8_myeloid_program.py

```
"""Project H, Figure 7 — "Inside the immune compartment the machinery is a myeloid program".

Reads ONLY Phase-2 single-cell result CSVs (H/数据/results_sc/). Nothing is recomputed.

  a  myeloid_vs_TNK_library_paired.csv    mean_delta_myeloid_minus_TNK, ci_low, ci_high,
                                          n_libraries, n_libraries_positive, q_ttest
  b  immune_subset_x_gene_pooled.csv      mean_scaled_across_datasets (+ n_datasets per subset)
  c  immune_subset_principal_carriers.csv scope=all_immune: pooled_rank1,
                                          pooled_rank1_score, n_agree / n_datasets,
                                          pooled_rank1_frac_expressing
  d  immune_subset_x_gene_pooled.csv      PIEZO1 vs LGALS9 across the 12 subsets
     + myeloid_vs_TNK_library_paired.csv  PIEZO1 delta / CI / q
     + immune_subset_principal_carriers.csv (PIEZO1 n_agree)
     + compartment_consistency_by_gene.csv (PIEZO1 endothelial 9/11, high_confidence)
"""
import pandas as pd, numpy as np, sys
import matplotlib as mpl
import matplotlib.pyplot as plt
from matplotlib.lines import Line2D

import os
H   = os.path.join(os.path.dirname(os.path.abspath(__file__)), "..")
SC  = f"{H}/数据/results_sc"
OUT = f"{H}/图/Figure8.png"
sys.path.insert(0, os.path.dirname(os.path.abspath(__file__)))
from figure_style_helpers import (apply_figure_style, panel_letter, panel_crops,  # figure-style skill
                                  MOD_ORDER, MOD_LABEL, fmt_p)

MODCOL = {"channels":"#4C72B0","yap_targets":"#C44E52","adhesome":"#55A868",
          "nuclear":"#8172B2","galectins":"#CCB974"}
GREY   = "#8C8C8C"
SUBSETS = ["TAM_like","monocyte","cDC","pDC","neutrophil","myeloid_proliferating",
           "CD8_effector","CD8_exhausted","CD4_helper","Treg","NK","T_proliferating"]
SLAB = {"TAM_like":"TAM-like","monocyte":"monocyte","cDC":"cDC","pDC":"pDC",
        "neutrophil":"neutrophil","myeloid_proliferating":"myeloid prolif.",
        "CD8_effector":"CD8 effector","CD8_exhausted":"CD8 exhausted","CD4_helper":"CD4 helper",
        "Treg":"Treg","NK":"NK","T_proliferating":"T prolif."}

panel = pd.read_csv(f"{H}/数据/gene_panel_v1.csv")
MODS  = list(MOD_ORDER)
genes = [g for m in MODS for g in panel.loc[panel.module == m, "symbol"]]
gmod  = dict(zip(panel.symbol, panel.module))

mv  = pd.read_csv(f"{SC}/myeloid_vs_TNK_library_paired.csv")
iso = pd.read_csv(f"{SC}/immune_subset_x_gene_pooled.csv")
pc  = pd.read_csv(f"{SC}/immune_subset_principal_carriers.csv").query("scope == 'all_immune'")
cc  = pd.read_csv(f"{SC}/compartment_consistency_by_gene.csv").query("mode == 'high_confidence'")

apply_figure_style(sizes=(8, 7, 6))
mpl.rcParams["savefig.dpi"] = 300
mpl.rcParams["savefig.bbox"] = "standard"   # fixed 180 mm canvas, no tight crop
MM = 1 / 25.4
fig = plt.figure(figsize=(180 * MM, 168 * MM))
gs  = fig.add_gridspec(2, 2, width_ratios=[0.455, 0.545], height_ratios=[1.00, 0.80],
                       wspace=0.58, hspace=0.42,
                       left=0.150, right=0.935, top=0.930, bottom=0.150)
ax_a  = fig.add_subplot(gs[:, 0])
ax_b  = fig.add_subplot(gs[0, 1])
gs_cd = gs[1, 1].subgridspec(1, 2, width_ratios=[1.00, 0.95], wspace=1.18)
ax_c  = fig.add_subplot(gs_cd[0, 0])
ax_d  = fig.add_subplot(gs_cd[0, 1])

# ---------------------------------------------------------------- panel a
g_rows = mv[~mv.feature.str.startswith("MOD_")].sort_values("mean_delta_myeloid_minus_TNK")
m_rows = mv[mv.feature.str.startswith("MOD_")].sort_values("mean_delta_myeloid_minus_TNK")
GAP = 1.4
ypos, rows, kinds = [], [], []
y = 0.0
for _, r in m_rows.iterrows():
    ypos.append(y); rows.append(r); kinds.append("mod"); y += 1
y += GAP
for _, r in g_rows.iterrows():
    ypos.append(y); rows.append(r); kinds.append("gene"); y += 1

ax_a.axvline(0, color="#BBBBBB", lw=0.7, zorder=1)
ax_a.axhline(len(m_rows) - 1 + GAP / 2, color="#DDDDDD", lw=0.6, zorder=1)
labels = []
for yy, r, kind in zip(ypos, rows, kinds):
    sig = r.q_ttest < 0.05
    col = GREY if not sig else MODCOL.get(r.module, "#333333")
    if r.feature == "MOD_panel_all":
        col = "#333333" if sig else GREY
    ax_a.plot([r.ci_low, r.ci_high], [yy, yy], color=col, lw=1.1, solid_capstyle="round", zorder=2)
    ax_a.plot([r.mean_delta_myeloid_minus_TNK], [yy],
              marker="s" if kind == "mod" else "o", ms=3.6 if kind == "mod" else 3.2,
              markerfacecolor=col if sig else "white", markeredgecolor=col,
              markeredgewidth=0.8, zorder=3)
    ax_a.text(1.42, yy, f"{int(r.n_libraries_positive)}/{int(r.n_libraries)}",
              fontsize=6, va="center", ha="right", color="#333333" if sig else GREY)
    nm = r.feature.replace("MOD_", "")
    pretty = ("Whole panel" if nm == "panel_all" else MOD_LABEL.get(nm, nm)) if kind == "mod" else nm
    labels.append((yy, pretty, kind, col, sig))

ax_a.set_yticks([yy for yy, *_ in labels], [t for _, t, *_ in labels], fontsize=6)
for t, (_, _, kind, col, sig) in zip(ax_a.get_yticklabels(), labels):
    t.set_color(col)
    if kind == "gene":
        t.set_style("italic")
    else:
        t.set_fontweight("bold")
ax_a.set_ylim(max(ypos) + 1.0, -1.3)
ax_a.set_xlim(-0.65, 1.44)
ax_a.set_xticks([-0.5, 0, 0.5, 1.0])
ax_a.tick_params(axis="y", length=0)
ax_a.spines["left"].set_visible(False)
ax_a.set_xlabel("myeloid − T/NK, paired within library\n(mean scaled expression, z)")
ax_a.text(1.42, -0.80, "libraries positive", fontsize=6, va="center", ha="right", color="#333333")
pz = mv.query("feature == 'PIEZO1'").iloc[0]
y_pz = [yy for yy, r, k in zip(ypos, rows, kinds) if r.feature == "PIEZO1"][0]
ax_a.text(pz.ci_high + 0.06, y_pz, f"flat  ($q$ = {fmt_p(pz.q_ttest)})", fontsize=6, color=GREY,
          ha="left", va="center")
ax_a.legend(handles=[Line2D([], [], marker="o", ls="", markerfacecolor="#333333",
                            markeredgecolor="#333333", ms=3.2, label="FDR q < 0.05"),
                     Line2D([], [], marker="o", ls="", markerfacecolor="white",
                            markeredgecolor=GREY, ms=3.2, label="not significant")],
            loc="lower left", bbox_to_anchor=(-0.01, -0.005), frameon=False, fontsize=6,
            handletextpad=0.3, labelspacing=0.3)
n_up   = int(((mv.q_ttest < 0.05) & (mv.mean_delta_myeloid_minus_TNK > 0)).sum())
n_down = int(((mv.q_ttest < 0.05) & (mv.mean_delta_myeloid_minus_TNK < 0)).sum())
ax_a.set_title(f"{n_up} of {len(mv)} features are higher in myeloid,\n"
               f"{n_down} in T/NK ({int(mv.n_libraries.max())} libraries, 12 datasets; 95% CI)",
               loc="left", pad=6)

# ---------------------------------------------------------------- panel b
B = iso.pivot(index="immune_subset", columns="gene", values="mean_scaled_across_datasets").loc[SUBSETS, genes]
kds = iso.groupby("immune_subset").n_datasets.max()
vb = float(np.nanmax(np.abs(B.values)))
imb = ax_b.imshow(B.values, cmap="RdBu_r", vmin=-vb, vmax=vb, aspect="auto")
ax_b.set_xticks(range(len(genes)), genes, rotation=90, style="italic", fontsize=6)
for t, g in zip(ax_b.get_xticklabels(), genes):
    t.set_color(MODCOL[gmod[g]])
ax_b.set_yticks(range(len(SUBSETS)), [f"{SLAB[s]} (k={int(kds[s])})" for s in SUBSETS], fontsize=6)
ax_b.tick_params(length=0)
for s in ax_b.spines.values():
    s.set_visible(False)
ax_b.axhline(5.5, color="white", lw=1.6)
ax_b.annotate("", xy=(-0.385, 0.545), xytext=(-0.385, 0.995), xycoords="axes fraction",
              arrowprops=dict(arrowstyle="-", color="#555555", lw=1.0))
ax_b.annotate("", xy=(-0.385, 0.005), xytext=(-0.385, 0.455), xycoords="axes fraction",
              arrowprops=dict(arrowstyle="-", color="#555555", lw=1.0))
ax_b.text(-0.395, 0.77, "myeloid", rotation=90, ha="right", va="center", fontsize=6,
          color="#555555", transform=ax_b.transAxes)
ax_b.text(-0.395, 0.23, "T / NK", rotation=90, ha="right", va="center", fontsize=6,
          color="#555555", transform=ax_b.transAxes)
cb3 = fig.colorbar(imb, cax=ax_b.inset_axes([1.005, 0.10, 0.018, 0.80]))
cb3.set_label("mean scaled expression (z)", fontsize=6, labelpad=1)
cb3.ax.tick_params(labelsize=6, length=2)
cb3.outline.set_linewidth(0.4)
ax_b.set_title("Galectins load most strongly onto\nthe myeloid subsets (tumor tissue)",
               loc="left", pad=6)

# ---------------------------------------------------------------- panel c
CG = ["LGALS9", "LGALS3", "LMNA", "TRPV4", "PIEZO1"]
ax_c.axvline(0, color="#BBBBBB", lw=0.7, zorder=1)
for i, g in enumerate(CG[::-1]):
    r = pc.query("gene == @g").iloc[0]
    stable = r.n_agree >= 6
    sparse = r.pooled_rank1_frac_expressing < 0.10
    col = MODCOL[gmod[g]] if stable else GREY
    ax_c.plot([0, r.pooled_rank1_score], [i, i], color=col, lw=1.0, zorder=2, alpha=0.9)
    ax_c.scatter([r.pooled_rank1_score], [i], s=8 + 150 * r.pooled_rank1_frac_expressing,
                 facecolor=col, edgecolor="#333333", linewidths=0.3, zorder=3)
    ax_c.text(0.02, i - 0.30, f"{SLAB[r.pooled_rank1]}  {int(r.n_agree)}/{int(r.n_datasets)}",
              fontsize=6, va="center", ha="left", color="#111111" if stable else GREY)
    ax_c.text(0.02, i + 0.30,
              ("only " if sparse else "") + f"{r.pooled_rank1_frac_expressing*100:.1f}% detected",
              fontsize=6, va="center", ha="left", color="#111111",
              fontweight="bold" if sparse else "normal")
ax_c.set_yticks(range(len(CG)), CG[::-1], style="italic", fontsize=6)
for t, g in zip(ax_c.get_yticklabels(), CG[::-1]):
    t.set_color(MODCOL[gmod[g]])
ax_c.set_ylim(-0.9, len(CG) - 0.15)
ax_c.set_xlim(-0.03, 1.35)
ax_c.set_xticks([0, 0.5, 1.0])
ax_c.tick_params(axis="y", length=0)
ax_c.spines["left"].set_visible(False)
ax_c.set_xlabel("top subset's mean\nscaled expression (z)")
ax_c.set_title("TRPV4's top carrier is a\nsparse signal", loc="left", pad=5)

# ---------------------------------------------------------------- panel d
P = iso.query("gene == 'PIEZO1'").set_index("immune_subset").loc[SUBSETS]
L = iso.query("gene == 'LGALS9'").set_index("immune_subset").loc[SUBSETS]
ax_d.axvline(0, color="#BBBBBB", lw=0.7, zorder=1)
yy = np.arange(len(SUBSETS))
ax_d.scatter(L.mean_scaled_across_datasets, yy, s=12, facecolor=MODCOL["galectins"],
             edgecolor="#8a7a3f", linewidths=0.3, zorder=3, label="LGALS9")
ax_d.scatter(P.mean_scaled_across_datasets, yy, s=12, facecolor="white",
             edgecolor=GREY, linewidths=0.8, zorder=3, label="PIEZO1")
ax_d.set_yticks(yy, [SLAB[s] for s in SUBSETS], fontsize=6)
ax_d.set_ylim(len(SUBSETS) - 0.4, -7.6)   # headroom: the note sits clear of the rows
ax_d.set_xlim(-0.45, 1.45)
ax_d.set_xticks([0, 0.5, 1.0])
ax_d.tick_params(axis="y", length=0)
ax_d.spines["left"].set_visible(False)
ax_d.axhline(5.5, color="#E8E8E8", lw=0.6, zorder=0)
ax_d.set_xlabel("mean scaled expression (z)")
pz_pc = pc.query("gene == 'PIEZO1'").iloc[0]
pz_cc = cc.query("gene == 'PIEZO1'").iloc[0]
# note above the data, legend below the axis — neither sits on a data row
ax_d.text(-0.43, -7.45,
          f"PIEZO1, myeloid − T/NK\n"
          f"{pz.mean_delta_myeloid_minus_TNK:+.3f} ({pz.ci_low:+.3f} to\n"
          f"{pz.ci_high:+.3f}), $q$ = {fmt_p(pz.q_ttest)}\n"
          f"top subset only {int(pz_pc.n_agree)}/{int(pz_pc.n_datasets)}\n"
          f"endothelium only: "
          f"{int(pz_cc.n_datasets_agreeing)}/{int(pz_cc.n_datasets_evaluated)}",
          fontsize=6, va="top", ha="left", color="#333333", linespacing=1.35)
leg_d = ax_d.legend(loc="upper left", bbox_to_anchor=(-0.03, -0.26), ncol=2, frameon=False,
                    fontsize=6, handletextpad=0.2, columnspacing=1.0, borderpad=0.1)
for txt, c in zip(leg_d.get_texts(), [MODCOL["galectins"], GREY]):
    txt.set_style("italic"); txt.set_color("#333333")
ax_d.set_title("PIEZO1 is flat across\nevery immune subset", loc="left", pad=5, x=-0.08)

for ax, L_, dx in ((ax_a, "a", -0.235), (ax_b, "b", -0.235), (ax_c, "c", -0.30), (ax_d, "d", -0.33)):
    panel_letter(ax, L_, dx=dx, dy=1.03)

fig.text(0.012, 0.010,
         "Panels b–d pool tumor-tissue, high-confidence immune cells over 12 single-cell datasets; "
         "panel a is paired within library\n(144 libraries; 127 for PIEZO2 and ANKRD1). In c, dot size and the printed % are the fraction of "
         "that subset's cells with non-zero counts.",
         fontsize=6, color="#444444", linespacing=1.5)

fig.savefig(OUT)
ns = (mv.q_ttest >= 0.05).sum()
print("wrote", OUT, "| features:", len(mv), "| non-significant:", ns, "| sig:", len(mv) - ns)

# --- §9.1 geometric check -------------------------------------------------
r = fig.canvas.get_renderer()
texts = [(t, t.get_window_extent(r)) for t in fig.findobj(mpl.text.Text)
         if t.get_text().strip() and t.get_visible()]
ov = [(a.get_text(), b.get_text()) for i, (a, ba) in enumerate(texts)
      for b, bb in texts[i + 1:] if ba.overlaps(bb)]
print("text overlaps:", len(ov), ov[:6])
```
