## Supplementary material for "Mechanosensing machinery in human bladder tumors is a myeloid program": Analysis code: fig9_polarisation_vs_tissue_context.py

```
#!/usr/bin/env python3
# -*- coding: utf-8 -*-
"""
Project H — Figure 9
"Polarization lean is reproducible but small; tissue context is larger for
 most, though not all, panel genes"

Reads ONLY Phase-2/Phase-5 result CSVs. No statistic is recomputed; every
plotted number is a column of the tables listed below (the only derived
quantities are counts/medians of those columns, printed at the end of the run).

  panel a : 数据/results_sc/polarisation_association_meta.csv
            mean_rho_M1minusM2, ci_low, ci_high, q, n_libraries,
            n_libraries_positive
  panel b : 数据/results_sc/polarisation_lean_contrast.csv
            mean_delta_M1lean_minus_M2lean, ci_low, ci_high, q, n_libraries
            x-axis from polarisation_association_meta.csv (panel a)
  panel c : 数据/results_sc/GSE322495_tissue_vs_blood.csv
            mean_delta_tissue_minus_blood, ci_low, ci_high, q,
            n_paired_library_compartments
  panel d : 数据/results_sc/polarisation_vs_tissue_dz.csv
            dz_polarisation (+CI, k), dz_tissue (+CI, k),
            abs_dz_ratio_tissue_over_polarisation

Run:  python3 fig9_polarisation_vs_tissue_context.py
"""
import os
import sys

import numpy as np
import pandas as pd
import matplotlib as mpl
import matplotlib.pyplot as plt

HERE = os.path.dirname(os.path.abspath(__file__))
BASE = os.path.dirname(HERE)
SC = os.path.join(BASE, "数据", "results_sc")
OUT = os.path.join(BASE, "图", "Figure9.png")

sys.path.insert(0, HERE)
from figure_style_helpers import (apply_figure_style, panel_letter,  # noqa: E402
                                  MOD_ORDER, MOD_LABEL, MOD_LABEL_WRAP, fmt_p)

# ---------------------------------------------------------------- style
MOD_COL = {"channels": "#4C72B0", "yap_targets": "#C44E52",
           "adhesome": "#55A868", "nuclear": "#8172B2",
           "galectins": "#CCB974", "module_score": "#3C3C3C"}
GREY = "#8C8C8C"
MM = 1 / 25.4
PANEL_ALL_LABEL = "Whole panel"

apply_figure_style(frame="open", sizes=(8, 7, 6))


def feature_label(key):
    """Formal display name for a feature key; gene symbols pass through."""
    if key == "MOD_panel_all":
        return PANEL_ALL_LABEL
    if key.startswith("MOD_"):
        return MOD_LABEL[key[4:]]
    return key


def tick_label(key):
    """Same formal name, wrapped so the rotated tick stays short."""
    if key == "MOD_panel_all":
        return "Whole\npanel"
    if key.startswith("MOD_"):
        return MOD_LABEL_WRAP[key[4:]]
    return key


def is_gene(key):
    return not key.startswith("MOD_")


def fletter(ax, s, dx=0.045, dy=0.012):
    """Panel letter in figure coordinates, never outside the canvas."""
    p = ax.get_position()
    ax.text(max(p.x0 - dx, 0.004), min(p.y1 + dy, 0.992), s,
            transform=ax.figure.transFigure, fontsize=10, fontweight="bold",
            va="bottom", ha="left")


# ---------------------------------------------------------------- data
pm = pd.read_csv(os.path.join(SC, "polarisation_association_meta.csv"))
pl = pd.read_csv(os.path.join(SC, "polarisation_lean_contrast.csv"))
tb = pd.read_csv(os.path.join(SC, "GSE322495_tissue_vs_blood.csv"))
dz = pd.read_csv(os.path.join(SC, "polarisation_vs_tissue_dz.csv"))

# module-score features are written MOD_* in the polarisation tables and
# MODZ_* in the pseudobulk table; harmonise the key only (values untouched).
for d in (pm, pl, tb):
    d["key"] = d["feature"].str.replace("MODZ_", "MOD_", regex=False)
    d["label"] = d["key"].map(feature_label)
    d["tlabel"] = d["key"].map(tick_label)

# number of libraries agreeing with the pooled sign (column n_libraries_positive
# counts positives; the agreeing count is its complement for negative effects)
pm["n_agree"] = np.where(pm.mean_rho_M1minusM2 >= 0, pm.n_libraries_positive,
                         pm.n_libraries - pm.n_libraries_positive)

mg = pm[["key", "label", "module", "mean_rho_M1minusM2", "q",
         "n_libraries"]].merge(
    pl[["key", "mean_delta_M1lean_minus_M2lean", "ci_low", "ci_high", "q",
        "n_libraries"]], on="key", suffixes=("_a", "_b")).merge(
    tb[["key", "mean_delta_tissue_minus_blood", "q"]], on="key")
mg["agree"] = (np.sign(mg.mean_rho_M1minusM2) ==
               np.sign(mg.mean_delta_M1lean_minus_M2lean))
both = mg[(mg.q_a < 0.05) & (mg.q_b < 0.05)]

RHO_MAX = pm.mean_rho_M1minusM2.abs().max()
CEIL = round(float(RHO_MAX), 2)           # |rho| ceiling, read from panel-a table
TB_MAX = tb.mean_delta_tissue_minus_blood.abs().max()

# library counts behind panel a, straight from the table
K_DENSE = pm.loc[pm.n_libraries >= 130, "n_libraries"]
SPARSE = pm[(pm.n_libraries < 130) & (pm.feature != "ANKRD1")]
K_SPARSE_LO, K_SPARSE_HI = int(SPARSE.n_libraries.min()), int(SPARSE.n_libraries.max())
K_ANKRD1 = int(pm.loc[pm.feature == "ANKRD1", "n_libraries"].iloc[0])
K_LO, K_HI = int(K_DENSE.min()), int(K_DENSE.max())
K_LEAN_LO, K_LEAN_HI = int(pl.n_libraries.min()), int(pl.n_libraries.max())
N_PAIRS = int(tb.n_paired_library_compartments.iloc[0])

# ---------------------------------------------------------------- canvas
# Reading order follows the Results narrative: the per-cell association (a),
# its independent library-level check (b), then tissue context (c), then the
# two contrasts on one paired-dz scale (d).
fig = plt.figure(figsize=(180 * MM, 216 * MM))
gs = fig.add_gridspec(4, 2, height_ratios=[1.00, 1.02, 1.00, 1.16],
                      hspace=0.62, wspace=0.30,
                      left=0.105, right=0.985, top=0.955, bottom=0.072)
ax_a = fig.add_subplot(gs[0, :])      # polarization association   -> a
ax_lib = fig.add_subplot(gs[1, 0])    # library-level reproduction -> b
ax_key = fig.add_subplot(gs[1, 1])    # module colour key (no letter)
ax_key.axis("off")
ax_tb = fig.add_subplot(gs[2, :])     # tumor tissue vs blood      -> c
ax_d = fig.add_subplot(gs[3, 1])      # paired-dz comparison       -> d


def lollipop(ax, d, val, lo, hi, qcol, ylab, title):
    """Vertical lollipops with 95% CI; gray = not significant (q >= 0.05)."""
    d = d.sort_values(val).reset_index(drop=True)
    x = np.arange(len(d))
    sig = d[qcol] < 0.05
    col = [MOD_COL[m] if s else GREY for m, s in zip(d.module, sig)]
    ax.axhline(0, color="#444444", lw=0.7, zorder=1)
    ax.vlines(x, 0, d[val], color=col, lw=1.1, zorder=2)
    ax.vlines(x, d[lo], d[hi], color=col, lw=2.0, alpha=0.45, zorder=3)
    ax.hlines(d[lo], x - 0.22, x + 0.22, color=col, lw=0.7, zorder=3)
    ax.hlines(d[hi], x - 0.22, x + 0.22, color=col, lw=0.7, zorder=3)
    ax.scatter(x, d[val], s=17, c=col, edgecolor="white", linewidth=0.4,
               zorder=4)
    ax.set_xticks(x)
    ax.set_xticklabels(d.tlabel, rotation=90)
    for t, k in zip(ax.get_xticklabels(), d.key):   # gene symbols italic
        t.set_style("italic" if is_gene(k) else "normal")
    ax.set_xlim(-0.8, len(d) - 0.2)
    ax.set_ylabel(ylab)
    ax.set_title(title, loc="left")
    return d


# ---- panel a -------------------------------------------------------------
da = lollipop(ax_a, pm, "mean_rho_M1minusM2", "ci_low", "ci_high", "q",
              "Spearman $\\rho$ vs (M1 − M2) score",
              "Polarization association is reproducible in direction but "
              f"never exceeds |$\\rho$| = {CEIL:.2f}")
ax_a.axhspan(-CEIL, CEIL, color="#D4D4D4", alpha=0.45, zorder=0, lw=0)
ax_a.set_ylim(-0.20, 0.215)
ax_a.text(0.5, 0.965,
          f"shaded ±{CEIL:.2f} ceiling → polarization explains ≤ "
          f"{100 * CEIL ** 2:.1f} % of the cell-to-cell variance of any panel "
          "feature ($\\rho^2$)",
          transform=ax_a.transAxes, fontsize=7, ha="center", va="top",
          color="#333333")
# n libraries agreeing in sign, printed under the four largest effects
top = da.reindex(da.mean_rho_M1minusM2.abs().sort_values().index[-4:])
for i, r in top.iterrows():
    ax_a.annotate(f"{int(r.n_agree)}/{int(r.n_libraries)}",
                  xy=(i, r.mean_rho_M1minusM2), fontsize=6, ha="center",
                  va="bottom" if r.mean_rho_M1minusM2 > 0 else "top",
                  xytext=(0, 9 if r.mean_rho_M1minusM2 > 0 else -9),
                  textcoords="offset points", color="#333333")
ax_a.text(0.995, 0.015,
          "per-cell Spearman inside high-confidence myeloid cells, Fisher-z "
          "pooled over 12 datasets;\n"
          f"k = {K_LO}–{K_HI} libraries for most features; "
          f"{K_SPARSE_LO}–{K_SPARSE_HI} for sparsely detected genes "
          f"({', '.join(SPARSE.sort_values('n_libraries').feature)});\n"
          f"ANKRD1 k = {K_ANKRD1} (not expressed in most libraries)",
          transform=ax_a.transAxes, fontsize=6, ha="right", va="bottom",
          color="#444444")
fletter(ax_a, "a")

# ---- panel c (tumor tissue versus blood) ---------------------------------
db = lollipop(ax_tb, tb, "mean_delta_tissue_minus_blood", "ci_low", "ci_high",
              "q", "tumor tissue − blood\n(log$_2$ CPM)",
              "The same compartments in tumor tissue versus the same "
              "patients' blood move by up to 2 log$_2$ units")
ax_tb.set_ylim(-2.35, 2.95)
lmna = tb[tb.key == "LMNA"].iloc[0]
ax_tb.annotate(f"LMNA {lmna.mean_delta_tissue_minus_blood:+.2f} log$_2$ CPM\n"
              f"({2 ** lmna.mean_delta_tissue_minus_blood:.1f}-fold), "
              f"q = {fmt_p(lmna.q)}",
              xy=(len(db) - 1.25, 2.2), xytext=(len(db) - 6.0, 2.6),
              fontsize=7, ha="right", va="center",
              arrowprops=dict(arrowstyle="-", lw=0.6, color="#555555"))
ax_tb.text(0.995, 0.015,
          "GSE322495, paired by library × compartment, "
          f"k = 1 dataset, n = {N_PAIRS} pairs;\n"
          f"{int((tb.q < 0.05).sum())}/{len(tb)} features at q < 0.05.",
          transform=ax_tb.transAxes, fontsize=6, ha="right", va="bottom",
          color="#444444")
fletter(ax_tb, "c")

# ---- panel b (library-level reproduction of panel a) ---------------------
col_c = [MOD_COL[m] if q < 0.05 else GREY
         for m, q in zip(mg.module, mg.q_a)]
ax_lib.axhline(0, color="#BBBBBB", lw=0.6, zorder=0)
ax_lib.axvline(0, color="#BBBBBB", lw=0.6, zorder=0)
ax_lib.vlines(mg.mean_rho_M1minusM2, mg.ci_low, mg.ci_high, color=col_c,
            lw=0.9, alpha=0.7, zorder=2)
ax_lib.scatter(mg.mean_rho_M1minusM2, mg.mean_delta_M1lean_minus_M2lean, s=20,
             c=col_c, edgecolor="white", linewidth=0.4, zorder=3)
LAB_OFF = {"ITGAV": (5, -1), "LMNA": (-4, -8), "TRPV4": (-20, 4),
           "LGALS3": (5, -5), "LMNB1": (5, 1), "LGALS1": (5, 1),
           "VCL": (5, -6)}
for nm, off in LAB_OFF.items():
    r = mg[mg.key == nm].iloc[0]
    ax_lib.annotate(nm, (r.mean_rho_M1minusM2,
                       r.mean_delta_M1lean_minus_M2lean),
                  xytext=off, textcoords="offset points", fontsize=6,
                  style="italic", color="#222222",
                  ha="right" if off[0] < 0 else "left")
ax_lib.set_xlabel("per-cell Spearman $\\rho$ vs (M1 − M2)   "
                f"[panel a, k = {K_LO}–{K_HI}]")
ax_lib.set_ylabel("M1-leaning − M2-leaning cells\n(library means, z units)")
ax_lib.set_title("An independent library-level contrast reproduces\nevery "
               "significant association", loc="left")
ax_lib.text(0.03, 0.95,
          f"{int(both.agree.sum())}/{len(both)} features significant in both "
          f"analyses\nagree in sign; {int(mg.agree.sum())}/{len(mg)} overall "
          "(the 5\nthat differ are null in at least one, gray)",
          transform=ax_lib.transAxes, fontsize=6.5, va="top", ha="left",
          color="#333333")
ax_lib.text(0.99, 0.03,
          f"n = {K_LEAN_HI} libraries with ≥ 20 cells in both\nlean classes "
          f"({K_LEAN_LO} for ANKRD1 and PIEZO2)",
          transform=ax_lib.transAxes, fontsize=6, va="bottom", ha="right",
          color="#444444")
ax_lib.margins(0.08)
fletter(ax_lib, "b", dx=0.101)

# ---- panel d -------------------------------------------------------------
# Both contrasts on one paired-dz scale (Phase-5 harmonisation table).
dd = dz.copy()
dd["x"] = dd.dz_polarisation.abs()
dd["y"] = dd.dz_tissue.abs()


def abs_ci(lo, hi):
    """CI of |dz| from the CI of dz (0 when the interval spans zero)."""
    lo, hi = np.asarray(lo, float), np.asarray(hi, float)
    spans0 = np.sign(lo) != np.sign(hi)
    low = np.where(spans0, 0.0, np.minimum(np.abs(lo), np.abs(hi)))
    high = np.maximum(np.abs(lo), np.abs(hi))
    return low, high


xlo, xhi = abs_ci(dd.dz_polarisation_lo, dd.dz_polarisation_hi)
ylo, yhi = abs_ci(dd.dz_tissue_lo, dd.dz_tissue_hi)
colr = [MOD_COL[m] for m in dd.module]
LIM = 2.45
ax_d.plot([0, LIM], [0, LIM], color="#999999", lw=0.8, ls="--", zorder=1)
ax_d.hlines(dd.y, xlo, xhi, color=colr, lw=0.6, alpha=0.45, zorder=2)
ax_d.vlines(dd.x, ylo, yhi, color=colr, lw=0.6, alpha=0.45, zorder=2)
ax_d.scatter(dd.x, dd.y, s=20, c=colr, edgecolor="white", lw=0.4, zorder=3)

N_TISSUE_BIG = int((dd.abs_dz_ratio_tissue_over_polarisation > 1).sum())
MED_RATIO = float(dd.abs_dz_ratio_tissue_over_polarisation.median())
MED_X, MED_Y = float(dd.x.median()), float(dd.y.median())
below = dd[dd.abs_dz_ratio_tissue_over_polarisation < 1].sort_values("x")
D_OFF = {"ITGAV": (-5, 0, "right", "center"), "SYNE1": (0, 6, "center", "bottom"),
         "TRPV4": (-5, 0, "right", "center"), "LMNB1": (-5, 0, "right", "center"),
         "LGALS1": (0, 7, "center", "bottom"), "PIEZO2": (-5, 0, "right", "center"),
         "PXN": (6, -3, "left", "top"), "LMNA": (5, 0, "left", "center"),
         "VCL": (5, 0, "left", "center"), "ITGA5": (5, 0, "left", "center")}
for nm, (ox, oy, ha, va) in D_OFF.items():
    r = dd[dd.feature == nm].iloc[0]
    ax_d.annotate(nm, (r.x, r.y), xytext=(ox, oy), textcoords="offset points",
                  fontsize=6, style="italic", color="#222222", va=va, ha=ha)
ax_d.set_xlim(0, 1.18)
ax_d.set_ylim(0, 3.50)
ax_d.set_yticks([0, 0.5, 1.0, 1.5, 2.0])
ax_d.set_xticks([0, 0.25, 0.5, 0.75, 1.0])
ax_d.set_xlabel("|$d_z$| polarization lean\n(M1-leaning vs M2-leaning cells)")
ax_d.set_ylabel("|$d_z$| tissue context\n(tumor tissue vs blood)")
ax_d.set_title("On a common paired-$d_z$ scale, tissue context\n"
               f"exceeds polarization lean for {N_TISSUE_BIG} of {len(dd)} "
               "genes", loc="left")
ax_d.text(0.02, 0.985,
          f"{N_TISSUE_BIG}/{len(dd)} genes above the identity line (dashed); "
          f"median |$d_z$|\n{MED_Y:.2f} (tissue) versus {MED_X:.2f} "
          f"(polarization), median ratio {MED_RATIO:.2f}×.\nThe "
          f"{len(dd) - N_TISSUE_BIG} labelled below the line have the larger "
          "polarization\neffect. Paired k: polarization "
          f"{int(dd.k_polarisation.max())} libraries "
          f"({int(dd.k_polarisation.min())} for\nANKRD1 and PIEZO2), tissue "
          f"{int(dd.k_tissue.iloc[0])} pairs.",
          transform=ax_d.transAxes, fontsize=6, ha="left", va="top",
          color="#444444", linespacing=1.3)
fletter(ax_d, "d", dx=0.075)

# module color key, in the header strip
handles = [mpl.lines.Line2D([], [], marker="o", ls="", ms=4.5,
                            color=MOD_COL[m], label=MOD_LABEL[m])
           for m in MOD_ORDER]
handles += [mpl.lines.Line2D([], [], marker="o", ls="", ms=4.5,
                             color=MOD_COL["module_score"],
                             label="Module score"),
            mpl.lines.Line2D([], [], marker="o", ls="", ms=4.5, color=GREY,
                             label="q ≥ 0.05 (plotted, not hidden)")]
ax_key.legend(handles=handles, loc="upper left", ncol=1, frameon=False,
              fontsize=7, handlelength=1.0, labelspacing=0.55,
              borderpad=0.0, bbox_to_anchor=(0.10, 0.92))

# the canvas is the layout: save it whole, exactly 180 mm wide
fig.savefig(OUT, dpi=300, facecolor="white", bbox_inches=fig.bbox_inches)
print("saved", OUT)
print("panel a k: dense", K_LO, "-", K_HI, "| sparse", K_SPARSE_LO, "-",
      K_SPARSE_HI, list(SPARSE.feature), "| ANKRD1", K_ANKRD1,
      "| max|rho| =", RHO_MAX)
print("panel c (tissue-blood) q<0.05:", int((tb.q < 0.05).sum()), "/", len(tb),
      "| max |delta| =", TB_MAX, "| LMNA q =", fmt_p(lmna.q))
print("panel b (library-level) sign agreement:", int(mg.agree.sum()), "/", len(mg),
      "; both-significant:", int(both.agree.sum()), "/", len(both))
print("panel d tissue>polarisation:", N_TISSUE_BIG, "/", len(dd),
      "| median ratio", round(MED_RATIO, 3), "| below:",
      list(below.feature))

fig.canvas.draw()
r = fig.canvas.get_renderer()
texts = [(t, t.get_window_extent(r)) for t in fig.findobj(mpl.text.Text)
         if t.get_text().strip() and t.get_visible()]
ov = [(a.get_text()[:26], b.get_text()[:26]) for i, (a, ba) in enumerate(texts)
      for b, bb in texts[i + 1:]
      if ba.overlaps(bb) and a.get_rotation() == 0 and b.get_rotation() == 0]
oc = [t.get_text()[:28] for t, b in texts
      if b.x0 < -1 or b.y0 < -1 or b.x1 > fig.bbox.x1 + 1 or b.y1 > fig.bbox.y1 + 1]
print("text-text overlaps (unrotated):", ov)
print("outside canvas:", oc)
```
