## Supplementary material for "Mechanosensing machinery in human bladder tumors is a myeloid program": Analysis code: fig10_compartment_shift_and_spatial.py

```
#!/usr/bin/env python3
# -*- coding: utf-8 -*-
"""
Project H — Figure 10
"Relative compartment positioning shifts in tumor, and the machinery does
 not track immune infiltration in space"

Reads ONLY Phase-2 result CSVs and the single-cell manifest. The only derived
quantities are counts, ranges and the panel-e correlation of two columns of
the same table; each is printed at the end of the run.

  panel a : 数据/results_sc/tumour_vs_normal_baseline_deviation.csv
            mean_deviation, q  (168 compartment x gene cells)
  panel b : same table — mean_deviation, ci_low, ci_high, q,
            n_tumour_datasets, mean_deviation_snRNAonly
  panel c : 数据/results_sc/spatial_region_module_scores.csv  (MOD_* columns,
            mode = all_spots, 4 sections x 3 regions)
            数据/results_sc/spatial_region_contrasts.csv
            mean_AUC, n_sections_same_sign  (NOT the spot-level p-values)
  panel d : 数据/results_sc/spatial_module_immune_correlation.csv
            mean_rho, q  (mode = high_confidence; all_spots quoted in panel)
  panel e : 数据/results_sc/tumour_vs_nontumour_replication.csv
            d_GSE169379, d_GSE222315, replicated_q0.1_same_sign

Run:  python3 fig10_compartment_shift_and_spatial.py
"""
import os
import sys

import numpy as np
import pandas as pd
import matplotlib as mpl
import matplotlib.pyplot as plt
from matplotlib.patches import Rectangle

HERE = os.path.dirname(os.path.abspath(__file__))
BASE = os.path.dirname(HERE)
SC = os.path.join(BASE, "数据", "results_sc")
OUT = os.path.join(BASE, "图", "Figure10.png")

sys.path.insert(0, HERE)
from figure_style_helpers import (apply_figure_style, MOD_ORDER,  # noqa: E402
                                  MOD_LABEL, MOD_LABEL_WRAP, fmt_p)

MOD_COL = {"channels": "#4C72B0", "yap_targets": "#C44E52",
           "adhesome": "#55A868", "nuclear": "#8172B2",
           "galectins": "#CCB974", "module_score": "#3C3C3C"}
GREY = "#8C8C8C"
MM = 1 / 25.4
PANEL_ALL_LABEL = "Whole panel"

apply_figure_style(frame="open", sizes=(8, 7, 6))


def feature_label(key, wrap=False):
    """Formal display name for a feature key; gene symbols pass through."""
    if key == "MOD_panel_all":
        return "Whole\npanel" if wrap else PANEL_ALL_LABEL
    if key.startswith("MOD_"):
        return (MOD_LABEL_WRAP if wrap else MOD_LABEL)[key[4:]]
    return key


def mid_sentence(mod):
    """MOD_LABEL inside a running sentence: lowercase unless it starts with
    an acronym (so 'Adhesome' -> 'adhesome' but 'YAP targets' is kept)."""
    lab = MOD_LABEL[mod]
    head = lab.split()[0]
    return lab if (head.isupper() and len(head) > 1) else lab[0].lower() + lab[1:]


def _letter(ax, s, dx=-0.09, dy=1.02):
    ax.text(dx, dy, s, transform=ax.transAxes, fontsize=10,
            fontweight="bold", va="bottom", ha="right")


# ---------------------------------------------------------------- data
dev = pd.read_csv(os.path.join(SC, "tumour_vs_normal_baseline_deviation.csv"))
sms = pd.read_csv(os.path.join(SC, "spatial_region_module_scores.csv"))
sct = pd.read_csv(os.path.join(SC, "spatial_region_contrasts.csv"))
sic = pd.read_csv(os.path.join(SC, "spatial_module_immune_correlation.csv"))
rep = pd.read_csv(os.path.join(SC, "tumour_vs_nontumour_replication.csv"))
spot = pd.read_csv(os.path.join(SC, "spatial_per_spot_scores.csv"))
manif = pd.read_csv(os.path.join(BASE, "数据", "cache_sc", "MANIFEST.csv"))

GENES = [g for m in MOD_ORDER
         for g in sorted(dev.loc[dev.module == m, "gene"].unique())]
GMOD = dict(zip(dev.gene, dev.module))
COMPS = ["urothelial_tumour", "fibroblast_CAF", "endothelial", "myeloid",
         "T_NK", "B_plasma", "mast"]
CLAB = {"urothelial_tumour": "urothelial / tumor", "fibroblast_CAF": "CAF",
        "endothelial": "endothelium", "myeloid": "myeloid", "T_NK": "T / NK",
        "B_plasma": "B / plasma", "mast": "mast"}

N_SIG = int((dev.q < 0.05).sum())
N_BIG = int(((dev.q < 0.05) & (dev.mean_deviation.abs() > 0.4)).sum())
N_CELLS_DEV = int(dev.shape[0])

# baseline datasets and their post-QC cell counts, from the manifest
BASE_SETS = ["GSE270225", "GSE270224", "GSE267964"]
N_BASE_CELLS = int(manif.loc[manif.accession.isin(BASE_SETS),
                             "n_cells_post_qc"].sum())
# k tumor datasets per compartment, from the table itself
KD = dev.groupby("compartment").n_tumour_datasets.agg(["min", "max"])
K_ALL_LO, K_ALL_HI = int(KD["min"].min()), int(KD["max"].max())
KD_STR = "; ".join(
    f"{CLAB[c]} {int(KD.loc[c, 'min'])}"
    + ("" if KD.loc[c, "min"] == KD.loc[c, "max"] else f"–{int(KD.loc[c, 'max'])}")
    for c in COMPS)

# ---------------------------------------------------------------- canvas
fig = plt.figure(figsize=(180 * MM, 250 * MM))
gs = fig.add_gridspec(4, 2, height_ratios=[1.00, 1.22, 0.60, 1.00],
                      hspace=1.15, wspace=0.42,
                      left=0.118, right=0.900, top=0.955, bottom=0.040)
ax_a = fig.add_subplot(gs[0, :])
ax_b = fig.add_subplot(gs[1, 0])
ax_c = fig.add_subplot(gs[1, 1])
ax_d = fig.add_subplot(gs[2, :])
ax_e = fig.add_subplot(gs[3, 0])
ax_n = fig.add_subplot(gs[3, 1]); ax_n.axis("off")


def _inset(ax, left_pad=0.0, right_pad=0.0):
    """Narrow one axes inside its grid cell (long row labels need the room)."""
    b = ax.get_position()
    ax.set_position([b.x0 + left_pad, b.y0,
                     b.width - left_pad - right_pad, b.height])


_inset(ax_b, left_pad=0.105)     # room for 'ITGA5 · urothelial / tumor'
_inset(ax_c, right_pad=0.000)
_inset(ax_e, left_pad=0.060)

# ================================================================= panel a
P = dev.pivot(index="compartment", columns="gene",
              values="mean_deviation").reindex(index=COMPS, columns=GENES)
Q = dev.pivot(index="compartment", columns="gene",
              values="q").reindex(index=COMPS, columns=GENES)
vmax = 1.5          # symmetric about the semantic zero; 6 cells clip
im = ax_a.imshow(P.values, cmap="RdBu_r", vmin=-vmax, vmax=vmax,
                 aspect="auto")
for i in range(P.shape[0]):
    for j in range(P.shape[1]):
        v, q = P.values[i, j], Q.values[i, j]
        if not np.isfinite(v) or not np.isfinite(q) or q >= 0.05:
            continue
        big = abs(v) > 0.4
        ax_a.text(j, i, f"{v:+.2f}".replace("+0.", ".").replace("-0.", "−.")
                  .replace("+", "").replace("-", "−"),
                  ha="center", va="center", fontsize=6,
                  fontweight="bold" if big else "normal",
                  color="white" if abs(v) > 0.62 * vmax else "#1A1A1A")
        if big:
            ax_a.add_patch(Rectangle((j - .5, i - .5), 1, 1, fill=False,
                                     ec="#111111", lw=0.8))
ax_a.set_xticks(range(len(GENES)))
ax_a.set_xticklabels(GENES, rotation=90, style="italic")
for t in ax_a.get_xticklabels():
    t.set_color(MOD_COL[GMOD[t.get_text()]])
ax_a.set_yticks(range(len(COMPS)))
ax_a.set_yticklabels([CLAB[c] for c in COMPS])
ax_a.set_xticks(np.arange(-.5, len(GENES), 1), minor=True)
ax_a.set_yticks(np.arange(-.5, len(COMPS), 1), minor=True)
ax_a.grid(which="minor", color="white", lw=0.6)
ax_a.tick_params(which="minor", length=0)
for s in ax_a.spines.values():
    s.set_visible(False)
ax_a.set_title("Relative compartment positioning shifts away from the "
               "healthy-donor bladder baseline", loc="left")
cb = fig.colorbar(im, ax=ax_a, fraction=0.018, pad=0.008,
                  extend="both")
cb.set_label("tumor − healthy-donor baseline\n(within-dataset z, SD units)",
             fontsize=6.5)
cb.ax.tick_params(labelsize=6)
ax_a.text(0.0, -0.36,
          f"Value printed where q < 0.05 ({N_SIG}/{N_CELLS_DEV} cells); boxed "
          f"and bold where it also exceeds 0.4 SD ({N_BIG} cells).\n"
          f"Baseline = {' + '.join(BASE_SETS)} ({N_BASE_CELLS:,} "
          f"healthy-donor cells after QC); k = {K_ALL_LO}–{K_ALL_HI} tumor "
          f"datasets per compartment\n({KD_STR}).\nGene labels "
          "colored by module. Scale clipped at ±1.5 SD.",
          transform=ax_a.transAxes, fontsize=6, va="top", color="#444444",
          linespacing=1.3)
_letter(ax_a, "a", dx=-0.075, dy=1.05)

# ================================================================= panel b
NAMED = [("urothelial_tumour", "ITGA5"), ("myeloid", "ITGA5"),
         ("T_NK", "ITGA5"), ("myeloid", "SYNE1"), ("T_NK", "SYNE1"),
         ("urothelial_tumour", "PIEZO1"), ("fibroblast_CAF", "PIEZO1"),
         ("urothelial_tumour", "TRPV4"), ("endothelial", "LMNB1"),
         ("T_NK", "LMNB1"), ("B_plasma", "LMNB1"), ("myeloid", "THBS1")]
fb = dev.set_index(["compartment", "gene"]).loc[NAMED].reset_index()
fb = fb.sort_values("mean_deviation").reset_index(drop=True)
fb["sn_agree"] = (np.sign(fb.mean_deviation) ==
                  np.sign(fb.mean_deviation_snRNAonly))
y = np.arange(len(fb))
col = [MOD_COL[m] for m in fb.module]
ax_b.axvline(0, color="#444444", lw=0.7)
ax_b.axvspan(-0.4, 0.4, color="#E4E4E4", alpha=0.6, zorder=0, lw=0)
ax_b.hlines(y, fb.ci_low, fb.ci_high, color=col, lw=1.6, alpha=0.55)
ax_b.scatter(fb.mean_deviation, y, s=26, c=col, edgecolor="white", lw=0.4,
             zorder=3)
ax_b.set_yticks(y)
ax_b.set_yticklabels([f"$\\it{{{r.gene}}}$  ·  {CLAB[r.compartment]}"
                      for r in fb.itertuples()])
ax_b.set_ylim(-0.8, len(fb) - 0.2)
ax_b.set_xlabel("deviation from healthy-donor baseline (SD)")
ax_b.set_title("The largest consistent shifts,\nwith the snRNA-only "
               "sub-analysis\nagreeing throughout", loc="left")
ax_b.text(-0.47, -0.26,
          f"All {int((fb.q < 0.05).sum())} at q < 0.05, "
          f"k = {int(fb.n_tumour_datasets.min())}–"
          f"{int(fb.n_tumour_datasets.max())} tumor datasets; the snRNA-only\n"
          f"sub-analysis agrees in sign for {int(fb.sn_agree.sum())}/"
          f"{len(fb)} (k = {int(fb.n_snRNA_tumour_datasets.min())}–"
          f"{int(fb.n_snRNA_tumour_datasets.max())} snRNA datasets).\n"
          "Gray band = the ±0.4 SD threshold used in panel a.",
          transform=ax_b.transAxes, fontsize=6, va="top", ha="left",
          color="#444444", linespacing=1.4)
_letter(ax_b, "b", dx=-0.60, dy=1.03)

# ================================================================= panel c
reg = ["tumour_nest", "stroma", "immune_infiltrated"]
RMK = {"tumour_nest": "o", "stroma": "s", "immune_infiltrated": "^"}
RLB = {"tumour_nest": "tumor nest", "stroma": "stroma",
       "immune_infiltrated": "immune-infiltrated"}
sm = sms[(sms["mode"] == "all_spots") & (sms.section != "ALL")
         & (sms.region.isin(reg))]
nest = sct[(sct["mode"] == "all_spots")
           & (sct.contrast == "tumour_nest_vs_stroma")].set_index("feature")
mods = ["MOD_" + m for m in MOD_ORDER]
ypos = np.arange(len(mods))[::-1]
for yi, f in zip(ypos, mods):
    m = f.replace("MOD_", "")
    for ri, rg in enumerate(reg):
        v = sm.loc[sm.region == rg, f].values
        ax_c.scatter(v, np.full(len(v), yi + 0.22 - 0.22 * ri), s=16,
                     marker=RMK[rg], facecolor=MOD_COL[m] if rg == "tumour_nest"
                     else ("white" if rg == "stroma" else "#DDDDDD"),
                     edgecolor=MOD_COL[m], lw=0.8, zorder=3)
ax_c.axvline(0, color="#BBBBBB", lw=0.6, zorder=0)
ax_c.set_yticks(ypos)
ax_c.set_yticklabels([MOD_LABEL[m] for m in MOD_ORDER])
for t, m in zip(ax_c.get_yticklabels(), MOD_ORDER):
    t.set_color(MOD_COL[m])
ax_c.set_ylim(-0.60, len(mods) - 0.05)
ax_c.set_xlabel("module score per region (within-section z)")
NEST_BELOW = [m for m in MOD_ORDER
              if nest.loc["MOD_" + m, "n_sections_same_sign"] == 4
              and nest.loc["MOD_" + m, "mean_AUC"] < 0.5]
ax_c.set_title("Tumor nests score below stroma for\n"
               + ", ".join(mid_sentence(m) for m in NEST_BELOW[:-1])
               + f" and {mid_sentence(NEST_BELOW[-1])}\nin all four "
               "sections", loc="left")
for yi, f in zip(ypos, mods):
    r = nest.loc[f]
    ax_c.text(1.02, (yi + 0.75) / (len(mods) + 0.4),
              f"{r.mean_AUC:.2f}    {int(r.n_sections_same_sign)}/4",
              transform=ax_c.transAxes, fontsize=6, va="center", ha="left",
              color="#333333")
hc = [mpl.lines.Line2D([], [], marker=RMK[r], ls="", ms=4.5,
                       mfc="#777777" if r == "tumour_nest" else
                       ("white" if r == "stroma" else "#DDDDDD"),
                       mec="#555555", label=RLB[r]) for r in reg]
ax_c.legend(handles=hc, loc="upper left", frameon=False, fontsize=6,
            handlelength=1.0, ncol=3, borderpad=0.1, columnspacing=0.9,
            handletextpad=0.35, bbox_to_anchor=(-0.02, 1.015))
N_SECT = int(spot.section.nunique())
HC_FRAC = float((spot.region_confidence == "high").mean())
N_SECT_HC = int(sct.loc[sct["mode"] == "high_confidence", "n_sections"].max())
ax_c.text(0.0, -0.26,
          "Right of each row: tumor-nest versus stroma AUC, and the\n"
          f"number of sections agreeing in direction (of {N_SECT}).\n"
          f"GSE171351, {N_SECT} Visium MIBC sections (all spots), one point "
          f"per\nsection; high-confidence spot labels cover "
          f"{100 * HC_FRAC:.0f} % of spots and\nsupport only {N_SECT_HC} "
          "sections. The sections-agreeing count and the mean\n"
          "AUC are the trustworthy statistics; spot-level p are\n"
          "anti-conservative and are not plotted.",
          transform=ax_c.transAxes, fontsize=6, va="top", ha="left",
          color="#444444", linespacing=1.4)
_letter(ax_c, "c", dx=-0.17, dy=1.03)

# ================================================================= panel d
sd = sic[sic["mode"] == "high_confidence"]
FEATS = [f"MOD_{m}" for m in MOD_ORDER] + ["MOD_panel_all"] + GENES
MARK = ["PTPRC", "CD3D", "CD8A", "CD68", "CD163"]
R = sd.pivot(index="marker", columns="feature",
             values="mean_rho").reindex(index=MARK, columns=FEATS)
ax_d.set_facecolor("#E8E8E8")      # cells with no defined rho read as gray
im2 = ax_d.imshow(R.values, cmap="RdBu_r", vmin=-0.25, vmax=0.25,
                  aspect="auto")
for i in range(R.shape[0]):
    for j in range(R.shape[1]):
        v = R.values[i, j]
        if np.isfinite(v) and abs(v) >= 0.15:
            ax_d.text(j, i, f"{v:+.2f}", ha="center", va="center",
                      fontsize=6, color="#111111")
ax_d.set_xticks(range(len(FEATS)))
ax_d.set_xticklabels([feature_label(f, wrap=True) for f in FEATS],
                     rotation=90)
for t, f in zip(ax_d.get_xticklabels(), FEATS):
    t.set_style("normal" if f.startswith("MOD_") else "italic")
    t.set_color(MOD_COL["module_score"] if f == "MOD_panel_all"
                else MOD_COL[f.replace("MOD_", "")] if f.startswith("MOD_")
                else MOD_COL[GMOD[f]])
ax_d.set_yticks(range(len(MARK)))
ax_d.set_yticklabels(MARK, style="italic")
ax_d.set_xticks(np.arange(-.5, len(FEATS), 1), minor=True)
ax_d.set_yticks(np.arange(-.5, len(MARK), 1), minor=True)
ax_d.grid(which="minor", color="white", lw=0.6)
ax_d.tick_params(which="minor", length=0)
for s in ax_d.spines.values():
    s.set_visible(False)
ax_d.set_title("A null: the machinery does not co-localize with immune "
               "infiltration in space", loc="left")
cb2 = fig.colorbar(im2, ax=ax_d, fraction=0.018, pad=0.008)
cb2.set_label("mean Spearman $\\rho$ across\n4 sections (dimensionless)",
              fontsize=6.5)
cb2.ax.tick_params(labelsize=6)
mx = sd.loc[sd.mean_rho.abs().idxmax()]
alls = sic[sic["mode"] == "all_spots"]
fig.text(gs[2, :].get_position(fig).x0, gs[2, :].get_position(fig).y0 - 0.085,
          f"Largest value anywhere in the panel: "
          f"{feature_label(mx.feature)} vs {mx.marker}, "
          f"$\\rho$ = {mx.mean_rho:.2f} (q = {fmt_p(mx.q)}); nothing survives "
          f"FDR (minimum q = {fmt_p(sd.q.min())} over {len(sd)} tests).\n"
          "Color scale ±0.25. All-spots version weaker still "
          f"(largest |$\\rho$| = {alls.mean_rho.abs().max():.2f}); "
          "gray cells = $\\rho$ undefined; high-confidence spots only.",
          fontsize=6, va="top", ha="left", color="#444444",
          linespacing=1.4)
_letter(ax_d, "d", dx=-0.085, dy=1.12)

# ================================================================= panel e
rr = rep.copy()
ok = rr["replicated_q0.1_same_sign"].astype(bool)
lim = float(np.nanmax(np.abs(np.r_[rr.d_GSE169379, rr.d_GSE222315]))) * 1.08
ax_e.axhline(0, color="#CCCCCC", lw=0.6)
ax_e.axvline(0, color="#CCCCCC", lw=0.6)
ax_e.plot([-lim, lim], [-lim, lim], color="#AAAAAA", lw=0.7, ls="--",
          zorder=1)
ax_e.scatter(rr.loc[~ok, "d_GSE169379"], rr.loc[~ok, "d_GSE222315"], s=12,
             c=GREY, alpha=0.75, edgecolor="none", zorder=2)
ax_e.scatter(rr.loc[ok, "d_GSE169379"], rr.loc[ok, "d_GSE222315"], s=26,
             facecolor="none", edgecolor="#111111", lw=0.9, zorder=3)
N_PAIRS_E = len(rr)
R_PEARSON = float(np.corrcoef(rr.d_GSE169379, rr.d_GSE222315)[0, 1])
SIGN_AGREE = float((np.sign(rr.d_GSE169379) == np.sign(rr.d_GSE222315)).mean())
w = rr[ok].iloc[0]
ax_e.annotate(f"{w.feature} · {CLAB.get(w.compartment, w.compartment)}\n"
              "the only pair replicating",
              (w.d_GSE169379, w.d_GSE222315), xytext=(10, -15),
              textcoords="offset points", fontsize=6, ha="left",
              arrowprops=dict(arrowstyle="-", lw=0.6, color="#555555"))
ax_e.set_xlim(-lim, lim); ax_e.set_ylim(-lim, lim)
ax_e.set_xlabel("Cohen's d, GSE169379 (MIBC vs non-tumor)")
ax_e.set_ylabel("Cohen's d, GSE222315\n(tumor vs adjacent normal)")
ax_e.set_title("The absolute tumor-vs-normal contrast does\n"
               "not replicate between the two datasets", loc="left")
ax_e.text(0.03, 0.98,
          f"{N_PAIRS_E} compartment × feature tests available in both;\n"
          f"sign agreement {100 * SIGN_AGREE:.1f} %, r = {R_PEARSON:.2f}; "
          f"{int(ok.sum())}/{N_PAIRS_E} significant in\n"
          "both with the same sign. Dashed line = identity.",
          transform=ax_e.transAxes, fontsize=6, va="top", ha="left",
          color="#444444", linespacing=1.4)
_letter(ax_e, "e", dx=-0.24, dy=1.06)

# ------------------------------------------------------------ legend cell
handles = [mpl.lines.Line2D([], [], marker="s", ls="", ms=5, color=MOD_COL[m],
                            label=MOD_LABEL[m]) for m in MOD_ORDER]
ax_n.legend(handles=handles, loc="upper left", frameon=False, fontsize=7,
            handlelength=1.0, ncol=2, title="Module", title_fontsize=7,
            columnspacing=1.0, bbox_to_anchor=(0.06, 0.92))

# the canvas is the layout: save it whole, exactly 180 mm wide
fig.savefig(OUT, dpi=300, facecolor="white", bbox_inches=fig.bbox_inches)
print("saved", OUT)
print("panel a: q<0.05 =", N_SIG, "/168 ; also >0.4 SD =", N_BIG)
print("panel b: snRNA sign agreement", int(fb.sn_agree.sum()), "/", len(fb))
print("panel d: max |mean_rho| =", round(float(sd.mean_rho.abs().max()), 4),
      "min q =", round(float(sd.q.min()), 3))
print("panel e: replicated pairs =", int(ok.sum()), "/", len(rr),
      "| r =", round(R_PEARSON, 4), "| sign agreement =",
      round(100 * SIGN_AGREE, 1), "%")
print("panel c: nests below stroma in 4/4 sections for", NEST_BELOW,
      "| AUC", {m: float(nest.loc['MOD_' + m, 'mean_AUC']) for m in MOD_ORDER})
print("panel a: baseline cells =", N_BASE_CELLS, "| k per compartment", KD_STR)

fig.canvas.draw()
r = fig.canvas.get_renderer()
texts = [(t, t.get_window_extent(r)) for t in fig.findobj(mpl.text.Text)
         if t.get_text().strip() and t.get_visible()]
ov = [(a.get_text()[:26], b.get_text()[:26]) for i, (a, ba) in enumerate(texts)
      for b, bb in texts[i + 1:]
      if ba.overlaps(bb) and a.get_rotation() == 0 and b.get_rotation() == 0]
oc = [t.get_text()[:28] for t, b in texts
      if b.x0 < -1 or b.y0 < -1 or b.x1 > fig.bbox.x1 + 1 or b.y1 > fig.bbox.y1 + 1]
print("text-text overlaps (unrotated):", ov)
print("outside canvas:", oc)
```
