## Supplementary material for "Mechanosensing machinery in human bladder tumors is a myeloid program": Analysis code: fig11_bcg_axis_null.py

```
#!/usr/bin/env python3
"""Project H, Figure 11 — The BCG axis is null at currently available power.

Reads ONLY Phase-2 result CSVs. The single quantity computed here is the
minimum detectable effect of panel (e) (standard two-sample normal-approximation
power formula, stated on the panel); every other number is read from a table.

(a) results_sc/pseudobulk_library_compartment_log2cpm.csv (per-library points)
    + results_sc/GSE269877_bcg_annotation.csv (group labels)
    + results_sc/bcg_pseudobulk_contrasts.csv (delta, CI, Cohen's d, q)
(b) results_sc/bcg_pseudobulk_contrasts.csv (all 2,512 p_welch / q_welch)
(c) results_bulk/bcg_effectsizes_per_cohort.csv  (B1, durable response)
(d) results_bulk/bcg_effectsizes_per_cohort.csv  (B2, per-cohort Hedges' g)
    + results_bulk/bcg_mixed_effects.csv         (pooled beta, SD units)
(e) realized n from the tables above + power formula
(f) results_sc/bcg_cross_dataset_meta.csv
"""
import os
import sys

import matplotlib as mpl
import matplotlib.pyplot as plt
import numpy as np
import pandas as pd
from matplotlib.lines import Line2D
from scipy.stats import norm

HERE = os.path.dirname(os.path.abspath(__file__))
ROOT = os.path.dirname(HERE)
BULK = os.path.join(ROOT, "数据", "results_bulk")
SC = os.path.join(ROOT, "数据", "results_sc")
OUT = os.path.join(ROOT, "图", "Figure11.png")

sys.path.insert(0, HERE)
from figure_style_helpers import (apply_figure_style, MOD_ORDER,  # noqa: E402
                                  MOD_LABEL, MOD_LABEL_WRAP, fmt_p)

apply_figure_style(sizes=(8, 7, 6))

MODCOL = {"channels": "#4C72B0", "yap_targets": "#C44E52", "adhesome": "#55A868",
          "nuclear": "#8172B2", "galectins": "#CCB974"}
GREY = "#8C8C8C"
PRETTY = MOD_LABEL_WRAP          # wrapped house labels, for crowded tick rows
FLAT = MOD_LABEL                 # one-line house labels
MODS = MOD_ORDER
MM = 1 / 25.4
rng = np.random.default_rng(0)

# ----------------------------------------------------------------- data ----
pb = pd.read_csv(os.path.join(SC, "pseudobulk_library_compartment_log2cpm.csv"))
ann = pd.read_csv(os.path.join(SC, "GSE269877_bcg_annotation.csv"))
sc_bcg = pd.read_csv(os.path.join(SC, "bcg_pseudobulk_contrasts.csv"))
meta = pd.read_csv(os.path.join(SC, "bcg_cross_dataset_meta.csv"))
per_cohort = pd.read_csv(os.path.join(BULK, "bcg_effectsizes_per_cohort.csv"))
mixed = pd.read_csv(os.path.join(BULK, "bcg_mixed_effects.csv"))

lib = (pb[(pb.dataset == "GSE269877") & (pb.compartment == "ALL")
          & (pb["mode"] == "high_confidence")]
       .merge(ann[["sample", "bcg_group"]], on="sample", how="inner"))
lib = lib[lib.bcg_group.isin(["Naive", "Recurrent"])]          # ureter controls excluded
N_NAIVE = int((lib.bcg_group == "Naive").sum())
N_REC = int((lib.bcg_group == "Recurrent").sum())
assert (N_NAIVE, N_REC) == (14, 13), (N_NAIVE, N_REC)

eff_a = (sc_bcg[(sc_bcg.dataset == "GSE269877") & (sc_bcg["mode"] == "high_confidence")
                & (sc_bcg.contrast == "Recurrent_vs_Naive") & (sc_bcg.compartment == "ALL")
                & (sc_bcg.unit == "module_z")]
         .assign(mod=lambda d: d.feature.str.replace("MODZ_", "", regex=False))
         .set_index("mod"))

b1 = per_cohort[per_cohort.contrast == "B1_bcg_response_durable"].set_index("module")
b2 = per_cohort[per_cohort.contrast == "B2_recurrence_after_BCG"]
mx = mixed[mixed.contrast == "B2_recurrence_after_BCG"].set_index("module")
N_B2 = int(mx.n_obs.iloc[0])
Q_MIN = sc_bcg.q_welch.min()
N_TESTS = len(sc_bcg)
# q range over the FIVE modules only (the whole-panel score is a sixth row)
QA = eff_a.loc[MODS, "q_welch"]
QA_LO, QA_HI = QA.min(), QA.max()

# --------------------------------------------------------------- figure ----
FIG_W, FIG_H = 180.0, 215.0
fig = plt.figure(figsize=(FIG_W * MM, FIG_H * MM))
ax_a1 = fig.add_axes([0.115, 0.840, 0.330, 0.110])
ax_a2 = fig.add_axes([0.115, 0.740, 0.330, 0.072])
ax_b = fig.add_axes([0.625, 0.740, 0.238, 0.210])
ax_c1 = fig.add_axes([0.135, 0.472, 0.265, 0.130])
ax_c2 = fig.add_axes([0.605, 0.472, 0.340, 0.130])
ax_d = fig.add_axes([0.170, 0.142, 0.230, 0.130])
ax_e = fig.add_axes([0.640, 0.142, 0.245, 0.130])

# ---- (a) GSE269877 per-library module scores ------------------------------
GRP = [("Naive", f"BCG-naive ({N_NAIVE} libraries)", "#4C72B0", -0.18),
       ("Recurrent", f"recurrent after BCG ({N_REC})", "#C44E52", +0.18)]
for i, mod in enumerate(MODS):
    col = f"MODZ_{mod}"
    for grp, _, c, dx in GRP:
        v = lib.loc[lib.bcg_group == grp, col].values
        x = i + dx + rng.uniform(-0.055, 0.055, v.size)
        ax_a1.plot(x, v, "o", ms=2.4, mfc=c, mec="white", mew=0.25, ls="none",
                   alpha=0.85, zorder=2)
        ax_a1.plot([i + dx - 0.13, i + dx + 0.13], [v.mean()] * 2, color=c, lw=1.8,
                   solid_capstyle="butt", zorder=3)
ax_a1.axhline(0, color=GREY, lw=0.6, zorder=1)
ax_a1.set_xlim(-0.55, len(MODS) - 0.45)
ax_a1.set_xticks(range(len(MODS)))
ax_a1.set_xticklabels([])
ax_a1.set_ylim(-0.42, 0.95)
ax_a1.set_ylabel("module score\n(mean z)")
ax_a1.set_title("GSE269877 pseudobulk: the two BCG arms overlap")
ax_a1.legend(handles=[Line2D([], [], marker="o", ms=3.2, ls="none", color=c, label=lab)
                      for _, lab, c, _ in GRP],
             loc="upper center", bbox_to_anchor=(0.5, 1.04), ncol=2,
             handletextpad=0.2, columnspacing=1.0, borderpad=0.0, fontsize=6)

for i, mod in enumerate(MODS):
    e = eff_a.loc[mod]
    ax_a2.plot([i, i], [e.ci_low, e.ci_high], color=MODCOL[mod], lw=1.1, zorder=2)
    ax_a2.plot([i], [e.delta], "o", ms=3.8, color=MODCOL[mod], zorder=3)
    ax_a2.text(i, 0.30, f"$d$ {e.cohens_d:+.2f}", fontsize=6, va="bottom", ha="center")
ax_a2.axhline(0, color=GREY, lw=0.6, zorder=1)
ax_a2.set_xlim(-0.55, len(MODS) - 0.45)
ax_a2.set_xticks(range(len(MODS)))
ax_a2.set_xticklabels([PRETTY[m] for m in MODS])
ax_a2.set_ylim(-0.30, 0.42)
ax_a2.set_yticks([-0.2, 0, 0.2])
ax_a2.set_ylabel("recurrent\n− naive")
ax_a2.text(0.0, -0.62, f"Group means as bars; the difference with its\n"
           f"95% CI is the lower strip. All five modules\n"
           f"q = {QA_LO:.2f}–{QA_HI:.2f} (Welch, BH within dataset); Cohen's $d$\n"
           f"is printed from the same table.",
           transform=ax_a2.transAxes, fontsize=6, color=GREY, va="top", ha="left")

# ---- (b) p-value distribution of all BCG tests ---------------------------
for mode, c, lab in (("high_confidence", "#C44E52", "high-confidence"),
                     ("all_cells", GREY, "all cells")):      # both modes shown
    p = np.sort(sc_bcg.loc[sc_bcg["mode"] == mode, "p_welch"].dropna().values)
    exp = (np.arange(1, p.size + 1) - 0.5) / p.size
    ax_b.plot(-np.log10(exp), -np.log10(p), "o", ms=1.7, mfc=c, mec="none",
              ls="none", label=f"{lab} ({p.size:,})", zorder=3)
lim = 3.7
ax_b.plot([0, lim], [0, lim], color="black", lw=0.8, ls="--", zorder=2)
ax_b.set_xlim(0, lim)
ax_b.set_ylim(0, lim)
ax_b.set_box_aspect(1)
ax_b.set_xlabel("expected $-\\log_{10}p$ (uniform null)")
ax_b.set_ylabel("observed $-\\log_{10}p$")
ax_b.set_title(f"All {N_TESTS:,} BCG tests\nfollow the uniform null")
ax_b.legend(loc="upper left", bbox_to_anchor=(-0.02, 1.02), handletextpad=0.1,
            labelspacing=0.2, borderpad=0.0, fontsize=6, markerscale=2.2)
imin = sc_bcg.p_welch.idxmin()
pmin = sc_bcg.loc[imin, "p_welch"]
nmin = int((sc_bcg["mode"] == sc_bcg.loc[imin, "mode"]).sum())
ax_b.annotate(f"smallest $p$ = {fmt_p(pmin)}\nBH $q$ = {fmt_p(Q_MIN)}",
              xy=(-np.log10(0.5 / nmin), -np.log10(pmin)), xytext=(0.45, 2.92),
              fontsize=6, ha="left", va="center",
              arrowprops=dict(arrowstyle="-", lw=0.6, color="black"))
ax_b.text(0.0, -0.26, f"{N_TESTS:,} library-level tests over three datasets\n"
          "(24 genes + 6 module scores × compartments ×\n"
          "contrasts). None reaches q < 0.05.",
          transform=ax_b.transAxes, fontsize=6, color=GREY, va="top", ha="left")

# ---- (c) GSE176178 durable response, and (d) recurrence after BCG --------
Z = norm.ppf(0.975)
for i, mod in enumerate(MODS):
    b = b1.loc[mod]
    lo, hi = b.g - Z * b.se_g, b.g + Z * b.se_g
    ax_c1.plot([lo, hi], [i, i], color=MODCOL[mod], lw=1.0, zorder=2)
    ax_c1.plot([b.g], [i], "o", ms=4.0, color=MODCOL[mod], zorder=3)
ax_c1.axvline(0, color=GREY, lw=0.8, zorder=1)
ax_c1.set_yticks(range(len(MODS)))
ax_c1.set_yticklabels([FLAT[m] for m in MODS])
ax_c1.set_ylim(-0.6, len(MODS) - 0.4)
ax_c1.invert_yaxis()
ax_c1.set_xlim(-1.15, 1.15)
ax_c1.set_xlabel("Hedges' $g$, non-durable − durable\n(95% CI from the reported SE)")
ax_c1.set_title("GSE176178 bulk, the only per-sample\ndurable-response call (23 vs 17)")

CMARK = {"GSE154261": "o", "GSE294703": "s", "GSE294705": "^", "GSE295809": "v"}
for i, mod in enumerate(MODS):
    for _, rr in b2[b2.module == mod].iterrows():
        ax_c2.plot([rr.g], [i - 0.23], marker=CMARK[rr.cohort], ms=3.0, mfc="white",
                   mec=MODCOL[mod], mew=0.8, ls="none", zorder=3)
    m = mx.loc[mod]
    ax_c2.plot([m.ci_low, m.ci_high], [i + 0.20] * 2, color=MODCOL[mod], lw=1.0, zorder=2)
    ax_c2.plot([m.beta_exposed_sd_units], [i + 0.20], marker="D", ms=4.0,
               color=MODCOL[mod], ls="none", zorder=3)
ax_c2.axvline(0, color=GREY, lw=0.8, zorder=1)
ax_c2.set_yticks(range(len(MODS)))
ax_c2.set_yticklabels([FLAT[m] for m in MODS])
ax_c2.set_ylim(-0.75, len(MODS) - 0.3)
ax_c2.invert_yaxis()
ax_c2.set_xlim(-1.05, 1.05)
ax_c2.set_xlabel("recurrence after BCG, SD units\n(95% CI on the pooled estimate)")
ax_c2.set_title(f"Recurrence after BCG, 4 cohorts /\n{N_B2} patients — per-cohort signs oppose")
ax_c2.text(0.0, -0.52,
           "Filled diamond: pooled $\\beta$ from the mixed-effects\n"
           "model, in SD units. Open symbols: each cohort's\n"
           "Hedges' $g$, recurrent versus non-recurrent patients.",
           transform=ax_c2.transAxes, fontsize=6, color=GREY, va="top",
           ha="left", linespacing=1.35)
ax_c2.legend(handles=[Line2D([], [], marker="D", ms=4.0, ls="none", color=GREY,
                             label="mixed-effects pooled $\\beta$")]
             + [Line2D([], [], marker=mk, ms=3.0, ls="none", mfc="white", mec=GREY,
                       mew=0.8, label=c) for c, mk in CMARK.items()],
             loc="upper left", bbox_to_anchor=(0.0, -0.98), ncol=3, handletextpad=0.25,
             columnspacing=1.0, labelspacing=0.25, borderpad=0.0, fontsize=6)

# ---- (e) minimum detectable effect ---------------------------------------
ZA, ZB = norm.ppf(0.975), norm.ppf(0.80)
DES = [(f"GSE269877 single cell\n{N_NAIVE} vs {N_REC} libraries", N_NAIVE, N_REC,
        float(eff_a.cohens_d.abs().max())),
       ("GSE176178 bulk\n23 vs 17 patients", 23, 17, float(b1.g.abs().max())),
       (f"Recurrence after BCG\n4 cohorts, {N_B2} patients",
        int(b2.groupby("cohort").n_group1.first().sum()),
        int(b2.groupby("cohort").n_group2.first().sum()),
        float(mx.beta_exposed_sd_units.abs().max()))]
for i, (lab, n1, n2, obs) in enumerate(DES):
    mde = (ZA + ZB) * np.sqrt(1 / n1 + 1 / n2)
    ax_d.plot([0, mde], [i, i], color=GREY, lw=0.9, zorder=1)
    ax_d.plot([mde], [i], marker="o", ms=4.6, mfc="white", mec="black", mew=1.0,
              ls="none", zorder=3)
    ax_d.plot([obs], [i], marker="|", ms=9, mew=1.6, color="#C44E52", ls="none", zorder=3)
    ax_d.text(mde + 0.05, i, f"{mde:.2f}", fontsize=6, va="center", ha="left")
ax_d.set_yticks(range(len(DES)))
ax_d.set_yticklabels([d[0] for d in DES])
ax_d.set_ylim(-0.6, len(DES) - 0.4)
ax_d.invert_yaxis()
ax_d.set_xlim(0, 1.42)
ax_d.set_xlabel("standardized effect size (SD units)")
ax_d.set_title("What these designs could have seen")
ax_d.legend(handles=[
    Line2D([], [], marker="o", ms=4.6, ls="none", mfc="white", mec="black", mew=1.0,
           label="minimum detectable effect, 80% power"),
    Line2D([], [], marker="|", ms=9, mew=1.6, ls="none", color="#C44E52",
           label="largest effect actually observed")],
    loc="upper left", bbox_to_anchor=(0.0, -0.40), ncol=1, handletextpad=0.3,
    labelspacing=0.25, borderpad=0.0, fontsize=6)
MDES = [(ZA + ZB) * np.sqrt(1 / n1 + 1 / n2) for _, n1, n2, _ in DES]
ax_d.text(0.0, -0.78, "Two-sample normal approximation "
          "$d_{\\min}=(z_{0.975}+z_{0.80})\\sqrt{1/n_1+1/n_2}$,\n"
          "α = 0.05 two-sided. Every realized design was blind to effects "
          f"below\n{min(MDES):.2f}–{max(MDES):.2f} SD.",
          transform=ax_d.transAxes, fontsize=6, color=GREY, va="top", ha="left")

# ---- (f) cross-dataset sign concordance (hypothesis) ---------------------
cc = meta[meta.sign_concordant].sort_values("mean_cohens_d")
labs = []
for i, (_, rr) in enumerate(cc.iterrows()):
    name = rr.feature.replace("MODZ_", "")
    c = MODCOL.get(name, MODCOL.get(rr.module, "black"))
    ax_e.plot([rr.min_d, rr.max_d], [i, i], color=c, lw=0.9, zorder=2)
    ax_e.plot([rr.mean_cohens_d], [i], "o", ms=3.6, color=c, zorder=3)
    labs.append(f"{FLAT[name]} module" if name in MODCOL
                else ("Whole panel" if name == "panel_all" else name))
ax_e.axvline(0, color=GREY, lw=0.8, zorder=1)
ax_e.set_yticks(range(len(cc)))
ax_e.set_yticklabels(labs)
ax_e.set_ylim(-0.6, len(cc) - 0.4)
ax_e.set_xlim(-1.35, 1.35)
ax_e.set_xticks([-1, -0.5, 0, 0.5, 1])
ax_e.set_xlabel("Cohen's $d$ after BCG\n(mean of 3 datasets; bar = range)")
ax_e.set_title("HYPOTHESIS, not a finding:\n8 of 30 features agree in sign")
ax_e.text(0.0, -0.55, "Three small datasets (GSE269877,\nGSE322495, GSE270296); no feature\n"
          "is individually significant. Seven of\nthe eight point to LESS machinery\n"
          "after BCG — SYNE1 is the exception.",
          transform=ax_e.transAxes, fontsize=6, color=GREY, va="top", ha="left")

for ax, L, dx, dy in ((ax_a1, "a", -0.215, 1.26), (ax_b, "b", -0.300, 1.14),
                      (ax_c1, "c", -0.300, 1.22), (ax_c2, "d", -0.300, 1.22),
                      (ax_d, "e", -0.330, 1.18), (ax_e, "f", -0.330, 1.22)):
    ax.text(dx, dy, L, transform=ax.transAxes, fontsize=10, fontweight="bold",
            ha="left", va="top")

# the canvas is the layout: save it whole, exactly 180 mm wide
fig.savefig(OUT, dpi=300, facecolor="white", bbox_inches=fig.bbox_inches)
print("wrote", OUT)
print("MDE:", [(d[0].replace("\n", " "), round((ZA + ZB) * np.sqrt(1 / d[1] + 1 / d[2]), 3),
                round(d[3], 3)) for d in DES])
print("min q", Q_MIN, "n tests", N_TESTS, "concordant", len(cc),
      "panel-a q range", round(QA_LO, 3), round(QA_HI, 3))

fig.canvas.draw()          # re-draw so every extent is in the same renderer's units
r = fig.canvas.get_renderer()
texts = [(t, t.get_window_extent(r)) for t in fig.findobj(mpl.text.Text)
         if t.get_text().strip() and t.get_visible()]
ov = [(a.get_text()[:26], b.get_text()[:26]) for i, (a, ba) in enumerate(texts)
      for b, bb in texts[i + 1:]
      if ba.overlaps(bb) and a.get_rotation() == 0 and b.get_rotation() == 0]
oc = [t.get_text()[:28] for t, b in texts
      if b.x0 < -1 or b.y0 < -1 or b.x1 > fig.bbox.x1 + 1 or b.y1 > fig.bbox.y1 + 1]
print("text-text overlaps (unrotated):", ov)
print("outside canvas:", oc)
```
