## Supplementary material for "Mechanosensing machinery in human bladder tumors is a myeloid program": Analysis code: figure_style_helpers.py

```
# Minimal copy of the `figure-style` skill helpers used by the Project H figure scripts.
# Exported verbatim from the skill's kernel plugin so the scripts rerun standalone.
import matplotlib as mpl
import matplotlib.pyplot as plt
import numpy as np
META_GREY = '#888888'

def apply_figure_style(*, frame="open", font=None, sizes=(8, 7, 6), grid=False):
    """Set matplotlib rcParams for publication-grade output. Call once before plotting.

    This sets mechanics (role-mapped font-size ladder, outward ticks, frameless
    legends, 300-dpi save, Type-42 embedded fonts) — not a house aesthetic.
    Frame, font and the size ladder are parameters.

    frame : 'open' (bottom+left spines, default) | 'boxed' (all four) | 'none'
    font  : sans-serif family name; None = system default sans-serif
    sizes : (base, secondary, tick) — titles/axis-labels, legend/annotation, ticks
    grid  : whether to draw axes.grid (default False)
    """
    import matplotlib as mpl
    if frame not in ("open", "boxed", "none"):
        raise ValueError(f"frame must be 'open'|'boxed'|'none', got {frame!r}")

    try:
        import os, sys, glob, matplotlib.font_manager as fm
        fdir = os.path.join(os.environ.get("CONDA_PREFIX") or sys.prefix, "fonts")
        if os.path.isdir(fdir):
            known = {f.fname for f in fm.fontManager.ttflist}
            for f in glob.glob(os.path.join(fdir, "*.ttf")):
                if f not in known:
                    fm.fontManager.addfont(f)
    except Exception:
        pass
    base, secondary, tick = sizes
    boxed = (frame == "boxed")
    rc = {
        "font.family": "sans-serif",
        "font.size": base,
        "axes.labelsize": base,
        "axes.titlesize": base,
        "legend.fontsize": secondary,
        "xtick.labelsize": tick,
        "ytick.labelsize": tick,
        "axes.linewidth": 0.6,
        "xtick.direction": "out", "ytick.direction": "out",
        "xtick.major.size": 3, "ytick.major.size": 3,
        "xtick.major.width": 0.6, "ytick.major.width": 0.6,
        "axes.spines.top": boxed, "axes.spines.right": boxed,
        "axes.spines.left": frame != "none", "axes.spines.bottom": frame != "none",
        "axes.grid": bool(grid),
        "legend.frameon": False,
        "figure.dpi": 200,
        "savefig.dpi": 300,
        "savefig.bbox": "tight",
        "axes.titleweight": "normal",
        "axes.titlelocation": "left",
        "axes.labelweight": "normal",
        "lines.linewidth": 1.2,
        "patch.linewidth": 0.6,
        "pdf.fonttype": 42, "ps.fonttype": 42,
    }
    if font:
        rc["font.sans-serif"] = [font, "DejaVu Sans"]
    mpl.rcParams.update(rc)


def panel_letter(ax, letter, dx=-0.18, dy=1.02, case="lower", fontsize=None):
    """§5.7: bold panel letter outside top-left of axes. case ∈ {'lower','upper'}."""
    import matplotlib.pyplot as plt
    if fontsize is None:
        fontsize = plt.rcParams.get("font.size", 8) + 1
    s = letter.lower() if case == "lower" else letter.upper()
    ax.text(dx, dy, s, transform=ax.transAxes,
            fontweight="bold", fontsize=fontsize, va="bottom", ha="left")


def panel_crops(fig, dpi=None, pad_px=6, bbox_inches=None, pad_inches=None):
    """§9.2: pixel-space crop boxes for each lettered panel in the SAVED PNG.

    Returns ``{letter: (x0, y0, x1, y1)}`` in image-space pixels (origin
    top-left, matching ``host.view_image(path, crop=...)`` and PIL's
    ``Image.crop``). Panels are detected as bold single-character ``Text``
    objects placed by :func:`panel_letter`; each panel's crop is its axes'
    tightbbox mapped into the saved file's pixel space, padded by ``pad_px``.
    For §3.4 composites (abutting subplots sharing an axis, letter on the
    leftmost only) the crop unions in letterless ``sharex``/``sharey`` siblings
    on the same grid row/col so the whole composite is covered. When no axes
    carries a panel letter (standalone plot, or a figure-composer sub-agent),
    falls back to one crop per axes keyed by index.

    ``bbox_inches`` mirrors ``Figure.savefig`` semantics: ``None`` means
    *consult rcParams* (so under :func:`apply_figure_style` it resolves to
    ``'tight'``); pass an explicit ``Bbox`` only if you saved with one. The
    boxes are clamped to the saved image extent regardless.

        >>> fig.savefig("fig.png")            # bbox_inches='tight' via rcParams
        >>> for letter, box in panel_crops(fig).items():
        ...     host.view_image("fig.png", crop=box)
    """
    import matplotlib as mpl
    import matplotlib.text
    if dpi is None:
        dpi = mpl.rcParams.get("savefig.dpi", fig.dpi)
        if dpi == "figure":
            dpi = fig.dpi
    dpi = float(dpi)
    if bbox_inches is None:
        bbox_inches = mpl.rcParams.get("savefig.bbox")
    fig.canvas.draw()
    r = fig.canvas.get_renderer()

    if bbox_inches == "tight":
        if pad_inches is None:
            pad_inches = mpl.rcParams.get("savefig.pad_inches", 0.1)
        tb = fig.get_tightbbox(r).padded(pad_inches)
        ox_in, oy_in = tb.x0, tb.y0
        W_in, H_in = tb.width, tb.height
    elif isinstance(bbox_inches, mpl.transforms.BboxBase):
        ox_in, oy_in = bbox_inches.x0, bbox_inches.y0
        W_in, H_in = bbox_inches.width, bbox_inches.height
    else:
        ox_in, oy_in = 0.0, 0.0
        W_in, H_in = fig.get_size_inches()
    W_px, H_px = int(round(W_in * dpi)), int(round(H_in * dpi))
    lettered = {}
    for ax in fig.axes:
        for t in ax.findobj(matplotlib.text.Text):
            s = (t.get_text() or "").strip()
            if len(s) == 1 and s.isalpha() and t.get_fontweight() in ("bold", 700):
                lettered[ax] = s
                break


    if not lettered:
        lettered = {ax: str(i) for i, ax in enumerate(fig.axes)}
    out = {}
    for ax, letter in lettered.items():
        bbs = [ax.get_tightbbox(r)]


        ss = ax.get_subplotspec()
        for sib in fig.axes:
            if sib is ax or sib in lettered:
                continue
            ssib = sib.get_subplotspec()
            same_row = ss is None or ssib is None or ss.rowspan == ssib.rowspan
            same_col = ss is None or ssib is None or ss.colspan == ssib.colspan
            if ((ax.get_shared_y_axes().joined(ax, sib) and same_row)
                    or (ax.get_shared_x_axes().joined(ax, sib) and same_col)):
                bbs.append(sib.get_tightbbox(r))
        bb = mpl.transforms.Bbox.union(bbs)

        bx0 = (bb.x0 / fig.dpi - ox_in) * dpi
        bx1 = (bb.x1 / fig.dpi - ox_in) * dpi
        by0 = H_px - (bb.y1 / fig.dpi - oy_in) * dpi
        by1 = H_px - (bb.y0 / fig.dpi - oy_in) * dpi
        out[letter] = (
            max(int(bx0) - pad_px, 0),
            max(int(by0) - pad_px, 0),
            min(int(bx1) + pad_px, W_px),
            min(int(by1) + pad_px, H_px),
        )
    return out


# ---------------------------------------------------------------- Project H house terms
# One spelling and one order for the five panel modules, matching Table 1 and the text.
# Figure scripts must take labels from here, never spell them inline.
MOD_ORDER = ["channels", "yap_targets", "adhesome", "nuclear", "galectins"]
MOD_LABEL = {"channels": "Channels", "yap_targets": "YAP targets", "adhesome": "Adhesome",
             "nuclear": "Nuclear mechanics", "galectins": "Galectins"}
MOD_LABEL_LC = {k: (v[0].lower() + v[1:]) for k, v in MOD_LABEL.items()}
MOD_LABEL_WRAP = {"channels": "Channels", "yap_targets": "YAP\ntargets", "adhesome": "Adhesome",
                  "nuclear": "Nuclear\nmechanics", "galectins": "Galectins"}


def fmt_p(p, sig=2):
    """p-value for a figure: 0.45, 8.2 x 10^-3 (as a unicode superscript), 2 x 10^-26.

    One format everywhere; no 3e-04 program output, no mixture of decimals and
    exponentials within a figure."""
    import math
    if p is None or not math.isfinite(p):
        return "n/a"
    if p >= 0.01:
        s = f"{p:.2g}"
        return s.rstrip("0").rstrip(".") if "." in s else s
    e = int(math.floor(math.log10(p)))
    m = round(p / 10 ** e, max(0, sig - 1))
    if m >= 10:                      # 9.96e-3 -> 1.0e-2, not "10 x 10^-3"
        m, e = m / 10.0, e + 1
        m = round(m, max(0, sig - 1))
    ms = f"{m:.{max(0, sig - 1)}f}".rstrip("0").rstrip(".")
    sup = str(abs(e)).translate(str.maketrans("0123456789", "\u2070\u00b9\u00b2\u00b3\u2074\u2075\u2076\u2077\u2078\u2079"))
    return f"{ms} \u00d7 10\u207b{sup}"
```
