## Supplementary material for "Mechanosensing machinery in human bladder tumors is a myeloid program": Analysis code: 01_module_scores.py

```
"""Step 1 — within-cohort z-scores and 5 module scores, at sample and patient level."""
import os
import sys

import numpy as np
import pandas as pd

sys.path.insert(0, os.path.dirname(os.path.abspath(__file__)))
import hb_lib as H

panel = H.load_panel()
mf = H.load_manifest()
samples = H.add_patient_ids(H.load_samples())
drop = H.overlap_drop_gsms()
keys = H.retained_matrix_keys()

print("retained matrices:", len(keys))

meta_cols = ["cohort", "gsm", "sample_title", "platform_id", "tissue_type", "stage_raw",
             "stage_group", "grade_raw", "grade_group", "bcg_status", "outcome_recurrence",
             "outcome_progression", "outcome_survival_time", "outcome_survival_event",
             "sex", "age", "patient_id", "patient_id_source", "patient_id_rule"]

z_long, score_rows, cov_rows, cons_rows = [], [], [], []

for key in keys:
    row = mf.loc[mf["matrix_key"] == key].iloc[0]
    X = H.load_matrix(key)
    cols = [c for c in X.columns if c not in drop and c not in H.EXCLUDE_GSM]
    X = X[cols]
    present = [g for g in panel["symbol"] if g in X.index]
    missing = [g for g in panel["symbol"] if g not in X.index]
    Xp = X.loc[present].astype(float)
    # within-cohort z per gene across that matrix's retained samples
    mu = Xp.mean(axis=1)
    sd = Xp.std(axis=1, ddof=1)
    flat = sd[(sd == 0) | sd.isna()].index.tolist()
    Z = Xp.sub(mu, axis=0).div(sd.replace(0, np.nan), axis=0)

    cov_rows.append(dict(matrix_key=key, cohort=row["accession"], platform=row["platform"],
                         n_samples_retained=len(cols), n_panel_present=len(present),
                         n_panel_flat_zero_variance=len(flat),
                         panel_present=";".join(present), panel_missing=";".join(missing),
                         panel_flat=";".join(flat), transform=row["transform"]))

    zl = Z.stack(future_stack=True).rename("z").reset_index()
    zl.columns = ["symbol", "gsm", "z"]
    zl["log2_value"] = Xp.stack(future_stack=True).reindex(
        pd.MultiIndex.from_arrays([zl["symbol"], zl["gsm"]])).values
    zl.insert(0, "matrix_key", key)
    zl.insert(1, "cohort", row["accession"])
    z_long.append(zl)

    sc = pd.DataFrame(index=Z.columns)
    for m in H.MODULES:
        genes = [g for g in panel.loc[panel["module"] == m, "symbol"] if g in Z.index]
        if genes:
            sub = Z.loc[genes]
            sc[f"score_{m}"] = sub.mean(axis=0, skipna=True)
            sc[f"ngenes_{m}"] = int(sub.notna().all(axis=1).sum()) if False else sub.notna().sum(axis=0).max()
            # internal consistency: mean pairwise Spearman among that module's genes
            if len(genes) > 1:
                cm = sub.T.corr(method="spearman").values
                iu = np.triu_indices(len(genes), 1)
                cons_rows.append(dict(matrix_key=key, cohort=row["accession"], module=m,
                                      n_genes=len(genes), n_samples=sub.shape[1],
                                      mean_pairwise_spearman=float(np.nanmean(cm[iu]))))
        else:
            sc[f"score_{m}"] = np.nan
            sc[f"ngenes_{m}"] = 0
    sc.index.name = "gsm"
    sc = sc.reset_index()
    sc.insert(0, "matrix_key", key)
    score_rows.append(sc)
    print(f"  {key:26s} n={len(cols):4d} panel={len(present)}/24 flat={len(flat)}")

Z_long = pd.concat(z_long, ignore_index=True)
S = pd.concat(score_rows, ignore_index=True)
S = S.merge(samples[meta_cols], on="gsm", how="left")
assert S["cohort"].notna().all(), "unmatched GSM in samples.csv"
S = S[["matrix_key"] + meta_cols + [c for c in S.columns if c.startswith(("score_", "ngenes_"))]]

cov = pd.DataFrame(cov_rows)
cons = pd.DataFrame(cons_rows)

# ---- patient level: plain mean of all of that patient's samples (as specified)
scorecols = [f"score_{m}" for m in H.MODULES]
agg = {c: (c, "mean") for c in scorecols}
P = (S.groupby(["matrix_key", "cohort", "patient_id"], as_index=False)
       .agg(n_samples=("gsm", "size"), **agg))
first = (S.sort_values("gsm").groupby(["matrix_key", "cohort", "patient_id"], as_index=False)
           .agg({c: "first" for c in ["patient_id_source", "stage_group", "tissue_type",
                                      "grade_group", "bcg_status", "sex", "age",
                                      "outcome_recurrence", "outcome_progression",
                                      "outcome_survival_time", "outcome_survival_event"]}))
P = P.merge(first, on=["matrix_key", "cohort", "patient_id"])
P["n_stage_groups"] = (S.groupby(["matrix_key", "cohort", "patient_id"])["stage_group"]
                        .nunique().reindex(
                            pd.MultiIndex.from_frame(P[["matrix_key", "cohort", "patient_id"]])).values)

# ---- patient x analysis-stratum level: one observation per patient per
# (tissue_type, stage_group) cell.  This is the unit used for every contrast, so that
# paired designs (e.g. GSE293398 tumour+normal from one patient, GSE128959 primary and
# progression tumours from one patient) are not averaged across the contrast groups.
PS = (S.groupby(["matrix_key", "cohort", "patient_id", "tissue_type", "stage_group"],
                as_index=False)
        .agg(n_samples=("gsm", "size"), **agg))
PS = PS.merge(first.drop(columns=["stage_group", "tissue_type"]),
              on=["matrix_key", "cohort", "patient_id"], how="left")

os.makedirs(H.RES, exist_ok=True)
S.to_csv(os.path.join(H.RES, "module_scores_sample.csv"), index=False)
P.to_csv(os.path.join(H.RES, "module_scores_patient.csv"), index=False)
PS.to_csv(os.path.join(H.RES, "module_scores_patient_stratum.csv"), index=False)
Z_long.to_csv(os.path.join(H.RES, "gene_zscores_sample.csv.gz"), index=False)
cov.to_csv(os.path.join(H.RES, "cohort_panel_coverage_retained.csv"), index=False)
cons.to_csv(os.path.join(H.RES, "module_internal_consistency.csv"), index=False)

print("\nsamples:", len(S), " patients:", len(P), " patient-strata:", len(PS),
      " gene-z rows:", len(Z_long))
print("\nreplication collapsed (n samples > n patients):")
rep = S.groupby("cohort").agg(n_samples=("gsm", "size"), n_patients=("patient_id", "nunique"),
                              src=("patient_id_source", "first"))
print(rep[rep.n_samples != rep.n_patients].to_string())
print("\nstage_group x matrix (patient-stratum units):")
print(pd.crosstab(PS["matrix_key"], PS["stage_group"]).to_string())
```
