## Supplementary material for "Mechanosensing machinery in human bladder tumors is a myeloid program": Analysis code: 02_stage_meta.py

```
"""Step 2 — stage axis: per-cohort Hedges' g + DerSimonian-Laird random-effects pooling.

Contrasts: T2plus vs Ta, T1 vs Ta, tumour vs normal.
Unit of analysis: one observation per patient per contrast group (paired designs keep
both members of the pair).  Stage contrasts use only samples whose stage_raw states a
single T category (see hb_lib.stage_label_quality); a sensitivity arm adds the cohorts
whose Ta label is an unresolved 'Ta/T1' NMIBC label.
"""
import os
import sys

import numpy as np
import pandas as pd

sys.path.insert(0, os.path.dirname(os.path.abspath(__file__)))
import hb_lib as H

MIN_PER_GROUP = 3
SCORE = [f"score_{m}" for m in H.MODULES]
panel = H.load_panel()
GENES = panel["symbol"].tolist()

S = pd.read_csv(os.path.join(H.RES, "module_scores_sample.csv"))
S = H.add_stage_quality(S)
Z = pd.read_csv(os.path.join(H.RES, "gene_zscores_sample.csv.gz"))
Zw = Z.pivot_table(index="gsm", columns="symbol", values="z")
S = S.merge(Zw, left_on="gsm", right_index=True, how="left")
VARS = SCORE + [g for g in GENES if g in Zw.columns]

S.loc[S["stage_label_quality"] == "excluded", "stage_group"] = "other_NA"

CONTRASTS = {
    "T2plus_vs_Ta":    ("stage_group", "T2plus", "Ta"),
    "T1_vs_Ta":        ("stage_group", "T1", "Ta"),
    "tumour_vs_normal": ("tissue_type", "tumour", "normal"),
}

def per_cohort(arm_name, strict):
    rows = []
    for cname, (field, g1, g2) in CONTRASTS.items():
        d = S.copy()
        if field == "stage_group" and strict:
            d = d[d["stage_label_quality"] == "stated"]
        d = d[d[field].isin([g1, g2])]
        # one observation per patient per contrast group
        d = H.collapse(d, ["matrix_key", "cohort", "patient_id", field], scorecols=VARS)
        for key, sub in d.groupby("matrix_key"):
            a = sub[sub[field] == g1]
            b = sub[sub[field] == g2]
            if len(a) < MIN_PER_GROUP or len(b) < MIN_PER_GROUP:
                continue
            for v in VARS:
                g, var, n1, n2 = H.hedges_g(a[v], b[v])
                rows.append(dict(arm=arm_name, contrast=cname, matrix_key=key,
                                 cohort=sub["cohort"].iloc[0],
                                 level="module" if v.startswith("score_") else "gene",
                                 variable=v.replace("score_", ""),
                                 n_group1=n1, n_group2=n2, g=g, var_g=var,
                                 se_g=np.sqrt(var) if np.isfinite(var) else np.nan))
    return pd.DataFrame(rows)


def pool(per):
    prows, loorows = [], []
    for (arm, cname, lvl, v), sub in per.groupby(["arm", "contrast", "level", "variable"]):
        sub = sub.dropna(subset=["g", "var_g"])
        r = H.dl_pool(sub["g"], sub["var_g"], sub["matrix_key"].tolist())
        r.update(arm=arm, contrast=cname, level=lvl, variable=v,
                 n_group1_total=int(sub["n_group1"].sum()),
                 n_group2_total=int(sub["n_group2"].sum()))
        prows.append(r)
        if len(sub) >= 2:
            for l in H.dl_pool_loo(sub["g"].tolist(), sub["var_g"].tolist(),
                                   sub["matrix_key"].tolist()):
                l.update(arm=arm, contrast=cname, level=lvl, variable=v)
                loorows.append(l)
    P = pd.DataFrame(prows)
    for (arm, cname, lvl), idx in P.groupby(["arm", "contrast", "level"]).groups.items():
        P.loc[idx, "p_fdr_within_contrast_level"] = H.bh_fdr(P.loc[idx, "p"])
    return P, pd.DataFrame(loorows)


per_strict = per_cohort("primary_stated_stage_only", True)
per_sens = per_cohort("sensitivity_incl_unresolved_Ta", False)
per = pd.concat([per_strict, per_sens], ignore_index=True)
P, LOO = pool(per)

front = ["arm", "contrast", "level", "variable"]
per = per[front + [c for c in per.columns if c not in front]]
P = P[front + ["k", "pooled", "se", "ci_low", "ci_high", "p", "p_fdr_within_contrast_level",
               "tau2", "I2", "Q", "Q_df", "Q_p", "n_group1_total", "n_group2_total", "cohorts"]]
P = P.rename(columns={"pooled": "pooled_g", "se": "se_pooled_g"})
LOO = LOO[front + ["left_out", "k", "pooled", "ci_low", "ci_high", "p", "tau2", "I2"]]
LOO = LOO.rename(columns={"pooled": "pooled_g_loo"})

per.to_csv(os.path.join(H.RES, "stage_effectsizes_per_cohort.csv"), index=False)
P.to_csv(os.path.join(H.RES, "stage_meta_pooled.csv"), index=False)
LOO.to_csv(os.path.join(H.RES, "stage_meta_leave_one_out.csv"), index=False)

q = P[(P.arm == "primary_stated_stage_only") & (P.level == "module")]
print(q.round(3).to_string(index=False))
print("\nper-cohort rows:", len(per), " pooled rows:", len(P), " LOO rows:", len(LOO))
print("\nstage label quality (retained samples):")
print(S["stage_label_quality"].value_counts().to_string())
print(S[S.stage_label_quality == "ambiguous"].groupby("cohort").size().to_string())
```
