## Supplementary material for "Mechanosensing machinery in human bladder tumors is a myeloid program": Analysis code: 02b_paired_tumour_normal.py

```
"""Step 2b — paired tumour vs adjacent-normal, GSE293398 only.

The pooled unpaired tumour-vs-normal estimate in step 2 has I^2 = 83-96 %, driven by the
two GSE19915 two-colour array matrices with 7-8 normals each.  GSE293398 is the only cohort
with a true matched design (title '<patient><s|g>': s = normal bladder, g = tumour), so the
paired contrast is reported separately rather than pooled.
"""
import os
import sys

import numpy as np
import pandas as pd
from scipy import stats as sps

sys.path.insert(0, os.path.dirname(os.path.abspath(__file__)))
import hb_lib as H

SCORE = [f"score_{m}" for m in H.MODULES]
panel = H.load_panel()

S = pd.read_csv(os.path.join(H.RES, "module_scores_sample.csv"))
Z = pd.read_csv(os.path.join(H.RES, "gene_zscores_sample.csv.gz"))
Zw = Z[Z.matrix_key == "GSE293398"].pivot_table(index="gsm", columns="symbol", values="z")
S = S.merge(Zw, left_on="gsm", right_index=True, how="left")
VARS = SCORE + [g for g in panel["symbol"] if g in Zw.columns]

d = S[(S.matrix_key == "GSE293398") & (S.tissue_type.isin(["tumour", "normal"]))].copy()
d = H.collapse(d, ["patient_id", "tissue_type"], scorecols=VARS)
w = d.pivot(index="patient_id", columns="tissue_type", values=VARS)

rows = []
for v in VARS:
    a = w[(v, "tumour")]
    b = w[(v, "normal")]
    ok = a.notna() & b.notna()
    diff = (a - b)[ok]
    n = int(ok.sum())
    if n < 5:
        continue
    t, p = sps.ttest_rel(a[ok], b[ok])
    sd = diff.std(ddof=1)
    dz = diff.mean() / sd if sd > 0 else np.nan            # Cohen's d_z (paired)
    se_dz = np.sqrt(1.0 / n + dz ** 2 / (2 * n)) if np.isfinite(dz) else np.nan
    wst, wp = sps.wilcoxon(a[ok], b[ok]) if n >= 6 else (np.nan, np.nan)
    rows.append(dict(cohort="GSE293398", design="matched tumour / adjacent normal",
                     level="module" if v.startswith("score_") else "gene",
                     variable=v.replace("score_", ""), n_pairs=n,
                     mean_tumour_minus_normal_z=float(diff.mean()),
                     sd_of_differences=float(sd), cohens_dz=float(dz),
                     se_dz=float(se_dz), ci_low=float(dz - 1.96 * se_dz),
                     ci_high=float(dz + 1.96 * se_dz),
                     p_paired_t=float(p), p_wilcoxon=float(wp)))
P = pd.DataFrame(rows)
for lvl, idx in P.groupby("level").groups.items():
    P.loc[idx, "p_fdr_within_level"] = H.bh_fdr(P.loc[idx, "p_paired_t"])
P.to_csv(os.path.join(H.RES, "paired_tumour_normal_GSE293398.csv"), index=False)
print(P[P.level == "module"].round(3).to_string(index=False))
print("\nn pairs:", P.n_pairs.max())
```
