## Supplementary material for "Mechanosensing machinery in human bladder tumors is a myeloid program": Analysis code: 03_bcg_axis.py

```
"""Step 3 — BCG axis in bulk cohorts.

Four contrasts, each explicitly labelled by what the submitter actually annotated:

  B1 bcg_response_durable      GSE176178 only.  TRUE per-sample durable-response call
                               (17 responders / 23 non-responders).
  B2 recurrence_after_BCG      per-sample recurrence flag inside a BCG-treated cohort.
                               GSE176178 is NOT in this arm.  GSE294705 / GSE294703 carry
                               BCG only as a COHORT-LEVEL statement, so this is a
                               surrogate for BCG failure, not a response call.
  B3 bcg_exposed_vs_unexposed  GSE199471 (post-BCG/recurrent vs primary, paired within 14
                               cases, per-sample) and GSE295809 (BCG vs mitomycin, n=22 vs
                               3 - the comparator received intravesical mitomycin, it is
                               NOT a treatment-naive comparator).
  B4 bcg_maintenance_vs_not    GSE154261 discovery arm, per-sample `maintenance_bcg`
                               (47 maintenance / 25 induction-only), all BCG-treated.

Cohorts whose BCG status is cohort-level only and which therefore contribute NO contrast
are listed in bcg_annotation_provenance.csv.
"""
import os
import sys
import json
import warnings

import numpy as np
import pandas as pd

sys.path.insert(0, os.path.dirname(os.path.abspath(__file__)))
import hb_lib as H

SCORE = [f"score_{m}" for m in H.MODULES]
S = pd.read_csv(os.path.join(H.RES, "module_scores_sample.csv"))

det = json.load(open(os.path.join(H.BASE, "数据", "_audit_geo_detail.json")))["det"]
CH = {}
for acc, rec in det.items():
    for smp in rec.get("samples", []):
        CH[smp["accession"]] = {c["tag"]: c["value"] for c in smp.get("characteristics", [])}


def ch(gsm, tag):
    return CH.get(gsm, {}).get(tag)


S["c_bcg_response"] = [ch(g, "bcg response") for g in S["gsm"]]
S["c_disease_state"] = [ch(g, "disease state") for g in S["gsm"]]
S["c_treatment"] = [ch(g, "treatment") for g in S["gsm"]]
S["c_recur_status"] = [ch(g, "recurrence status") for g in S["gsm"]]
S["c_recur2"] = [ch(g, "recurrence(2>=)") for g in S["gsm"]]
S["c_maint"] = [ch(g, "maintenance_bcg") for g in S["gsm"]]
S["c_recur154"] = [ch(g, "recurrence") for g in S["gsm"]]

ARMS = []   # (contrast, matrix_key, group1_label, group2_label, boolean series g1, g2, provenance)

m = S["matrix_key"] == "GSE176178"
ARMS.append(("B1_bcg_response_durable", "GSE176178", "non_durable", "durable_responder",
             m & (S.c_bcg_response == "No"), m & (S.c_bcg_response == "Yes"),
             "per-sample BCG durable-response call stated by submitter"))

for key, g1m, g2m, prov in [
    ("GSE294705", S.c_recur2 == "Yes", S.c_recur2 == "No",
     "per-sample recurrence(>=2) flag; BCG stated at COHORT level only"),
    ("GSE294703", S.c_recur2 == "Yes", S.c_recur2 == "No",
     "per-sample recurrence(>=2) flag; BCG stated at COHORT level only"),
    ("GSE295809", (S.c_recur_status == "Recurrent") & (S.c_treatment == "BCG"),
     (S.c_recur_status == "Non-recurrent") & (S.c_treatment == "BCG"),
     "per-sample recurrence status, restricted to the per-sample BCG-treated subset"),
    ("GSE154261_discovery73", S.c_recur154 == "1", S.c_recur154 == "0",
     "per-sample recurrence flag; whole discovery arm per-sample annotated BCG-treated"),
]:
    mk = S["matrix_key"] == key
    ARMS.append(("B2_recurrence_after_BCG", key, "recurred", "not_recurred",
                 mk & g1m, mk & g2m, prov))

mk = S["matrix_key"] == "GSE199471"
ARMS.append(("B3_bcg_exposed_vs_unexposed", "GSE199471", "post_BCG_or_recurrent", "primary_naive",
             mk & S.c_disease_state.isin(["Post-treatment", "Recurrent tumor"]),
             mk & (S.c_disease_state == "Primary tumor"),
             "per-sample disease state; paired within 14 cases"))
mk = S["matrix_key"] == "GSE295809"
ARMS.append(("B3_bcg_exposed_vs_unexposed", "GSE295809", "BCG", "mitomycin",
             mk & (S.c_treatment == "BCG"), mk & (S.c_treatment == "mitomycin"),
             "per-sample treatment agent; comparator is MITOMYCIN, not treatment-naive"))

mk = S["matrix_key"] == "GSE154261_discovery73"
ARMS.append(("B4_bcg_maintenance_vs_not", "GSE154261_discovery73", "maintenance", "induction_only",
             mk & (S.c_maint == "1"), mk & (S.c_maint == "0"),
             "per-sample maintenance_bcg flag, all BCG-treated"))

# ---------------------------------------------------------------- per-cohort effects
rows, long_rows = [], []
for contrast, key, l1, l2, m1, m2, prov in ARMS:
    a = S[m1].copy(); a["grp"] = l1
    b = S[m2].copy(); b["grp"] = l2
    both = pd.concat([a, b])
    both = H.collapse(both, ["matrix_key", "cohort", "patient_id", "grp"], scorecols=SCORE)
    A = both[both.grp == l1]; B = both[both.grp == l2]
    for v in SCORE:
        g, var, n1, n2 = H.hedges_g(A[v], B[v])
        rows.append(dict(contrast=contrast, matrix_key=key, cohort=key.split("_")[0],
                         group1=l1, group2=l2, module=v.replace("score_", ""),
                         n_group1=n1, n_group2=n2, g=g, var_g=var,
                         se_g=np.sqrt(var) if np.isfinite(var) else np.nan,
                         annotation_provenance=prov,
                         bcg_label_level=("per-sample" if "COHORT level" not in prov else "cohort-level BCG + per-sample recurrence")))
    tmp = both.copy(); tmp["contrast"] = contrast
    long_rows.append(tmp)

PC = pd.DataFrame(rows)
LONG = pd.concat(long_rows, ignore_index=True)

# ---------------------------------------------------------------- mixed-effects pooling
# Only B2 and B3 have >1 contributing cohort.  Module score is re-standardised within
# cohort so the fixed-effect coefficient is in within-cohort SD units.
import statsmodels.formula.api as smf

mix_rows = []
for contrast in ["B2_recurrence_after_BCG", "B3_bcg_exposed_vs_unexposed"]:
    sub = LONG[LONG.contrast == contrast].copy()
    nk = sub["matrix_key"].nunique()
    for v in SCORE:
        dd = sub[["matrix_key", "grp", v]].dropna().copy()
        dd["y"] = dd.groupby("matrix_key")[v].transform(lambda x: (x - x.mean()) / x.std(ddof=1))
        ref = sorted(dd["grp"].unique())
        g1 = [x for x in ref if x in ("recurred", "post_BCG_or_recurrent", "BCG")]
        dd["exposed"] = dd["grp"].isin(g1).astype(int)
        if nk < 2:
            continue
        with warnings.catch_warnings():
            warnings.simplefilter("ignore")
            try:
                fit = smf.mixedlm("y ~ exposed", dd, groups=dd["matrix_key"]).fit(reml=True)
                mix_rows.append(dict(contrast=contrast, module=v.replace("score_", ""),
                                     n_cohorts=nk, n_obs=len(dd),
                                     beta_exposed_sd_units=float(fit.params["exposed"]),
                                     se=float(fit.bse["exposed"]),
                                     ci_low=float(fit.conf_int().loc["exposed", 0]),
                                     ci_high=float(fit.conf_int().loc["exposed", 1]),
                                     p=float(fit.pvalues["exposed"]),
                                     cohort_var=float(fit.cov_re.iloc[0, 0]),
                                     model="MixedLM y ~ exposed + (1|cohort), REML",
                                     cohorts="|".join(sorted(dd.matrix_key.unique()))))
            except Exception as e:
                mix_rows.append(dict(contrast=contrast, module=v.replace("score_", ""),
                                     n_cohorts=nk, n_obs=len(dd), model=f"FAILED: {e}"))
MIX = pd.DataFrame(mix_rows)

# DL pooling of the same per-cohort g, as a cross-check for the >1-cohort contrasts
pool_rows = []
for (contrast, mod), sub in PC.groupby(["contrast", "module"]):
    sub = sub.dropna(subset=["g", "var_g"])
    if len(sub) < 1:
        continue
    r = H.dl_pool(sub["g"], sub["var_g"], sub["matrix_key"].tolist())
    r.update(contrast=contrast, module=mod,
             pooling_valid=("yes" if len(sub) > 1 else "single cohort - no pooling"))
    pool_rows.append(r)
POOL = pd.DataFrame(pool_rows).rename(columns={"pooled": "pooled_g"})

# ---------------------------------------------------------------- provenance table
prov_rows = [
    dict(cohort="GSE176178", bcg_annotation="per-sample durable-response call (Yes/No)",
         contrast_contributed="B1 (responder vs non-responder)", n_samples_deposited=40, n_samples_retained=40,
         usable_as_per_sample_result="yes"),
    dict(cohort="GSE199471", bcg_annotation="per-sample disease state (primary / recurrent / post-treatment)",
         contrast_contributed="B3 (BCG-exposed vs primary)", n_samples_deposited=28, n_samples_retained=28, usable_as_per_sample_result="yes"),
    dict(cohort="GSE295809", bcg_annotation="per-sample treatment agent (BCG n=22 / mitomycin n=3) + per-sample recurrence status",
         contrast_contributed="B2, B3", n_samples_deposited=25, n_samples_retained=25,
         usable_as_per_sample_result="yes, but the B3 comparator is mitomycin-treated, not naive, and n=3"),
    dict(cohort="GSE154261_discovery73", bcg_annotation="per-sample BCG + per-sample maintenance_bcg + per-sample recurrence",
         contrast_contributed="B2, B4", n_samples_deposited=99, n_samples_retained=73, note_arm="discovery arm 73 of 99", usable_as_per_sample_result="yes"),
    dict(cohort="GSE294705", bcg_annotation="BCG stated for the whole cohort in the series summary; no per-sample tag. Per-sample recurrence(>=2) flag only.",
         contrast_contributed="B2 (surrogate)", n_samples_deposited=94, n_samples_retained=94,
         usable_as_per_sample_result="NO for BCG exposure; the recurrence flag is per-sample"),
    dict(cohort="GSE294703", bcg_annotation="BCG stated for the whole cohort in the series summary; no per-sample tag. Per-sample recurrence(>=2) flag only.",
         contrast_contributed="B2 (surrogate)", n_samples_deposited=45, n_samples_retained=39,
         note_arm="6 of the 45 are duplicates of GSE294705 and were dropped per the Phase-1 overlap recommendation",
         usable_as_per_sample_result="NO for BCG exposure; the recurrence flag is per-sample"),
    dict(cohort="GSE244895", bcg_annotation="per-sample primary vs BCG (13/22) - EXCLUDED from all panel statistics by lead decision (matrix pre-filtered to 4,640 genes, 4/24 panel genes)",
         contrast_contributed="none", n_samples_deposited=35, n_samples_retained=0, usable_as_per_sample_result="not analysed"),
    dict(cohort="GSE37815", bcg_annotation="intravesical therapy Yes/No, agent not named",
         contrast_contributed="none", n_samples_deposited=24, n_samples_retained=23, usable_as_per_sample_result="no"),
]
PROV = pd.DataFrame(prov_rows)

PC.to_csv(os.path.join(H.RES, "bcg_effectsizes_per_cohort.csv"), index=False)
MIX.to_csv(os.path.join(H.RES, "bcg_mixed_effects.csv"), index=False)
POOL.to_csv(os.path.join(H.RES, "bcg_meta_pooled.csv"), index=False)
PROV.to_csv(os.path.join(H.RES, "bcg_annotation_provenance.csv"), index=False)

print(PC[["contrast", "matrix_key", "module", "n_group1", "n_group2", "g", "se_g"]].round(3).to_string(index=False))
print("\nMIXED:\n", MIX.round(3).to_string(index=False) if len(MIX) else "none")
```
