## Supplementary material for "Mechanosensing machinery in human bladder tumors is a myeloid program": Analysis code: 04_deconv_immune.py

```
"""Step 4 — immune deconvolution and module x immune correlation.

Two open, published estimators, both computed from the cached log2 matrices:

  MCP-counter (Becht et al., Genome Biol 2016) — 10 populations, the arithmetic mean of
  the log2 expression of that population's transcriptomic markers.  Marker table taken
  verbatim from the authors' repository (Signatures/genes.txt, 111 markers, sha256 in
  _resources/).

  ESTIMATE (Yoshihara et al., Nat Commun 2013) — ImmuneScore / StromalScore / ESTIMATEScore,
  single-sample GSEA (Barbie et al. 2009 formulation, weight = rank^0.25, enrichment score
  normalised by the range across that cohort's samples) over the published 141-gene immune
  and stromal signatures, read from the package data file SI_geneset.rda.

Panel genes are REMOVED from the immune/stromal signatures and from the MCP-counter marker
lists before scoring, so that no module-vs-immune correlation can be produced by a gene
being on both sides.  Removals are logged in deconvolution_signature_overlap.csv.

Correlation: within each cohort, Spearman of each module score against each immune estimate,
partialled out for stage_group (rank-residual method).  Restricted to tumour samples.
Unit = patient (one row per patient per stage stratum).  Pooled across cohorts with
DerSimonian-Laird random effects on Fisher-z.
"""
import os
import sys

import numpy as np
import pandas as pd
from scipy import stats as sps

sys.path.insert(0, os.path.dirname(os.path.abspath(__file__)))
import hb_lib as H

RESX = os.path.join(H.RES, "_resources")
ALPHA = 0.25
SCORE = [f"score_{m}" for m in H.MODULES]
panel = H.load_panel()
PANEL_GENES = set(panel["symbol"])

# ------------------------------------------------------------------ signatures
mcp = pd.read_csv(os.path.join(RESX, "MCPcounter_genes.txt"), sep="\t")
MCP = {pop: sorted(set(g["HUGO symbols"])) for pop, g in mcp.groupby("Cell population")}

import pyreadr
si = pyreadr.read_r(os.path.join(RESX, "ESTIMATE_SI_geneset.rda"))["SI_geneset"]
EST = {}
for name in si.index:
    vals = [v for v in si.loc[name].tolist()[1:] if isinstance(v, str) and v]
    EST[name] = sorted(set(vals))

ov_rows = []
for pop, genes in list(MCP.items()):
    rm = sorted(set(genes) & PANEL_GENES)
    if rm:
        MCP[pop] = [g for g in genes if g not in PANEL_GENES]
    ov_rows.append(dict(signature_set="MCPcounter", population=pop, n_genes_published=len(genes),
                        n_panel_genes_removed=len(rm), panel_genes_removed=";".join(rm),
                        n_genes_used=len(MCP[pop])))
for name, genes in list(EST.items()):
    rm = sorted(set(genes) & PANEL_GENES)
    if rm:
        EST[name] = [g for g in genes if g not in PANEL_GENES]
    ov_rows.append(dict(signature_set="ESTIMATE", population=name, n_genes_published=len(genes),
                        n_panel_genes_removed=len(rm), panel_genes_removed=";".join(rm),
                        n_genes_used=len(EST[name])))
OV = pd.DataFrame(ov_rows)
print(OV.to_string(index=False))


# ------------------------------------------------------------------ ssGSEA
def ssgsea(X, gene_set, alpha=ALPHA):
    """Barbie et al. single-sample GSEA enrichment score per column of X (genes x samples).
    Returns the raw ES; normalisation by the across-sample range is done by the caller."""
    genes = [g for g in gene_set if g in X.index]
    if len(genes) < 5:
        return None, len(genes)
    V = X.to_numpy(dtype=float)
    n, m = V.shape
    R = np.apply_along_axis(sps.rankdata, 0, V)              # ranks within each sample
    idx = np.argsort(-R, axis=0)                              # descending rank order
    inset = X.index.isin(genes).astype(float)
    IN = inset[idx]                                           # n x m
    W = np.take_along_axis(R, idx, axis=0) ** alpha
    num = np.cumsum(W * IN, axis=0)
    den = num[-1, :]
    P_hit = num / np.where(den == 0, np.nan, den)
    P_miss = np.cumsum(1.0 - IN, axis=0) / (n - len(genes))
    es = np.sum(P_hit - P_miss, axis=0)
    return pd.Series(es, index=X.columns), len(genes)


# ------------------------------------------------------------------ per cohort scoring
keys = H.retained_matrix_keys()
drop = H.overlap_drop_gsms()
est_rows, cov_rows = [], []
for key in keys:
    X = H.load_matrix(key)
    X = X[[c for c in X.columns if c not in drop and c not in H.EXCLUDE_GSM]].astype(float)
    X = X[~X.index.duplicated()]
    out = pd.DataFrame(index=X.columns)
    for pop, genes in MCP.items():
        pres = [g for g in genes if g in X.index]
        # official MCP-counter keeps single-marker populations (CD8 T cells = CD8B only)
        out["MCP_" + pop.replace(" ", "_")] = X.loc[pres].mean(axis=0) if len(pres) >= 1 else np.nan
        cov_rows.append(dict(matrix_key=key, estimator="MCPcounter", population=pop,
                             n_markers_used=len(pres), n_markers_expected=len(genes)))
    for name, genes in EST.items():
        es, ng = ssgsea(X, genes)
        col = "ESTIMATE_" + ("ImmuneScore" if name.startswith("Immune") else "StromalScore")
        if es is None:
            out[col] = np.nan
        else:
            rng = es.max() - es.min()
            out[col] = es / rng if rng > 0 else np.nan
        cov_rows.append(dict(matrix_key=key, estimator="ESTIMATE", population=name,
                             n_markers_used=ng, n_markers_expected=len(genes)))
    out["ESTIMATE_ESTIMATEScore"] = out["ESTIMATE_ImmuneScore"] + out["ESTIMATE_StromalScore"]
    out.index.name = "gsm"
    out = out.reset_index()
    out.insert(0, "matrix_key", key)
    est_rows.append(out)
    print("  deconv", key, out.shape)

E = pd.concat(est_rows, ignore_index=True)
COV = pd.DataFrame(cov_rows)
IMM = [c for c in E.columns if c.startswith(("MCP_", "ESTIMATE_"))]

S = pd.read_csv(os.path.join(H.RES, "module_scores_sample.csv"))
S = H.add_stage_quality(S)
M = S.merge(E, on=["matrix_key", "gsm"], how="left")
M.to_csv(os.path.join(H.RES, "deconvolution_per_sample.csv"), index=False)
OV.to_csv(os.path.join(H.RES, "deconvolution_signature_overlap.csv"), index=False)
COV.to_csv(os.path.join(H.RES, "deconvolution_marker_coverage.csv"), index=False)


# ------------------------------------------------------------------ partial Spearman
def partial_spearman(x, y, strata):
    """Spearman of x and y after removing stage_group by rank-residualisation."""
    df = pd.DataFrame({"x": x, "y": y, "s": strata}).dropna()
    if len(df) < 8:
        return np.nan, np.nan, len(df), 0, "n<8"
    rx = sps.rankdata(df["x"]); ry = sps.rankdata(df["y"])
    lv = [l for l, c in df["s"].value_counts().items() if c >= 2]
    df2 = df[df["s"].isin(lv)]
    if len(lv) >= 2 and len(df2) >= 8:
        rx = sps.rankdata(df2["x"]); ry = sps.rankdata(df2["y"])
        Dm = pd.get_dummies(df2["s"].astype(str), drop_first=True).to_numpy(float)
        A = np.column_stack([np.ones(len(df2)), Dm])
        ex = rx - A @ np.linalg.lstsq(A, rx, rcond=None)[0]
        ey = ry - A @ np.linalg.lstsq(A, ry, rcond=None)[0]
        r, p = sps.pearsonr(ex, ey)
        return r, p, len(df2), Dm.shape[1], "partial on stage_group (" + ",".join(map(str, lv)) + ")"
    r, p = sps.spearmanr(df["x"], df["y"])
    return r, p, len(df), 0, "unadjusted (one stage level only)"


tum = M[(M["tissue_type"] == "tumour")].copy()
U = H.collapse(tum, ["matrix_key", "cohort", "patient_id", "stage_group"],
               scorecols=SCORE + IMM)
U.to_csv(os.path.join(H.RES, "deconvolution_per_patient.csv"), index=False)

rows = []
for key, sub in U.groupby("matrix_key"):
    for m in H.MODULES:
        for im in IMM:
            r, p, n, k, how = partial_spearman(sub[f"score_{m}"], sub[im], sub["stage_group"])
            z, vz = H.fisher_z(r, n, k)
            rows.append(dict(matrix_key=key, cohort=sub["cohort"].iloc[0], module=m,
                             immune_estimate=im, rho_partial=r, p=p, n_patients=n,
                             n_stage_covariates=k, adjustment=how, fisher_z=z, var_z=vz))
PC = pd.DataFrame(rows)

prows, loorows = [], []
# TCGA-BLCA is the independent external cohort (step 6) and is NOT pooled with the GEO series.
PC_geo = PC[PC.matrix_key != "TCGA-BLCA"]
for (m, im), sub in PC_geo.groupby(["module", "immune_estimate"]):
    sub = sub.dropna(subset=["fisher_z", "var_z"])
    r = H.dl_pool(sub["fisher_z"], sub["var_z"], sub["matrix_key"].tolist())
    r.update(module=m, immune_estimate=im,
             pooled_rho=H.inv_fisher_z(r["pooled"]) if np.isfinite(r["pooled"]) else np.nan,
             rho_ci_low=H.inv_fisher_z(r["ci_low"]) if np.isfinite(r["ci_low"]) else np.nan,
             rho_ci_high=H.inv_fisher_z(r["ci_high"]) if np.isfinite(r["ci_high"]) else np.nan,
             n_patients_total=int(sub["n_patients"].sum()))
    prows.append(r)
    if len(sub) >= 2:
        for l in H.dl_pool_loo(sub["fisher_z"].tolist(), sub["var_z"].tolist(),
                               sub["matrix_key"].tolist()):
            l.update(module=m, immune_estimate=im,
                     pooled_rho_loo=H.inv_fisher_z(l["pooled"]) if np.isfinite(l["pooled"]) else np.nan)
            loorows.append(l)
P = pd.DataFrame(prows)
P["p_fdr"] = H.bh_fdr(P["p"])
P = P[["module", "immune_estimate", "k", "pooled_rho", "rho_ci_low", "rho_ci_high",
       "pooled", "ci_low", "ci_high", "se", "p", "p_fdr", "tau2", "I2", "Q", "Q_df", "Q_p",
       "n_patients_total", "cohorts"]].rename(columns={"pooled": "pooled_fisher_z"})
LOO = pd.DataFrame(loorows)[["module", "immune_estimate", "left_out", "k", "pooled_rho_loo",
                             "p", "tau2", "I2"]]

PC.to_csv(os.path.join(H.RES, "module_immune_correlation_per_cohort.csv"), index=False)
P.to_csv(os.path.join(H.RES, "module_immune_correlation_pooled.csv"), index=False)
LOO.to_csv(os.path.join(H.RES, "module_immune_correlation_leave_one_out.csv"), index=False)

print("\npooled rho (module x immune):")
print(P.pivot_table(index="immune_estimate", columns="module", values="pooled_rho").round(3).to_string())
print("\nk per cell:", P.k.min(), "-", P.k.max())
```
