## Supplementary material for "Mechanosensing machinery in human bladder tumors is a myeloid program": Analysis code: 05_prognosis.py

```
"""Step 5 — prognostic association of the five module scores.

Per cohort, the module score is standardised within that cohort, so every coefficient is
per 1 within-cohort SD.  Models are adjusted for stage_group whenever >= 2 stage levels
each have >= 5 patients; otherwise the model is unadjusted and flagged.  Unit = patient.
No proportional-hazards or other assumption diagnostics were run (lead instruction).

Endpoint provenance matters and is NOT pooled across endpoint types:
  OS (overall survival, months)            GSE37815, GSE48075, GSE48276, GSE69795
  DSS (disease-specific death)             GSE19915 (two platform matrices)
  recurrence (patient outcome, binary)     GSE154261, GSE163899, GSE294703, GSE294705,
                                           GSE295809, GSE37815
  progression (patient outcome, binary)    GSE154261, GSE163899, GSE19915, GSE37815

EXCLUDED on purpose: GSE128959 and GSE199471.  Their `outcome_recurrence` column is a
SAMPLE TYPE ('this tumour is a recurrence') produced by Phase-1 harmonisation, not a
patient follow-up outcome, so it cannot be used as a prognostic endpoint.
"""
import os
import sys
import warnings

import numpy as np
import pandas as pd

sys.path.insert(0, os.path.dirname(os.path.abspath(__file__)))
import hb_lib as H

warnings.filterwarnings("ignore")
SCORE = [f"score_{m}" for m in H.MODULES]

SURV = {
    "OS": ["GSE37815", "GSE48075", "GSE48276", "GSE69795"],
    "DSS": ["GSE19915-GPL3883", "GSE19915-GPL5186"],
}
BIN = {
    "recurrence": (["GSE154261_discovery73", "GSE163899", "GSE294703", "GSE294705",
                    "GSE295809", "GSE37815"], "outcome_recurrence"),
    "progression": (["GSE154261_discovery73", "GSE163899", "GSE19915-GPL3883",
                     "GSE19915-GPL5186", "GSE37815"], "outcome_progression"),
}
EXCLUDED_ENDPOINTS = pd.DataFrame([
    dict(cohort="GSE128959", field="outcome_recurrence / outcome_progression",
         reason="Phase-1 derived these from 'primary, recurrence, or progression', which labels the SAMPLE TYPE, not a patient follow-up outcome"),
    dict(cohort="GSE199471", field="outcome_recurrence",
         reason="derived from 'disease state' (primary / recurrent / post-treatment) - a sample type, not a patient outcome"),
    dict(cohort="GSE154261_discovery73", field="outcome_survival_time",
         reason="months_follow_up is present but no survival event field exists, so no Cox model on survival was fitted; recurrence and progression are modelled as binary endpoints"),
])

S = pd.read_csv(os.path.join(H.RES, "module_scores_sample.csv"))
U = H.collapse(S, ["matrix_key", "cohort", "patient_id", "stage_group"], scorecols=SCORE)
extra = (S.sort_values("gsm")
           .groupby(["matrix_key", "cohort", "patient_id", "stage_group"], as_index=False)
           .agg({c: "first" for c in ["outcome_recurrence", "outcome_progression",
                                      "outcome_survival_time", "outcome_survival_event",
                                      "tissue_type"]}))
U = U.merge(extra, on=["matrix_key", "cohort", "patient_id", "stage_group"], how="left")
U = U[U.tissue_type == "tumour"]

from lifelines import CoxPHFitter
import statsmodels.api as sm


def design(sub, v):
    d = sub.copy()
    d["x"] = (d[v] - d[v].mean()) / d[v].std(ddof=1)
    lv = [l for l, c in d["stage_group"].value_counts().items() if c >= 5 and l != "other_NA"]
    if len(lv) >= 2:
        d = d[d["stage_group"].isin(lv)]
        D = pd.get_dummies(d["stage_group"].astype(str), prefix="stage", drop_first=True).astype(float)
        return d, D, "adjusted for stage_group (" + ",".join(map(str, lv)) + ")"
    return d, pd.DataFrame(index=d.index), "unadjusted (stage_group not estimable)"


rows = []
for endpoint, keys in SURV.items():
    for key in keys:
        sub = U[(U.matrix_key == key) & U.outcome_survival_time.notna()
                & U.outcome_survival_event.notna() & (U.outcome_survival_time > 0)]
        for v in SCORE:
            s2 = sub.dropna(subset=[v])
            if len(s2) < 10 or s2.outcome_survival_event.sum() < 5:
                rows.append(dict(endpoint=endpoint, model="Cox", matrix_key=key,
                                 module=v.replace("score_", ""), n=len(s2),
                                 n_events=int(s2.outcome_survival_event.sum()),
                                 status="skipped: n<10 or events<5"))
                continue
            d, D, adj = design(s2, v)
            df = pd.concat([d[["outcome_survival_time", "outcome_survival_event", "x"]], D], axis=1)
            try:
                cph = CoxPHFitter().fit(df, duration_col="outcome_survival_time",
                                        event_col="outcome_survival_event")
                rows.append(dict(endpoint=endpoint, model="Cox", matrix_key=key,
                                 module=v.replace("score_", ""), n=len(df),
                                 n_events=int(df.outcome_survival_event.sum()),
                                 coef=float(cph.params_["x"]), se=float(cph.standard_errors_["x"]),
                                 HR_or_OR=float(np.exp(cph.params_["x"])),
                                 ci_low=float(np.exp(cph.confidence_intervals_.loc["x"].iloc[0])),
                                 ci_high=float(np.exp(cph.confidence_intervals_.loc["x"].iloc[1])),
                                 p=float(cph.summary.loc["x", "p"]), adjustment=adj, status="ok"))
            except Exception as e:
                rows.append(dict(endpoint=endpoint, model="Cox", matrix_key=key,
                                 module=v.replace("score_", ""), n=len(df), status=f"failed: {e}"))

for endpoint, (keys, field) in BIN.items():
    for key in keys:
        sub = U[(U.matrix_key == key) & U[field].notna()]
        for v in SCORE:
            s2 = sub.dropna(subset=[v])
            ne = int(s2[field].sum())
            if len(s2) < 10 or ne < 5 or ne == len(s2):
                rows.append(dict(endpoint=endpoint, model="logistic", matrix_key=key,
                                 module=v.replace("score_", ""), n=len(s2), n_events=ne,
                                 status="skipped: n<10 or events<5"))
                continue
            d, D, adj = design(s2, v)
            Xd = sm.add_constant(pd.concat([d[["x"]], D], axis=1).astype(float), has_constant="add")
            y = d[field].astype(float)
            try:
                fit = sm.Logit(y, Xd).fit(disp=0)
                rows.append(dict(endpoint=endpoint, model="logistic", matrix_key=key,
                                 module=v.replace("score_", ""), n=len(d), n_events=int(y.sum()),
                                 coef=float(fit.params["x"]), se=float(fit.bse["x"]),
                                 HR_or_OR=float(np.exp(fit.params["x"])),
                                 ci_low=float(np.exp(fit.conf_int().loc["x", 0])),
                                 ci_high=float(np.exp(fit.conf_int().loc["x", 1])),
                                 p=float(fit.pvalues["x"]), adjustment=adj, status="ok"))
            except Exception as e:
                rows.append(dict(endpoint=endpoint, model="logistic", matrix_key=key,
                                 module=v.replace("score_", ""), n=len(d), n_events=int(y.sum()),
                                 status=f"failed: {e}"))

PC = pd.DataFrame(rows)

prows, loorows = [], []
for (endpoint, mod), sub in PC[PC.status == "ok"].groupby(["endpoint", "module"]):
    sub = sub.dropna(subset=["coef", "se"])
    r = H.dl_pool(sub["coef"], sub["se"] ** 2, sub["matrix_key"].tolist())
    r.update(endpoint=endpoint, module=mod,
             pooled_HR_or_OR=float(np.exp(r["pooled"])) if np.isfinite(r["pooled"]) else np.nan,
             HR_ci_low=float(np.exp(r["ci_low"])) if np.isfinite(r["ci_low"]) else np.nan,
             HR_ci_high=float(np.exp(r["ci_high"])) if np.isfinite(r["ci_high"]) else np.nan,
             n_total=int(sub["n"].sum()), n_events_total=int(sub["n_events"].sum()),
             model=sub["model"].iloc[0])
    prows.append(r)
    if len(sub) >= 2:
        for l in H.dl_pool_loo(sub["coef"].tolist(), (sub["se"] ** 2).tolist(),
                               sub["matrix_key"].tolist()):
            l.update(endpoint=endpoint, module=mod,
                     pooled_HR_or_OR_loo=float(np.exp(l["pooled"])) if np.isfinite(l["pooled"]) else np.nan)
            loorows.append(l)
P = pd.DataFrame(prows)
P["p_fdr"] = H.bh_fdr(P["p"])
P = P[["endpoint", "module", "model", "k", "pooled_HR_or_OR", "HR_ci_low", "HR_ci_high",
       "pooled", "se", "p", "p_fdr", "tau2", "I2", "Q", "Q_df", "Q_p", "n_total",
       "n_events_total", "cohorts"]].rename(columns={"pooled": "pooled_log_HR_or_OR"})
LOO = pd.DataFrame(loorows)[["endpoint", "module", "left_out", "k", "pooled_HR_or_OR_loo",
                             "p", "tau2", "I2"]] if loorows else pd.DataFrame()

PC.to_csv(os.path.join(H.RES, "prognosis_per_cohort.csv"), index=False)
P.to_csv(os.path.join(H.RES, "prognosis_pooled.csv"), index=False)
LOO.to_csv(os.path.join(H.RES, "prognosis_leave_one_out.csv"), index=False)
EXCLUDED_ENDPOINTS.to_csv(os.path.join(H.RES, "prognosis_excluded_endpoints.csv"), index=False)

print(P.round(3).to_string(index=False))
print("\nper-cohort fits:", (PC.status == "ok").sum(), "ok /", len(PC), "attempted")
print(PC[PC.status != "ok"].groupby(["endpoint", "matrix_key", "status"]).size().to_string())
```
