## Supplementary material for "Mechanosensing machinery in human bladder tumors is a myeloid program": Analysis code: 06_tcga_validation.py

```
"""Step 6 — external validation in TCGA-BLCA.

UROMOL2021 is under controlled access at EGA and was not obtained; TCGA-BLCA is the only
external cohort, and no substitute was used in UROMOL's place.

A hard limitation that has to be stated rather than worked around: the TCGA-BLCA
PanCancer Atlas expression cohort is 407 primary tumours.  By pathologic T stage
(PATH_T_STAGE, counted in tcga_validation_limitations.csv) these are pT1 n=3, pT2 n=118,
pT3 n=194, pT4 n=58 and n=33 with no usable pathologic T value (missing, TX or T0); by the
AJCC overall stage that Phase-1 used for `stage_group` they are 403 stage II-IV and 2
stage I.  Either way there is no Ta group and there are no normal samples.
TCGA therefore CANNOT validate the GEO T2plus-vs-Ta or tumour-vs-normal contrasts.  What it
can validate is (a) a stage gradient WITHIN muscle-invasive disease (pT3/pT4 vs pT2 and AJCC
III/IV vs II), (b) the module x immune-estimate correlation matrix, (c) overall survival.
"""
import os
import sys
import warnings

import numpy as np
import pandas as pd
from scipy import stats as sps

sys.path.insert(0, os.path.dirname(os.path.abspath(__file__)))
import hb_lib as H

warnings.filterwarnings("ignore")
SCORE = [f"score_{m}" for m in H.MODULES]
panel = H.load_panel()

D = pd.read_csv(os.path.join(H.RES, "deconvolution_per_sample.csv"))
D = D[D.matrix_key == "TCGA-BLCA"].copy()
IMM = [c for c in D.columns if c.startswith(("MCP_", "ESTIMATE_"))]
Z = pd.read_csv(os.path.join(H.RES, "gene_zscores_sample.csv.gz"))
Zw = Z[Z.matrix_key == "TCGA-BLCA"].pivot_table(index="gsm", columns="symbol", values="z")
D = D.merge(Zw, left_on="gsm", right_index=True, how="left")
GENES = [g for g in panel["symbol"] if g in Zw.columns]

cl = H.load_tcga_clinical()
cl = cl.rename(columns={"sampleId": "gsm"})
D = D.merge(cl[["gsm", "patientId", "PATH_T_STAGE", "AJCC_PATHOLOGIC_TUMOR_STAGE",
                "OS_MONTHS", "OS_STATUS", "SEX", "AGE", "GRADE", "SUBTYPE"]],
            on="gsm", how="left")
print("TCGA samples with expression:", len(D), " clinical matched:", D.patientId.notna().sum())

D["pT_group"] = D["PATH_T_STAGE"].str.extract(r"^(T\d)")[0]
D["pT_bin"] = D.pT_group.map(lambda x: "pT3_pT4" if x in ("T3", "T4") else ("pT2" if x == "T2" else None))
D["ajcc"] = D["AJCC_PATHOLOGIC_TUMOR_STAGE"].str.replace("STAGE ", "", regex=False)
D["ajcc_bin"] = D.ajcc.map(lambda x: "III_IV" if x in ("III", "IV") else ("II" if x == "II" else None))

# ---------------------------------------------------------------- (a) within-MIBC stage
rows = []
for cname, col, g1, g2 in [("TCGA_pT3pT4_vs_pT2", "pT_bin", "pT3_pT4", "pT2"),
                           ("TCGA_AJCC_III_IV_vs_II", "ajcc_bin", "III_IV", "II")]:
    a = D[D[col] == g1]; b = D[D[col] == g2]
    for v in SCORE + GENES:
        g, var, n1, n2 = H.hedges_g(a[v], b[v])
        rows.append(dict(cohort="TCGA-BLCA", contrast=cname,
                         level="module" if v in SCORE else "gene",
                         variable=v.replace("score_", ""), n_group1=n1, n_group2=n2,
                         g=g, se_g=np.sqrt(var) if np.isfinite(var) else np.nan,
                         ci_low=g - 1.96 * np.sqrt(var), ci_high=g + 1.96 * np.sqrt(var),
                         p=float(2 * sps.norm.sf(abs(g / np.sqrt(var)))) if np.isfinite(var) and var > 0 else np.nan))
ST = pd.DataFrame(rows)
for lvl, idx in ST.groupby(["contrast", "level"]).groups.items():
    ST.loc[idx, "p_fdr"] = H.bh_fdr(ST.loc[idx, "p"])

# side-by-side with the GEO meta-estimate
geo = pd.read_csv(os.path.join(H.RES, "stage_meta_pooled.csv"))
geo = geo[(geo.arm == "primary_stated_stage_only") & (geo.contrast == "T2plus_vs_Ta")]
SBS = (geo[["level", "variable", "k", "pooled_g", "ci_low", "ci_high", "p", "I2"]]
       .rename(columns={"k": "GEO_k", "pooled_g": "GEO_pooled_g", "ci_low": "GEO_ci_low",
                        "ci_high": "GEO_ci_high", "p": "GEO_p", "I2": "GEO_I2"})
       .merge(ST[ST.contrast == "TCGA_pT3pT4_vs_pT2"][["level", "variable", "g", "ci_low",
                                                       "ci_high", "p", "n_group1", "n_group2"]]
              .rename(columns={"g": "TCGA_g", "ci_low": "TCGA_ci_low", "ci_high": "TCGA_ci_high",
                               "p": "TCGA_p", "n_group1": "TCGA_n_pT3pT4", "n_group2": "TCGA_n_pT2"}),
              on=["level", "variable"], how="outer"))
SBS["contrasts_are_identical"] = False
SBS["note"] = ("GEO = T2plus vs Ta (pooled over GEO series); TCGA = pT3/pT4 vs pT2 WITHIN "
               "muscle-invasive disease. TCGA has no Ta group, so these are different "
               "contrasts and must not be read as a replication of the same effect.")

# ---------------------------------------------------------------- (b) module x immune
rows = []
for m in H.MODULES:
    for im in IMM:
        d = D[["pT_group", f"score_{m}", im]].dropna()
        lv = [l for l, c in d["pT_group"].value_counts().items() if c >= 2]
        d = d[d.pT_group.isin(lv)]
        rx = sps.rankdata(d[f"score_{m}"]); ry = sps.rankdata(d[im])
        Dm = pd.get_dummies(d["pT_group"].astype(str), drop_first=True).to_numpy(float)
        A = np.column_stack([np.ones(len(d)), Dm])
        ex = rx - A @ np.linalg.lstsq(A, rx, rcond=None)[0]
        ey = ry - A @ np.linalg.lstsq(A, ry, rcond=None)[0]
        r, p = sps.pearsonr(ex, ey)
        rows.append(dict(cohort="TCGA-BLCA", module=m, immune_estimate=im,
                         rho_partial=r, p=p, n_patients=len(d),
                         adjustment="partial on pathologic T group (" + ",".join(sorted(lv)) + ")"))
IC = pd.DataFrame(rows)
IC["p_fdr"] = H.bh_fdr(IC["p"])
geoc = pd.read_csv(os.path.join(H.RES, "module_immune_correlation_pooled.csv"))
ICS = (geoc[["module", "immune_estimate", "k", "pooled_rho", "rho_ci_low", "rho_ci_high",
             "p", "I2", "n_patients_total"]]
       .rename(columns={"k": "GEO_k", "pooled_rho": "GEO_pooled_rho",
                        "rho_ci_low": "GEO_rho_ci_low", "rho_ci_high": "GEO_rho_ci_high",
                        "p": "GEO_p", "I2": "GEO_I2", "n_patients_total": "GEO_n_patients"})
       .merge(IC[["module", "immune_estimate", "rho_partial", "p", "p_fdr", "n_patients"]]
              .rename(columns={"rho_partial": "TCGA_rho_partial", "p": "TCGA_p",
                               "p_fdr": "TCGA_p_fdr", "n_patients": "TCGA_n"}),
              on=["module", "immune_estimate"], how="outer"))
ICS["sign_agrees"] = np.sign(ICS.GEO_pooled_rho) == np.sign(ICS.TCGA_rho_partial)

# ---------------------------------------------------------------- (c) overall survival
from lifelines import CoxPHFitter
D["os_event"] = D["OS_STATUS"].str.startswith("1").astype(float)
D["os_time"] = pd.to_numeric(D["OS_MONTHS"], errors="coerce")
rows = []
for m in H.MODULES:
    d = D[["os_time", "os_event", f"score_{m}", "pT_bin"]].dropna()
    d = d[d.os_time > 0].copy()
    d["x"] = (d[f"score_{m}"] - d[f"score_{m}"].mean()) / d[f"score_{m}"].std(ddof=1)
    Dm = pd.get_dummies(d["pT_bin"].astype(str), prefix="pT", drop_first=True).astype(float)
    df = pd.concat([d[["os_time", "os_event", "x"]], Dm], axis=1)
    cph = CoxPHFitter().fit(df, duration_col="os_time", event_col="os_event")
    rows.append(dict(cohort="TCGA-BLCA", endpoint="OS", module=m, n=len(df),
                     n_events=int(df.os_event.sum()),
                     HR_per_SD=float(np.exp(cph.params_["x"])),
                     ci_low=float(np.exp(cph.confidence_intervals_.loc["x"].iloc[0])),
                     ci_high=float(np.exp(cph.confidence_intervals_.loc["x"].iloc[1])),
                     p=float(cph.summary.loc["x", "p"]),
                     adjustment="adjusted for pathologic T group (pT2 vs pT3/pT4)"))
SV = pd.DataFrame(rows)
SV["p_fdr"] = H.bh_fdr(SV["p"])

LIM = pd.DataFrame([
    dict(item="UROMOL2021", status="NOT OBTAINED",
         detail="RNA-seq under controlled access at EGA (EGAS00001004693); no substitute cohort was used"),
    dict(item="TCGA-BLCA Ta group", status="DOES NOT EXIST",
         detail=f"pathologic T: pT1 n={int((D.pT_group=='T1').sum())}, pT2 n={int((D.pT_group=='T2').sum())}, pT3 n={int((D.pT_group=='T3').sum())}, pT4 n={int((D.pT_group=='T4').sum())}, missing n={int(D.pT_group.isna().sum())}; no Ta"),
    dict(item="TCGA-BLCA normal samples", status="DOES NOT EXIST",
         detail="all 411 clinical records are SAMPLE_TYPE=Primary; tumour-vs-normal cannot be validated"),
])

ST.to_csv(os.path.join(H.RES, "tcga_stage_effectsizes.csv"), index=False)
SBS.to_csv(os.path.join(H.RES, "tcga_vs_geo_stage_sidebyside.csv"), index=False)
IC.to_csv(os.path.join(H.RES, "tcga_module_immune_correlation.csv"), index=False)
ICS.to_csv(os.path.join(H.RES, "tcga_vs_geo_module_immune_sidebyside.csv"), index=False)
SV.to_csv(os.path.join(H.RES, "tcga_survival.csv"), index=False)
LIM.to_csv(os.path.join(H.RES, "tcga_validation_limitations.csv"), index=False)

print("\n(a) within-MIBC stage, modules:")
print(ST[ST.level == "module"].round(3).to_string(index=False))
print("\n(b) module x immune, TCGA vs GEO sign agreement:",
      int(ICS.sign_agrees.sum()), "/", len(ICS))
print(IC.pivot_table(index="immune_estimate", columns="module", values="rho_partial").round(3).to_string())
print("\n(c) OS:")
print(SV.round(3).to_string(index=False))
```
