## Supplementary material for "Mechanosensing machinery in human bladder tumors is a myeloid program": Analysis code: 07_export_summary.py

```
"""Step 7 — inventory, panel expression levels, scope table, diagnostics."""
import os
import sys

import numpy as np
import pandas as pd

sys.path.insert(0, os.path.dirname(os.path.abspath(__file__)))
import hb_lib as H

SCORE = [f"score_{m}" for m in H.MODULES]
panel = H.load_panel()
mf = H.load_manifest()
drop = H.overlap_drop_gsms()

S = pd.read_csv(os.path.join(H.RES, "module_scores_sample.csv"))
S = H.add_stage_quality(S)

# ------------------------------------------------------------------ 1 inventory
inv = []
for key, sub in S.groupby("matrix_key"):
    row = mf.loc[mf.matrix_key == key].iloc[0]
    inv.append(dict(matrix_key=key, cohort=sub.cohort.iloc[0], platform=row["platform"],
                    transform=row["transform"],
                    n_samples_deposited=int(row["n_samples"]),
                    n_samples_retained=len(sub),
                    n_patients=sub.patient_id.nunique(),
                    patient_id_source=sub.patient_id_source.iloc[0],
                    patient_id_rule=sub.patient_id_rule.iloc[0],
                    n_Ta=int((sub.stage_group == "Ta").sum()),
                    n_T1=int((sub.stage_group == "T1").sum()),
                    n_T2plus=int((sub.stage_group == "T2plus").sum()),
                    n_normal=int((sub.stage_group == "normal").sum()),
                    n_stage_NA=int((sub.stage_group == "other_NA").sum()),
                    n_stage_label_stated=int((sub.stage_label_quality == "stated").sum()),
                    n_stage_label_ambiguous=int((sub.stage_label_quality == "ambiguous").sum()),
                    bcg_annotation=";".join(sorted(set(sub.bcg_status.dropna().astype(str)))) or "NA",
                    n_panel_genes=int(pd.read_csv(os.path.join(H.RES, "cohort_panel_coverage_retained.csv"))
                                      .set_index("matrix_key").loc[key, "n_panel_present"])))
INV = pd.DataFrame(inv).sort_values("matrix_key")

# ------------------------------------------------------------------ 2 expression levels
rows = []
for key in H.retained_matrix_keys():
    row = mf.loc[mf.matrix_key == key].iloc[0]
    X = H.load_matrix(key)
    X = X[[c for c in X.columns if c not in drop and c not in H.EXCLUDE_GSM]].astype(float)
    tr = str(row["transform"])
    absolute = any(t in tr for t in ["CPM", "TPM", "FPKM"])
    for g in panel["symbol"]:
        if g not in X.index:
            rows.append(dict(matrix_key=key, cohort=row["accession"], symbol=g,
                             module=panel.set_index("symbol").loc[g, "module"],
                             measured=False, transform=tr,
                             absolute_scale_interpretable=absolute))
            continue
        v = X.loc[g].astype(float)
        rows.append(dict(matrix_key=key, cohort=row["accession"], symbol=g,
                         module=panel.set_index("symbol").loc[g, "module"],
                         measured=True, n_samples=int(v.notna().sum()),
                         median_log2=float(v.median()), q25_log2=float(v.quantile(.25)),
                         q75_log2=float(v.quantile(.75)),
                         pct_samples_above_1_log2unit=float((v > 1).mean() * 100),
                         rank_pct_within_cohort=float((X.median(axis=1) < v.median()).mean() * 100),
                         transform=tr, absolute_scale_interpretable=absolute))
EXPR = pd.DataFrame(rows)

# ------------------------------------------------------------------ 3 scope table
SCOPE = pd.DataFrame([
    dict(item="GSE5479", decision="EXCLUDED from all panel/module statistics",
         rationale="GPL4060 custom cDNA array carries only 3/24 panel genes (CCN1, LMNA, LMNB2)",
         n_samples=808, kept_in_coverage_table="yes", source="lead decision"),
    dict(item="GSE244895", decision="EXCLUDED from all panel/module statistics",
         rationale="deposited matrix pre-filtered to 4,640 genes; 4/24 panel genes (CCN2, CCN1, ANKRD1, AMOTL2)",
         n_samples=35, kept_in_coverage_table="yes", source="lead decision"),
    dict(item="GSE146870 (both platform matrices)", decision="EXCLUDED entirely",
         rationale="47 arrays from 18 patients, 10 high-confidence duplicates of GSE32548 plus GEO-declared same-tumour links",
         n_samples=47, kept_in_coverage_table="yes", source="Phase-1 overlap recommendation, lead decision"),
    dict(item="108 GSMs in overlap_drop_list.csv", decision="DROPPED",
         rationale="cross-cohort duplicate samples (GSE69795 15, GSE169455 32, GSE128959 8, GSE146870 47, GSE294703 6)",
         n_samples=108, kept_in_coverage_table="yes", source="Phase-1 overlap recommendation, lead decision"),
    dict(item="GSM340542 (GSE37815)", decision="DROPPED",
         rationale="mouse C57BL/6 Vav-CRE multipotent progenitor sample mis-filed inside a human bladder series",
         n_samples=1, kept_in_coverage_table="yes", source="lead decision"),
    dict(item="GSE154261 validation arm (n=26)", decision="EXCLUDED",
         rationale="submitter header malformed; column identity was inferred, not stated. Only the clean 73-sample discovery arm is used",
         n_samples=26, kept_in_coverage_table="yes", source="lead decision"),
    dict(item="UROMOL2021", decision="NOT OBTAINED",
         rationale="RNA-seq under controlled access at EGA (EGAS00001004693). External validation is TCGA-BLCA only; no substitute cohort was used",
         n_samples=535, kept_in_coverage_table="n/a", source="lead decision"),
    dict(item="GSE163899 / GSE199471 / GSE344756 Ta labels",
         decision="EXCLUDED from the primary stage contrasts, retained in a labelled sensitivity arm",
         rationale="Phase-1 folded 'NMIBC (Ta/T1 not resolved)', 'NMIBC (stage not resolved)' and 'Ta/T1 (is_t2_higher=0)' into stage_group=Ta. These are not stated Ta labels (205 samples)",
         n_samples=205, kept_in_coverage_table="yes", source="Phase-2 bulk track (new)"),
    dict(item="GSM3689142 (GSE128959)", decision="stage set to other_NA",
         rationale="stage_raw is 'Metastasis' but Phase-1 harmonisation folded it into stage_group=Ta",
         n_samples=1, kept_in_coverage_table="yes", source="Phase-2 bulk track (new)"),
    dict(item="GSE19915 x GSE32548 patient overlap", decision="FLAGGED, both cohorts retained",
         rationale="93 of GSE32548's 131 Lund 'UC_dddd' patient ids also appear in GSE19915; the two series are on different platforms so Phase-1's cross-platform correlation could not resolve this. Leave-one-cohort-out covers it",
         n_samples=93, kept_in_coverage_table="yes", source="Phase-2 bulk track (new)"),
    dict(item="GSE19915 GPL3883 x GPL5186 patient overlap", decision="FLAGGED, both matrices retained",
         rationale="24 patients are profiled on both platform matrices, which enter the meta-analysis as two cohorts",
         n_samples=24, kept_in_coverage_table="yes", source="Phase-2 bulk track (new)"),
    dict(item="GSE128959 / GSE199471 recurrence fields",
         decision="EXCLUDED from the prognostic models",
         rationale="Phase-1's outcome_recurrence for these two series encodes the SAMPLE TYPE (this tumour is a recurrence), not a patient follow-up outcome",
         n_samples=180, kept_in_coverage_table="yes", source="Phase-2 bulk track (new)"),
])

INV.to_csv(os.path.join(H.RES, "cohort_inventory.csv"), index=False)
EXPR.to_csv(os.path.join(H.RES, "panel_expression_levels.csv"), index=False)
SCOPE.to_csv(os.path.join(H.RES, "analysis_scope_and_exclusions.csv"), index=False)

# ------------------------------------------------------------------ 4 diagnostics
import matplotlib
matplotlib.use("Agg")
import matplotlib.pyplot as plt

P = pd.read_csv(os.path.join(H.RES, "stage_meta_pooled.csv"))
q = P[(P.arm == "primary_stated_stage_only") & (P.level == "module")]
fig, axes = plt.subplots(1, 3, figsize=(13, 4), sharey=True)
for ax, c in zip(axes, ["T2plus_vs_Ta", "T1_vs_Ta", "tumour_vs_normal"]):
    d = q[q.contrast == c].sort_values("pooled_g")
    ax.errorbar(d.pooled_g, range(len(d)),
                xerr=[d.pooled_g - d.ci_low, d.ci_high - d.pooled_g], fmt="o", capsize=3)
    ax.axvline(0, color="grey", lw=.8)
    ax.set_yticks(range(len(d))); ax.set_yticklabels(d.variable)
    ax.set_title(f"{c}\n(k={int(d.k.iloc[0])})", fontsize=9)
    ax.set_xlabel("pooled Hedges' g")
fig.tight_layout()
fig.savefig(os.path.join(H.RES, "_diag_stage_forest_modules.png"), dpi=150)

C = pd.read_csv(os.path.join(H.RES, "module_immune_correlation_pooled.csv"))
pv = C.pivot_table(index="immune_estimate", columns="module", values="pooled_rho")
fig, ax = plt.subplots(figsize=(6, 6))
im = ax.imshow(pv.values, cmap="RdBu_r", vmin=-.8, vmax=.8)
ax.set_xticks(range(pv.shape[1])); ax.set_xticklabels(pv.columns, rotation=45, ha="right")
ax.set_yticks(range(pv.shape[0])); ax.set_yticklabels(pv.index)
for i in range(pv.shape[0]):
    for j in range(pv.shape[1]):
        ax.text(j, i, f"{pv.values[i,j]:.2f}", ha="center", va="center", fontsize=7)
fig.colorbar(im, label="pooled partial Spearman rho")
ax.set_title("module x immune estimate, GEO pooled", fontsize=10)
fig.tight_layout()
fig.savefig(os.path.join(H.RES, "_diag_module_immune_heatmap.png"), dpi=150)

print(INV.to_string(index=False))
print("\nexpression rows:", len(EXPR), " measured:", int(EXPR.measured.sum()))
print("\nRNA-seq-quantified cohorts, median log2 of each panel gene (absolute scale):")
e = EXPR[(EXPR.absolute_scale_interpretable) & (EXPR.measured)]
print(e.groupby(["module", "symbol"]).agg(n_cohorts=("matrix_key", "nunique"),
                                          median_of_median_log2=("median_log2", "median"),
                                          min_pct_above_1=("pct_samples_above_1_log2unit", "min"),
                                          median_pct_above_1=("pct_samples_above_1_log2unit", "median")).round(2).to_string())
```
