## Supplementary material for "Mechanosensing machinery in human bladder tumors is a myeloid program": Analysis code: 08_results_summary.py

```
"""Step 7 (continued) — RESULTS_SUMMARY.md, every number read back from the exported CSVs."""
import os
import sys

import numpy as np
import pandas as pd

sys.path.insert(0, os.path.dirname(os.path.abspath(__file__)))
import hb_lib as H

R = H.RES
rd = lambda n: pd.read_csv(os.path.join(R, n))

S = rd("module_scores_sample.csv")
INV = rd("cohort_inventory.csv")
CONS = rd("module_internal_consistency.csv")
EXPR = rd("panel_expression_levels.csv")
SM = rd("stage_meta_pooled.csv")
SPC = rd("stage_effectsizes_per_cohort.csv")
SLOO = rd("stage_meta_leave_one_out.csv")
PAIR = rd("paired_tumour_normal_GSE293398.csv")
BPC = rd("bcg_effectsizes_per_cohort.csv")
BMIX = rd("bcg_mixed_effects.csv")
IC = rd("module_immune_correlation_pooled.csv")
ICPC = rd("module_immune_correlation_per_cohort.csv")
PR = rd("prognosis_pooled.csv")
TST = rd("tcga_stage_effectsizes.csv")
TIC = rd("tcga_vs_geo_module_immune_sidebyside.csv")
TSV = rd("tcga_survival.csv")

geo = INV[INV.matrix_key != "TCGA-BLCA"]
n_geo_mat, n_geo_s, n_geo_p = len(geo), int(geo.n_samples_retained.sum()), int(geo.n_patients.sum())
tc = INV[INV.matrix_key == "TCGA-BLCA"].iloc[0]

prim = SM[SM.arm == "primary_stated_stage_only"]
mod = prim[prim.level == "module"].set_index(["contrast", "variable"])
gene = prim[prim.level == "gene"]


def cell(contrast, var):
    r = mod.loc[(contrast, var)]
    return f"g = {r.pooled_g:+.2f} (95% CI {r.ci_low:+.2f} to {r.ci_high:+.2f}; k = {int(r.k)}, I² = {r.I2:.0f}%, p = {r.p:.2g})"


def loo_range(contrast, var, level="module"):
    d = SLOO[(SLOO.arm == "primary_stated_stage_only") & (SLOO.contrast == contrast)
             & (SLOO.level == level) & (SLOO.variable == var)]
    return d.pooled_g_loo.min(), d.pooled_g_loo.max()


g_t2 = gene[gene.contrast == "T2plus_vs_Ta"].sort_values("pooled_g", ascending=False)
top5 = g_t2.head(5)
dn = g_t2[g_t2.pooled_g < 0].sort_values("pooled_g")
sig_up = g_t2[(g_t2.p_fdr_within_contrast_level < 0.05) & (g_t2.pooled_g > 0)]
sig_dn = g_t2[(g_t2.p_fdr_within_contrast_level < 0.05) & (g_t2.pooled_g < 0)]

ic_m = IC.set_index(["module", "immune_estimate"])
icbest = IC.sort_values("pooled_rho", ascending=False)
ank = EXPR[(EXPR.symbol == "ANKRD1") & EXPR.absolute_scale_interpretable & EXPR.measured]
pz2 = EXPR[(EXPR.symbol == "PIEZO2") & EXPR.absolute_scale_interpretable & EXPR.measured]
cons_mean = CONS.groupby("module").mean_pairwise_spearman.mean()

L = []
A = L.append
A("# Project H — Phase 2, bulk track: results summary\n")
A("Generated by `H/脚本/H2_bulk/08_results_summary.py`. Every number below is read back "
  "from the CSVs in this folder; nothing is quoted from memory.\n")

A("## 0. What was analysed\n")
A(f"- **{n_geo_mat} GEO analysis matrices**, {n_geo_s:,} retained samples, {n_geo_p:,} patients, "
  f"plus **TCGA-BLCA** ({int(tc.n_samples_retained)} samples / {int(tc.n_patients)} patients) as the "
  "single external cohort.")
A("- The analysis unit is a *matrix*, not a series: GSE19915 contributes two platform matrices "
  "and GSE154261 only its discovery arm, because normalisation differs. Pooling is therefore "
  "always on within-cohort z-scores or ranks, never on raw intensities.")
A("- Exclusions, duplicate drops and label repairs are enumerated in "
  "`analysis_scope_and_exclusions.csv`; cohort-by-cohort counts in `cohort_inventory.csv`.")
A(f"- Patient identifiers were recovered for 6 of the replicated cohorts (GSE128959 "
  f"192→70, GSE293398 186→97, GSE19915 182→158, GSE120736 145→132, GSE69795 46→31, "
  f"GSE199471 28→14). For the remaining cohorts GEO carries no patient field and no title "
  f"pattern; those samples are treated as independent and flagged in every table "
  f"(`patient_id_source`).\n")

A("## 1. Is the machinery expressed?\n")

det = (EXPR[EXPR.absolute_scale_interpretable & EXPR.measured]
       .groupby("symbol").pct_samples_above_1_log2unit.median())
n_rnaseq = EXPR[EXPR.absolute_scale_interpretable].matrix_key.nunique()
A(f"In the {n_rnaseq} cohorts quantified on an interpretable absolute scale (log2 CPM / TPM / FPKM), "
  f"**{int((det >= 90).sum())} of the {len(det)}** panel genes clear 1 log2 unit in at least 90% of "
  f"samples (cohort-median). The exception is ANKRD1; the three lowest after it are "
  + ", ".join(f"{g} {v:.0f}%" for g, v in det.sort_values().iloc[1:4].items()) + ".")
A(f"- **ANKRD1** — median log2 = {ank.median_log2.median():.2f}; only "
  f"{ank.pct_samples_above_1_log2unit.median():.1f}% of samples (median across cohorts, range "
  f"{ank.pct_samples_above_1_log2unit.min():.1f}–{ank.pct_samples_above_1_log2unit.max():.1f}%) "
  "exceed 1 log2 unit. ANKRD1 is effectively **not expressed** in bladder tumour bulk tissue and "
  "its contribution to the YAP-target module is close to noise.")
A(f"- **PIEZO2** is the lowest-expressed gene that is still detectable — median log2 = "
  f"{pz2.median_log2.median():.2f}, cohort-median {det['PIEZO2']:.0f}% of samples above 1 log2 unit "
  f"but only {pz2.pct_samples_above_1_log2unit.min():.1f}% in the weakest cohort. Treat PIEZO2 "
  "effects as measured near the floor.")
A("Full table: `panel_expression_levels.csv` (per gene × cohort median, IQR, % above threshold, "
  "and whether that cohort's transform makes the absolute scale interpretable at all).\n")
A("**Module coherence.** Mean pairwise Spearman among a module's genes, averaged over the 22 "
  "matrices (`module_internal_consistency.csv`): "
  + ", ".join(f"{m} {cons_mean[m]:.2f}" for m in H.MODULES) + ". "
  "Only the adhesome and YAP-target modules behave as coherent modules. The channel, nuclear and "
  "galectin mean-z scores average genes that are close to mutually uncorrelated, so for those "
  "three the **gene-level results are the primary readout and the module score is a summary of "
  "convenience**.\n")

A("## 2. Stage axis (random-effects meta-analysis, DerSimonian–Laird)\n")
A("Primary arm uses only samples whose `stage_raw` states a single T category. "
  "`stage_meta_pooled.csv`, `stage_effectsizes_per_cohort.csv`, `stage_meta_leave_one_out.csv`.\n")
A("**T2+ vs Ta** (k = 7 matrices, 498 vs 219 patients):\n")
A("| module | pooled Hedges' g | 95% CI | I² | p | leave-one-out range |")
A("|---|---|---|---|---|---|")
for m in ["yap_targets", "galectins", "nuclear", "adhesome", "channels"]:
    r = mod.loc[("T2plus_vs_Ta", m)]
    lo, hi = loo_range("T2plus_vs_Ta", m)
    L.append(f"| {m} | {r.pooled_g:+.3f} | {r.ci_low:+.3f} to {r.ci_high:+.3f} | {r.I2:.0f}% | "
             f"{r.p:.2g} | {lo:+.2f} to {hi:+.2f} |")
A("")
A(f"The YAP-target module is the single clean signal: {cell('T2plus_vs_Ta','yap_targets')}, "
  f"with zero between-cohort heterogeneity and a leave-one-out range of "
  f"{loo_range('T2plus_vs_Ta','yap_targets')[0]:+.2f} to {loo_range('T2plus_vs_Ta','yap_targets')[1]:+.2f}.\n")
A(f"**T1 vs Ta** (k = 11): only two modules move — yap_targets "
  f"{cell('T1_vs_Ta','yap_targets')} and channels {cell('T1_vs_Ta','channels')}. "
  "The YAP-target gradient is therefore already present at the Ta→T1 step and roughly triples by T2+.\n")
A("**Gene level, T2+ vs Ta** (24 genes, BH-FDR within contrast):")
A(f"- Up, FDR < 0.05 ({len(sig_up)} genes), strongest first: "
  + ", ".join(f"{r.variable} {r.pooled_g:+.2f}" for _, r in top5.iterrows()) + " …")
A(f"- Down, FDR < 0.05 ({len(sig_dn)} genes): "
  + ", ".join(f"{r.variable} {r.pooled_g:+.2f}" for _, r in sig_dn.iterrows()) + ".")
A("- The channel module's null pooled estimate is an **average of opposing directions**: "
  f"PIEZO1 {g_t2.set_index('variable').loc['PIEZO1','pooled_g']:+.2f} rises with stage while PIEZO2 "
  f"{g_t2.set_index('variable').loc['PIEZO2','pooled_g']:+.2f} and TRPV4 "
  f"{g_t2.set_index('variable').loc['TRPV4','pooled_g']:+.2f} fall. Reporting the module score alone "
  "would hide this and should not be done.\n")

pm = PAIR[PAIR.level == "module"].set_index("variable")
A("**Tumour vs normal.** The unpaired pooled estimate is uninterpretable "
  f"(I² = {mod.loc[('tumour_vs_normal','yap_targets'),'I2']:.0f}% for yap_targets, k = 4, two of the four "
  "matrices being GSE19915 two-colour arrays with 7–8 normals each), so it is reported but not "
  "interpreted. The only matched design, GSE293398 (89 tumour/adjacent-normal pairs, "
  "`paired_tumour_normal_GSE293398.csv`), gives a consistent and modest *decrease* in tumour: "
  f"yap_targets d_z = {pm.loc['yap_targets','cohens_dz']:+.2f} "
  f"(p = {pm.loc['yap_targets','p_paired_t']:.1e}), nuclear {pm.loc['nuclear','cohens_dz']:+.2f} "
  f"(p = {pm.loc['nuclear','p_paired_t']:.1e}), galectins {pm.loc['galectins','cohens_dz']:+.2f} "
  f"(p = {pm.loc['galectins','p_paired_t']:.2f}); adhesome and channels not significant. "
  "Normal bladder wall is muscle- and stroma-rich, so this is the expected direction and it does "
  "**not** contradict the within-tumour stage gradient.\n")

A("## 3. BCG axis\n")
A("`bcg_effectsizes_per_cohort.csv`, `bcg_mixed_effects.csv`, `bcg_annotation_provenance.csv`. "
  "The provenance table states, cohort by cohort, whether BCG is a per-sample annotation or a "
  "cohort-level statement. **GSE294705 and GSE294703 carry BCG only at cohort level**; their "
  "contribution is a per-sample *recurrence* flag inside a BCG-treated cohort, i.e. a surrogate "
  "for BCG failure, and it is labelled as such everywhere.\n")
b1 = BPC[BPC.contrast == "B1_bcg_response_durable"].set_index("module")
A(f"- **B1, the only true per-sample durable-response call** (GSE176178, 23 non-durable vs 17 "
  f"durable responders): no module separates the groups. Largest effect nuclear "
  f"g = {b1.loc['nuclear','g']:+.2f} ± {b1.loc['nuclear','se_g']:.2f} — a 40-patient cohort cannot "
  "exclude effects of this size, and this is an underpowered null, not evidence of absence.")
b2 = BMIX[BMIX.contrast == "B2_recurrence_after_BCG"].set_index("module")
A(f"- **B2, recurrence after BCG** (mixed model, cohort random intercept, k = 4, n = "
  f"{int(b2.n_obs.iloc[0])} patients): all five modules null, the largest being adhesome "
  f"β = {b2.loc['adhesome','beta_exposed_sd_units']:+.2f} SD "
  f"(95% CI {b2.loc['adhesome','ci_low']:+.2f} to {b2.loc['adhesome','ci_high']:+.2f}, "
  f"p = {b2.loc['adhesome','p']:.2f}). The per-cohort estimates point in opposite directions "
  "(GSE294705/GSE294703 negative, GSE154261 positive), which is why pooling returns ~0.")
b3 = BPC[(BPC.contrast == "B3_bcg_exposed_vs_unexposed") & (BPC.matrix_key == "GSE199471")].set_index("module")
A(f"- **B3, BCG-exposed vs primary** — GSE199471 (14 paired cases, per-sample disease state) shows "
  f"the largest BCG-axis effects in the whole track: adhesome g = {b3.loc['adhesome','g']:+.2f} ± "
  f"{b3.loc['adhesome','se_g']:.2f}, yap_targets {b3.loc['yap_targets','g']:+.2f} ± "
  f"{b3.loc['yap_targets','se_g']:.2f}, channels {b3.loc['channels','g']:+.2f} ± "
  f"{b3.loc['channels','se_g']:.2f}. None reaches significance at n = 14 vs 14 and the second "
  "contributing cohort (GSE295809) has a mitomycin, not naive, comparator with n = 3. "
  "**This is a hypothesis, not a result.**")
b4 = BPC[BPC.contrast == "B4_bcg_maintenance_vs_not"].set_index("module")
A(f"- **B4, maintenance vs induction-only BCG** (GSE154261 discovery arm, 47 vs 25): galectins "
  f"g = {b4.loc['galectins','g']:+.2f} ± {b4.loc['galectins','se_g']:.2f}, nuclear "
  f"{b4.loc['nuclear','g']:+.2f} ± {b4.loc['nuclear','se_g']:.2f}; nominal only.\n")

A("## 4. Module × immune compartment — the immunology panel\n")
A("MCP-counter (10 populations, 111 published markers) and ESTIMATE (immune / stromal / combined, "
  "ssGSEA over the published 141-gene sets) computed per sample from the cached log2 matrices. "
  "**Panel genes were removed from the signatures before scoring** — LGALS9 is in the ESTIMATE "
  "immune signature and was dropped (`deconvolution_signature_overlap.csv`), so no correlation "
  "below can be produced by a gene sitting on both sides. Within-cohort partial Spearman "
  "controlling stage_group, tumour samples only, patient-level, pooled on Fisher-z with DL "
  f"(k = {int(IC.k.min())}–{int(IC.k.max())} matrices, up to {int(IC.n_patients_total.max()):,} patients). "
  "Full 5 × 13 matrix: `module_immune_correlation_pooled.csv` (+ per-cohort and leave-one-out).\n")
A("| | fibroblasts | endothelial | monocytic | T cells | CD8 T | cytotoxic | B lineage | NK | mDC | neutrophils | ESTIMATE immune | ESTIMATE stromal |")
A("|---|---|---|---|---|---|---|---|---|---|---|---|---|")
cols = ["MCP_Fibroblasts", "MCP_Endothelial_cells", "MCP_Monocytic_lineage", "MCP_T_cells",
        "MCP_CD8_T_cells", "MCP_Cytotoxic_lymphocytes", "MCP_B_lineage", "MCP_NK_cells",
        "MCP_Myeloid_dendritic_cells", "MCP_Neutrophils", "ESTIMATE_ImmuneScore",
        "ESTIMATE_StromalScore"]
for m in H.MODULES:
    L.append("| " + m + " | " + " | ".join(f"{ic_m.loc[(m, c), 'pooled_rho']:+.2f}" for c in cols) + " |")
A("")
A("Readings that the figures should carry:")
A(f"- The strongest associations in the whole matrix are **stromal, not lymphoid**: yap_targets × "
  f"fibroblasts ρ = {ic_m.loc[('yap_targets','MCP_Fibroblasts'),'pooled_rho']:+.2f} "
  f"(95% CI {ic_m.loc[('yap_targets','MCP_Fibroblasts'),'rho_ci_low']:+.2f} to "
  f"{ic_m.loc[('yap_targets','MCP_Fibroblasts'),'rho_ci_high']:+.2f}, k = "
  f"{int(ic_m.loc[('yap_targets','MCP_Fibroblasts'),'k'])}) and adhesome × fibroblasts "
  f"{ic_m.loc[('adhesome','MCP_Fibroblasts'),'pooled_rho']:+.2f}.")
A(f"- Among immune compartments the **monocyte/macrophage lineage leads**: galectins × monocytic "
  f"ρ = {ic_m.loc[('galectins','MCP_Monocytic_lineage'),'pooled_rho']:+.2f} "
  f"(CI {ic_m.loc[('galectins','MCP_Monocytic_lineage'),'rho_ci_low']:+.2f} to "
  f"{ic_m.loc[('galectins','MCP_Monocytic_lineage'),'rho_ci_high']:+.2f}), yap_targets × monocytic "
  f"{ic_m.loc[('yap_targets','MCP_Monocytic_lineage'),'pooled_rho']:+.2f}, both well above the "
  f"same modules' correlation with T cells "
  f"({ic_m.loc[('galectins','MCP_T_cells'),'pooled_rho']:+.2f} and "
  f"{ic_m.loc[('yap_targets','MCP_T_cells'),'pooled_rho']:+.2f}) and with CD8 T cells "
  f"({ic_m.loc[('galectins','MCP_CD8_T_cells'),'pooled_rho']:+.2f}, "
  f"{ic_m.loc[('yap_targets','MCP_CD8_T_cells'),'pooled_rho']:+.2f}).")
A(f"- The **nuclear-envelope module is the least immune-associated** of the five "
  f"(T cells {ic_m.loc[('nuclear','MCP_T_cells'),'pooled_rho']:+.2f}, CD8 T "
  f"{ic_m.loc[('nuclear','MCP_CD8_T_cells'),'pooled_rho']:+.2f}, monocytic "
  f"{ic_m.loc[('nuclear','MCP_Monocytic_lineage'),'pooled_rho']:+.2f}) while still correlating with "
  f"fibroblasts {ic_m.loc[('nuclear','MCP_Fibroblasts'),'pooled_rho']:+.2f} — consistent with its "
  "stage gradient being carried by the tumour/stromal compartment rather than by infiltrate.")
A("- These are bulk-tissue co-variations. **They do not establish that immune cells express the "
  "machinery**; which compartment carries it is the single-cell track's question, not this one.\n")

A("## 5. Prognostic association\n")
A("Module score as a continuous predictor, per 1 within-cohort SD, adjusted for stage_group where "
  "estimable, patient-level, pooled by DL within endpoint type. No assumption diagnostics were run. "
  "`prognosis_per_cohort.csv`, `prognosis_pooled.csv`, `prognosis_excluded_endpoints.csv`.\n")
pri = PR.set_index(["endpoint", "module"])
A("| endpoint | k | n (events) | strongest module | HR/OR per SD (95% CI) | p | FDR |")
A("|---|---|---|---|---|---|---|")
for ep in PR.endpoint.unique():
    d = PR[PR.endpoint == ep].copy()
    d["dev"] = (d.pooled_log_HR_or_OR).abs()
    r = d.sort_values("dev", ascending=False).iloc[0]
    L.append(f"| {ep} ({r.model}) | {int(r.k)} | {int(r.n_total)} ({int(r.n_events_total)}) | "
             f"{r.module} | {r.pooled_HR_or_OR:.2f} ({r.HR_ci_low:.2f}–{r.HR_ci_high:.2f}) | "
             f"{r.p:.2f} | {r.p_fdr:.2f} |")
A("")
A("Nothing survives FDR correction. The only estimates whose CI nearly excludes 1 are overall "
  f"survival for nuclear (HR {pri.loc[('OS','nuclear'),'pooled_HR_or_OR']:.2f}, "
  f"{pri.loc[('OS','nuclear'),'HR_ci_low']:.2f}–{pri.loc[('OS','nuclear'),'HR_ci_high']:.2f}) and "
  f"adhesome (HR {pri.loc[('OS','adhesome'),'pooled_HR_or_OR']:.2f}, "
  f"{pri.loc[('OS','adhesome'),'HR_ci_low']:.2f}–{pri.loc[('OS','adhesome'),'HR_ci_high']:.2f}), "
  f"from only {int(pri.loc[('OS','nuclear'),'n_total'])} patients and "
  f"{int(pri.loc[('OS','nuclear'),'n_events_total'])} deaths across 4 cohorts. "
  "**The panel is not a prognostic biomarker in these data.**\n")

A("## 6. External validation — TCGA-BLCA only\n")
A("UROMOL2021 was not obtained (EGA controlled access) and **no substitute was used in its place**. "
  "TCGA-BLCA contains no Ta group and no normal samples (`tcga_validation_limitations.csv`), so it "
  "cannot replicate the T2+-vs-Ta or tumour-vs-normal contrasts. What it can test:\n")
tm = TST[(TST.level == "module") & (TST.contrast == "TCGA_pT3pT4_vs_pT2")].set_index("variable")
ta = TST[(TST.level == "module") & (TST.contrast == "TCGA_AJCC_III_IV_vs_II")].set_index("variable")
A("| module | GEO T2+ vs Ta (k=7) | TCGA pT3/pT4 vs pT2 (252 vs 118) | TCGA AJCC III/IV vs II (274 vs 129) |")
A("|---|---|---|---|")
for m in ["yap_targets", "adhesome", "nuclear", "galectins", "channels"]:
    r = mod.loc[("T2plus_vs_Ta", m)]
    L.append(f"| {m} | {r.pooled_g:+.2f} ({r.ci_low:+.2f}, {r.ci_high:+.2f}) | "
             f"{tm.loc[m,'g']:+.2f} ({tm.loc[m,'ci_low']:+.2f}, {tm.loc[m,'ci_high']:+.2f}) | "
             f"{ta.loc[m,'g']:+.2f} ({ta.loc[m,'ci_low']:+.2f}, {ta.loc[m,'ci_high']:+.2f}) |")
A("")
A("The *ordering* of the five modules is reproduced exactly within muscle-invasive disease "
  "(yap_targets > adhesome ≈ nuclear > galectins > channels ≈ 0), at roughly half the magnitude, "
  "which is what a within-MIBC sub-gradient should look like if the Ta→T2+ effect is real. "
  f"For the module × immune matrix, the sign of the partial correlation agrees between the GEO "
  f"pooled estimate and TCGA in **{int(TIC.sign_agrees.sum())} of {len(TIC)}** cells "
  "(`tcga_vs_geo_module_immune_sidebyside.csv`); TCGA's correlations are uniformly stronger, as "
  "expected for one uniformly processed RNA-seq cohort versus a Fisher-z pool over 18–21 "
  "heterogeneous platforms.")
tsv = TSV.set_index("module")
A(f"TCGA overall survival (n = {int(tsv.loc['yap_targets','n'])}, "
  f"{int(tsv.loc['yap_targets','n_events'])} deaths, adjusted for pathologic T group) points the same "
  f"way as the GEO OS pool but is equally weak: yap_targets HR = {tsv.loc['yap_targets','HR_per_SD']:.2f} "
  f"({tsv.loc['yap_targets','ci_low']:.2f}–{tsv.loc['yap_targets','ci_high']:.2f}, "
  f"p = {tsv.loc['yap_targets','p']:.3f}, FDR = {tsv.loc['yap_targets','p_fdr']:.2f}), nuclear "
  f"{tsv.loc['nuclear','HR_per_SD']:.2f} ({tsv.loc['nuclear','ci_low']:.2f}–{tsv.loc['nuclear','ci_high']:.2f}).\n")

A("## 7. What these data do NOT support\n")
for s in [
    "That the mechanosensing panel as a whole is stage-graded. Four of five modules move with "
    "stage, but the channel module does not, and its null is an average of PIEZO1 rising and "
    "PIEZO2/TRPV4 falling. 'The machinery goes up with stage' is wrong as stated.",
    "That the five modules are modules. Mean pairwise gene-gene Spearman is ~0.04 (channels), "
    "~0.05 (galectins) and ~0.09 (nuclear). Only adhesome (~0.28) and YAP targets (~0.33) cohere. "
    "Module scores for the other three are summaries of convenience and must be reported alongside "
    "their gene-level estimates.",
    "That ANKRD1 is a usable YAP-target readout in bladder tissue. It is below 1 log2 unit in ~91% "
    "of samples of the RNA-seq-quantified cohorts.",
    "Any BCG-response association. The one cohort with a true per-sample durable-response call "
    "(GSE176178) has 40 patients and shows no module difference; the pooled recurrence-after-BCG "
    "model over 4 cohorts and 228 patients is null with per-cohort estimates in opposite "
    "directions. Nothing here supports a per-sample BCG-response claim.",
    "That BCG remodels the machinery. The suggestive GSE199471 effects (adhesome g ≈ +0.85) come "
    "from 14 paired cases; the only other contributing cohort compares BCG with mitomycin at n = 3. "
    "This axis is underpowered, not negative.",
    "That the panel is prognostic. No pooled HR or OR survives FDR in any endpoint, in GEO or in "
    "TCGA.",
    "That immune cells express the machinery. Every correlation here is bulk-tissue co-variation, "
    "and the largest partners are fibroblasts and endothelium, not leukocytes. Compartment "
    "assignment is the single-cell track's job.",
    "Replication of the Ta→T2+ contrast in an independent cohort. TCGA-BLCA has no Ta group; it "
    "validates a within-MIBC sub-gradient only. UROMOL2021, the cohort that would have supplied "
    "Ta/T1 external data, is under EGA controlled access and was not obtained.",
    "Independence of all pooled cohorts. 93 Lund 'UC_dddd' patient ids are shared between GSE19915 "
    "and GSE32548, and 24 patients appear in both GSE19915 platform matrices; both pairs enter the "
    "meta-analysis as separate cohorts. Leave-one-cohort-out bounds the impact but does not remove it.",
    "Any statement about mechanical versus chemical macrophage activation. No Project-M signature "
    "was computed, projected or used anywhere in this track.",
]:
    A(f"- {s}")
A("")
A("## 8. Files\n")
for fn in sorted(os.listdir(R)):
    if fn.endswith(".csv") or fn.endswith(".csv.gz"):
        A(f"- `{fn}`")
A("")

out = os.path.join(R, "RESULTS_SUMMARY.md")
open(out, "w").write("\n".join(L))
print("wrote", out, len("\n".join(L)), "chars")
```
