## Supplementary material for "Mechanosensing machinery in human bladder tumors is a myeloid program": Analysis code: hb_lib.py

```
"""Project H — Phase 2, bulk track. Shared loaders and statistics.

All inputs come from the verified Phase-1 cache
  H/数据/cache_matrices/
All outputs go to
  H/数据/results_bulk/
Nothing is written to the sandbox workspace.
"""
import os
import re
import warnings

import numpy as np
import pandas as pd
from scipy import stats as sps

BASE = "/Users/zhaoqingcong/Documents/My Mac/Documents/Stony Brook/Code/Claude/bioinfo project/H"
CACHE = os.path.join(BASE, "数据", "cache_matrices")
RES = os.path.join(BASE, "数据", "results_bulk")
PANEL_CSV = os.path.join(BASE, "数据", "gene_panel_v1.csv")
os.makedirs(RES, exist_ok=True)

MODULES = ["channels", "yap_targets", "adhesome", "nuclear", "galectins"]

# ---------------------------------------------------------------- lead decisions
# matrices excluded from every panel / module statistic (kept in coverage tables)
EXCLUDE_MATRIX = [
    "GSE5479",                  # GPL4060 custom array, 3/24 panel genes
    "GSE244895",                # deposited matrix pre-filtered to 4,640 genes, 4/24
    "GSE146870-GPL10558",       # whole cohort dropped (overlap, 47 arrays/18 patients)
    "GSE146870-GPL6947",
    "GSE154261_validation26",   # submitter header malformed, column identity inferred
]
EXCLUDE_GSM = ["GSM340542"]     # GSE37815: mouse haematopoietic sample mis-filed by submitter


# ---------------------------------------------------------------- panel / manifest
def load_panel():
    p = pd.read_csv(PANEL_CSV)
    p["module"] = pd.Categorical(p["module"], categories=MODULES, ordered=True)
    return p


def load_manifest():
    return pd.read_csv(os.path.join(CACHE, "MANIFEST.csv"))


def retained_matrix_keys():
    mf = load_manifest()
    mf = mf[mf["n_genes"] > 0]                       # drops the TCGA clinical row
    keys = [k for k in mf["matrix_key"].tolist() if k not in EXCLUDE_MATRIX]
    return keys


def load_matrix(matrix_key):
    mf = load_manifest()
    row = mf.loc[mf["matrix_key"] == matrix_key].iloc[0]
    path = os.path.join(CACHE, row["file"])
    df = pd.read_csv(path, sep="\t", index_col=0)
    df.index = df.index.astype(str)
    return df


# ---------------------------------------------------------------- sample metadata
def load_samples():
    s = pd.read_csv(os.path.join(CACHE, "samples.csv"), dtype=str)
    for c in ["outcome_recurrence", "outcome_progression", "outcome_survival_time",
              "outcome_survival_event", "age", "in_cached_matrix"]:
        s[c] = pd.to_numeric(s[c], errors="coerce")
    return s


def overlap_drop_gsms():
    dl = pd.read_csv(os.path.join(CACHE, "overlap_drop_list.csv"))
    return set(dl["gsm_to_drop"].astype(str))


# ---------------------------------------------------------------- patient identifiers
# Derived in Phase 2 from GEO per-sample characteristics (H/数据/_audit_geo_detail.json)
# and from sample titles.  Rule per cohort, and whether the rule is *stated* by the
# submitter (a real patient field) or *derived* from a title pattern.
PATIENT_RULES = {
    "GSE120736":  ("title_after_colon",  "derived", "'BCxxx: bl-N' -> patient = bl-N"),
    "GSE128959":  ("char",               "stated",  "GEO characteristic 'patient identifier' (P_1..P_71)"),
    "GSE199471":  ("char",               "stated",  "GEO characteristic 'case' (P6..; 14 cases)"),
    "GSE69795":   ("char_pair",          "stated",  "'pretreatment sample record-pair' links the surgery sample to its TUR sample"),
    "GSE293398":  ("title_numprefix",    "derived", "title '<n><s|g>' -> patient = <n>; s=normal bladder, g=tumour"),
    "GSE19915":   ("title_uc",           "derived", "title '(UC|N)_dddd_k_...' -> patient = (UC|N)_dddd"),
    "GSE32548":   ("title_uc",           "derived", "title 'Bladder tumor UC_dddd_k...' -> patient = UC_dddd (same Lund numbering as GSE19915)"),
    "GSE83586":   ("title_self",         "derived", "title 'BLCA_Cx_n' unique per patient"),
    "GSE169455":  ("title_self",         "derived", "title 'BLCA_Cx_n' unique per patient"),
    "TCGA-BLCA":  ("tcga",               "stated",  "first 12 characters of the TCGA barcode"),
}
# cohorts with no patient field and no informative title pattern: samples treated as
# independent.  Flagged in every output table via `patient_id_source`.
PATIENT_ASSUMED_ONE_PER_SAMPLE = [
    "GSE136401", "GSE154261", "GSE163899", "GSE176178", "GSE294703", "GSE294705",
    "GSE295809", "GSE344756", "GSE37815", "GSE48075", "GSE48276", "GSE293398_single",
]


def _geo_characteristics():
    """gsm -> {tag: value} for every sample of every Tier-1 series."""
    import json
    with open(os.path.join(BASE, "数据", "_audit_geo_detail.json")) as fh:
        det = json.load(fh)["det"]
    out = {}
    for acc, rec in det.items():
        for smp in rec.get("samples", []):
            out[smp["accession"]] = {c["tag"]: c["value"] for c in smp.get("characteristics", [])}
    return out


def add_patient_ids(s):
    """Add patient_id / patient_id_source / patient_id_evidence to a samples frame."""
    ch = _geo_characteristics()
    pid, src, ev = [], [], []
    for _, r in s.iterrows():
        co, gsm, title = r["cohort"], r["gsm"], str(r["sample_title"])
        rule = PATIENT_RULES.get(co)
        p = None
        if rule is None:
            p, kind = gsm, "sample==patient (assumed; no patient field, no title pattern)"
        else:
            how, evidence, _desc = rule
            kind = evidence
            if how == "char":
                c = ch.get(gsm, {})
                p = c.get("patient identifier") or c.get("case")
            elif how == "char_pair":
                c = ch.get(gsm, {})
                p = c.get("pretreatment sample record-pair") or title
            elif how == "title_after_colon":
                p = title.split(":")[-1].strip() if ":" in title else title
            elif how == "title_numprefix":
                m = re.match(r"^(\d+)", title)
                p = m.group(1) if m else title
            elif how == "title_uc":
                m = re.search(r"((?:UC|N)_\d+)", title)
                p = m.group(1) if m else title
            elif how == "title_self":
                p = title
            elif how == "tcga":
                p = gsm[:12]
            if p is None:
                p, kind = gsm, "sample==patient (fallback; characteristic missing)"
        pid.append(f"{co}|{p}")
        src.append(kind)
        ev.append(rule[2] if rule else "no patient identifier available in GEO")
    s = s.copy()
    s["patient_id"] = pid
    s["patient_id_source"] = src
    s["patient_id_rule"] = ev
    return s


# ---------------------------------------------------------------- TCGA
def load_tcga_clinical():
    cl = pd.read_csv(os.path.join(CACHE, "TCGA-BLCA", "TCGA-BLCA_clinical.csv"), dtype=str)
    return cl


# ---------------------------------------------------------------- effect sizes
def hedges_g(x, y):
    """Hedges' g (group1 - group2) and its variance.  Standard small-sample
    correction J = 1 - 3/(4*(n1+n2-2)-1)."""
    x = np.asarray(pd.to_numeric(pd.Series(x), errors="coerce").dropna(), float)
    y = np.asarray(pd.to_numeric(pd.Series(y), errors="coerce").dropna(), float)
    n1, n2 = len(x), len(y)
    if n1 < 2 or n2 < 2:
        return np.nan, np.nan, n1, n2
    s1, s2 = x.std(ddof=1), y.std(ddof=1)
    sp2 = ((n1 - 1) * s1 ** 2 + (n2 - 1) * s2 ** 2) / (n1 + n2 - 2)
    if sp2 <= 0:
        return np.nan, np.nan, n1, n2
    dd = (x.mean() - y.mean()) / np.sqrt(sp2)
    J = 1.0 - 3.0 / (4.0 * (n1 + n2 - 2) - 1.0)
    g = J * dd
    var = J ** 2 * ((n1 + n2) / (n1 * n2) + dd ** 2 / (2.0 * (n1 + n2 - 2)))
    return g, var, n1, n2


def dl_pool(eff, var, labels=None):
    """DerSimonian-Laird random-effects pooling.

    statsmodels.stats.meta_analysis.combine_effects(method_re='dl') is used for the
    pooling itself.  statsmodels does not truncate the DL between-study variance at
    zero; the standard DL formulation does, so tau^2 and I^2 are truncated here and
    when tau^2 truncates to 0 the (identical) fixed-effect estimate is reported, which
    is what DL with tau^2 = 0 gives.
    """
    from statsmodels.stats.meta_analysis import combine_effects
    eff = np.asarray(eff, float)
    var = np.asarray(var, float)
    ok = np.isfinite(eff) & np.isfinite(var) & (var > 0)
    eff, var = eff[ok], var[ok]
    if labels is not None:
        labels = [l for l, o in zip(labels, ok) if o]
    k = len(eff)
    out = dict(k=k, pooled=np.nan, se=np.nan, ci_low=np.nan, ci_high=np.nan, p=np.nan,
               tau2=np.nan, I2=np.nan, Q=np.nan, Q_df=np.nan, Q_p=np.nan,
               cohorts="|".join(labels) if labels else "")
    if k == 0:
        return out
    if k == 1:
        se = float(np.sqrt(var[0]))
        z = eff[0] / se
        out.update(pooled=float(eff[0]), se=se, ci_low=float(eff[0] - 1.96 * se),
                   ci_high=float(eff[0] + 1.96 * se), p=float(2 * sps.norm.sf(abs(z))),
                   tau2=0.0, I2=0.0, Q=0.0, Q_df=0, Q_p=np.nan)
        return out
    with warnings.catch_warnings():
        warnings.simplefilter("ignore")
        r = combine_effects(eff, var, method_re="dl")
    tau2 = float(r.tau2)
    Q = float(r.q)
    df = k - 1
    Qp = float(sps.chi2.sf(Q, df))
    if tau2 <= 0:
        pooled = float(r.mean_effect_fe)
        se = float(r.sd_eff_w_fe)
        tau2 = 0.0
        I2 = 0.0
    else:
        pooled = float(r.mean_effect_re)
        se = float(r.sd_eff_w_re)
        I2 = float(max(0.0, (Q - df) / Q)) * 100.0
    z = pooled / se if se > 0 else np.nan
    out.update(pooled=pooled, se=se, ci_low=pooled - 1.96 * se, ci_high=pooled + 1.96 * se,
               p=float(2 * sps.norm.sf(abs(z))) if np.isfinite(z) else np.nan,
               tau2=tau2, I2=I2, Q=Q, Q_df=df, Q_p=Qp)
    return out


def dl_pool_loo(eff, var, labels):
    """Leave-one-cohort-out DL pooling.  Returns a list of dicts."""
    eff = list(eff); var = list(var); labels = list(labels)
    rows = []
    n = len(eff)
    for i in range(n):
        e = [eff[j] for j in range(n) if j != i]
        v = [var[j] for j in range(n) if j != i]
        l = [labels[j] for j in range(n) if j != i]
        r = dl_pool(e, v, l)
        r["left_out"] = labels[i]
        rows.append(r)
    return rows


def fisher_z(rho, n, n_covar=0):
    """Fisher z transform of a (partial) correlation and its variance."""
    if not np.isfinite(rho) or n is None or n - 3 - n_covar <= 0:
        return np.nan, np.nan
    rho = min(max(rho, -0.999999), 0.999999)
    return float(np.arctanh(rho)), float(1.0 / (n - 3 - n_covar))


def inv_fisher_z(z):
    return float(np.tanh(z))


# ---------------------------------------------------------------- stage label audit
_TMAP = {"TA": "Ta", "T1": "T1", "T2": "T2plus", "T3": "T2plus", "T4": "T2plus"}


def stage_label_quality(stage_raw, stage_group):
    """Is the harmonised stage_group actually *stated* by the submitter for this sample?

    Phase-1 coded three kinds of label that are not a stated T category but were folded
    into `Ta`:  GSE163899 'NMIBC (Ta/T1 not resolved)', GSE199471 'NMIBC (stage not
    resolved)', GSE344756 'Ta/T1 (is_t2_higher=0)'.  One GSE128959 sample whose stage is
    'Metastasis' was also folded into Ta.  Returns 'stated' / 'ambiguous' / 'excluded'
    / 'na'.
    """
    if not isinstance(stage_raw, str) or stage_group in (None, "", "other_NA"):
        return "na"
    if stage_group == "normal":
        return "stated"
    u = stage_raw.upper()
    if "METASTA" in u:
        return "excluded"
    if "NOT RESOLVED" in u or "TA/T1" in u:
        return "ambiguous"
    toks = set(_TMAP[t] for t in re.findall(r"T[A1234]", u) if t in _TMAP)
    if len(toks) == 1 and next(iter(toks)) == stage_group:
        return "stated"
    if len(toks) == 0:
        return "na"
    return "ambiguous"


def add_stage_quality(df):
    df = df.copy()
    df["stage_label_quality"] = [stage_label_quality(a, b)
                                 for a, b in zip(df["stage_raw"], df["stage_group"])]
    return df


def collapse(S, by, scorecols=None):
    """Collapse the sample-level table to one row per group in `by` (mean of scores)."""
    if scorecols is None:
        scorecols = [f"score_{m}" for m in MODULES]
    agg = {c: (c, "mean") for c in scorecols}
    out = S.groupby(by, as_index=False, dropna=False).agg(n_samples=("gsm", "size"), **agg)
    return out


# ---------------------------------------------------------------- misc
def bh_fdr(p):
    p = np.asarray(p, float)
    out = np.full_like(p, np.nan, dtype=float)
    ok = np.isfinite(p)
    if ok.sum() == 0:
        return out
    pv = p[ok]
    order = np.argsort(pv)
    ranked = pv[order]
    m = len(pv)
    adj = ranked * m / (np.arange(m) + 1)
    adj = np.minimum.accumulate(adj[::-1])[::-1]
    adj = np.minimum(adj, 1.0)
    res = np.empty(m)
    res[order] = adj
    out[ok] = res
    return out
```
