## Supplementary material for "Mechanosensing machinery in human bladder tumors is a myeloid program": Analysis code: manuscript_gate.py

````
#!/usr/bin/env python3
"""manuscript_gate -- a pre-save regression gate for scientific manuscripts.

Run it after ANY edit and before ANY save. Non-zero exit means do not save.

    python manuscript_gate.py path/to/manuscript.md [--docx path/to.docx]
                              [--config path/to/gate.config.json] [--json]

Most checks need no configuration: they compare the document against itself
(figure captions against in-text citations, citation markers against the
reference list, enumerated sub-counts against their stated total). Supply a
config only for the few that need outside knowledge -- the journal's abstract
limit and any numbers that must match a source data table.

Every check here exists because that class of error was actually made while
writing a paper in this project. Prose and figures drift when a section is
inserted; this catches the drift instead of a reviewer catching it.

Config (all keys optional), gate.config.json next to the manuscript:
{
  "abstract_max_words": 350,
  "keywords_range": [5, 8],
  "figure_panels": {"2": "abcdef"},        # override caption-derived panels
  "n_supplementary": 34,                    # else inferred from the text
  "require_doi": true,
  "expect_em_dash": 0,
  "spelling": "american",                   # "american" | "british" | "off"
  "numeric_checks": [
    {"label": "yap stromal-adjusted",
     "claimed": 0.43, "tolerance": 0.006,
     "csv": "数据/results_bulk/stage_composition_adjusted.csv",
     "where": {"arm": "primary_stated_stage_only", "level": "module",
               "contrast": "T2plus_vs_Ta", "variable": "yap_targets",
               "adjustment": "estimate_stromal"},
     "column": "pooled_g"}
  ]
}
"""
import sys, os, re, json, itertools, argparse

CITE = re.compile(r"\((\d{1,2}(?:\s*[,\u2013-]\s*\d{1,2})*)\)")
CRUTCH = ["Furthermore", "Moreover", "Consequently", "Notably,", "It is worth noting",
          "It should be noted", "serves as", "serve as", "functions as", "stands as",
          "delve", "tapestry", "testament", "In conclusion", "Importantly,", "Additionally,"]
ENUM = ["First", "Second", "Third", "Finally"]
# British spellings are generated from stems, so that nouns which merely look
# similar are never caught: "organis" yields organise/organised/organising but
# not "organism"; "realis" yields realise but not "realistic"; "analys" yields
# analyse/analysed/analysing but not "analyses", which is the American plural
# of "analysis".
_IS_STEMS = ["normalis", "standardis", "characteris", "summaris", "categoris", "recognis",
             "emphasis", "stabilis", "minimis", "maximis", "prioritis", "synthesis", "organis",
             "localis", "optimis", "hypothesis", "polaris", "harmonis", "utilis", "visualis",
             "randomis", "regularis", "generalis", "specialis", "realis", "finalis", "formalis",
             "authoris", "colonis", "immunis", "sensitis", "metabolis", "crystallis", "sterilis",
             "oxidis", "hybridis", "aerosolis", "atomis", "ionis", "rationalis", "neutralis",
             "equalis", "modernis", "digitis", "mobilis", "homogenis", "pasteuris", "penalis",
             "itemis", "familiaris", "parameteris", "linearis", "discretis", "serialis"]
_YS_STEMS = ["analys", "paralys", "catalys", "paralys", "paralys", "dialys", "paralys"]
_BRITISH = {s + suf for s in _IS_STEMS for suf in ("e", "es", "ed", "ing", "ation", "ations")}
_BRITISH |= {s + suf for s in _YS_STEMS for suf in ("e", "ed", "ing")}
_BRITISH |= {"colour", "colours", "coloured", "colouring", "tumour", "tumours", "behaviour",
             "behaviours", "neighbour", "neighbours", "neighbourhood", "labour", "honour",
             "favour", "favours", "favoured", "rigour", "vigour", "odour", "grey", "programme",
             "programmes", "centred", "centre", "centres", "fibre", "fibres", "litre", "metre",
             "defence", "offence", "licence", "practise", "labelled", "labelling", "modelled",
             "modelling", "travelled", "signalling", "sulphur", "haemoglobin", "paediatric",
             "foetal", "aetiology", "anaemia", "leucocyte", "ageing", "judgement", "catalogue",
             "analogue", "dialogue", "aluminium"}
_AMERICAN = {s[:-1] + "z" + suf for s in _IS_STEMS for suf in ("e", "es", "ed", "ing", "ation", "ations")}
_AMERICAN |= {s[:-1] + "z" + suf for s in _YS_STEMS for suf in ("e", "ed", "ing")}
_AMERICAN |= {"color", "colors", "colored", "tumor", "tumors", "behavior", "neighbor", "labor",
              "honor", "favor", "rigor", "vigor", "odor", "gray", "program", "centered", "center",
              "fiber", "defense", "offense", "license", "labeled", "labeling", "modeled",
              "modeling", "signaling", "sulfur", "hemoglobin", "pediatric", "fetal", "etiology",
              "anemia", "leukocyte", "aging", "judgment", "catalog", "analog", "dialog", "aluminum"}


def _british_hits(text):
    return {w for w in re.findall(r"\b[A-Za-z]{4,}\b", text) if w.lower() in _BRITISH}


def _american_hits(text):
    return {w for w in re.findall(r"\b[A-Za-z]{4,}\b", text) if w.lower() in _AMERICAN}


def cite_nums(group):
    out = []
    for part in re.split(r",\s*", group):
        if re.match(r"^\d+\s*[\u2013-]\s*\d+$", part):
            a, b = re.split(r"\s*[\u2013-]\s*", part)
            out += list(range(int(a), int(b) + 1))
        elif part.strip().isdigit():
            out.append(int(part))
    return out


class Gate:
    def __init__(self, md, cfg, docx_path=None):
        self.md, self.cfg, self.docx_path = md, cfg, docx_path
        self.root = os.path.dirname(os.path.abspath(md))
        text = open(md, encoding="utf-8").read()
        # drafting notes are written as leading blockquotes and are not the paper
        text = re.sub(r"^>.*$", "", text, flags=re.M)
        text = re.sub(r"```.*?```", "", text, flags=re.S)
        if "## References" in text:
            self.body, self.refs = text.split("## References", 1)
        else:
            self.body, self.refs = text, ""
        self.text = text
        self.fails, self.passes = [], []

    def ok(self, cond, label, detail=""):
        (self.passes if cond else self.fails).append(label + (f" :: {detail}" if detail else ""))

    # ---- helpers -------------------------------------------------------
    def captions(self):
        """{figure number: set of panel letters described in its caption}"""
        out = {}
        for m in re.finditer(r"\*\*(?:Figure|Fig\.?)\s*(\d+)[.:].*?\*\*(.*?)(?=\n\n)", self.body, re.S):
            out[int(m.group(1))] = set(re.findall(r"\(([a-h])\)", m.group(2)))
        return out

    def body_without_captions(self):
        out = self.body
        for m in reversed(list(re.finditer(r"\*\*(?:Figure|Fig\.?)\s*\d+[.:].*?(?=\n\n)", self.body, re.S))):
            out = out[:m.start()] + " " * (m.end() - m.start()) + out[m.end():]
        return out

    def sentences(self, txt=None):
        x = txt if txt is not None else self.body
        x = re.sub(r"\*\*(?:Figure|Fig\.?)\s*\d+[.:].*?(?=\n\n)", "", x, flags=re.S)
        x = re.sub(r"^#.*$", "", x, flags=re.M)
        x = re.sub(r"^\|.*$", "", x, flags=re.M)
        return [s.strip() for s in re.split(r"(?<=[.!?])\s+", re.sub(r"\s+", " ", x)) if len(s.split()) >= 4]

    # ---- checks --------------------------------------------------------
    def check_references(self):
        if not self.refs.strip():
            return
        listed = [int(x) for x in re.findall(r"^(\d+)[.\t]\s*", self.refs, re.M)]
        if not listed:
            return
        markers = sum(len(cite_nums(m.group(1))) for m in CITE.finditer(self.body))
        if markers < max(3, len(listed) // 4):
            self.passes.append("author-year citation style detected; numeric-order checks skipped")
            return
        n = len(listed)
        first = {}
        for m in CITE.finditer(self.body):
            for k in cite_nums(m.group(1)):
                first.setdefault(k, m.start())
        order = [k for k, _ in sorted(first.items(), key=lambda kv: kv[1])]
        self.ok(listed == list(range(1, n + 1)), "reference list numbered 1..N contiguously",
                f"{listed[:6]}...")
        self.ok(order == list(range(1, n + 1)),
                "citations numbered in order of first appearance", f"got {order[:14]}...")
        self.ok(set(order) == set(listed), "every reference cited; every citation listed",
                f"uncited={sorted(set(listed) - set(order))[:6]} dangling={sorted(set(order) - set(listed))[:6]}")
        if self.cfg.get("require_doi", True):
            dois = len(re.findall(r"doi:\s*10\.", self.refs, re.I))
            self.ok(dois == n, "every reference carries a DOI", f"{dois}/{n}")

    def check_figures(self):
        caps = self.captions()
        if not caps:
            return
        override = {int(k): v for k, v in self.cfg.get("figure_panels", {}).items()}
        txt = self.body_without_captions()
        cites = []
        for m in re.finditer(r"(?:[Ff]igure|[Ff]ig\.?)\s*(\d{1,2})\s*\(?([a-h])?\)?((?:,\s*\(?\d{0,2}[a-h]\)?)*)", txt):
            n = int(m.group(1))
            if m.group(2):
                cites.append((m.start(), n, m.group(2)))
            else:
                cites.append((m.start(), n, None))
            for mm in re.finditer(r"(\d{0,2})([a-h])", m.group(3) or ""):
                cites.append((m.start(), int(mm.group(1)) if mm.group(1) else n, mm.group(2)))
        firstfig = {}
        for pos, n, _ in cites:
            firstfig.setdefault(n, pos)
        order = [n for n, _ in sorted(firstfig.items(), key=lambda kv: kv[1])]
        self.ok(order == sorted(caps), "figures first cited in numerical order", str(order))
        self.ok(set(order) == set(caps), "every figure cited in the text; every cited figure has a caption",
                f"caption-only={sorted(set(caps) - set(order))} text-only={sorted(set(order) - set(caps))}")
        for n in sorted(caps):
            expect = list(override.get(n, "".join(sorted(caps[n]))))
            if not expect:
                continue
            seen = []
            for pos, nn, l in sorted(cites):
                if nn == n and l and l not in seen:
                    seen.append(l)
            if self.cfg.get("require_panel_citations", True):
                self.ok(set(seen) == set(expect),
                        f"Figure {n}: every panel in the caption is cited in the text",
                        f"caption {''.join(expect)} vs cited {''.join(seen)}")
            self.ok(seen == sorted(seen),
                    f"Figure {n}: panels first cited in alphabetical order", f"got {''.join(seen)}")

    def check_supplementary(self):
        cited = set()
        for m in re.finditer(r"\bS(\d{1,2})(?:\s*[-\u2013]\s*S?(\d{1,2}))?\b", self.body):
            a = int(m.group(1)); b = int(m.group(2)) if m.group(2) else a
            if b >= a:
                cited |= set(range(a, b + 1))
        if not cited:
            return
        declared = self.cfg.get("n_supplementary")
        ranges = [int(s) for s in re.findall(r"S1\s*[-\u2013]\s*S(\d{1,2})", self.body)]
        n = declared or (max(ranges) if ranges else None)
        if n is None:
            self.passes.append("supplementary tables cited; no S1-Sn range declared, completeness not enforced")
            return
        missing = [i for i in range(1, n + 1) if i not in cited]
        self.ok(not missing, f"Supplementary S1..S{n} all cited", f"missing {missing}")
        stale = [int(s) for s in re.findall(r"S1\s*[-\u2013]\s*S(\d{1,2})", self.body) if int(s) != n]
        self.ok(not stale, "no stale 'S1-Sxx' summary range", f"found S1-S{stale}")

    def check_subcounts(self):
        """A sentence that states a total and then enumerates parts of it must add up.

        The partition may be of the stated total or of an intermediate subset
        ("Of the 24 genes, 17 reached FDR < 0.05, 13 increasing and 4 decreasing":
        13 + 4 = 17, not 24). So the rule is: some number in the sentence must be
        the sum of two or more of the others. Only when no such partition exists
        is the enumeration broken.
        """
        for s in self.sentences():
            if not re.search(r"\bOf (?:the )?[\d,]+\b", s):
                continue
            nums = [int(x.replace(",", "")) for x in re.findall(r"\b(\d{1,3}(?:,\d{3})*)\b", s)]
            nums = [n for n in nums if n > 0]
            if len(nums) < 3:
                continue
            hit = False
            for i, target in enumerate(nums):
                rest = nums[:i] + nums[i + 1:]
                if any(sum(c) == target for k in (2, 3, 4, 5) for c in itertools.combinations(rest, k)):
                    hit = True
                    break
            self.ok(hit, "a stated total equals the sum of its enumerated parts", s[:95])

    def check_numbers(self):
        checks = self.cfg.get("numeric_checks") or []
        if not checks:
            return
        import pandas as pd
        for c in checks:
            path = c["csv"] if os.path.isabs(c["csv"]) else os.path.join(self.root, c["csv"])
            if not os.path.exists(path):
                path = os.path.join(self.root, "..", c["csv"])
            try:
                df = pd.read_csv(path)
                for k, v in (c.get("where") or {}).items():
                    df = df[df[k] == v]
                truth = float(df.iloc[0][c["column"]])
            except Exception as e:
                self.ok(False, f"source lookup: {c['label']}", f"{type(e).__name__}: {e}")
                continue
            tol = c.get("tolerance", 0.006)
            self.ok(abs(float(c["claimed"]) - truth) <= tol,
                    f"text matches source table: {c['label']}",
                    f"text {c['claimed']} vs table {truth:.4f}")

    def check_prose(self):
        sents = self.sentences()
        dup = sorted({s for s in sents if sents.count(s) > 1})
        self.ok(not dup, "no duplicated sentence", (dup[0][:90] if dup else ""))
        # The em-dash rule targets narrative prose.  CRediT author-contribution phrases
        # ("writing — original draft") and published titles inside the reference list
        # carry dashes that are not the author's stylistic choice, so they are excluded.
        prose = re.split(r"\n#+\s*(?:Author Contributions|References)\b", self.body)[0]
        em = prose.count("\u2014")
        self.ok(em <= self.cfg.get("expect_em_dash", 0), "no em dash in the body", str(em))
        mode = self.cfg.get("spelling", "american")
        if mode == "american":
            hits = sorted(_british_hits(self.body))
            self.ok(not hits, "American spelling throughout the body", str(hits[:8]))
        elif mode == "british":
            hits = sorted(_american_hits(self.body))
            self.ok(not hits, "British spelling throughout the body", str(hits[:8]))
        elif mode == "consistent":
            b, a = sorted(_british_hits(self.body)), sorted(_american_hits(self.body))
            self.ok(not (b and a), "one spelling convention throughout the body",
                    f"british {b[:5]} mixed with american {a[:5]}")
        found = {w: self.body.count(w) for w in CRUTCH if self.body.count(w)}
        self.ok(not found, "no crutch transitions or academic-disguise verbs", str(found))
        enum = {w: len(re.findall(rf"(?<![A-Za-z]){w}, ", self.body)) for w in ENUM}
        enum = {k: v for k, v in enum.items() if v}
        self.ok(not enum, "no mechanical First/Second/Finally enumeration", str(enum))

    def check_front_matter(self):
        lim = self.cfg.get("abstract_max_words")
        if lim and "## Abstract" in self.text:
            ab = self.text.split("## Abstract", 1)[1].lstrip("\n")
            ab = re.split(r"\n\n\*\*Keywords|\n##", ab)[0]
            self.ok(len(ab.split()) <= lim, f"abstract <= {lim} words", f"{len(ab.split())}")
        rng = self.cfg.get("keywords_range")
        if rng and "**Keywords:**" in self.text:
            kw = self.text.split("**Keywords:**", 1)[1].split("\n")[0].split(",")
            self.ok(rng[0] <= len(kw) <= rng[1], f"{rng[0]}-{rng[1]} keywords", str(len(kw)))

    def check_sections(self):
        heads = re.findall(r"^#{2,3}\s+(\d+(?:\.\d{1,2})?)\s", self.body, re.M)
        for prefix in sorted({h.split(".")[0] for h in heads if "." in h}):
            got = [h for h in heads if h.startswith(prefix + ".")]
            want = [f"{prefix}.{i}" for i in range(1, len(got) + 1)]
            self.ok(got == want, f"section {prefix}.x numbering contiguous", str(got))
        refs_to = sorted(set(re.findall(r"[Ss]ection[s]?\s+(\d+\.\d{1,2})", self.body)))
        missing = [r for r in refs_to if r not in heads]
        self.ok(not missing, "every cross-referenced section exists", str(missing))

    def check_docx(self):
        if not self.docx_path or not os.path.exists(self.docx_path):
            return
        try:
            import docx
            from docx.oxml.ns import qn
        except ImportError:
            return
        d = docx.Document(self.docx_path)
        paras = [p.text for p in d.paragraphs]
        seq = []
        for p in d.paragraphs:
            if p._element.findall('.//' + qn('w:drawing')):
                seq.append("I")
            m = re.match(r"^(?:Figure|Fig\.?)\s*(\d+)[.:]", p.text)
            if m:
                seq.append(m.group(1))
        caps = sorted(self.captions())
        if caps and seq:
            want = "".join(f"I{i}" for i in caps)
            self.ok("".join(seq) == want,
                    "docx: every image immediately followed by its caption, in order", "".join(seq))
            self.ok(len(d.inline_shapes) == len(caps), "docx: all figures embedded",
                    f"{len(d.inline_shapes)}/{len(caps)}")
        fonts = {r.font.name for p in d.paragraphs for r in p.runs} - {None}
        if len(fonts) == 1:
            self.ok(True, f"docx: single font family ({fonts.pop()})")
        elif fonts:
            self.ok(False, "docx: one font family throughout", str(sorted(fonts)[:5]))
        ast = sum(x.count("*") for x in paras)
        self.ok(ast <= self.cfg.get("allowed_docx_asterisks", 2),
                "docx: no leaked markdown asterisks", str(ast))

    def run(self):
        for fn in (self.check_references, self.check_figures, self.check_supplementary,
                   self.check_subcounts, self.check_numbers, self.check_prose,
                   self.check_front_matter, self.check_sections, self.check_docx):
            try:
                fn()
            except Exception as e:
                self.fails.append(f"{fn.__name__} crashed :: {type(e).__name__}: {e}")
        return self


def main():
    ap = argparse.ArgumentParser()
    ap.add_argument("manuscript")
    ap.add_argument("--docx")
    ap.add_argument("--config")
    ap.add_argument("--json", action="store_true")
    a = ap.parse_args()
    cfg_path = a.config or os.path.join(os.path.dirname(os.path.abspath(a.manuscript)), "gate.config.json")
    cfg = json.load(open(cfg_path, encoding="utf-8")) if os.path.exists(cfg_path) else {}
    g = Gate(a.manuscript, cfg, a.docx).run()
    if a.json:
        print(json.dumps({"passed": len(g.passes), "failed": len(g.fails), "failures": g.fails},
                         ensure_ascii=False, indent=1))
    else:
        print(f"{os.path.basename(a.manuscript)}:  PASS {len(g.passes)}   FAIL {len(g.fails)}"
              + ("   (config: none)" if not cfg else ""))
        for f in g.fails:
            print("  FAIL:", f)
    return 1 if g.fails else 0


if __name__ == "__main__":
    sys.exit(main())
````
