## Supplementary material for "Mechanosensing machinery in human bladder tumors is a myeloid program": Analysis code: phase2_single_cell_analysis.py

```
"""Project H — Phase 2, single-cell track.

Reproduces the result tables in H/数据/results_sc/ from the Phase-1 cache
H/数据/cache_sc/.  Conda env `scrna` (scanpy, anndata, h5py, statsmodels,
pyarrow, scipy).  Stage 1 streams the 24 panel genes + 9 reference markers out
of the HDF5 CSR blocks of each .h5ad into H/数据/_sc_panelcache/ (memory
bounded, ~3 min for 1.23 M cells); every later stage reads only those parquet
files.  Run top to bottom:  python phase2_single_cell_analysis.py

Key conventions
  * "scaled expression" = within-dataset z-score of log1p(CP10K); every
    cross-dataset comparison is therefore of relative position inside its own
    dataset and is immune to the normalisation differences between submissions
    (GSE267964/GSE270224/GSE270225 ship log-normalised values).
  * pseudobulk = sum(panel counts)/sum(total counts) * 1e6, log2(x+1); the
    inferential unit is the library, never the cell.
  * every table carries a high_confidence (obs.compartment_confidence=='high',
    primary) and an all_cells version in the same file.
  * CCN2/CCN1 are stored as CTGF/CYR61 in GSE169379, GSE171351, GSE211388,
    GSE293189, GSE293860 and are resolved by alias in stage 1b.
"""
import os, json, time
import numpy as np, pandas as pd, h5py, anndata as ad
from scipy import stats
from statsmodels.stats.multitest import multipletests

BASE = ("/Users/zhaoqingcong/Documents/My Mac/Documents/Stony Brook/Code/"
        "Claude/bioinfo project/H/数据")
CS, PC, OUT = f"{BASE}/cache_sc", f"{BASE}/_sc_panelcache", f"{BASE}/results_sc"
os.makedirs(PC, exist_ok=True); os.makedirs(OUT, exist_ok=True)

panel = pd.read_csv(f"{BASE}/gene_panel_v1.csv")
PANEL = list(panel.symbol); MOD = dict(zip(panel.symbol, panel.module))
MODULES = sorted(set(MOD.values()))
MARK = ['PTPRC','CD3D','CD8A','CD68','CD163','EPCAM','COL1A1','PECAM1','MKI67']
IMM = ['PTPRC','CD3D','CD8A','CD68','CD163']
ALIAS = {'CCN2':'CTGF', 'CCN1':'CYR61'}
COMPS = ['urothelial_tumour','fibroblast_CAF','endothelial','myeloid','T_NK',
         'B_plasma','mast']
MYE = ['TAM_like','monocyte','cDC','pDC','neutrophil','myeloid_proliferating']
TNK = ['CD8_effector','CD8_exhausted','CD4_helper','Treg','NK','T_proliferating']
SUBSETS = MYE + TNK
PRENORM = {'GSE267964','GSE270224','GSE270225'}      # log-normalised submissions
SORTED_LIBS = {'GSE293860','GSE211388'}              # sorted: no composition use
NORMAL = ['GSE267964','GSE270224','GSE270225']       # healthy-donor bladder
# annotation calls Phase 1 flagged as untrustworthy — kept in the cache, excluded here
BAD_ANNOT = {('GSE322495','endothelial'), ('GSE277524','mast'), ('GSE270296','mast')}
MODALITY = {'GSE169379':'snRNA','GSE211388':'scRNA','GSE222315':'scRNA',
            'GSE267964':'scRNA+snRNA','GSE269877':'scRNA','GSE270224':'snRNA',
            'GSE270225':'snRNA','GSE270296':'snRNA','GSE277524':'scRNA',
            'GSE293189':'scRNA_SeqWell','GSE293860':'scRNA','GSE322495':'scRNA_BD'}
ACCS = [d for d in sorted(os.listdir(CS)) if d.startswith('GSE')]


# ---------------------------------------------------------------- stage 1
def read_index(f, grp):
    g = f[grp]; k = g.attrs.get('_index', '_index')
    return np.array([x.decode() if isinstance(x, bytes) else x for x in g[k][:]])


def extract_cols(h5grp, col_idx, n_obs, n_var, block=2_000_000):
    """Dense (n_obs, len(col_idx)) from an h5ad CSR group, streaming by row block."""
    lut = np.full(n_var, -1, dtype=np.int32)
    for j, c in enumerate(col_idx):
        lut[c] = j
    indptr = h5grp['indptr'][:]
    out = np.zeros((n_obs, len(col_idx)), dtype=np.float32)
    D, I, r0 = h5grp['data'], h5grp['indices'], 0
    while r0 < n_obs:
        r1 = min(n_obs, r0 + 20000)
        while r1 < n_obs and (indptr[r1] - indptr[r0]) < block:
            r1 = min(n_obs, r1 + 20000)
        s, e = int(indptr[r0]), int(indptr[r1])
        if e > s:
            idx, dat = I[s:e], D[s:e]
            m = lut[idx]; keep = m >= 0
            if keep.any():
                rows = np.repeat(np.arange(r0, r1),
                                 np.diff(indptr[r0:r1 + 1]).astype(np.int64))
                out[rows[keep], m[keep]] = dat[keep]
        r0 = r1
    return out


def stage1_extract():
    """Panel + marker genes per cell -> parquet; obs -> parquet."""
    for a in ACCS:
        p = f"{CS}/{a}/{a}_processed.h5ad"
        with h5py.File(p, 'r') as f:
            vn = read_index(f, 'var'); n_var = len(vn)
            n_obs = int(f['X'].attrs['shape'][0])
            pos = {g: i for i, g in enumerate(vn)}
            want = {}
            for g in PANEL + MARK:                       # stage 1b: alias resolution
                nm = g if g in pos else ALIAS.get(g)
                if nm in pos:
                    want[g] = pos[nm]
            X = extract_cols(f['X'], list(want.values()), n_obs, n_var)
            C = extract_cols(f['layers']['counts'], list(want.values()), n_obs, n_var)
        A = ad.read_h5ad(p, backed='r'); obs = A.obs.copy(); obs.index = A.obs_names
        if 'spatial' in A.obsm:
            sp = np.asarray(A.obsm['spatial']); obs['sp_x'], obs['sp_y'] = sp[:, 0], sp[:, 1]
        A.file.close()
        obs.to_parquet(f"{PC}/{a}_obs.parquet")
        pd.DataFrame(X, columns=list(want), index=obs.index).to_parquet(f"{PC}/{a}_X.parquet")
        pd.DataFrame(C, columns=list(want), index=obs.index).to_parquet(f"{PC}/{a}_counts.parquet")
        print(a, n_obs, len(want), flush=True)


def cache_is_complete():
    """Stage 1 must be re-run unless every dataset's parquet already holds every
    panel gene that exists in that .h5ad (under its own symbol or its alias)."""
    for a in ACCS:
        p = f"{PC}/{a}_X.parquet"
        if not os.path.exists(p):
            return False
        have = set(pd.read_parquet(p).columns)
        with h5py.File(f"{CS}/{a}/{a}_processed.h5ad", 'r') as f:
            pos = set(read_index(f, 'var'))
        for g in PANEL:
            if g not in have and (g in pos or ALIAS.get(g) in pos):
                return False
    return True


def load_all():
    """Read the panel cache and add within-dataset z-scores and module scores."""
    DAT = {}
    for a in ACCS:
        o = pd.read_parquet(f"{PC}/{a}_obs.parquet")
        X = pd.read_parquet(f"{PC}/{a}_X.parquet")
        C = pd.read_parquet(f"{PC}/{a}_counts.parquet")
        gs = [g for g in PANEL if g in X.columns]
        Z = ((X[gs] - X[gs].mean(0)) / X[gs].std(0).replace(0, np.nan)).astype('float32')
        M = pd.DataFrame({m: Z[[g for g in panel.symbol[panel.module == m] if g in Z]].mean(1)
                          for m in MODULES}, index=Z.index).astype('float32')
        M['panel_all'] = Z.mean(1).astype('float32')
        DAT[a] = {'obs': o, 'X': X, 'C': C, 'Z': Z, 'M': M}
    return DAT


# ------------------------------------------------- shared statistical helpers
def pseudobulk(DAT, a, cellmask, groupcols, min_cells=20):
    o, C, M = DAT[a]['obs'], DAT[a]['C'], DAT[a]['M']
    tc = pd.to_numeric(o['total_counts'], errors='coerce').values
    key = pd.MultiIndex.from_arrays(
        [o[c].astype(str).values[cellmask] for c in groupcols], names=groupcols)
    genes = [g for g in PANEL if g in C.columns]
    df = pd.DataFrame(C.values[cellmask][:, [C.columns.get_loc(g) for g in genes]],
                      columns=genes)
    df['_tc'] = tc[cellmask]; df['_n'] = 1
    for m in MODULES + ['panel_all']:
        df['MODZ_' + m] = M[m].values[cellmask]
    df.index = key
    agg = df.groupby(level=list(range(len(groupcols))), observed=True)
    s = agg[genes + ['_tc', '_n']].sum()
    out = pd.DataFrame(index=s.index)
    for g in genes:
        out[g] = np.log2(s[g] / s['_tc'] * 1e6 + 1)
    out = out.join(agg[['MODZ_' + m for m in MODULES + ['panel_all']]].mean())
    out['n_cells'] = s['_n'].astype(int); out['total_counts'] = s['_tc']
    out = out[out.n_cells >= min_cells].reset_index(); out.insert(0, 'dataset', a)
    return out


FEATS = PANEL + ['MODZ_' + m for m in MODULES + ['panel_all']]


def contrast(tab, grpcol, g1, g2, label, dataset, mode):
    """Welch + Mann-Whitney on library-level values, per compartment."""
    out = []
    for comp, s in tab.groupby('compartment'):
        A, B = s[s[grpcol] == g1], s[s[grpcol] == g2]
        if len(A) < 3 or len(B) < 3:
            continue
        for f in FEATS:
            if f not in s.columns:
                continue
            a1, b1 = A[f].dropna().values, B[f].dropna().values
            if len(a1) < 3 or len(b1) < 3 or (np.std(a1) == 0 and np.std(b1) == 0):
                continue
            t, p = stats.ttest_ind(a1, b1, equal_var=False)
            try:
                u = stats.mannwhitneyu(a1, b1).pvalue
            except ValueError:
                u = np.nan
            va, vb = np.var(a1, ddof=1), np.var(b1, ddof=1)
            sp = np.sqrt(((len(a1) - 1) * va + (len(b1) - 1) * vb) / (len(a1) + len(b1) - 2))
            se = np.sqrt(va / len(a1) + vb / len(b1))
            df = ((se ** 4) / ((va / len(a1)) ** 2 / (len(a1) - 1)
                               + (vb / len(b1)) ** 2 / (len(b1) - 1))) if se > 0 else 1
            d = a1.mean() - b1.mean()
            ci = (d - stats.t.ppf(.975, df) * se, d + stats.t.ppf(.975, df) * se) if se > 0 else (np.nan, np.nan)
            out.append(dict(dataset=dataset, mode=mode, contrast=label, compartment=comp,
                            feature=f, unit='log2CPM' if f in PANEL else 'module_z',
                            module=MOD.get(f, 'module_score'), n_group1=len(a1), n_group2=len(b1),
                            mean_group1=round(a1.mean(), 4), mean_group2=round(b1.mean(), 4),
                            delta=round(d, 4), cohens_d=round(d / sp, 3) if sp > 0 else np.nan,
                            ci_low=round(ci[0], 4), ci_high=round(ci[1], 4),
                            p_welch=p, p_mannwhitney=u))
    o = pd.DataFrame(out)
    if len(o):
        o['q_welch'] = multipletests(o.p_welch.fillna(1), method='fdr_bh')[1]
    return o


# ----------------------------------------------------- step 1: compartments
def step1_compartments(DAT):
    rows, mrows = [], []
    for a in ACCS:
        if a == 'GSE171351':          # spatial: regions, not compartments
            continue
        o, X, Z, M = DAT[a]['obs'], DAT[a]['X'], DAT[a]['Z'], DAT[a]['M']
        comp = o['compartment'].astype(str).values
        hi = (o['compartment_confidence'].astype(str) == 'high').values
        for mode, m0 in [('high_confidence', hi), ('all_cells', np.ones(len(o), bool))]:
            for c in COMPS:
                sel = (comp == c) & m0; n = int(sel.sum())
                if n == 0:
                    continue
                flag = (a, c) in BAD_ANNOT
                for g in PANEL:
                    if g not in X.columns:
                        rows.append(dict(dataset=a, mode=mode, compartment=c, gene=g,
                                         module=MOD[g], n_cells=n, frac_expressing=np.nan,
                                         mean_logexpr=np.nan, mean_scaled=np.nan,
                                         prenormalised=a in PRENORM,
                                         sorted_library=a in SORTED_LIBS,
                                         annotation_flagged=flag)); continue
                    v, z = X[g].values[sel], Z[g].values[sel]
                    rows.append(dict(dataset=a, mode=mode, compartment=c, gene=g, module=MOD[g],
                                     n_cells=n, frac_expressing=float((v > 0).mean()),
                                     mean_logexpr=float(v.mean()), mean_scaled=float(np.nanmean(z)),
                                     prenormalised=a in PRENORM, sorted_library=a in SORTED_LIBS,
                                     annotation_flagged=flag))
                for m in MODULES + ['panel_all']:
                    mrows.append(dict(dataset=a, mode=mode, compartment=c, module=m, n_cells=n,
                                      mean_module_score=float(np.nanmean(M[m].values[sel])),
                                      sd_module_score=float(np.nanstd(M[m].values[sel])),
                                      prenormalised=a in PRENORM,
                                      sorted_library=a in SORTED_LIBS,
                                      annotation_flagged=(a, c) in BAD_ANNOT))
    cg, cm = pd.DataFrame(rows), pd.DataFrame(mrows)
    cg.to_csv(f"{OUT}/compartment_x_gene.csv", index=False)
    cm.to_csv(f"{OUT}/compartment_x_module.csv", index=False)

    def consistency(mode, min_cells=50, min_comps=5):
        d = cg[(cg['mode'] == mode) & (~cg.annotation_flagged) &
               (cg.n_cells >= min_cells) & cg.mean_scaled.notna()]
        out = []
        for g, sub in d.groupby('gene'):
            ok = [(ds, s2.loc[s2.mean_scaled.idxmax(), 'compartment'])
                  for ds, s2 in sub.groupby('dataset') if s2.compartment.nunique() >= min_comps]
            if not ok:
                continue
            t = pd.Series([x for _, x in ok]); modal = t.value_counts().idxmax()
            out.append(dict(gene=g, module=MOD[g], mode=mode, n_datasets_evaluated=len(t),
                            modal_top_compartment=modal, n_datasets_agreeing=int((t == modal).sum()),
                            consistency_fraction=round(float((t == modal).mean()), 3),
                            runner_up=(t.value_counts().index[1] if t.nunique() > 1 else ''),
                            n_runner_up=(int(t.value_counts().iloc[1]) if t.nunique() > 1 else 0),
                            datasets_detail=';'.join(f"{ds}:{x}" for ds, x in ok)))
        return pd.DataFrame(out)

    pd.concat([consistency('high_confidence'), consistency('all_cells')],
              ignore_index=True).to_csv(f"{OUT}/compartment_consistency_by_gene.csv", index=False)

    d = cg[(~cg.annotation_flagged) & (cg.n_cells >= 50) & cg.mean_scaled.notna()]
    pool = (d.groupby(['mode', 'compartment', 'gene', 'module'])
             .agg(n_datasets=('dataset', 'nunique'), total_cells=('n_cells', 'sum'),
                  mean_scaled_across_datasets=('mean_scaled', 'mean'),
                  sd_across_datasets=('mean_scaled', 'std'),
                  mean_frac_expressing=('frac_expressing', 'mean')).reset_index())
    pool['sem_across_datasets'] = pool.sd_across_datasets / np.sqrt(pool.n_datasets)
    pool.to_csv(f"{OUT}/compartment_x_gene_pooled.csv", index=False)
    dm = cm[(~cm.annotation_flagged) & (cm.n_cells >= 50)]
    pm = (dm.groupby(['mode', 'compartment', 'module'])
            .agg(n_datasets=('dataset', 'nunique'), total_cells=('n_cells', 'sum'),
                 mean_module_score=('mean_module_score', 'mean'),
                 sd_across_datasets=('mean_module_score', 'std')).reset_index())
    pm['sem_across_datasets'] = pm.sd_across_datasets / np.sqrt(pm.n_datasets)
    pm.to_csv(f"{OUT}/compartment_x_module_pooled.csv", index=False)

    # composition — sorted libraries and flagged annotations excluded
    comp = []
    for a in ACCS:
        if a in SORTED_LIBS or a == 'GSE171351':
            continue
        ob = DAT[a]['obs']; hi = (ob['compartment_confidence'].astype(str) == 'high').values
        for mode, mk in [('high_confidence', hi), ('all_cells', np.ones(len(ob), bool))]:
            for s, sd in ob[mk].groupby(ob['sample'][mk].astype(str), observed=True):
                vc = sd['compartment'].astype(str).value_counts(); tot = vc.sum()
                for c in COMPS:
                    if (a, c) in BAD_ANNOT:
                        continue
                    comp.append(dict(dataset=a, mode=mode, library=s, compartment=c,
                                     n_cells=int(vc.get(c, 0)), total_cells_library=int(tot),
                                     fraction=round(float(vc.get(c, 0) / tot), 5)))
    pd.DataFrame(comp).to_csv(f"{OUT}/compartment_composition_per_library.csv", index=False)
    return cg, cm


# ------------------------------------------------- step 2: immune subsets
def step2_immune(DAT):
    rows, rowsm = [], []
    for a in ACCS:
        o = DAT[a]['obs']
        if a == 'GSE171351' or 'immune_subset' not in o:
            continue
        X, Z, M = DAT[a]['X'], DAT[a]['Z'], DAT[a]['M']
        sub = o['immune_subset'].astype(str).values
        inimm = o['compartment'].astype(str).isin(['myeloid', 'T_NK']).values
        tg = o['tissue_group'].astype(str).values if 'tissue_group' in o else np.array(['NA'] * len(o))
        hi = (o['compartment_confidence'].astype(str) == 'high').values
        for mode, m0 in [('high_confidence', hi), ('all_cells', np.ones(len(o), bool))]:
            for tis in (['tumour_tissue', 'blood'] if a == 'GSE322495' else ['ALL']):
                tm = (tg == tis) if tis != 'ALL' else np.ones(len(o), bool)
                for s in SUBSETS:
                    sel = (sub == s) & inimm & m0 & tm; n = int(sel.sum())
                    if n < 20:
                        continue
                    lin = 'myeloid' if s in MYE else 'T_NK'
                    for g in PANEL:
                        if g not in X.columns:
                            continue
                        v, z = X[g].values[sel], Z[g].values[sel]
                        rows.append(dict(dataset=a, mode=mode, tissue=tis, lineage=lin,
                                         immune_subset=s, gene=g, module=MOD[g], n_cells=n,
                                         frac_expressing=float((v > 0).mean()),
                                         mean_logexpr=float(v.mean()),
                                         mean_scaled=float(np.nanmean(z)),
                                         prenormalised=a in PRENORM))
                    for m in MODULES + ['panel_all']:
                        rowsm.append(dict(dataset=a, mode=mode, tissue=tis, lineage=lin,
                                          immune_subset=s, module=m, n_cells=n,
                                          mean_module_score=float(np.nanmean(M[m].values[sel])),
                                          sd_module_score=float(np.nanstd(M[m].values[sel]))))
    sg = pd.DataFrame(rows); sg.to_csv(f"{OUT}/immune_subset_x_gene.csv", index=False)
    pd.DataFrame(rowsm).to_csv(f"{OUT}/immune_subset_x_module.csv", index=False)

    d = sg[(sg['mode'] == 'high_confidence') & (sg.tissue != 'blood')]
    sp = (d.groupby(['lineage', 'immune_subset', 'gene', 'module'])
           .agg(n_datasets=('dataset', 'nunique'), total_cells=('n_cells', 'sum'),
                mean_scaled_across_datasets=('mean_scaled', 'mean'),
                sd_across_datasets=('mean_scaled', 'std'),
                mean_frac_expressing=('frac_expressing', 'mean')).reset_index())
    sp['sem'] = sp.sd_across_datasets / np.sqrt(sp.n_datasets)
    sp.to_csv(f"{OUT}/immune_subset_x_gene_pooled.csv", index=False)

    car = []
    for scope, subs in [('all_immune', SUBSETS), ('myeloid', MYE), ('T_NK', TNK)]:
        dd = d[d.immune_subset.isin(subs)]
        for g, s in dd.groupby('gene'):
            tops = [(ds, s2.loc[s2.mean_scaled.idxmax(), 'immune_subset'])
                    for ds, s2 in s.groupby('dataset') if s2.immune_subset.nunique() >= 3]
            if not tops:
                continue
            t = pd.Series([x for _, x in tops]); modal = t.value_counts().idxmax()
            po = sp[(sp.gene == g) & (sp.immune_subset.isin(subs))].sort_values(
                'mean_scaled_across_datasets', ascending=False)
            car.append(dict(scope=scope, gene=g, module=MOD[g], n_datasets=len(t),
                            modal_top_subset=modal, n_agree=int((t == modal).sum()),
                            consistency_fraction=round(float((t == modal).mean()), 3),
                            pooled_rank1=po.iloc[0].immune_subset,
                            pooled_rank1_score=round(po.iloc[0].mean_scaled_across_datasets, 3),
                            pooled_rank2=po.iloc[1].immune_subset,
                            pooled_rank2_score=round(po.iloc[1].mean_scaled_across_datasets, 3),
                            pooled_rank1_frac_expressing=round(po.iloc[0].mean_frac_expressing, 3),
                            datasets_detail=';'.join(f"{ds}:{x}" for ds, x in tops)))
    pd.DataFrame(car).to_csv(f"{OUT}/immune_subset_principal_carriers.csv", index=False)

    # myeloid vs T/NK, paired per library
    rows = []
    for a in ACCS:
        if a == 'GSE171351':
            continue
        o, Z, M = DAT[a]['obs'], DAT[a]['Z'], DAT[a]['M']
        comp = o['compartment'].astype(str).values
        hi = (o['compartment_confidence'].astype(str) == 'high').values
        samp = o['sample'].astype(str).values
        tg = o['tissue_group'].astype(str).values if 'tissue_group' in o else np.array(['ALL'] * len(o))
        keep = hi & (~((a == 'GSE322495') & (tg != 'tumour_tissue')))
        for s in np.unique(samp):
            for c in ['myeloid', 'T_NK']:
                sel = keep & (samp == s) & (comp == c)
                if sel.sum() < 20:
                    continue
                r = {'dataset': a, 'library': s, 'compartment': c, 'n_cells': int(sel.sum())}
                for g in PANEL:
                    r[g] = float(np.nanmean(Z[g].values[sel])) if g in Z.columns else np.nan
                for m in MODULES + ['panel_all']:
                    r['MOD_' + m] = float(np.nanmean(M[m].values[sel]))
                rows.append(r)
    piv = pd.DataFrame(rows).pivot_table(index=['dataset', 'library'], columns='compartment')
    res = []
    for g in PANEL + ['MOD_' + m for m in MODULES + ['panel_all']]:
        try:
            s = piv[g].dropna()
        except KeyError:
            continue
        if len(s) < 5:
            continue
        dlt = (s['myeloid'] - s['T_NK']).values
        t, p = stats.ttest_1samp(dlt, 0)
        ci = stats.t.interval(0.95, len(dlt) - 1, loc=dlt.mean(), scale=stats.sem(dlt))
        res.append(dict(feature=g, module=MOD.get(g.replace('MOD_', ''),
                                                  'module_score' if g.startswith('MOD_') else ''),
                        n_libraries=len(dlt), mean_delta_myeloid_minus_TNK=round(dlt.mean(), 4),
                        ci_low=round(ci[0], 4), ci_high=round(ci[1], 4), t=round(t, 3),
                        p_ttest=p, p_wilcoxon=stats.wilcoxon(dlt).pvalue,
                        n_libraries_positive=int((dlt > 0).sum())))
    mt = pd.DataFrame(res); mt['q_ttest'] = multipletests(mt.p_ttest, method='fdr_bh')[1]
    mt.to_csv(f"{OUT}/myeloid_vs_TNK_library_paired.csv", index=False)

    # polarisation: per-cell Spearman within library, then library-level meta
    rowsC, rowsL = [], []
    for a in ACCS:
        o = DAT[a]['obs']
        if a == 'GSE171351' or 'polarisation_lean' not in o:
            continue
        Z, M = DAT[a]['Z'], DAT[a]['M']
        comp = o['compartment'].astype(str).values
        hi = (o['compartment_confidence'].astype(str) == 'high').values
        samp = o['sample'].astype(str).values
        m1 = pd.to_numeric(o['score_M1_like'], errors='coerce').values
        m2 = pd.to_numeric(o['score_M2_like'], errors='coerce').values
        lean = o['polarisation_lean'].astype(str).values
        tg = o['tissue_group'].astype(str).values if 'tissue_group' in o else np.array(['ALL'] * len(o))
        base = ((comp == 'myeloid') & hi & np.isfinite(m1) & np.isfinite(m2)
                & (~((a == 'GSE322495') & (tg != 'tumour_tissue'))))
        delta = m1 - m2
        feats = ([('MOD_' + m, M[m].values) for m in MODULES + ['panel_all']]
                 + [(g, Z[g].values) for g in PANEL if g in Z.columns])
        for s in np.unique(samp):
            sel = base & (samp == s); n = int(sel.sum())
            if n < 50:
                continue
            for fn, fv in feats:
                if np.nanstd(fv[sel]) == 0:
                    continue
                rho, p = stats.spearmanr(fv[sel], delta[sel], nan_policy='omit')
                r1, _ = stats.spearmanr(fv[sel], m1[sel], nan_policy='omit')
                r2, _ = stats.spearmanr(fv[sel], m2[sel], nan_policy='omit')
                rowsC.append(dict(dataset=a, library=s, n_myeloid_cells=n, feature=fn,
                                  rho_vs_M1minusM2=rho, p=p, rho_vs_M1=r1, rho_vs_M2=r2))
            for lv in ['M1_leaning', 'M2_leaning', 'intermediate']:
                sl = sel & (lean == lv)
                if sl.sum() < 20:
                    continue
                r = {'dataset': a, 'library': s, 'lean': lv, 'n_cells': int(sl.sum())}
                for fn, fv in feats:
                    r[fn] = float(np.nanmean(fv[sl]))
                rowsL.append(r)
    pc, pl = pd.DataFrame(rowsC), pd.DataFrame(rowsL)
    pc.to_csv(f"{OUT}/polarisation_correlation_per_library.csv", index=False)
    pl.to_csv(f"{OUT}/polarisation_lean_library_means.csv", index=False)
    meta = []
    for f, s in pc.groupby('feature'):
        s = s[np.isfinite(s.rho_vs_M1minusM2)]
        if len(s) < 10:
            continue
        zz = np.arctanh(np.clip(s.rho_vs_M1minusM2.values, -0.999, 0.999))
        t, p = stats.ttest_1samp(zz, 0)
        ci = stats.t.interval(0.95, len(zz) - 1, loc=zz.mean(), scale=stats.sem(zz))
        mm = lambda c: round(float(np.tanh(np.arctanh(
            np.clip(s[c].values[np.isfinite(s[c].values)], -.999, .999)).mean())), 4)
        meta.append(dict(feature=f, module=MOD.get(f, 'module_score' if f.startswith('MOD_') else ''),
                         n_libraries=len(zz), mean_rho_M1minusM2=round(float(np.tanh(zz.mean())), 4),
                         ci_low=round(float(np.tanh(ci[0])), 4), ci_high=round(float(np.tanh(ci[1])), 4),
                         p_ttest_on_z=p, n_libraries_positive=int((s.rho_vs_M1minusM2 > 0).sum()),
                         mean_rho_vs_M1=mm('rho_vs_M1'), mean_rho_vs_M2=mm('rho_vs_M2')))
    pm = pd.DataFrame(meta); pm['q'] = multipletests(pm.p_ttest_on_z, method='fdr_bh')[1]
    pm.sort_values('mean_rho_M1minusM2').to_csv(f"{OUT}/polarisation_association_meta.csv", index=False)
    pvt = pl.pivot_table(index=['dataset', 'library'], columns='lean')
    res = []
    for f in [c for c in pl.columns if c in PANEL or c.startswith('MOD_')]:
        try:
            s = pvt[f][['M1_leaning', 'M2_leaning']].dropna()
        except KeyError:
            continue
        if len(s) < 10:
            continue
        dlt = (s['M1_leaning'] - s['M2_leaning']).values
        t, p = stats.ttest_1samp(dlt, 0)
        ci = stats.t.interval(0.95, len(dlt) - 1, loc=dlt.mean(), scale=stats.sem(dlt))
        res.append(dict(feature=f, module=MOD.get(f, 'module_score' if f.startswith('MOD_') else ''),
                        n_libraries=len(dlt), mean_delta_M1lean_minus_M2lean=round(dlt.mean(), 4),
                        ci_low=round(ci[0], 4), ci_high=round(ci[1], 4), p_ttest=p,
                        p_wilcoxon=stats.wilcoxon(dlt).pvalue,
                        n_libraries_positive=int((dlt > 0).sum())))
    pr = pd.DataFrame(res); pr['q'] = multipletests(pr.p_ttest, method='fdr_bh')[1]
    pr.sort_values('mean_delta_M1lean_minus_M2lean').to_csv(
        f"{OUT}/polarisation_lean_contrast.csv", index=False)


# ------------------------------------------------------- step 3: BCG axis
def geo_tables():
    det = json.load(open(f"{BASE}/_audit_geo_detail.json"))['det']
    g = {}
    for k in ['GSE269877', 'GSE270296', 'GSE322495']:
        rr = []
        for s in det[k]['samples']:
            r = {'gsm': s['accession'], 'title': s['title']}
            for c in s['characteristics']:
                r[c['tag']] = c['value']
            rr.append(r)
        g[k] = pd.DataFrame(rr)
    return g


def step3_bcg(DAT):
    geo = geo_tables()
    # --- GSE269877: reconcile obs bcg_arm with GEO characteristics
    o = DAT['GSE269877']['obs']
    t = (o.groupby(['sample'], observed=True)
          .agg(arm=('bcg_arm', 'first'), grade=('meta_Grade', 'first'),
               sex=('meta_Sex', 'first'), age=('meta_Age', 'first'),
               patient=('meta_Patient', 'first'), n=('sample', 'size')).reset_index())
    t['sample'] = t['sample'].astype(str)
    g9 = geo['GSE269877']; g9['lib'] = g9['title'].str.replace('_scRNA', '', regex=False)
    m9 = t.merge(g9[['gsm', 'lib', 'title', 'tissue', 'treatment']],
                 left_on='sample', right_on='lib', how='outer', indicator=True)
    m9['in_cache'] = m9['_merge'].isin(['both', 'left_only']); m9 = m9.drop(columns=['_merge'])
    m9['contrast_arm'] = np.where(m9.arm.isin(['Naive_w', 'Naive_wo']), 'Naive',
                                  np.where(m9.arm == 'Recurrent', 'Recurrent',
                                           'Normal_ureter_NOT_bladder'))
    m9['arm_meaning'] = m9.arm.map({
        'Naive_w': 'BCG-naive tumour from a patient who also contributes a Recurrent library '
                   '(inferred from meta_Patient pairing; w/wo not defined in GEO)',
        'Naive_wo': 'BCG-naive tumour with no paired Recurrent library (inferred)',
        'Recurrent': 'post-BCG recurrent tumour (GEO treatment=BCG_Recurrent)',
        'normal_bladder': 'GEO tissue=normal ureter; the cache obs value normal_bladder is a mislabel'})
    m9.to_csv(f"{OUT}/GSE269877_sample_map.csv", index=False)
    ann = {'GSE269877': m9[m9.in_cache & m9['sample'].notna()]
           .set_index(m9[m9.in_cache & m9['sample'].notna()]['sample'].astype(str))
           [['arm', 'contrast_arm', 'patient', 'grade']].rename(columns={'contrast_arm': 'bcg_group'})}
    g7 = geo['GSE270296'].copy()
    cache_s = sorted(DAT['GSE270296']['obs']['sample'].astype(str).unique())
    g7['lib'] = g7['gsm'].map({s.split('_')[0]: s for s in cache_s})
    g7['bcg_group'] = g7['bcg treatment'].map({'No': 'BCG_untreated', 'Yes': 'BCG_treated',
                                               'Pre': 'pre_BCG'})
    ann['GSE270296'] = g7.set_index('lib')[['bcg_group', 'progression', 'Stage',
                                            'patient id', 'histological grade']].rename(
        columns={'patient id': 'patient', 'histological grade': 'grade'})
    ann['GSE270296']['patient'] = ann['GSE270296']['patient'].str.replace(r'\(.*\)', '', regex=True)
    g5 = geo['GSE322495'].copy()
    g5['bcg_group'] = (g5['sample group'].str.replace('Bladder tissue only, ', '', regex=False)
                       .str.replace('naïve', 'naive').str.replace('BCG ', ''))
    ann['GSE322495'] = g5.set_index('gsm')[['bcg_group']]
    ann['GSE322495']['patient'] = ann['GSE322495'].index
    for k, v in ann.items():
        v.to_csv(f"{OUT}/{k}_bcg_annotation.csv")

    # --- pseudobulk, all datasets
    PBALL = []
    for a in ACCS:
        if a == 'GSE171351':
            continue
        ob = DAT[a]['obs']; hi = (ob['compartment_confidence'].astype(str) == 'high').values
        for mode, mk in [('high_confidence', hi), ('all_cells', np.ones(len(ob), bool))]:
            x = pseudobulk(DAT, a, mk, ['sample', 'compartment']); x['mode'] = mode; x['level'] = 'compartment'
            y = pseudobulk(DAT, a, mk, ['sample']); y['compartment'] = 'ALL'; y['mode'] = mode; y['level'] = 'library'
            PBALL += [x, y]
    PB = pd.concat(PBALL, ignore_index=True); PB['prenormalised'] = PB.dataset.isin(PRENORM)
    PB.to_csv(f"{OUT}/pseudobulk_library_compartment_log2cpm.csv", index=False)
    # GSE322495 split by tissue (GSM9553285 carries tissue_group=='undetermined' and drops out)
    extra = []
    ob = DAT['GSE322495']['obs']; hi = (ob['compartment_confidence'].astype(str) == 'high').values
    tg = ob['tissue_group'].astype(str).values
    for mode, mk in [('high_confidence', hi), ('all_cells', np.ones(len(ob), bool))]:
        for tis in ['tumour_tissue', 'blood']:
            x = pseudobulk(DAT, 'GSE322495', mk & (tg == tis), ['sample', 'compartment'])
            x['mode'] = mode; x['level'] = 'compartment'; x['tissue'] = tis
            y = pseudobulk(DAT, 'GSE322495', mk & (tg == tis), ['sample'])
            y['compartment'] = 'ALL'; y['mode'] = mode; y['level'] = 'library'; y['tissue'] = tis
            extra += [x, y]
    PB322 = pd.concat(extra, ignore_index=True); PB322['prenormalised'] = False
    PB322.to_csv(f"{OUT}/pseudobulk_GSE322495_by_tissue_log2cpm.csv", index=False)

    RES = []
    for mode in ['high_confidence', 'all_cells']:
        s = PB[(PB.dataset == 'GSE269877') & (PB['mode'] == mode)].join(ann['GSE269877'], on='sample')
        RES.append(contrast(s, 'bcg_group', 'Recurrent', 'Naive', 'Recurrent_vs_Naive', 'GSE269877', mode))
        RES.append(contrast(s, 'arm', 'Naive_w', 'Naive_wo', 'Naive_w_vs_Naive_wo', 'GSE269877', mode))
        for tis, tag in [('tumour_tissue', '_TUMOURTISSUE'), ('blood', '_BLOOD')]:
            s = PB322[(PB322['mode'] == mode) & (PB322.tissue == tis)].join(ann['GSE322495'], on='sample')
            for g1, g2, l in [('unresponsive', 'naive', 'unresponsive_vs_naive'),
                              ('responsive', 'naive', 'responsive_vs_naive'),
                              ('unresponsive', 'responsive', 'unresponsive_vs_responsive')]:
                RES.append(contrast(s, 'bcg_group', g1, g2, l + tag, 'GSE322495', mode))
        s = PB[(PB.dataset == 'GSE270296') & (PB['mode'] == mode)].join(ann['GSE270296'], on='sample')
        RES.append(contrast(s, 'bcg_group', 'BCG_treated', 'BCG_untreated',
                            'BCGtreated_vs_untreated', 'GSE270296', mode))
        s['prog'] = np.where(s.progression.isin(['Y', 'P']), 'progressed', 'not_progressed')
        RES.append(contrast(s, 'prog', 'progressed', 'not_progressed', 'progressed_vs_not',
                            'GSE270296', mode))
    BCG = pd.concat([r for r in RES if len(r)], ignore_index=True)
    BCG.to_csv(f"{OUT}/bcg_pseudobulk_contrasts.csv", index=False)

    # sensitivity: apply the authors' doublet / low-quality flag in GSE269877
    ob = DAT['GSE269877']['obs']
    keep = (ob['meta_is_doublet_or_low_quality_cell'].astype(str) != 'True').values
    hi = (ob['compartment_confidence'].astype(str) == 'high').values
    sens = []
    for mode, mk in [('high_confidence', hi & keep), ('all_cells', keep)]:
        x = pseudobulk(DAT, 'GSE269877', mk, ['sample', 'compartment']); x['level'] = 'compartment'
        y = pseudobulk(DAT, 'GSE269877', mk, ['sample']); y['compartment'] = 'ALL'; y['level'] = 'library'
        s = pd.concat([x, y], ignore_index=True); s['mode'] = mode
        s = s.join(ann['GSE269877'], on='sample')
        sens.append(contrast(s, 'bcg_group', 'Recurrent', 'Naive',
                             'Recurrent_vs_Naive_DOUBLETFILTERED', 'GSE269877', mode))
    pd.concat(sens, ignore_index=True).to_csv(f"{OUT}/bcg_GSE269877_doublet_sensitivity.csv", index=False)

    sel = BCG[(BCG['mode'] == 'high_confidence') & (BCG.compartment == 'ALL')
              & BCG.contrast.isin(['Recurrent_vs_Naive', 'unresponsive_vs_naive_TUMOURTISSUE',
                                   'BCGtreated_vs_untreated'])]
    meta = []
    for f, s in sel.groupby('feature'):
        if len(s) < 2:
            continue
        d = s.cohens_d.values; w = (s.n_group1 + s.n_group2).values
        meta.append(dict(feature=f, module=MOD.get(f, 'module_score'), n_datasets=len(s),
                         mean_cohens_d=round(float(np.average(d, weights=w)), 3),
                         min_d=round(float(d.min()), 3), max_d=round(float(d.max()), 3),
                         sign_concordant=bool(len(set(np.sign(d))) == 1),
                         detail=';'.join(f"{r.dataset}/{r.contrast}:{r.cohens_d}" for r in s.itertuples())))
    pd.DataFrame(meta).sort_values('mean_cohens_d').to_csv(f"{OUT}/bcg_cross_dataset_meta.csv", index=False)

    # tumour tissue vs blood, paired by library x compartment
    s = PB322[PB322['mode'] == 'high_confidence']
    pv = s.pivot_table(index=['sample', 'compartment'], columns='tissue', values=FEATS)
    tb = []
    for f in FEATS:
        try:
            q = pv[f].dropna()
        except KeyError:
            continue
        if len(q) < 5:
            continue
        d = (q['tumour_tissue'] - q['blood']).values
        t, p = stats.ttest_1samp(d, 0)
        ci = stats.t.interval(.95, len(d) - 1, loc=d.mean(), scale=stats.sem(d))
        tb.append(dict(feature=f, module=MOD.get(f, 'module_score'),
                       n_paired_library_compartments=len(d),
                       mean_delta_tissue_minus_blood=round(d.mean(), 4),
                       ci_low=round(ci[0], 4), ci_high=round(ci[1], 4), p_ttest=p,
                       p_wilcoxon=stats.wilcoxon(d).pvalue))
    TB = pd.DataFrame(tb); TB['q'] = multipletests(TB.p_ttest, method='fdr_bh')[1]
    TB.sort_values('mean_delta_tissue_minus_blood', ascending=False).to_csv(
        f"{OUT}/GSE322495_tissue_vs_blood.csv", index=False)


# ------------------------------------------- step 4: normal-bladder baseline
def step4_baseline(DAT, cg):
    TUM = [a for a in ACCS if a not in NORMAL + ['GSE171351']]
    base = cg[(cg['mode'] == 'high_confidence') & (~cg.annotation_flagged)
              & (cg.n_cells >= 50) & cg.mean_scaled.notna()].copy()
    base['modality'] = base.dataset.map(MODALITY)
    nb = (base[base.dataset.isin(NORMAL)].groupby(['compartment', 'gene', 'module'])
          .agg(baseline_mean_scaled=('mean_scaled', 'mean'), baseline_sd=('mean_scaled', 'std'),
               baseline_n_datasets=('dataset', 'nunique'), baseline_total_cells=('n_cells', 'sum'),
               baseline_frac_expressing=('frac_expressing', 'mean')).reset_index())
    nb.to_csv(f"{OUT}/normal_bladder_baseline.csv", index=False)
    tb = base[base.dataset.isin(TUM)].merge(nb, on=['compartment', 'gene', 'module'])
    tb['deviation_scaled'] = tb.mean_scaled - tb.baseline_mean_scaled
    tb['deviation_frac_expressing'] = tb.frac_expressing - tb.baseline_frac_expressing
    dev = []
    for (c, g), s in tb.groupby(['compartment', 'gene']):
        if len(s) < 3:
            continue
        d = s.deviation_scaled.values
        t, p = stats.ttest_1samp(d, 0)
        ci = stats.t.interval(.95, len(d) - 1, loc=d.mean(), scale=stats.sem(d))
        sn = s[s.modality == 'snRNA']
        dev.append(dict(compartment=c, gene=g, module=MOD[g], n_tumour_datasets=len(d),
                        baseline_mean_scaled=round(s.baseline_mean_scaled.iloc[0], 4),
                        baseline_n_datasets=int(s.baseline_n_datasets.iloc[0]),
                        mean_deviation=round(d.mean(), 4), ci_low=round(ci[0], 4),
                        ci_high=round(ci[1], 4), p_ttest=p,
                        mean_deviation_frac_expressing=round(s.deviation_frac_expressing.mean(), 4),
                        n_snRNA_tumour_datasets=len(sn),
                        mean_deviation_snRNAonly=round(sn.deviation_scaled.mean(), 4) if len(sn) else np.nan))
    DEV = pd.DataFrame(dev); DEV['q'] = multipletests(DEV.p_ttest, method='fdr_bh')[1]
    DEV.to_csv(f"{OUT}/tumour_vs_normal_baseline_deviation.csv", index=False)

    # normalisation-free check: within-dataset tumour vs non-tumour (unpaired, batch-confounded)
    rows = []
    for a, tgt, ref in [('GSE222315', 'tumour', 'adjacent_normal'),
                        ('GSE169379', 'MIBC_tumour', 'non_tumour')]:
        ob = DAT[a]['obs']; hi = (ob['compartment_confidence'].astype(str) == 'high').values
        for mode, mk in [('high_confidence', hi), ('all_cells', np.ones(len(ob), bool))]:
            x = pseudobulk(DAT, a, mk, ['sample', 'tissue_group', 'compartment']); x['level'] = 'compartment'
            y = pseudobulk(DAT, a, mk, ['sample', 'tissue_group']); y['compartment'] = 'ALL'; y['level'] = 'library'
            s = pd.concat([x, y], ignore_index=True); s['mode'] = mode
            rows.append(contrast(s, 'tissue_group', tgt, ref, f'{tgt}_vs_{ref}', a, mode))
    TN = pd.concat([r for r in rows if len(r)], ignore_index=True)
    TN.to_csv(f"{OUT}/within_dataset_tumour_vs_nontumour.csv", index=False)
    h = TN[TN['mode'] == 'high_confidence']
    rep = (h.pivot_table(index=['compartment', 'feature'], columns='dataset', values='cohens_d').dropna()
             .join(h.pivot_table(index=['compartment', 'feature'], columns='dataset', values='q_welch'),
                   rsuffix='_q'))
    rep.columns = ['d_GSE169379', 'd_GSE222315', 'q_GSE169379', 'q_GSE222315']
    rep['replicated_q0.1_same_sign'] = ((rep.q_GSE169379 < 0.1) & (rep.q_GSE222315 < 0.1)
                                        & (np.sign(rep.d_GSE169379) == np.sign(rep.d_GSE222315)))
    rep.reset_index().to_csv(f"{OUT}/tumour_vs_nontumour_replication.csv", index=False)


# ------------------------------------------------------- step 5: spatial
def step5_spatial(DAT):
    a = 'GSE171351'
    o, X, Z, M = DAT[a]['obs'].copy(), DAT[a]['X'], DAT[a]['Z'], DAT[a]['M']
    o['section'] = o['sample'].astype(str)
    reg = o['region'].astype(str).values; sec = o.section.values
    hiq = (o['region_confidence'].astype(str) == 'high').values
    feats = ([('MOD_' + m, M[m].values) for m in MODULES + ['panel_all']]
             + [(g, Z[g].values) for g in PANEL if g in Z.columns])
    rows = []
    for mode, mk in [('high_confidence', hiq), ('all_spots', np.ones(len(o), bool))]:
        for s in sorted(set(sec)) + ['ALL']:
            sm = (sec == s) if s != 'ALL' else np.ones(len(o), bool)
            for rg in ['tumour_nest', 'stroma', 'immune_infiltrated', 'other', 'unassigned']:
                sel = mk & sm & (reg == rg); n = int(sel.sum())
                if n < 10:
                    continue
                r = dict(dataset=a, mode=mode, section=s, region=rg, n_spots=n)
                for m in MODULES + ['panel_all']:
                    r['MOD_' + m] = round(float(np.nanmean(M[m].values[sel])), 4)
                for g in IMM:
                    r['marker_' + g] = round(float(np.nanmean(X[g].values[sel])), 4)
                for g in PANEL:
                    r['gene_' + g] = round(float(np.nanmean(Z[g].values[sel])), 4)
                rows.append(r)
    pd.DataFrame(rows).to_csv(f"{OUT}/spatial_region_module_scores.csv", index=False)

    rows = []
    for mode, mk in [('high_confidence', hiq), ('all_spots', np.ones(len(o), bool))]:
        for g1, g2 in [('tumour_nest', 'stroma'), ('immune_infiltrated', 'tumour_nest'),
                       ('immune_infiltrated', 'stroma')]:
            for fn, fv in feats:
                per = []
                for s in sorted(set(sec)):
                    a1 = fv[mk & (sec == s) & (reg == g1)]; b1 = fv[mk & (sec == s) & (reg == g2)]
                    if len(a1) < 10 or len(b1) < 10:
                        continue
                    u = stats.mannwhitneyu(a1, b1)
                    per.append((s, a1.mean() - b1.mean(), u.statistic / (len(a1) * len(b1)),
                                max(u.pvalue, 1e-300), len(a1), len(b1)))
                if len(per) < 2:
                    continue
                z = np.array([stats.norm.isf(p / 2) * np.sign(d) for _, d, _, p, _, _ in per])
                zc = float(z.sum() / np.sqrt(len(z))); ds = np.array([d for _, d, _, _, _, _ in per])
                rows.append(dict(mode=mode, contrast=f'{g1}_vs_{g2}', feature=fn,
                                 module=MOD.get(fn, 'module_score'), n_sections=len(per),
                                 mean_delta=round(float(ds.mean()), 4),
                                 mean_AUC=round(float(np.mean([x for _, _, x, _, _, _ in per])), 3),
                                 n_sections_same_sign=int(max((ds > 0).sum(), (ds < 0).sum())),
                                 stouffer_z=round(zc, 3),
                                 p_combined_spotlevel=max(float(2 * stats.norm.sf(abs(zc))), 1e-300),
                                 per_section=';'.join(f"{s}:d={d:.3f},AUC={x:.3f},p={p:.3g},n={n1}/{n2}"
                                                      for s, d, x, p, n1, n2 in per)))
    SC = pd.DataFrame(rows)
    SC['q_spotlevel'] = multipletests(SC.p_combined_spotlevel, method='fdr_bh')[1]
    SC.to_csv(f"{OUT}/spatial_region_contrasts.csv", index=False)

    rows = []
    for mode, mk in [('high_confidence', hiq), ('all_spots', np.ones(len(o), bool))]:
        for fn, fv in feats:
            for g in IMM:
                gv = X[g].values; per = []
                for s in sorted(set(sec)):
                    m2 = mk & (sec == s)
                    if m2.sum() < 30 or np.std(gv[m2]) == 0:
                        continue
                    r, p = stats.spearmanr(fv[m2], gv[m2]); per.append((s, r, p, int(m2.sum())))
                if len(per) < 2:
                    continue
                zz = np.arctanh(np.clip([r for _, r, _, _ in per], -.999, .999))
                t, p = stats.ttest_1samp(zz, 0) if len(zz) > 2 else (np.nan, np.nan)
                rows.append(dict(mode=mode, feature=fn, module=MOD.get(fn, 'module_score'),
                                 marker=g, n_sections=len(per),
                                 mean_rho=round(float(np.tanh(zz.mean())), 4),
                                 min_rho=round(float(min(r for _, r, _, _ in per)), 4),
                                 max_rho=round(float(max(r for _, r, _, _ in per)), 4),
                                 n_sections_same_sign=int(max(sum(1 for _, r, _, _ in per if r > 0),
                                                              sum(1 for _, r, _, _ in per if r < 0))),
                                 p_across_sections=p,
                                 per_section=';'.join(f"{s}:rho={r:.3f},p={pp:.3g},n={n}"
                                                      for s, r, pp, n in per)))
    SX = pd.DataFrame(rows); SX['q'] = multipletests(SX.p_across_sections.fillna(1), method='fdr_bh')[1]
    SX.to_csv(f"{OUT}/spatial_module_immune_correlation.csv", index=False)

    sp = o[['sample', 'region', 'region_confidence', 'sp_x', 'sp_y',
            'n_genes_by_counts', 'total_counts']].rename(columns={'sample': 'section'})
    for m in MODULES + ['panel_all']:
        sp['MOD_' + m] = M[m].values.round(4)
    for g in IMM:
        sp['marker_' + g] = X[g].values.round(4)
    sp.to_csv(f"{OUT}/spatial_per_spot_scores.csv")


if __name__ == '__main__':
    if not cache_is_complete():
        stage1_extract()
    DAT = load_all()
    cg, cm = step1_compartments(DAT)
    step2_immune(DAT)
    step3_bcg(DAT)
    step4_baseline(DAT, cg)
    step5_spatial(DAT)
    print('done ->', OUT)
```
