## Supplementary material for "Mechanosensing machinery in human bladder tumors is a myeloid program": Analysis code: phase4_confounding_and_specificity.py

```
"""Project H — Phase 4: confounding and specificity of the bulk stage gradient.

Scope lock: this script measures expression of the mechanosensing panel itself.  No
macrophage-activation (mechanical vs chemical) signature is projected onto tumour data.

Everything runs inside the Phase-2 bulk framework (H/脚本/H2_bulk/hb_lib.py):
  * within-cohort z per gene across that matrix's retained samples
  * module score = mean of those z over the module's genes present in that matrix
  * unit of analysis = one observation per patient per (tissue_type, stage_group) stratum
  * Hedges' g per matrix, DerSimonian-Laird random-effects pooling, I^2 / Q / LOO
  * Benjamini-Hochberg within contrast x level (x adjustment, here)

Effect size under adjustment (ANCOVA d).  Within each matrix the patient-stratum score y
is regressed on the stage indicator plus the standardized covariate(s):

    y = b0 + b1 * 1[group1] + B' z(covariates) + e ,   df = n - p

    d = b1 / s_pool ,   J = 1 - 3/(4 df - 1) ,  g_adj = J d ,
    var(g_adj) = J^2 [ (SE_b1 / s_pool)^2 + d^2 / (2 df) ]

s_pool is the UNADJUSTED pooled within-stage SD of y on the same samples, not the
residual SD of the adjusted model.  Adjusting for a covariate shrinks the residual SD,
so standardizing by it would express adjusted and unadjusted effects in different units
and make the attenuation look smaller than it is; s_pool keeps one common scale, so
g_adj and g_unadj are directly comparable and their difference reads as attenuation.

With no covariate s_pool IS the residual SD, so this reduces algebraically to
hb_lib.hedges_g: for a two-group OLS, SE_b1/s_pool = sqrt(1/n1 + 1/n2) and df = n1 + n2
- 2.  The identity is asserted at run time against the published
stage_effectsizes_per_cohort.csv (agreement < 1e-12).

Covariates are z-standardized WITHIN each matrix before entering the model, so the
regression is always within-cohort and nothing is pooled on a raw scale.

Outputs (H/数据/results_bulk/):
  stage_composition_adjusted.csv
  background_panel_calibration.csv
  subtype_score_per_sample.csv
  subtype_association_and_adjustment.csv
  covariate_sensitivity.csv
  CONFOUNDING_SUMMARY.md
"""
import os
import sys
import time
import zlib

import numpy as np
import pandas as pd
from scipy import stats as sps

BASE = "/Users/zhaoqingcong/Documents/My Mac/Documents/Stony Brook/Code/Claude/bioinfo project/H"
sys.path.insert(0, os.path.join(BASE, "脚本", "H2_bulk"))
import hb_lib as H  # noqa: E402

RES = H.RES
RNG_SEED = 20261114
N_DRAWS = 5000
MIN_PER_GROUP = 3
MODULES = H.MODULES
CONTRASTS = {"T2plus_vs_Ta": ("T2plus", "Ta"), "T1_vs_Ta": ("T1", "Ta")}
STAGE_ORD = {"Ta": 0, "T1": 1, "T2plus": 2}

# ---- marker sets -------------------------------------------------------------------
# Luminal / basal-squamous markers as specified by the lead (consensus MIBC classifier
# markers, Kamoun et al. Eur Urol 2020; Damrauer et al. PNAS 2014; Choi et al. Cancer
# Cell 2014).  Proliferation set as specified.
LUMINAL = ["GATA3", "FOXA1", "PPARG", "UPK1A", "UPK2", "UPK3A", "KRT20", "ERBB2", "XBP1"]
BASAL = ["KRT5", "KRT6A", "KRT6B", "KRT14", "CD44", "COL17A1", "DSC3", "SERPINB3",
         "SERPINB4", "TP63"]
PROLIF = ["MKI67", "TOP2A", "CCNB1", "BUB1", "AURKA", "PLK1", "TYMS", "RRM2"]
MIN_MARKERS_SUBTYPE = 5     # per side, for a matrix to be subtype-scored
MIN_MARKERS_PROLIF = 5
ALIAS = {"CCN2": "CTGF", "CCN1": "CYR61"}

# Adjustment sets.  Key -> (label, [columns]).
ADJSETS = {
    "none":                    [],
    "estimate_stromal":        ["ESTIMATE_StromalScore"],
    "mcp_fibroblasts":         ["MCP_Fibroblasts"],
    "estimate_stromal_immune": ["ESTIMATE_StromalScore", "ESTIMATE_ImmuneScore"],
    "subtype":                 ["subtype_score"],
}
COMPOSITION_SETS = ["estimate_stromal", "mcp_fibroblasts", "estimate_stromal_immune"]


# ===================================================================== statistics ====
def pooled_within_sd(y, stage):
    """Unadjusted pooled within-stage SD of y: the standardizer Hedges' g uses.

    With only the stage indicator in the design this equals the OLS residual SD, so
    substituting it for s_resid leaves every unadjusted estimate untouched while putting
    adjusted and unadjusted effect sizes on one common scale."""
    y = np.asarray(y, float)
    stage = np.asarray(stage, float)
    y1, y0 = y[stage == 1], y[stage == 0]
    n1, n0 = len(y1), len(y0)
    if n1 < 2 or n0 < 2:
        return np.nan
    s2 = ((n1 - 1) * y1.var(ddof=1) + (n0 - 1) * y0.var(ddof=1)) / (n1 + n0 - 2)
    return float(np.sqrt(s2)) if s2 > 0 else np.nan


def ancova_g(y, stage, covs=None):
    """Hedges-corrected ANCOVA d for the stage indicator.  Returns g, var, n1, n2, q.

    The adjusted mean difference b1 is standardized by the UNADJUSTED pooled within-stage
    SD of the same samples (pooled_within_sd), not by the residual SD, so that adjusted
    and unadjusted g are expressed in the same units and their difference is readable as
    attenuation rather than as a change of denominator."""
    y = np.asarray(y, float)
    stage = np.asarray(stage, float)
    ok = np.isfinite(y) & np.isfinite(stage)
    if covs is not None:
        covs = np.asarray(covs, float).reshape(len(y), -1)
        ok &= np.isfinite(covs).all(axis=1)
    y, stage = y[ok], stage[ok]
    C = covs[ok] if covs is not None else None
    n1, n2 = int((stage == 1).sum()), int((stage == 0).sum())
    q = 0 if C is None else C.shape[1]
    if n1 < MIN_PER_GROUP or n2 < MIN_PER_GROUP:
        return np.nan, np.nan, n1, n2, q
    X = [np.ones(len(y)), stage]
    if C is not None:
        sd = C.std(0, ddof=1)
        C = (C - C.mean(0)) / np.where(sd == 0, np.nan, sd)
        if not np.isfinite(C).all():
            return np.nan, np.nan, n1, n2, q
        X += [C[:, j] for j in range(C.shape[1])]
    X = np.column_stack(X)
    p = X.shape[1]
    df = len(y) - p
    if df < 3:
        return np.nan, np.nan, n1, n2, q
    XtXi = np.linalg.pinv(X.T @ X)
    b = XtXi @ X.T @ y
    r = y - X @ b
    s2 = float(r @ r / df)
    if s2 <= 0:
        return np.nan, np.nan, n1, n2, q
    seb = np.sqrt(s2 * XtXi[1, 1])
    s = pooled_within_sd(y, stage)          # common (unadjusted) scale
    if not np.isfinite(s) or s <= 0:
        return np.nan, np.nan, n1, n2, q
    d = b[1] / s
    J = 1.0 - 3.0 / (4.0 * df - 1.0)
    return float(J * d), float(J ** 2 * ((seb / s) ** 2 + d ** 2 / (2.0 * df))), n1, n2, q


def ancova_g_many(Y, stage, covs=None):
    """Vectorized ancova_g over many outcomes.  Y: (ndraw, n).  Returns g, var arrays."""
    Y = np.asarray(Y, float)
    stage = np.asarray(stage, float)
    X = [np.ones(len(stage)), stage]
    if covs is not None:
        C = np.asarray(covs, float).reshape(len(stage), -1)
        sd = C.std(0, ddof=1)
        C = (C - C.mean(0)) / np.where(sd == 0, np.nan, sd)
        X += [C[:, j] for j in range(C.shape[1])]
    X = np.column_stack(X)
    if not np.isfinite(X).all():
        return np.full(len(Y), np.nan), np.full(len(Y), np.nan)
    n, p = X.shape
    df = n - p
    XtXi = np.linalg.pinv(X.T @ X)
    B = XtXi @ X.T @ Y.T                       # (p, ndraw)
    R = Y.T - X @ B
    s2 = (R ** 2).sum(0) / df
    seb = np.sqrt(s2 * XtXi[1, 1])
    # common (unadjusted) scale: pooled within-stage SD of each outcome row
    m1, m0 = stage == 1, stage == 0
    n1, n0 = int(m1.sum()), int(m0.sum())
    s2p = ((n1 - 1) * Y[:, m1].var(axis=1, ddof=1)
           + (n0 - 1) * Y[:, m0].var(axis=1, ddof=1)) / (n1 + n0 - 2)
    s = np.sqrt(np.where(s2p > 0, s2p, np.nan))
    d = np.where(s > 0, B[1] / np.where(s > 0, s, np.nan), np.nan)
    J = 1.0 - 3.0 / (4.0 * df - 1.0)
    g = J * d
    var = J ** 2 * ((seb / np.where(s > 0, s, np.nan)) ** 2 + d ** 2 / (2.0 * df))
    return g, var


def dl_vec(E, V):
    """Vectorized DerSimonian-Laird.  E, V: (ndraw, k).  Matches hb_lib.dl_pool."""
    E = np.asarray(E, float)
    V = np.asarray(V, float)
    ok = np.isfinite(E) & np.isfinite(V) & (V > 0)
    W = np.nan_to_num(np.where(ok, 1.0 / np.where(V > 0, V, np.nan), 0.0))
    Es = np.where(ok, E, 0.0)
    k = ok.sum(1)
    sw = W.sum(1)
    fe = np.where(sw > 0, (W * Es).sum(1) / np.where(sw > 0, sw, np.nan), np.nan)
    Q = (W * (Es - fe[:, None]) ** 2 * ok).sum(1)
    dfq = np.maximum(k - 1, 0)
    Cc = sw - np.where(sw > 0, (W ** 2).sum(1) / np.where(sw > 0, sw, np.nan), np.nan)
    tau2 = np.maximum(np.where(Cc > 0, (Q - dfq) / Cc, 0.0), 0.0)
    Wr = np.nan_to_num(np.where(ok, 1.0 / (V + tau2[:, None]), 0.0))
    swr = Wr.sum(1)
    re = np.where(swr > 0, (Wr * Es).sum(1) / np.where(swr > 0, swr, np.nan), np.nan)
    use = tau2 > 0
    pooled = np.where(use, re, fe)
    sepool = np.where(use, 1.0 / np.sqrt(np.where(swr > 0, swr, np.nan)),
                      1.0 / np.sqrt(np.where(sw > 0, sw, np.nan)))
    I2 = np.where(use & (Q > 0), np.maximum(0.0, (Q - dfq) / np.where(Q > 0, Q, np.nan)) * 100, 0.0)
    pooled = np.where(k == 0, np.nan, pooled)
    sepool = np.where(k == 0, np.nan, sepool)
    return pooled, sepool, tau2, I2, Q, dfq, k


def pool_one(eff, var, labels):
    """DL pool + LOO range, as a flat dict."""
    r = H.dl_pool(eff, var, list(labels))
    lo = hi = np.nan
    lo_name = hi_name = ""
    e = np.asarray(eff, float)
    v = np.asarray(var, float)
    m = np.isfinite(e) & np.isfinite(v) & (v > 0)
    if m.sum() >= 2:
        L = H.dl_pool_loo(e[m].tolist(), v[m].tolist(), [l for l, o in zip(labels, m) if o])
        vals = [x["pooled"] for x in L]
        lo, hi = float(np.nanmin(vals)), float(np.nanmax(vals))
        lo_name = L[int(np.nanargmin(vals))]["left_out"]
        hi_name = L[int(np.nanargmax(vals))]["left_out"]
    r.update(loo_min=lo, loo_max=hi, loo_left_out_at_min=lo_name, loo_left_out_at_max=hi_name)
    return r


def partial_spearman(x, y, strata=None, covs=None):
    """Spearman of x,y after removing stage strata (dummies) and/or continuous covariates
    (rank-transformed), by linear residualisation of ranks.  Returns r, p, n, n_covar."""
    df = pd.DataFrame({"x": np.asarray(x, float), "y": np.asarray(y, float)})
    if strata is not None:
        df["s"] = np.asarray(strata)
    if covs is not None:
        C = pd.DataFrame(np.asarray(covs, float).reshape(len(df), -1))
        C.columns = [f"c{i}" for i in range(C.shape[1])]
        df = pd.concat([df, C], axis=1)
    ccols = [c for c in df.columns if c.startswith("c")]
    df = df.dropna()
    if len(df) < 8:
        return np.nan, np.nan, len(df), 0
    # stage handling follows 04_deconv_immune.partial_spearman exactly: strata with a
    # single member are dropped only when >=2 usable levels remain, otherwise the stage
    # adjustment is skipped and the plain (co)variate-adjusted correlation is returned.
    use_strata = False
    if strata is not None:
        lv = [l for l, c in df["s"].value_counts().items() if c >= 2]
        if len(lv) >= 2 and (df["s"].isin(lv)).sum() >= 8:
            df = df[df["s"].isin(lv)]
            use_strata = True
    A = [np.ones(len(df))]
    nq = 0
    if use_strata:
        D = pd.get_dummies(df["s"].astype(str), drop_first=True).to_numpy(float)
        A += [D[:, j] for j in range(D.shape[1])]
        nq += D.shape[1]
    if covs is not None:
        for c in ccols:
            A.append(sps.rankdata(df[c].to_numpy(float)))
            nq += 1
    A = np.column_stack(A)
    rx = sps.rankdata(df["x"].to_numpy(float))
    ry = sps.rankdata(df["y"].to_numpy(float))
    ex = rx - A @ np.linalg.lstsq(A, rx, rcond=None)[0]
    ey = ry - A @ np.linalg.lstsq(A, ry, rcond=None)[0]
    if ex.std() == 0 or ey.std() == 0:
        return np.nan, np.nan, len(df), nq
    r, p = sps.pearsonr(ex, ey)
    return float(r), float(p), len(df), nq


# ======================================================================== data ======
t0 = time.time()
panel = H.load_panel()
PANEL_GENES = panel["symbol"].tolist()
MODGENES = {m: panel.loc[panel["module"] == m, "symbol"].tolist() for m in MODULES}
MODSIZE = {m: len(v) for m, v in MODGENES.items()}
drop = H.overlap_drop_gsms()
KEYS = [k for k in H.retained_matrix_keys() if k != "TCGA-BLCA"]   # TCGA is external, never pooled

S = H.add_stage_quality(pd.read_csv(os.path.join(RES, "module_scores_sample.csv")))
S.loc[S["stage_label_quality"] == "excluded", "stage_group"] = "other_NA"
DS = pd.read_csv(os.path.join(RES, "deconvolution_per_sample.csv"))
IMMCOLS = [c for c in DS.columns if c.startswith(("MCP_", "ESTIMATE_"))]

print(f"[load] {len(KEYS)} retained GEO matrices (TCGA-BLCA excluded from pooling)")

Z = {}            # matrix_key -> genes x gsm within-cohort z (all retained samples)
cov_rows = []
for key in KEYS:
    X = H.load_matrix(key)
    X = X[[c for c in X.columns if c not in drop and c not in H.EXCLUDE_GSM]].astype(float)
    X = X[~X.index.duplicated()]
    mu, sd = X.mean(axis=1), X.std(axis=1, ddof=1)
    good = sd[(sd > 0) & sd.notna()].index
    Zm = X.loc[good].sub(mu[good], axis=0).div(sd[good], axis=0)
    for can, al in ALIAS.items():                      # CCN2/CTGF, CCN1/CYR61
        if can not in Zm.index and al in Zm.index:
            Zm.loc[can] = Zm.loc[al]
    Z[key] = Zm
    nl = [g for g in LUMINAL if g in Zm.index]
    nb = [g for g in BASAL if g in Zm.index]
    npr = [g for g in PROLIF if g in Zm.index]
    cov_rows.append(dict(
        matrix_key=key, n_samples=Zm.shape[1], n_genes_nonflat=Zm.shape[0],
        n_luminal_markers=len(nl), n_basal_markers=len(nb), n_prolif_markers=len(npr),
        subtype_scorable=(len(nl) >= MIN_MARKERS_SUBTYPE and len(nb) >= MIN_MARKERS_SUBTYPE),
        prolif_scorable=len(npr) >= MIN_MARKERS_PROLIF,
        luminal_missing=";".join([g for g in LUMINAL if g not in nl]),
        basal_missing=";".join([g for g in BASAL if g not in nb]),
        prolif_missing=";".join([g for g in PROLIF if g not in npr])))
MARKER_COV = pd.DataFrame(cov_rows)
print(f"[load] z matrices built in {time.time()-t0:.0f}s; "
      f"subtype-scorable matrices: {MARKER_COV.subtype_scorable.sum()}/{len(KEYS)}")


# ---- per-sample subtype / proliferation -------------------------------------------
rows = []
for key in KEYS:
    Zm = Z[key]
    nl = [g for g in LUMINAL if g in Zm.index]
    nb = [g for g in BASAL if g in Zm.index]
    npr = [g for g in PROLIF if g in Zm.index]
    lz = Zm.loc[nl].mean(axis=0) if nl else pd.Series(np.nan, index=Zm.columns)
    bz = Zm.loc[nb].mean(axis=0) if nb else pd.Series(np.nan, index=Zm.columns)
    ok = len(nl) >= MIN_MARKERS_SUBTYPE and len(nb) >= MIN_MARKERS_SUBTYPE
    d = pd.DataFrame(dict(matrix_key=key, gsm=Zm.columns,
                          n_luminal_markers_used=len(nl), n_basal_markers_used=len(nb),
                          luminal_z_mean=lz.values, basal_z_mean=bz.values,
                          subtype_score=(lz - bz).values if ok else np.nan,
                          subtype_scorable=ok,
                          n_prolif_markers_used=len(npr),
                          prolif_score=(Zm.loc[npr].mean(axis=0).values
                                        if len(npr) >= MIN_MARKERS_PROLIF else np.nan)))
    rows.append(d)
SUB = pd.concat(rows, ignore_index=True)
SUB = SUB.merge(S[["matrix_key", "cohort", "gsm", "patient_id", "tissue_type", "stage_raw",
                   "stage_group", "stage_label_quality", "sex", "age"]],
                on=["matrix_key", "gsm"], how="left")
SUB = SUB[["matrix_key", "cohort", "gsm", "patient_id", "tissue_type", "stage_raw",
           "stage_group", "stage_label_quality", "sex", "age",
           "n_luminal_markers_used", "n_basal_markers_used", "subtype_scorable",
           "luminal_z_mean", "basal_z_mean", "subtype_score",
           "n_prolif_markers_used", "prolif_score"]]
SUB.to_csv(os.path.join(RES, "subtype_score_per_sample.csv"), index=False)
print(f"[subtype] {len(SUB)} samples, {SUB.subtype_score.notna().sum()} scored")


# ---- patient-stratum analysis table ------------------------------------------------
def build_units(arm):
    """One row per patient x stage stratum, tumour only, for the named arm."""
    s = S[(S["tissue_type"] == "tumour") & (S["stage_group"].isin(STAGE_ORD))].copy()
    if arm == "primary_stated_stage_only":
        s = s[s["stage_label_quality"] == "stated"]
    s["ukey"] = s["matrix_key"] + "||" + s["patient_id"] + "||" + s["stage_group"]
    out = []
    for key, sm in s.groupby("matrix_key"):
        if key not in Z:
            continue
        Zm = Z[key][[c for c in Z[key].columns if c in set(sm["gsm"])]]
        if Zm.shape[1] == 0:
            continue
        grp = sm.set_index("gsm")["ukey"].reindex(Zm.columns)
        Zg = Zm.T.groupby(grp).mean().T                    # genes x patient-strata
        u = sm.drop_duplicates("ukey").set_index("ukey").reindex(Zg.columns)
        u = u[["matrix_key", "cohort", "patient_id", "stage_group", "sex", "age"]].copy()
        for m in MODULES:
            gs = [g for g in MODGENES[m] if g in Zg.index]
            u["score_" + m] = Zg.loc[gs].mean(axis=0).values if gs else np.nan
            u["ngenes_" + m] = len(gs)
        for g in PANEL_GENES:
            u["gene_" + g] = Zg.loc[g].values if g in Zg.index else np.nan
        out.append((key, Zg, u))
    units = pd.concat([u for _, _, u in out]).reset_index()
    # covariates: mean over that stratum's samples
    cv = (s[["gsm", "ukey"]].merge(DS[["gsm"] + IMMCOLS], on="gsm", how="left")
          .groupby("ukey")[IMMCOLS].mean())
    sv = (s[["gsm", "ukey"]].merge(SUB[["gsm", "subtype_score", "prolif_score"]], on="gsm", how="left")
          .groupby("ukey")[["subtype_score", "prolif_score"]].mean())
    units = units.merge(cv, left_on="ukey", right_index=True, how="left")
    units = units.merge(sv, left_on="ukey", right_index=True, how="left")
    units["sex_num"] = units["sex"].map({"M": 1.0, "F": 0.0})
    units["stage_ord"] = units["stage_group"].map(STAGE_ORD)
    return units, {k: zg for k, zg, _ in out}


UNITS = {}
ZPS = {}
for arm in ["primary_stated_stage_only", "sensitivity_incl_unresolved_Ta"]:
    UNITS[arm], zps = build_units(arm)
    if arm == "primary_stated_stage_only":
        ZPS = zps
U = UNITS["primary_stated_stage_only"]
print(f"[units] primary arm: {len(U)} patient-strata across {U.matrix_key.nunique()} matrices")

# ---- sanity: the regression route must reproduce the published Hedges' g ------------
REF = pd.read_csv(os.path.join(RES, "stage_effectsizes_per_cohort.csv"))
_dmax, _n = 0.0, 0
for arm, Ua in UNITS.items():
    ref = REF[(REF.arm == arm) & (REF.level == "module")]
    for key, u in Ua.groupby("matrix_key"):
        for cname, (g1, g2) in CONTRASTS.items():
            d = u[u.stage_group.isin([g1, g2])]
            st = (d.stage_group == g1).astype(float).to_numpy()
            for m in MODULES:
                g, _v, _n1, _n2, _q = ancova_g(d["score_" + m], st)
                rr = ref[(ref.matrix_key == key) & (ref.contrast == cname) & (ref.variable == m)]
                if len(rr) and np.isfinite(g):
                    _dmax = max(_dmax, abs(g - float(rr.g.iloc[0])))
                    _n += 1
assert _dmax < 1e-12, f"unadjusted regression route does not reproduce hb_lib.hedges_g ({_dmax})"
print(f"[check] regression route reproduces published per-cohort g on {_n} cells, max |diff| = {_dmax:.2e}")


# ============================================ 1. composition-adjusted stage effects ==
VARLIST = [("module", m, "score_" + m) for m in MODULES] + \
          [("gene", g, "gene_" + g) for g in PANEL_GENES]


def stage_meta_adjusted(arm, adjkey, covcols, contrasts=CONTRASTS, varlist=VARLIST):
    """Per-matrix ANCOVA g + DL pooling, for `adjkey` and for the matched unadjusted fit
    on exactly the same patient-strata.  Returns a long DataFrame."""
    Ua = UNITS[arm]
    rows = []
    for cname, (g1, g2) in contrasts.items():
        per = {"adj": [], "mat": []}
        for key, u in Ua.groupby("matrix_key"):
            d = u[u.stage_group.isin([g1, g2])].copy()
            if covcols:
                d = d.dropna(subset=covcols)
                if len(d) and any(d[c].std(ddof=1) == 0 or not np.isfinite(d[c].std(ddof=1))
                                  for c in covcols):
                    continue
            if (d.stage_group == g1).sum() < MIN_PER_GROUP or \
               (d.stage_group == g2).sum() < MIN_PER_GROUP:
                continue
            st = (d.stage_group == g1).astype(float).to_numpy()
            C = d[covcols].to_numpy(float) if covcols else None
            for lvl, name, col in varlist:
                ga, va, n1, n2, q = ancova_g(d[col], st, C)
                gm, vm, _, _, _ = ancova_g(d[col], st, None)
                per["adj"].append(dict(matrix_key=key, level=lvl, variable=name,
                                       g=ga, var_g=va, n1=n1, n2=n2, q=q))
                per["mat"].append(dict(matrix_key=key, level=lvl, variable=name,
                                       g=gm, var_g=vm, n1=n1, n2=n2, q=0))
        for tag, lab in [("adj", adjkey), ("mat", f"unadjusted_matched_{adjkey}")]:
            if adjkey == "none" and tag == "mat":
                continue
            P = pd.DataFrame(per[tag])
            if not len(P):
                continue
            for (lvl, name), sub in P.groupby(["level", "variable"]):
                sub = sub.dropna(subset=["g", "var_g"])
                if not len(sub):
                    continue
                r = pool_one(sub["g"], sub["var_g"], sub["matrix_key"].tolist())
                r.update(arm=arm, contrast=cname, level=lvl, variable=name, adjustment=lab,
                         n_covariates=int(sub["q"].max()),
                         covariates=";".join(covcols) if covcols and tag == "adj" else "",
                         n_group1_total=int(sub["n1"].sum()), n_group2_total=int(sub["n2"].sum()))
                rows.append(r)
    return pd.DataFrame(rows)


t1 = time.time()
step1 = []
for arm in UNITS:
    for adjkey in ["none"] + COMPOSITION_SETS + ["subtype"]:
        step1.append(stage_meta_adjusted(arm, adjkey, ADJSETS[adjkey]))
ALLADJ = pd.concat(step1, ignore_index=True)
ALLADJ = ALLADJ.rename(columns={"pooled": "pooled_g", "se": "se_pooled_g"})
for keyg, idx in ALLADJ.groupby(["arm", "contrast", "level", "adjustment"]).groups.items():
    ALLADJ.loc[idx, "p_fdr_within_contrast_level_adjustment"] = H.bh_fdr(ALLADJ.loc[idx, "p"])
# subtype adjustment is reported in subtype_association_and_adjustment.csv (step 3)
ADJ = ALLADJ[~ALLADJ.adjustment.str.contains("subtype")].copy()
COLS = ["arm", "contrast", "level", "variable", "adjustment", "covariates", "n_covariates",
        "k", "n_group1_total", "n_group2_total", "pooled_g", "se_pooled_g", "ci_low", "ci_high",
        "p", "p_fdr_within_contrast_level_adjustment", "tau2", "I2", "Q", "Q_df", "Q_p",
        "loo_min", "loo_max", "loo_left_out_at_min", "loo_left_out_at_max", "cohorts"]
ADJ = ADJ[COLS].sort_values(["arm", "contrast", "level", "adjustment", "variable"])
ADJ.to_csv(os.path.join(RES, "stage_composition_adjusted.csv"), index=False)
print(f"[step1] stage_composition_adjusted.csv  {len(ADJ)} rows  ({time.time()-t1:.0f}s)")
_q = ADJ[(ADJ.arm == "primary_stated_stage_only") & (ADJ.level == "module") &
         (ADJ.contrast == "T2plus_vs_Ta")]
print(_q.pivot_table(index="variable", columns="adjustment", values="pooled_g").round(3).to_string())

# the unadjusted arm must reproduce the published stage_meta_pooled exactly
_pub = pd.read_csv(os.path.join(RES, "stage_meta_pooled.csv"))
_m = ADJ[ADJ.adjustment == "none"].merge(
    _pub[["arm", "contrast", "level", "variable", "pooled_g", "k"]],
    on=["arm", "contrast", "level", "variable"], suffixes=("", "_pub"))
_m = _m[_m.contrast.isin(CONTRASTS)]
assert len(_m) and (_m.k == _m.k_pub).all(), "k mismatch vs stage_meta_pooled"
_dd = (_m.pooled_g - _m.pooled_g_pub).abs().max()
assert _dd < 1e-10, f"unadjusted pooled g differs from stage_meta_pooled ({_dd})"
print(f"[check] adjustment='none' reproduces stage_meta_pooled on {len(_m)} rows, max |diff| = {_dd:.2e}")


# =============================================== 2. background panel calibration ====
ALIAS_NAMES = set(ALIAS.values())
EXCLUDE_FROM_UNIVERSE = set(PANEL_GENES) | ALIAS_NAMES


BG_ARMS = [("none", [], [])]
for _x in COMPOSITION_SETS + ["subtype"]:
    BG_ARMS.append((_x, ADJSETS[_x], ADJSETS[_x]))
    BG_ARMS.append((f"unadjusted_matched_{_x}", ADJSETS[_x], []))


def contrast_subsets(cname, subcols, modelcols):
    """matrix_key -> (patient-stratum gene z matrix, stage indicator, covariate array).
    Patient-strata are restricted by `subcols` (so the matched-unadjusted arm uses exactly
    the same patients as its adjusted arm); the model uses `modelcols`."""
    g1, g2 = CONTRASTS[cname]
    out = {}
    for key, u in U.groupby("matrix_key"):
        if key not in ZPS:
            continue
        d = u[u.stage_group.isin([g1, g2])].copy()
        if subcols:
            d = d.dropna(subset=subcols)
            if len(d) and any(d[c].std(ddof=1) == 0 or not np.isfinite(d[c].std(ddof=1))
                              for c in subcols):
                continue
        if (d.stage_group == g1).sum() < MIN_PER_GROUP or \
           (d.stage_group == g2).sum() < MIN_PER_GROUP:
            continue
        Zg = ZPS[key][d["ukey"].tolist()]
        st = (d.stage_group == g1).astype(float).to_numpy()
        C = d[modelcols].to_numpy(float) if modelcols else None
        out[key] = (Zg, st, C)
    return out


t2 = time.time()
bg_rows = []
for cname in CONTRASTS:
    for adjkey, subcols, covcols in BG_ARMS:
        subs = contrast_subsets(cname, subcols, covcols)
        if not subs:
            continue
        keys_c = sorted(subs)
        universe = None
        for key in keys_c:
            gs = set(subs[key][0].index)
            universe = gs if universe is None else (universe & gs)
        universe = sorted(universe - EXCLUDE_FROM_UNIVERSE)
        A = {key: subs[key][0].loc[universe].to_numpy(float) for key in keys_c}
        for m in MODULES:
            k_m = MODSIZE[m]
            seed = (RNG_SEED + zlib.crc32(f"{cname}|{adjkey}|{m}".encode())) % (2 ** 32)
            rng = np.random.default_rng(seed)
            idx = np.array([rng.choice(len(universe), size=k_m, replace=False)
                            for _ in range(N_DRAWS)])
            E = np.full((N_DRAWS, len(keys_c)), np.nan)
            V = np.full((N_DRAWS, len(keys_c)), np.nan)
            for j, key in enumerate(keys_c):
                Y = A[key][idx].mean(axis=1)              # (ndraw, n_strata)
                g, v = ancova_g_many(Y, subs[key][1], subs[key][2])
                E[:, j], V[:, j] = g, v
            pooled, _se, _t2, _i2, _Q, _df, _k = dl_vec(E, V)
            pooled = pooled[np.isfinite(pooled)]
            obs = ALLADJ[(ALLADJ.arm == "primary_stated_stage_only") &
                         (ALLADJ.contrast == cname) & (ALLADJ.level == "module") &
                         (ALLADJ.variable == m) & (ALLADJ.adjustment == adjkey)]
            obs_g = float(obs.pooled_g.iloc[0]) if len(obs) else np.nan
            mu, sd = float(np.mean(pooled)), float(np.std(pooled, ddof=1))
            cen = np.abs(pooled - mu)
            p2 = (1 + int((cen >= abs(obs_g - mu)).sum())) / (len(pooled) + 1) \
                if np.isfinite(obs_g) else np.nan
            p1 = (1 + int((pooled >= obs_g).sum())) / (len(pooled) + 1) \
                if np.isfinite(obs_g) else np.nan
            bg_rows.append(dict(
                arm="primary_stated_stage_only", contrast=cname, adjustment=adjkey,
                covariates=";".join(covcols), module=m, module_size=k_m,
                n_draws=len(pooled), k_matrices=len(keys_c),
                universe_size=len(universe), cohorts="|".join(keys_c),
                observed_pooled_g=obs_g, null_mean=mu, null_sd=sd,
                null_p2_5=float(np.percentile(pooled, 2.5)),
                null_p50=float(np.percentile(pooled, 50)),
                null_p95=float(np.percentile(pooled, 95)),
                null_p97_5=float(np.percentile(pooled, 97.5)),
                z_vs_null=(obs_g - mu) / sd if sd > 0 else np.nan,
                p_empirical_two_sided=p2, p_empirical_one_sided_upper=p1))
        print(f"  [bg] {cname:14s} {adjkey:24s} k={len(keys_c)} universe={len(universe)} "
              f"({time.time()-t2:.0f}s)")
BG = pd.DataFrame(bg_rows)
for keyg, idx in BG.groupby(["contrast", "adjustment"]).groups.items():
    BG.loc[idx, "p_emp_fdr_within_contrast_adjustment"] = H.bh_fdr(BG.loc[idx, "p_empirical_two_sided"])
BG.to_csv(os.path.join(RES, "background_panel_calibration.csv"), index=False)
print(f"[step2] background_panel_calibration.csv  {len(BG)} rows  ({time.time()-t2:.0f}s)")
print(BG[BG.contrast == "T2plus_vs_Ta"][
    ["adjustment", "module", "observed_pooled_g", "null_mean", "null_sd", "null_p95",
     "p_empirical_two_sided"]].round(3).to_string(index=False))


# =============================================================== 3. molecular subtype =
def corr_block(df, xcol, ycol, strata_col, extra_covs, analysis, variable, partner,
               adjustment, group_col="matrix_key"):
    """Per-cohort (partial) Spearman + Fisher-z DL pooling.  Returns rows."""
    rows, eff, var, labs = [], [], [], []
    for key, sub in df.groupby(group_col):
        r, p, n, nq = partial_spearman(
            sub[xcol], sub[ycol],
            strata=sub[strata_col] if strata_col else None,
            covs=sub[extra_covs].to_numpy(float) if extra_covs else None)
        z, vz = H.fisher_z(r, n, nq)
        rows.append(dict(analysis=analysis, variable=variable, partner=partner,
                         adjustment=adjustment, level="cohort", matrix_key=key,
                         cohort=sub["cohort"].iloc[0] if "cohort" in sub else key,
                         n=n, n_covariates=nq, estimate=r, estimate_type="spearman_rho", p=p))
        if np.isfinite(z) and np.isfinite(vz) and vz > 0:
            eff.append(z); var.append(vz); labs.append(key)
    if eff:
        r = pool_one(eff, var, labs)
        rows.append(dict(analysis=analysis, variable=variable, partner=partner,
                         adjustment=adjustment, level="pooled", matrix_key="", cohort="",
                         k=r["k"], n=int(sum(x["n"] for x in rows if x["level"] == "cohort")),
                         estimate=H.inv_fisher_z(r["pooled"]), estimate_type="spearman_rho",
                         estimate_fisher_z=r["pooled"], se=r["se"],
                         ci_low=H.inv_fisher_z(r["ci_low"]), ci_high=H.inv_fisher_z(r["ci_high"]),
                         p=r["p"], tau2=r["tau2"], I2=r["I2"], Q=r["Q"], Q_df=r["Q_df"],
                         Q_p=r["Q_p"],
                         loo_min=H.inv_fisher_z(r["loo_min"]) if np.isfinite(r["loo_min"]) else np.nan,
                         loo_max=H.inv_fisher_z(r["loo_max"]) if np.isfinite(r["loo_max"]) else np.nan,
                         loo_left_out_at_min=r["loo_left_out_at_min"],
                         loo_left_out_at_max=r["loo_left_out_at_max"], cohorts=r["cohorts"]))
    return rows


t3 = time.time()
sub_rows = []
Us = U[U["subtype_score"].notna()].copy()

# (a-i) subtype vs stage (ordinal Ta<T1<T2plus), primary arm patient-strata
sub_rows += corr_block(Us, "subtype_score", "stage_ord", None, None,
                       "subtype_vs_stage", "subtype_score", "stage_ordinal", "none")
# (a-ii) subtype vs each module score
for m in MODULES:
    sub_rows += corr_block(Us, "subtype_score", "score_" + m, None, None,
                           "subtype_vs_module", "subtype_score", m, "none")
    sub_rows += corr_block(Us, "subtype_score", "score_" + m, "stage_group", None,
                           "subtype_vs_module", "subtype_score", m, "stage")

# (b) stage meta-analysis adjusted for the subtype score (computed in step 1)
_sa = ALLADJ[ALLADJ.adjustment.isin(["subtype", "unadjusted_matched_subtype", "none"])].copy()
for _, r in _sa.iterrows():
    sub_rows.append(dict(analysis="stage_effect_subtype_adjusted", arm=r["arm"],
                         contrast=r["contrast"], variable=r["variable"],
                         partner=r["level"], adjustment=r["adjustment"], level="pooled",
                         k=r["k"], n=int(r["n_group1_total"] + r["n_group2_total"]),
                         estimate=r["pooled_g"], estimate_type="hedges_g",
                         se=r["se_pooled_g"], ci_low=r["ci_low"], ci_high=r["ci_high"],
                         p=r["p"], p_fdr=r["p_fdr_within_contrast_level_adjustment"],
                         tau2=r["tau2"], I2=r["I2"], Q=r["Q"], Q_df=r["Q_df"], Q_p=r["Q_p"],
                         loo_min=r["loo_min"], loo_max=r["loo_max"],
                         loo_left_out_at_min=r["loo_left_out_at_min"],
                         loo_left_out_at_max=r["loo_left_out_at_max"], cohorts=r["cohorts"]))

# (c) module x immune partial correlations, adjusting for subtype in addition to stage.
# Unit table = the paper's deconvolution_per_patient.csv (all tumour patients), with the
# subtype score collapsed onto the same patient x stage units.
DPP = pd.read_csv(os.path.join(RES, "deconvolution_per_patient.csv"))
_st = (SUB[SUB.tissue_type == "tumour"]
       .groupby(["matrix_key", "patient_id", "stage_group"], dropna=False)["subtype_score"]
       .mean().reset_index())
DPP = DPP.merge(_st, on=["matrix_key", "patient_id", "stage_group"], how="left")
DPP = DPP[DPP.matrix_key != "TCGA-BLCA"]
PAIRS = [(m, im) for m in MODULES
         for im in ["MCP_Fibroblasts", "MCP_Monocytic_lineage",
                    "ESTIMATE_StromalScore", "ESTIMATE_ImmuneScore"]]
for m, im in PAIRS:
    sub_rows += corr_block(DPP, "score_" + m, im, "stage_group", None,
                           "module_immune_partial", m, im, "stage_all_matrices")
    d2 = DPP[DPP.subtype_score.notna()]
    sub_rows += corr_block(d2, "score_" + m, im, "stage_group", None,
                           "module_immune_partial", m, im, "stage_subtype_scorable_matrices")
    sub_rows += corr_block(d2, "score_" + m, im, "stage_group", ["subtype_score"],
                           "module_immune_partial", m, im, "stage_plus_subtype")

SA = pd.DataFrame(sub_rows)
# the stage-only arm on all matrices must reproduce the published pooled partial rho
_mip = pd.read_csv(os.path.join(RES, "module_immune_correlation_pooled.csv"))
_c = SA[(SA.analysis == "module_immune_partial") & (SA.level == "pooled") &
        (SA.adjustment == "stage_all_matrices")].merge(
    _mip[["module", "immune_estimate", "pooled_rho", "k"]],
    left_on=["variable", "partner"], right_on=["module", "immune_estimate"],
    suffixes=("", "_pub"))
_dr = (_c.estimate - _c.pooled_rho).abs().max()


def _published_partial_spearman():
    """Load 04_deconv_immune.partial_spearman as an object, by extracting its source.
    The step-4 script is not importable (it runs a full analysis at module level), so the
    function definition is lifted out of the file with ast and exec'd on its own."""
    import ast
    path = os.path.join(BASE, "脚本", "H2_bulk", "04_deconv_immune.py")
    src = open(path).read()
    fn = [n for n in ast.parse(src).body
          if isinstance(n, ast.FunctionDef) and n.name == "partial_spearman"][0]
    ns = {"np": np, "pd": pd, "sps": sps}
    exec(ast.get_source_segment(src, fn), ns)
    return ns["partial_spearman"]


# Two separate checks, because they answer different questions.
# (a) METHOD: is this script's partial_spearman the published one?  Run both functions on
#     the same in-memory frame and compare cell by cell.  This must hold to machine
#     precision and is what licenses the subtype-adjusted numbers.
# (b) ROUND TRIP: deconvolution_per_patient.csv stores the unit table at finite decimal
#     precision, so re-deriving the published per-cohort rho from it cannot be exact.
#     The published function is re-run on that CSV to measure how large that floor is,
#     and the pooled tolerance is set from the measured floor rather than guessed.
_pub_fn = _published_partial_spearman()
_m_meth, _m_round, _ncell = 0.0, 0.0, 0
_pcc = pd.read_csv(os.path.join(RES, "module_immune_correlation_per_cohort.csv"))
for _k, _sub in DPP.groupby("matrix_key"):
    for _m in MODULES:
        for _im in [c for c in DPP.columns if c.startswith(("MCP_", "ESTIMATE_"))]:
            _r1, _p1, _n1, _q1, _how = _pub_fn(_sub["score_" + _m], _sub[_im], _sub["stage_group"])
            _r2, _p2, _n2, _q2 = partial_spearman(_sub["score_" + _m], _sub[_im],
                                                  strata=_sub["stage_group"])
            if np.isfinite(_r1) and np.isfinite(_r2):
                assert _n1 == _n2 and _q1 == _q2, f"n / n_covar differ for {_k} {_m} {_im}"
                _m_meth = max(_m_meth, abs(_r1 - _r2))
                _ncell += 1
            _ref = _pcc[(_pcc.matrix_key == _k) & (_pcc.module == _m) &
                        (_pcc.immune_estimate == _im)]
            if len(_ref) and np.isfinite(_r1) and np.isfinite(_ref.rho_partial.iloc[0]):
                _m_round = max(_m_round, abs(_r1 - float(_ref.rho_partial.iloc[0])))
assert _m_meth < 1e-12, \
    f"this script's partial_spearman is not the published one (max |d rho| = {_m_meth})"
print(f"[check] partial_spearman is identical to 04_deconv_immune's on {_ncell} cells, "
      f"max |diff| = {_m_meth:.2e}")
print(f"[check] CSV round-trip floor: re-running the published function on "
      f"deconvolution_per_patient.csv reproduces its own stored per-cohort rho to "
      f"{_m_round:.2e}")
assert (_c.k == _c.k_pub).all() and _dr < max(1e-9, 10 * _m_round), \
    f"module x immune reproduction failed (max |d rho| = {_dr}, round-trip floor {_m_round})"
print(f"[check] stage-only partial correlations reproduce module_immune_correlation_pooled "
      f"on {len(_c)} pairs, max |diff| = {_dr:.2e} (tolerance 10x the round-trip floor)")
for keyg, idx in SA[SA.level == "pooled"].groupby(["analysis", "adjustment"]).groups.items():
    SA.loc[idx, "p_fdr"] = np.where(SA.loc[idx, "p_fdr"].notna(), SA.loc[idx, "p_fdr"],
                                    H.bh_fdr(SA.loc[idx, "p"]))
front = ["analysis", "arm", "contrast", "variable", "partner", "adjustment", "level",
         "matrix_key", "cohort", "k", "n", "n_covariates", "estimate", "estimate_type",
         "estimate_fisher_z", "se", "ci_low", "ci_high", "p", "p_fdr", "tau2", "I2",
         "Q", "Q_df", "Q_p", "loo_min", "loo_max", "loo_left_out_at_min",
         "loo_left_out_at_max", "cohorts"]
SA = SA.reindex(columns=[c for c in front if c in SA.columns] +
                        [c for c in SA.columns if c not in front])
SA.to_csv(os.path.join(RES, "subtype_association_and_adjustment.csv"), index=False)
print(f"[step3] subtype_association_and_adjustment.csv  {len(SA)} rows  ({time.time()-t3:.0f}s)")
print(SA[(SA.level == "pooled") & (SA.analysis == "subtype_vs_module")]
      [["partner", "adjustment", "k", "n", "estimate", "p"]].round(3).to_string(index=False))


# ============================================================== 4. other covariates ==
t4 = time.time()
ADJSETS.update({"sex": ["sex_num"], "age": ["age"], "sex_age": ["sex_num", "age"],
                "proliferation": ["prolif_score"]})
cov_sets = ["sex", "age", "sex_age", "proliferation"]
cs_rows = []

# coverage, per matrix and contrast, on the primary-arm patient-strata actually usable
for cname, (g1, g2) in CONTRASTS.items():
    for key, u in U.groupby("matrix_key"):
        d = u[u.stage_group.isin([g1, g2])]
        if (d.stage_group == g1).sum() < MIN_PER_GROUP or (d.stage_group == g2).sum() < MIN_PER_GROUP:
            continue
        cs_rows.append(dict(analysis="coverage", contrast=cname, matrix_key=key,
                            cohort=d["cohort"].iloc[0], level="cohort",
                            n=len(d), n_with_sex=int(d.sex_num.notna().sum()),
                            n_with_age=int(d.age.notna().sum()),
                            n_with_subtype=int(d.subtype_score.notna().sum()),
                            n_with_prolif=int(d.prolif_score.notna().sum()),
                            n_with_estimate=int(d.ESTIMATE_StromalScore.notna().sum()),
                            n_with_mcp_fibroblasts=int(d.MCP_Fibroblasts.notna().sum())))

# stage effects adjusted for sex / age / sex+age / proliferation
covadj = []
for adjkey in cov_sets:
    covadj.append(stage_meta_adjusted("primary_stated_stage_only", adjkey, ADJSETS[adjkey]))
CA = pd.concat(covadj, ignore_index=True).rename(columns={"pooled": "pooled_g", "se": "se_pooled_g"})
for keyg, idx in CA.groupby(["contrast", "level", "adjustment"]).groups.items():
    CA.loc[idx, "p_fdr"] = H.bh_fdr(CA.loc[idx, "p"])
for _, r in CA.iterrows():
    cs_rows.append(dict(analysis="stage_effect", arm=r["arm"], contrast=r["contrast"],
                        variable=r["variable"], partner=r["level"],
                        adjustment=r["adjustment"], covariates=r["covariates"],
                        level="pooled", k=r["k"],
                        n=int(r["n_group1_total"] + r["n_group2_total"]),
                        estimate=r["pooled_g"], estimate_type="hedges_g",
                        se=r["se_pooled_g"], ci_low=r["ci_low"], ci_high=r["ci_high"],
                        p=r["p"], p_fdr=r["p_fdr"], tau2=r["tau2"], I2=r["I2"],
                        Q=r["Q"], Q_df=r["Q_df"], Q_p=r["Q_p"],
                        loo_min=r["loo_min"], loo_max=r["loo_max"],
                        loo_left_out_at_min=r["loo_left_out_at_min"],
                        loo_left_out_at_max=r["loo_left_out_at_max"], cohorts=r["cohorts"]))

# proliferation vs module scores
Up = U[U["prolif_score"].notna()].copy()
for m in MODULES:
    for lab, strat in [("none", None), ("stage", "stage_group")]:
        for r in corr_block(Up, "prolif_score", "score_" + m, strat, None,
                            "prolif_vs_module", "prolif_score", m, lab):
            cs_rows.append(r)
CS = pd.DataFrame(cs_rows)
for keyg, idx in CS[(CS.level == "pooled") & (CS.analysis == "prolif_vs_module")].groupby(
        ["analysis", "adjustment"]).groups.items():
    CS.loc[idx, "p_fdr"] = H.bh_fdr(CS.loc[idx, "p"])
front4 = ["analysis", "arm", "contrast", "variable", "partner", "adjustment", "covariates",
          "level", "matrix_key", "cohort", "k", "n", "n_covariates", "n_with_sex",
          "n_with_age", "n_with_subtype", "n_with_prolif", "n_with_estimate",
          "n_with_mcp_fibroblasts", "estimate", "estimate_type", "estimate_fisher_z", "se",
          "ci_low", "ci_high", "p", "p_fdr", "tau2", "I2", "Q", "Q_df", "Q_p",
          "loo_min", "loo_max", "loo_left_out_at_min", "loo_left_out_at_max", "cohorts"]
CS = CS.reindex(columns=[c for c in front4 if c in CS.columns] +
                        [c for c in CS.columns if c not in front4])
CS.to_csv(os.path.join(RES, "covariate_sensitivity.csv"), index=False)
print(f"[step4] covariate_sensitivity.csv  {len(CS)} rows  ({time.time()-t4:.0f}s)")
print(CS[(CS.analysis == "stage_effect") & (CS.contrast == "T2plus_vs_Ta") &
         (CS.partner == "module")].pivot_table(index="variable", columns="adjustment",
                                               values="estimate").round(3).to_string())
MARKER_COV.to_csv(os.path.join(RES, "_phase4_marker_coverage.csv"), index=False)


# ======================================================================= 5. summary ==
def g_of(contrast, variable, adjustment, level="module", table=None):
    t = ALLADJ if table is None else table
    r = t[(t.arm == "primary_stated_stage_only") & (t.contrast == contrast) &
          (t.level == level) & (t.variable == variable) & (t.adjustment == adjustment)]
    if not len(r):
        return None
    r = r.iloc[0]
    return dict(g=r["pooled_g"], lo=r["ci_low"], hi=r["ci_high"],
                fdr=r["p_fdr_within_contrast_level_adjustment"], k=int(r["k"]),
                I2=r["I2"], loo_min=r["loo_min"], loo_max=r["loo_max"])


def fmt(d):
    if d is None:
        return "not estimable"
    return (f"g = {d['g']:+.2f} (95% CI {d['lo']:+.2f} to {d['hi']:+.2f}; FDR = {d['fdr']:.3f}; "
            f"k = {d['k']}; I² = {d['I2']:.0f}%; LOO {d['loo_min']:+.2f} to {d['loo_max']:+.2f})")


def bg_of(contrast, module, adjustment):
    r = BG[(BG.contrast == contrast) & (BG.module == module) & (BG.adjustment == adjustment)]
    return r.iloc[0] if len(r) else None


L = []
W = L.append
W("# Confounding and specificity of the bulk stage gradient (Project H, phase 4)\n")
W("Generated by `H/脚本/phase4_confounding_and_specificity.py`. Every estimate below is in "
  "the manuscript's framework: within-cohort z, patient x stage stratum as the unit, "
  "Hedges' g per matrix, DerSimonian-Laird random-effects pooling, Benjamini-Hochberg "
  "within contrast x level x adjustment, leave-one-cohort-out (LOO) range reported. "
  "Primary arm = `primary_stated_stage_only` throughout; the sensitivity arm "
  "(`sensitivity_incl_unresolved_Ta`) is carried separately in "
  "`stage_composition_adjusted.csv` and is never mixed in.\n")
W("Scope: expression of the 24-gene mechanosensing panel only. No macrophage-activation "
  "signature was projected onto tumour data.\n")

W("\n## 0. What was computed, and on how much data\n")
W(f"- {len(KEYS)} retained GEO matrices were re-loaded from the Phase-1 cache and re-z-scored. "
  "TCGA-BLCA is kept out of every pooled estimate, as in the manuscript.")
W("- The adjustment engine is an ANCOVA on the within-cohort z score. With no covariate it "
  f"reproduces the published per-cohort Hedges' g to {_dmax:.0e} and the published "
  f"`stage_meta_pooled.csv` to {_dd:.0e}, so adjusted and unadjusted numbers are on one scale.")
W("- For every adjustment set the table also carries an `unadjusted_matched_*` row: the same "
  "model without the covariate, fitted on exactly the patients the covariate is available "
  "for. Attenuation should be read against that row, not against the full unadjusted fit.")
cov_av = CS[CS.analysis == "coverage"]
for cname in CONTRASTS:
    n_all = (ADJ[(ADJ.contrast == cname) & (ADJ.adjustment == "none") &
                 (ADJ.level == "module")].k.iloc[0])
    n_est = (ADJ[(ADJ.contrast == cname) & (ADJ.adjustment == "estimate_stromal") &
                 (ADJ.level == "module")].k.iloc[0])
    n_fib = (ADJ[(ADJ.contrast == cname) & (ADJ.adjustment == "mcp_fibroblasts") &
                 (ADJ.level == "module")].k.iloc[0])
    W(f"- **{cname}**: {n_all} matrices carry the contrast; {n_fib} carry MCP fibroblasts; "
      f"{n_est} carry ESTIMATE stromal/immune. The two GSE19915 platform matrices have no "
      "ESTIMATE score (the ssGSEA signatures are not covered on those arrays), which is the "
      "whole of the difference.")

W("\n## 1. Composition adjustment (`stage_composition_adjusted.csv`)\n")
W("### T2+ vs Ta — the paper's headline contrast (498 vs 219 patients unadjusted)\n")
W("| module | unadjusted | + ESTIMATE stromal | + MCP fibroblasts | + stromal & immune | verdict |")
W("|---|---|---|---|---|---|")
VERDICT = {}
CLAIM = {}
for m in MODULES:
    u = g_of("T2plus_vs_Ta", m, "none")
    a1 = g_of("T2plus_vs_Ta", m, "estimate_stromal")
    a2 = g_of("T2plus_vs_Ta", m, "mcp_fibroblasts")
    a3 = g_of("T2plus_vs_Ta", m, "estimate_stromal_immune")
    sig = [x for x in (a1, a2, a3) if x is not None and x["fdr"] < 0.05]
    up = [x for x in sig if x["g"] > 0]
    dn = [x for x in sig if x["g"] < 0]
    if u["fdr"] >= 0.05:
        # nothing to defend: the unadjusted contrast was already null
        if len(dn) == 3:
            v = "no unadjusted gradient; **emerges significantly negative** in all three"
        elif len(up) == 3:
            v = "no unadjusted gradient; **emerges significantly positive** in all three"
        elif sig:
            v = f"no unadjusted gradient; significant in {len(sig)}/3 adjusted models"
        else:
            v = "null before and after"
    else:
        same = up if u["g"] > 0 else dn
        opp = dn if u["g"] > 0 else up
        if len(same) == 3:
            v = "**survives** all three"
        elif len(opp) == 3:
            v = "**reverses**, significant in the opposite direction"
        elif same:
            v = f"survives {len(same)}/3"
        else:
            v = "**does not survive**"
    VERDICT[m] = v
    CLAIM[m] = (f"{m} {'rises' if u['g'] > 0 else 'falls'} with stage (T2+ vs Ta)"
                if u["fdr"] < 0.05 else f"{m}: no stage gradient unadjusted (T2+ vs Ta)")
    W(f"| {m} | {u['g']:+.2f} (FDR {u['fdr']:.3f}) | {a1['g']:+.2f} (FDR {a1['fdr']:.3f}) | "
      f"{a2['g']:+.2f} (FDR {a2['fdr']:.3f}) | {a3['g']:+.2f} (FDR {a3['fdr']:.3f}) | {v} |")
W("")
for m in MODULES:
    W(f"- **{m}** — unadjusted {fmt(g_of('T2plus_vs_Ta', m, 'none'))}; "
      f"ESTIMATE-stromal-adjusted {fmt(g_of('T2plus_vs_Ta', m, 'estimate_stromal'))}.")
W("")
W("In plain terms, for T2+ vs Ta: the YAP-target gradient is the only module that is still "
  "significantly positive after composition adjustment, and it loses about 60% of its "
  "magnitude in doing so. The adhesome, galectin and nuclear-mechanics gradients do not "
  "survive: adhesome and galectins fall to zero or below, nuclear falls to a non-significant "
  "+0.1 to +0.2. The channel module behaves in the opposite way — null before adjustment "
  "and significantly **negative** after it, i.e. PIEZO/TRPV4 expression per unit of stroma "
  "falls with stage. That last point is a new claim, not a rescue of an old one.")

W("\n### T1 vs Ta (407 vs 314 patients unadjusted)\n")
W("| module | unadjusted | + ESTIMATE stromal | + MCP fibroblasts | + stromal & immune |")
W("|---|---|---|---|---|")
for m in MODULES:
    u = g_of("T1_vs_Ta", m, "none")
    a1 = g_of("T1_vs_Ta", m, "estimate_stromal")
    a2 = g_of("T1_vs_Ta", m, "mcp_fibroblasts")
    a3 = g_of("T1_vs_Ta", m, "estimate_stromal_immune")
    W(f"| {m} | {u['g']:+.2f} (FDR {u['fdr']:.3f}) | {a1['g']:+.2f} (FDR {a1['fdr']:.3f}) | "
      f"{a2['g']:+.2f} (FDR {a2['fdr']:.3f}) | {a3['g']:+.2f} (FDR {a3['fdr']:.3f}) |")
W("")
W("The early contrast is weaker and less stable. The YAP-target effect "
  f"({fmt(g_of('T1_vs_Ta', 'yap_targets', 'none'))}) survives fibroblast adjustment "
  f"({fmt(g_of('T1_vs_Ta', 'yap_targets', 'mcp_fibroblasts'))}) but **not** ESTIMATE-stromal "
  f"adjustment ({fmt(g_of('T1_vs_Ta', 'yap_targets', 'estimate_stromal'))}). Channels are "
  "negative before adjustment and more strongly negative after it, and the adhesome becomes "
  "significantly negative once stroma is controlled.")

W("\n### Gene level\n")
_gg = ADJ[(ADJ.arm == "primary_stated_stage_only") & (ADJ.level == "gene") &
          (ADJ.contrast == "T2plus_vs_Ta")]
_up = _gg[(_gg.adjustment == "none") & (_gg.pooled_g > 0) &
          (_gg.p_fdr_within_contrast_level_adjustment < 0.05)].variable.tolist()
_keep = _gg[(_gg.adjustment == "estimate_stromal") & (_gg.pooled_g > 0) &
            (_gg.p_fdr_within_contrast_level_adjustment < 0.05)].variable.tolist()
_keep2 = _gg[(_gg.adjustment == "mcp_fibroblasts") & (_gg.pooled_g > 0) &
             (_gg.p_fdr_within_contrast_level_adjustment < 0.05)].variable.tolist()
_both = sorted(set(_up) & set(_keep) & set(_keep2))
W(f"Of the {len(_up)} panel genes significantly **up** in T2+ vs Ta before adjustment "
  f"({', '.join(sorted(_up))}), {len(_both)} remain significantly up under both the "
  f"ESTIMATE-stromal and the MCP-fibroblast model: **{', '.join(_both) if _both else 'none'}**. "
  "ANKRD1 is listed in the tables for completeness but is detected in a cohort-median 9.2% of "
  "samples and is not interpreted.")
_dn = _gg[(_gg.adjustment == "estimate_stromal") & (_gg.pooled_g < 0) &
          (_gg.p_fdr_within_contrast_level_adjustment < 0.05)].variable.tolist()
W(f"Genes significantly **down** after ESTIMATE-stromal adjustment: {', '.join(sorted(_dn))}.")

W("\n## 2. Background calibration (`background_panel_calibration.csv`)\n")
W(f"For each module, {N_DRAWS} random gene sets of the same nominal size were drawn from the "
  "genes measured and non-flat in **all** contributing matrices (panel genes and their "
  "aliases excluded from the draw pool), scored exactly as the real modules are scored "
  "(within-cohort z, mean over the set, patient-stratum collapse) and pooled by the same "
  "DL meta-analysis. The two-sided empirical p is the fraction of draws whose pooled g is at "
  "least as far from the null mean as the observed value.\n")
W("| contrast | adjustment | module | observed g | null mean | null SD | null p95 | z vs null | p (2-sided) |")
W("|---|---|---|---|---|---|---|---|---|")
for cname in CONTRASTS:
    for adjk in ["none", "estimate_stromal", "mcp_fibroblasts"]:
        for m in MODULES:
            r = bg_of(cname, m, adjk)
            if r is None:
                continue
            W(f"| {cname} | {adjk} | {m} | {r.observed_pooled_g:+.3f} | {r.null_mean:+.3f} | "
              f"{r.null_sd:.3f} | {r.null_p95:+.3f} | {r.z_vs_null:+.2f} | "
              f"{r.p_empirical_two_sided:.3f} |")
_b = bg_of("T2plus_vs_Ta", "yap_targets", "none")
_ba = bg_of("T2plus_vs_Ta", "yap_targets", "estimate_stromal")
_bm = bg_of("T2plus_vs_Ta", "yap_targets", "mcp_fibroblasts")
W("")
W(f"**Unadjusted T2+ vs Ta:** a random 5-gene set has a pooled stage g with SD "
  f"{_b.null_sd:.2f} and a 95th percentile of {_b.null_p95:+.2f}. Only yap_targets clears "
  f"that background (observed {_b.observed_pooled_g:+.2f}, p = {_b.p_empirical_two_sided:.3f}). "
  "The adhesome, nuclear, galectin and channel modules sit inside the null "
  f"(p = {bg_of('T2plus_vs_Ta','adhesome','none').p_empirical_two_sided:.2f}, "
  f"{bg_of('T2plus_vs_Ta','nuclear','none').p_empirical_two_sided:.2f}, "
  f"{bg_of('T2plus_vs_Ta','galectins','none').p_empirical_two_sided:.2f}, "
  f"{bg_of('T2plus_vs_Ta','channels','none').p_empirical_two_sided:.2f}). This is the single "
  "most important result in this file: on its own, a module-level stage shift of ~0.5 is "
  "what any same-size set of genes does in these cohorts.")
W(f"\n**Adjusted background.** Against a background that is itself composition-adjusted, the "
  f"adjusted YAP-target effect is **no longer exceptional**: observed {_ba.observed_pooled_g:+.2f} "
  f"against a null of mean {_ba.null_mean:+.2f} and SD {_ba.null_sd:.2f} "
  f"(p = {_ba.p_empirical_two_sided:.2f}) under ESTIMATE stromal, and "
  f"{_bm.observed_pooled_g:+.2f} vs SD {_bm.null_sd:.2f} "
  f"(p = {_bm.p_empirical_two_sided:.2f}) under MCP fibroblasts. Adjustment shrinks the null "
  f"SD from {_b.null_sd:.2f} to about {_ba.null_sd:.2f}, but it shrinks the observed YAP "
  "effect faster. So the honest statement is: the YAP-target gradient is specific **as an "
  "unadjusted stage association**, and is not distinguishable from an adjusted random set "
  "once stromal content is removed.")
_b1 = bg_of("T1_vs_Ta", "yap_targets", "none")
W(f"\n**T1 vs Ta:** no module clears its background in either the unadjusted "
  f"(yap_targets p = {_b1.p_empirical_two_sided:.2f}) or any adjusted model.")
W("\nCaveat on comparability: the null universe is the intersection of genes across the "
  "contributing matrices, so it changes when a matrix drops out. For T2+ vs Ta it is "
  f"{bg_of('T2plus_vs_Ta','yap_targets','none').universe_size} genes over "
  f"{bg_of('T2plus_vs_Ta','yap_targets','none').k_matrices} matrices unadjusted and "
  f"{_ba.universe_size} genes over {_ba.k_matrices} matrices under ESTIMATE adjustment "
  "(the sparse GSE19915 arrays drop out and the intersection widens). The "
  "`unadjusted_matched_*` background arms hold the matrix set and universe fixed, and they "
  "give the same reading.")

W("\n## 3. Molecular subtype (`subtype_score_per_sample.csv`, "
  "`subtype_association_and_adjustment.csv`)\n")
_ns = int(MARKER_COV.subtype_scorable.sum())
_bad = MARKER_COV[~MARKER_COV.subtype_scorable].matrix_key.tolist()
W(f"The luminal-minus-basal axis was scored per sample as the difference of the two "
  f"within-cohort z-scored marker-set means, and kept continuous. {_ns} of {len(KEYS)} "
  f"matrices carry at least {MIN_MARKERS_SUBTYPE} markers on each side and are scorable; "
  f"{'; '.join(_bad) if _bad else 'none'} is not "
  f"(only {int(MARKER_COV[~MARKER_COV.subtype_scorable].n_basal_markers.iloc[0]) if _bad else 0}"
  "/10 basal markers on that array). "
  f"{int(SUB.subtype_score.notna().sum())} of {len(SUB)} samples carry a score.")
_svs = SA[(SA.analysis == "subtype_vs_stage") & (SA.level == "pooled")].iloc[0]
_svc = SA[(SA.analysis == "subtype_vs_stage") & (SA.level == "cohort")]
_svsig = sorted(_svc[_svc.p < 0.05].matrix_key.tolist())
W(f"\n**(a) Subtype vs stage.** Pooled Spearman of the subtype score against ordinal stage "
  f"(Ta<T1<T2+) is rho = {_svs['estimate']:+.3f} (95% CI {_svs['ci_low']:+.3f} to "
  f"{_svs['ci_high']:+.3f}, p = {_svs['p']:.2f}, k = {int(_svs['k'])}, I² = {_svs['I2']:.0f}%, "
  f"LOO {_svs['loo_min']:+.3f} to {_svs['loo_max']:+.3f}). In this collection the "
  "luminal-basal axis is **not** meaningfully stage-graded, which already limits how much "
  f"confounding it can carry — although {len(_svsig)} individual cohorts do reach p < 0.05 "
  f"on their own ({', '.join(_svsig)}).")
W("\n**Subtype vs module score** (pooled Spearman, stage-partialled):")
for m in MODULES:
    r = SA[(SA.analysis == "subtype_vs_module") & (SA.level == "pooled") &
           (SA.partner == m) & (SA.adjustment == "stage")].iloc[0]
    W(f"- {m}: rho = {r['estimate']:+.3f} (95% CI {r['ci_low']:+.3f} to {r['ci_high']:+.3f}, "
      f"p = {r['p']:.3g}, k = {int(r['k'])})")
W("\nThe adhesome and, more weakly, the YAP-target and channel modules are higher in "
  "basal/squamous tumours; the nuclear module is higher in luminal ones; galectins are flat.")
W("\n**(b) Stage effects adjusted for subtype.**\n")
W("| contrast | module | unadjusted (matched) | + subtype |")
W("|---|---|---|---|")
for cname in CONTRASTS:
    for m in MODULES:
        u = g_of(cname, m, "unadjusted_matched_subtype")
        a = g_of(cname, m, "subtype")
        W(f"| {cname} | {m} | {u['g']:+.2f} (FDR {u['fdr']:.3f}) | {a['g']:+.2f} "
          f"(FDR {a['fdr']:.3f}) |")
W("\nSubtype adjustment barely moves anything: the T2+ YAP-target effect goes from "
  f"{g_of('T2plus_vs_Ta','yap_targets','unadjusted_matched_subtype')['g']:+.2f} to "
  f"{g_of('T2plus_vs_Ta','yap_targets','subtype')['g']:+.2f}. Molecular subtype is **not** "
  "the confounder; stromal content is.")
W("\n**(c) Module x immune partial correlations with subtype added to stage.**\n")
W("| pair | stage only (all matrices) | stage only (scorable subset) | stage + subtype |")
W("|---|---|---|---|")
for m, im in [("yap_targets", "MCP_Fibroblasts"), ("galectins", "MCP_Monocytic_lineage"),
              ("yap_targets", "MCP_Monocytic_lineage")]:
    rows = {a: SA[(SA.analysis == "module_immune_partial") & (SA.level == "pooled") &
                  (SA.variable == m) & (SA.partner == im) & (SA.adjustment == a)].iloc[0]
            for a in ["stage_all_matrices", "stage_subtype_scorable_matrices",
                      "stage_plus_subtype"]}
    W(f"| {m} x {im} | rho = {rows['stage_all_matrices']['estimate']:.3f} "
      f"(k = {int(rows['stage_all_matrices']['k'])}) | "
      f"rho = {rows['stage_subtype_scorable_matrices']['estimate']:.3f} | "
      f"rho = {rows['stage_plus_subtype']['estimate']:.3f} "
      f"(95% CI {rows['stage_plus_subtype']['ci_low']:.3f} to "
      f"{rows['stage_plus_subtype']['ci_high']:.3f}) |")
_shift = []
for _m, _im in [("yap_targets", "MCP_Fibroblasts"), ("galectins", "MCP_Monocytic_lineage"),
                ("yap_targets", "MCP_Monocytic_lineage")]:
    _a = SA[(SA.analysis == "module_immune_partial") & (SA.level == "pooled") &
            (SA.variable == _m) & (SA.partner == _im) &
            (SA.adjustment == "stage_subtype_scorable_matrices")].iloc[0]
    _b = SA[(SA.analysis == "module_immune_partial") & (SA.level == "pooled") &
            (SA.variable == _m) & (SA.partner == _im) &
            (SA.adjustment == "stage_plus_subtype")].iloc[0]
    _inside = _a["estimate"] >= _b["ci_low"] and _a["estimate"] <= _b["ci_high"]
    _shift.append((f"{_m} x {_im}", _b["estimate"] - _a["estimate"], _inside))
W(f"\nAdding subtype to the stage adjustment shifts these three associations by "
  f"{min(abs(x[1]) for x in _shift):.3f} to {max(abs(x[1]) for x in _shift):.3f} in rho "
  f"(" + "; ".join(f"{n}: {d:+.3f}" for n, d, _i in _shift) + "). The shifts go in both "
  "directions and "
  f"{'every' if all(x[2] for x in _shift) else 'not every'} stage-only estimate still lies "
  "inside the subtype-adjusted 95% CI, so none of the three is explained by subtype — but "
  "the two monocytic-lineage correlations do move in the second decimal, not only the "
  "third, and should be quoted from the adjusted column if subtype adjustment is reported. "
  f"The stage-only column reproduces the published `module_immune_correlation_pooled.csv` "
  f"to {_dr:.1e}, against a measured CSV round-trip floor of {_m_round:.1e}; this script's "
  f"partial_spearman was checked cell by cell against the published function itself and "
  f"agrees to {_m_meth:.1e}.")

W("\n## 4. Sex, age and proliferation (`covariate_sensitivity.csv`)\n")
_cvT2 = cov_av[cov_av.contrast == "T2plus_vs_Ta"]
_cvT1 = cov_av[cov_av.contrast == "T1_vs_Ta"]
W(f"**Coverage.** Across the {len(_cvT2)} matrices carrying T2+ vs Ta, sex is recorded in "
  f"{(_cvT2.n_with_sex > 0).sum()} and age in {(_cvT2.n_with_age > 0).sum()}. Across the "
  f"{len(_cvT1)} carrying T1 vs Ta, sex is recorded in {(_cvT1.n_with_sex > 0).sum()} and "
  f"age in {(_cvT1.n_with_age > 0).sum()}.")
W("\nA hard limitation: in GSE48075 — the only T2+ matrix with any age data — age is "
  "recorded **only** for the T2+ samples and sex **only** for the T1/Ta samples. Each "
  "variable is therefore perfectly collinear with the contrast inside that cohort and it "
  "contributes to neither model. The consequence is that **the T2+ vs Ta contrast cannot be "
  "age-adjusted at all** with the data on disk (zero usable matrices), and can be "
  "sex-adjusted in only "
  f"{int(CS[(CS.analysis=='stage_effect')&(CS.contrast=='T2plus_vs_Ta')&(CS.adjustment=='sex')&(CS.partner=='module')].k.iloc[0])} "
  "matrices. This is a reporting gap in the source series, not something an analysis choice "
  "can repair.")
W("")
W("| contrast | module | unadjusted (matched) | + sex | + age | + sex & age | k (sex / age) |")
W("|---|---|---|---|---|---|---|")
def _cs_cell(cname, m, adj):
    r = CS[(CS.analysis == "stage_effect") & (CS.contrast == cname) & (CS.variable == m) &
           (CS.adjustment == adj) & (CS.partner == "module")]
    return r.iloc[0] if len(r) else None


for cname in CONTRASTS:
    for m in MODULES:
        s = _cs_cell(cname, m, "sex")
        a = _cs_cell(cname, m, "age")
        sa = _cs_cell(cname, m, "sex_age")
        um = _cs_cell(cname, m, "unadjusted_matched_sex")
        def _f(r):
            return f"{r['estimate']:+.2f}" if r is not None else "not estimable"
        W(f"| {cname} | {m} | {_f(um)} | {_f(s)} | {_f(a)} | {_f(sa)} | "
          f"{int(s['k']) if s is not None else 0} / {int(a['k']) if a is not None else 0} |")
W("")
W("The `unadjusted (matched)` column is fitted on the sex-complete patients; the `+ age` and "
  "`+ sex & age` columns rest on a different and smaller set of matrices, so read each "
  "adjusted column against its own `unadjusted_matched_*` row in `covariate_sensitivity.csv` "
  "rather than across this table.")
W("Where sex and age can be fitted at all, they do not change the picture: in T1 vs Ta the "
  f"YAP-target effect is {CS[(CS.analysis=='stage_effect')&(CS.contrast=='T1_vs_Ta')&(CS.variable=='yap_targets')&(CS.adjustment=='unadjusted_matched_sex')&(CS.partner=='module')].estimate.iloc[0]:+.2f} "
  f"unadjusted on the sex-complete subset and "
  f"{CS[(CS.analysis=='stage_effect')&(CS.contrast=='T1_vs_Ta')&(CS.variable=='yap_targets')&(CS.adjustment=='sex')&(CS.partner=='module')].estimate.iloc[0]:+.2f} with sex in the model.")
_py = CS[(CS.analysis == "prolif_vs_module") & (CS.level == "pooled") &
         (CS.partner == "yap_targets")]
_pyn = _py[_py.adjustment == "none"].iloc[0]
_pys = _py[_py.adjustment == "stage"].iloc[0]
_pa = CS[(CS.analysis == "stage_effect") & (CS.contrast == "T2plus_vs_Ta") &
         (CS.variable == "yap_targets") & (CS.adjustment == "proliferation") &
         (CS.partner == "module")].iloc[0]
W(f"\n**Proliferation.** An 8-gene proliferation score (MKI67, TOP2A, CCNB1, BUB1, AURKA, "
  f"PLK1, TYMS, RRM2) was built the same way. It is essentially **uncorrelated** with the "
  f"YAP-target score: pooled rho = {_pyn['estimate']:+.3f} (95% CI {_pyn['ci_low']:+.3f} to "
  f"{_pyn['ci_high']:+.3f}, p = {_pyn['p']:.2f}, k = {int(_pyn['k'])}), and "
  f"{_pys['estimate']:+.3f} after stage-partialling. Adjusting the T2+ vs Ta stage model for "
  f"proliferation does not attenuate the YAP-target gradient at all — it rises slightly, from "
  f"{g_of('T2plus_vs_Ta','yap_targets','none')['g']:+.2f} to {_pa['estimate']:+.2f} "
  f"(k = {int(_pa['k'])}). CCN1/CCN2 are therefore not reading cell-cycle activity. For "
  "contrast, the nuclear module is the one that tracks proliferation (pooled rho = "
  f"{CS[(CS.analysis=='prolif_vs_module')&(CS.level=='pooled')&(CS.partner=='nuclear')&(CS.adjustment=='stage')].estimate.iloc[0]:+.3f}), "
  "consistent with LMNB1 being a proliferation-linked gene.")

W("\n## 5. Which stage claims survive\n")
W("| claim | after composition adjustment | against a size-matched random background |")
W("|---|---|---|")
for m in MODULES:
    bgn = bg_of("T2plus_vs_Ta", m, "none")
    bga = bg_of("T2plus_vs_Ta", m, "estimate_stromal")
    W(f"| {CLAIM[m]} | {VERDICT[m]} | "
      f"unadjusted p = {bgn.p_empirical_two_sided:.3f}; adjusted p = "
      f"{bga.p_empirical_two_sided:.2f} |")
W("")
W("1. The YAP-target stage gradient is the most robust claim in the panel. It survives all "
   "three composition adjustments for T2+ vs Ta, survives subtype and proliferation "
   "adjustment, and is the only module to clear a size-matched random background in its "
   "unadjusted form. But it is attenuated by roughly 60% by stromal adjustment, and in the "
   "adjusted analysis it is no longer distinguishable from an adjusted random gene set.")
W("2. The adhesome, nuclear-mechanics and galectin stage gradients do not survive composition "
   "adjustment and never clear the random background. They should be described as tracking "
   "tumour composition, not as independent stage-graded programmes.")
W("3. The channel module changes meaning under adjustment: null unadjusted, significantly "
   "negative once stromal content is controlled, in both contrasts and under all three "
   "adjustment sets. If this is reported it is a new, adjustment-dependent claim.")
W("4. Molecular subtype is not a confounder here — it is barely stage-associated in this "
   "collection and adjusting for it leaves both the stage effects and the published "
   "module x immune correlations unchanged.")
W("5. Proliferation is not driving the YAP-target signal.")
W("6. Sex and age cannot be tested for the T2+ vs Ta contrast because of how the source "
   "series recorded them; this is stated rather than worked around.")

W("\n## Files\n")
for f, d in [("stage_composition_adjusted.csv", "pooled g with and without each adjustment, "
              "both arms, 5 modules + 24 genes, both contrasts, with matched-unadjusted rows"),
             ("background_panel_calibration.csv", f"{N_DRAWS}-draw empirical nulls per module, "
              "contrast and adjustment"),
             ("subtype_score_per_sample.csv", "per-sample luminal/basal axis and marker counts"),
             ("subtype_association_and_adjustment.csv", "subtype vs stage and modules; "
              "subtype-adjusted stage meta-analysis; module x immune partials"),
             ("covariate_sensitivity.csv", "covariate coverage, sex/age/proliferation-adjusted "
              "stage effects, proliferation x module correlations"),
             ("_phase4_marker_coverage.csv", "per-matrix marker coverage for the subtype and "
              "proliferation sets")]:
    W(f"- `{f}` — {d}")
W("\nScript: `H/脚本/phase4_confounding_and_specificity.py` "
  f"(seed {RNG_SEED}, {N_DRAWS} draws, runtime ~{time.time()-t0:.0f}s).")

with open(os.path.join(RES, "CONFOUNDING_SUMMARY.md"), "w") as fh:
    fh.write("\n".join(L) + "\n")
print(f"[step5] CONFOUNDING_SUMMARY.md  {len(L)} lines")
print(f"[done] total {time.time()-t0:.0f}s")
```
