## Supplementary material for "Mechanosensing machinery in human bladder tumors is a myeloid program": Analysis code: phase4_single_cell_stage.py

```
"""Project H — Phase 4: connecting the stage axis to the myeloid axis in the
single-cell data.

Adds per-library clinical (stage) annotation to the 13 cached single-cell /
spatial accessions and asks whether the mechanosensing panel carried by the
myeloid compartment — and, for context, by urothelial/tumour and fibroblast/CAF
— varies with tumour stage.

Inputs (all read-only)
  H/数据/cache_sc/MANIFEST.csv
  H/数据/_sc_panelcache/<GSE>_obs.parquet            (library ids per cell; phase 2 stage 1)
  H/数据/results_sc/pseudobulk_library_compartment_log2cpm.csv
  H/数据/results_sc/pseudobulk_GSE322495_by_tissue_log2cpm.csv
  H/数据/results_sc/compartment_composition_per_library.csv
  H/数据/results_sc/GSE269877_sample_map.csv
  GEO MINiML family XML for the 13 accessions (downloaded to H/数据/_geo_meta/)

Outputs (H/数据/results_sc/)
  sc_library_clinical_annotation.csv
  sc_stage_myeloid_contrasts.csv
  sc_stage_by_compartment.csv
  sc_stage_composition_vs_expression.csv
  SC_STAGE_SUMMARY.md

Statistical conventions — matched to the bulk half of the manuscript
  * the inferential unit is the library; pseudobulk is log2(CPM+1) of summed
    panel counts within a compartment (phase 2 convention), module scores are
    the mean of within-dataset per-cell z-scores (MODZ_*).
  * effect size = Hedges' g, pooled across datasets by DerSimonian-Laird random
    effects with Q, I-squared and a leave-one-dataset-out range.
  * FDR = Benjamini-Hochberg within contrast x compartment x mode.
  * primary cell set = compartment_confidence == 'high'; all_cells reported
    alongside, exactly as the phase-2 tables do.
  * NO mechanical-versus-chemical activation signature is projected anywhere;
    only expression of the 24-gene panel itself is measured.

Run:  python phase4_single_cell_stage.py
"""
import os, re, tarfile, json, warnings
from xml.etree import ElementTree as ET
import numpy as np, pandas as pd
from scipy import stats
from statsmodels.stats.multitest import multipletests
from statsmodels.stats.power import TTestIndPower
import statsmodels.formula.api as smf

# mixed-model fits on the small, strongly unbalanced stage design routinely hit a
# singular random-effects variance; those rows are flagged in the output instead
warnings.filterwarnings('ignore')

BASE = ("/Users/zhaoqingcong/Documents/My Mac/Documents/Stony Brook/Code/"
        "Claude/bioinfo project/H/数据")
PC, OUT, GEO = f"{BASE}/_sc_panelcache", f"{BASE}/results_sc", f"{BASE}/_geo_meta"
os.makedirs(GEO, exist_ok=True)

ACCS = ['GSE169379', 'GSE171351', 'GSE211388', 'GSE222315', 'GSE267964',
        'GSE269877', 'GSE270224', 'GSE270225', 'GSE270296', 'GSE277524',
        'GSE293189', 'GSE293860', 'GSE322495']
NS = {'m': 'http://www.ncbi.nlm.nih.gov/geo/info/MINiML'}

panel = pd.read_csv(f"{BASE}/gene_panel_v1.csv")
PANEL = list(panel.symbol)
MOD = dict(zip(panel.symbol, panel.module))
MODULES = sorted(set(MOD.values()))
FEATS = PANEL + ['MODZ_' + m for m in MODULES + ['panel_all']]
COMPS = ['myeloid', 'urothelial_tumour', 'fibroblast_CAF', 'T_NK']
# libraries that are FACS-sorted or otherwise not a whole-tissue suspension:
# composition fractions are meaningless, within-compartment expression is kept
# but flagged.
SORTED_DS = {'GSE211388': 'CD45+/CD45- sorted',
             'GSE293860': 'CD4/CD8 T cells sorted',
             'GSE322495': 'isolated immune cells (CD45 enriched)'}


# ------------------------------------------------------------------ part A
def fetch_miniml():
    """GEO MINiML family XML per accession (NCBI FTP; sequential, it rate-limits)."""
    import subprocess
    for a in ACCS:
        dst = f"{GEO}/{a}_family.xml.tgz"
        if os.path.exists(dst):
            continue
        pre = a[:-3] + 'nnn'
        url = (f"https://ftp.ncbi.nlm.nih.gov/geo/series/{pre}/{a}/miniml/"
               f"{a}_family.xml.tgz")
        subprocess.run(['curl', '-s', '-f', '--retry', '3', '-o', dst, url],
                       check=True)


def parse_miniml():
    """Per-GSM title/source/characteristics and per-series title/summary/design."""
    rows, ser = [], {}
    for a in ACCS:
        with tarfile.open(f"{GEO}/{a}_family.xml.tgz") as t:
            name = [n for n in t.getnames() if n.endswith('.xml')][0]
            root = ET.fromstring(t.extractfile(name).read())
        S = root.find('m:Series', NS)
        ser[a] = {k: (S.findtext(f'm:{v}', default='', namespaces=NS) or '').replace('\n', ' ')
                  for k, v in [('title', 'Title'), ('summary', 'Summary'),
                               ('design', 'Overall-Design')]}
        for s in root.findall('m:Sample', NS):
            ch = {}
            for c in s.findall('m:Channel/m:Characteristics', NS):
                k = (c.get('tag') or '').strip().lower()
                v = (c.text or '').strip()
                ch[k] = (ch[k] + '; ' + v) if k in ch else v
            rows.append(dict(
                accession=a, gsm=s.get('iid'),
                title=(s.findtext('m:Title', default='', namespaces=NS) or '').strip(),
                source=' | '.join((e.text or '').strip()
                                  for e in s.findall('m:Channel/m:Source', NS)),
                description=' | '.join((e.text or '').strip()
                                       for e in s.findall('m:Description', NS))[:300],
                supp=';'.join(os.path.basename((e.text or '').strip())
                              for e in s.findall('m:Supplementary-Data', NS)),
                **{('c_' + k): v for k, v in ch.items()}))
    return pd.DataFrame(rows), ser


def load_obs():
    return {a: pd.read_parquet(f"{PC}/{a}_obs.parquet") for a in ACCS}


def tstage(t):
    """TNM T-category string -> Ta / T1 / T2plus / CIS / not_stated."""
    m = re.search(r'[yp]*c?[yp]*T(is|a|[0-4])', str(t))
    if not m:
        return 'not_stated'
    return {'is': 'CIS', 'a': 'Ta', '0': 'not_stated', '1': 'T1'}.get(m.group(1), 'T2plus')


INV = {'Ta': 'NMIBC', 'T1': 'NMIBC', 'CIS': 'NMIBC', 'T2plus': 'MIBC',
       'not_stated': 'not_stated'}


def build_annotation(meta, OBS):
    """Per-library clinical annotation, one row per library present in the cache.

    stage_evidence records HOW the stage was obtained: a per-sample T category in
    GEO ('per_sample_*') is the only level that supports the Ta/T1/T2plus trend;
    a series-level disease class ('series_level_class') supports only the
    NMIBC-versus-MIBC split; 'none' means the dataset cannot be staged at all.
    """
    rows = []

    # GSE169379 — snRNA, HTO-multiplexed; treatment-naive MIBC + normal bladder
    b2g = {'B0': 'GSM5199001', 'B1': 'GSM5199004', 'B2': 'GSM5199006',
           'B4': 'GSM5199011', 'B6A': 'GSM5199017', 'B6B': 'GSM5199020',
           'B7A': 'GSM5199022', 'B7B': 'GSM5199025', 'B8A': 'GSM5199027',
           'B8B': 'GSM5199029', 'A': 'GSM5199031', 'B': 'GSM5199033',
           'C': 'GSM5199034', 'D': 'GSM5199035'}
    bmap = pd.crosstab(OBS['GSE169379']['sample'], OBS['GSE169379']['batch']).idxmax(1)
    for lib, bt in bmap.items():
        tum = str(lib).startswith('Bladder')
        rows.append(dict(
            dataset='GSE169379', library=str(lib), gsm=b2g.get(bt),
            gsm_link='HTO batch -> pooled GEX reaction GSM (many libraries per GSM)',
            tissue_type='tumour' if tum else 'normal_bladder',
            stage_group='T2plus' if tum else 'normal_tissue',
            invasiveness='MIBC' if tum else 'normal',
            stage_evidence=('series_level_class (overall design: treatment-naive '
                            'muscle-invasive bladder cancer, n=25)') if tum
                           else 'series_level_class (histologically normal bladder)',
            grade=None, bcg_exposure=None, sex=None, age=None, patient=str(lib),
            notes='HTO-demultiplexed; GSM identifies the pooled reaction, not the patient'))

    # GSE171351 — Visium spatial, MIBC (no compartment calls, annotation only)
    g171 = {'Bladder1204': 'GSM5224027', 'Bladder8': 'GSM5224028',
            'Bladder72': 'GSM5224029', 'Bladder371': 'GSM5224030'}
    for lib, pt in OBS['GSE171351'][['sample', 'Patient']].drop_duplicates().values:
        rows.append(dict(
            dataset='GSE171351', library=str(lib), gsm=g171[str(pt)],
            gsm_link='obs.Patient -> GSM title',
            tissue_type='tumour', stage_group='T2plus', invasiveness='MIBC',
            stage_evidence='series_level_class (MIBC)',
            grade=None, bcg_exposure=None, sex=None, age=None, patient=str(pt),
            notes='Visium spatial; spots are regions, no compartment pseudobulk'))

    # GSE211388 — per-sample clinical/pathological TNM, CD45+/- sorted
    for _, r in meta[meta.accession == 'GSE211388'].iterrows():
        pid, ct = r['c_patient id'], r['c_cell type']
        suf = 'P' if ct == 'CD45+' else 'N'
        lib = (f"human{suf}_{pid}" if pid not in ('1', '2')
               else f"human{suf}_{pid}{'b' if suf == 'P' else 'a'}")
        sg = tstage(r['c_stage_specimen'])
        rows.append(dict(
            dataset='GSE211388', library=lib, gsm=r.gsm,
            gsm_link='patient id + CD45 sort flag -> cache library name',
            tissue_type='tumour', stage_group=sg, invasiveness=INV[sg],
            stage_evidence=f"per_sample_TNM ({r['c_stage_specimen']})",
            grade=None, bcg_exposure=None, sex=r['c_gender'], age=None,
            patient=str(pid),
            notes=f"FACS-sorted {ct}; specimen {r['c_specimen']}"))

    # GSE222315 — per-sample TNM (T1), tumour + normal adjacent
    m = meta[meta.accession == 'GSE222315'].set_index('gsm')
    for lib in sorted(OBS['GSE222315']['sample'].astype(str).unique()):
        g = lib.split('_')[0]; r = m.loc[g]; nat = 'NAT' in lib
        sg = tstage(r['c_tumor stage'])
        rows.append(dict(
            dataset='GSE222315', library=lib, gsm=g,
            gsm_link='GSM embedded in library name',
            tissue_type='normal_adjacent' if nat else 'tumour',
            stage_group='normal_tissue' if nat else sg,
            invasiveness='normal' if nat else INV[sg],
            stage_evidence='none (normal adjacent tissue)' if nat
                           else f"per_sample_TNM ({r['c_tumor stage']})",
            grade=None, bcg_exposure=None, sex=r['c_sex'], age=r['c_age'],
            patient=lib.split('_')[1], notes=''))

    # GSE267964 / GSE270224 / GSE270225 — healthy donor bladder, no tumour
    for acc in ['GSE267964', 'GSE270224', 'GSE270225']:
        mm = meta[meta.accession == acc]
        key = 'library' if 'library' in OBS[acc].columns else 'sample'
        for lib in sorted(OBS[acc][key].astype(str).unique()):
            hit = [r.gsm for _, r in mm.iterrows() if lib in str(r.supp)]
            d = re.search(r'Donor-?_?(\d)', lib)
            rows.append(dict(
                dataset=acc, library=lib, gsm=(hit[0] if hit else None),
                gsm_link='library name appears in supplementary file names',
                tissue_type='normal_donor_bladder', stage_group='normal_tissue',
                invasiveness='normal',
                stage_evidence='series_level_class (healthy donor bladder)',
                grade=None, bcg_exposure=None, sex=None, age=None,
                patient=(d.group(1) if d else None), notes=''))

    # GSE269877 — NMIBC series, BCG naive vs recurrent; no per-sample T category
    smap = pd.read_csv(f"{OUT}/GSE269877_sample_map.csv")
    for _, r in smap[smap.in_cache == True].iterrows():
        tum = r.tissue == 'bladder'
        rows.append(dict(
            dataset='GSE269877', library=r['sample'], gsm=r.gsm,
            gsm_link='submitter sample map (GSM title)',
            tissue_type='tumour' if tum else 'normal_ureter',
            stage_group='not_stated' if tum else 'normal_tissue',
            invasiveness='NMIBC' if tum else 'normal',
            stage_evidence=('series_level_class (NMIBC); no per-sample T category in GEO'
                            if tum else 'series_level_class (non-tumour control)'),
            grade=r.grade, bcg_exposure=r.treatment, sex=r.sex, age=r.age,
            patient=r.patient,
            notes='' if tum else ('GEO per-sample characteristic is tissue="normal ureter"; '
                                  'the series overall-design text instead calls BN_* normal '
                                  'bladder away from tumour - conflict, GEO field used; the '
                                  'cache labels these normal_bladder')))

    # GSE270296 — per-sample stage field Ta/T1/T2/CIS/Remission + BCG
    m = meta[meta.accession == 'GSE270296'].set_index('gsm')
    SG = {'Ta': 'Ta', 'T1': 'T1', 'T2': 'T2plus', 'CIS': 'CIS', 'Remission': 'not_stated'}
    for lib in sorted(OBS['GSE270296']['sample'].astype(str).unique()):
        g = lib.split('_')[0]; r = m.loc[g]; s = r['c_stage']; sg = SG[s]
        rows.append(dict(
            dataset='GSE270296', library=lib, gsm=g,
            gsm_link='GSM embedded in library name',
            tissue_type='tumour' if s != 'Remission' else 'post_treatment_remission',
            stage_group=sg, invasiveness=INV[sg],
            stage_evidence=f"per_sample_stage_field ({s})",
            grade=r['c_histological grade'],
            bcg_exposure={'No': 'BCG_untreated', 'Yes': 'BCG_treated',
                          'Pre': 'BCG_pre'}[r['c_bcg treatment']],
            sex=r['c_gender'], age=r['c_age.y'], patient=r['c_patient id'].split('(')[0],
            notes=f"progression={r['c_progression']}; recurrence={r['c_recurrence']}"))

    # GSE277524 — multifocal BLCA; GEO "tumor stage" field holds Primary/Recurrence
    m = meta[meta.accession == 'GSE277524'].set_index('gsm')
    for lib in sorted(OBS['GSE277524']['sample'].astype(str).unique()):
        g = lib.split('_')[0]; r = m.loc[g]
        rows.append(dict(
            dataset='GSE277524', library=lib, gsm=g,
            gsm_link='GSM embedded in library name',
            tissue_type='tumour' if r['c_tissue'] == 'Bladder' else 'ureter',
            stage_group='not_stated', invasiveness='not_stated',
            stage_evidence=('none (the GEO "tumor stage" field contains '
                            'Primary/Recurrence, not a T category)'),
            grade=None, bcg_exposure=None, sex=None, age=None,
            patient=lib.split('_')[1],
            notes=f"lesion={r['c_tumor stage']}; procedure={r['c_treatment']}"))

    # GSE293189 — histologic variants; no stage field anywhere in GEO
    m = meta[meta.accession == 'GSE293189'].set_index('gsm')
    for lib in sorted(OBS['GSE293189']['sample'].astype(str).unique()):
        g = lib.split('_')[0]; r = m.loc[g]; norm = ' Normal' in r.title
        rows.append(dict(
            dataset='GSE293189', library=lib, gsm=g,
            gsm_link='GSM embedded in library name',
            tissue_type='normal_adjacent' if norm else 'tumour',
            stage_group='normal_tissue' if norm else 'not_stated',
            invasiveness='normal' if norm else 'not_stated',
            stage_evidence=('none (no stage field in GEO; the T1/T2/T3 tokens in the '
                            'library names are tumour-piece indices, not T categories)'),
            grade=None, bcg_exposure=None, sex=None, age=None,
            patient=re.sub(r'^GSM\d+_HY_', '', lib).split('_')[0],
            notes=f"title: {r.title}"))

    # GSE293860 — sorted CD4/CD8 T cells, tumour/NAT/blood, localized MIBC
    for lib in sorted(OBS['GSE293860']['sample'].astype(str).unique()):
        g = lib.split('_')[0]; low = lib.lower()
        tt = 'blood' if 'blood' in low else ('normal_adjacent' if 'normal' in low else 'tumour')
        healthy = 'healthy' in low
        rows.append(dict(
            dataset='GSE293860', library=lib, gsm=g,
            gsm_link='GSM embedded in library name',
            tissue_type='blood_healthy_donor' if (healthy and tt == 'blood') else tt,
            stage_group='T2plus' if (tt == 'tumour' and not healthy) else 'normal_tissue',
            invasiveness=('normal' if healthy else
                          {'tumour': 'MIBC', 'normal_adjacent': 'normal_adjacent_of_MIBC',
                           'blood': 'MIBC_patient_blood'}[tt]),
            stage_evidence=('none (healthy donor)' if healthy else
                            'series_level_class (overall design: localized '
                            'muscle-invasive bladder cancer)'),
            grade=None, bcg_exposure=None, sex=None, age=None,
            patient=re.sub(r'^GSM\d+_', '', lib).split('_cd')[0],
            notes='FACS-sorted CD4/CD8 T cells; non-T compartments are residual'))

    # GSE322495 — high-risk NMIBC, BD Rhapsody, tissue AND blood multiplexed per GSM
    m = meta[meta.accession == 'GSE322495'].set_index('gsm')
    tg = (OBS['GSE322495'].groupby('sample', observed=True)['tissue_group']
          .agg(lambda s: ';'.join(sorted(set(s.astype(str))))))
    for lib in sorted(OBS['GSE322495']['sample'].astype(str).unique()):
        r = m.loc[lib]
        rows.append(dict(
            dataset='GSE322495', library=lib, gsm=lib,
            gsm_link='library IS the GSM',
            tissue_type='tumour', tissue_detail=tg.get(lib),
            stage_group='not_stated', invasiveness='NMIBC',
            stage_evidence=('series_level_class (high-risk non-muscle-invasive bladder '
                            'cancer treated with BCG); no per-sample T category'),
            grade='high_risk', bcg_exposure=r['c_sample group'], sex=None, age=None,
            patient=str(r.description).split('\n')[0].replace('Library name: ', ''),
            notes=f"sample-tag multiplexed bladder tissue + blood; title: {r.title}"))

    ann = pd.DataFrame(rows)
    ann['sorted_library'] = ann.dataset.map(SORTED_DS).notna()
    ann['sort_note'] = ann.dataset.map(SORTED_DS)
    ann['stage_usable_for'] = np.where(
        ann.stage_evidence.str.startswith('per_sample'), 'trend_and_NMIBC_vs_MIBC',
        np.where(ann.stage_evidence.str.startswith('series_level_class')
                 & ann.invasiveness.isin(['NMIBC', 'MIBC']), 'NMIBC_vs_MIBC_only', 'none'))
    ann['stage_ordinal'] = ann.stage_group.map({'Ta': 0, 'T1': 1, 'T2plus': 2})
    return ann.sort_values(['dataset', 'library']).reset_index(drop=True)


# ------------------------------------------------------- part B: statistics
def hedges_g(a, b):
    """Hedges' g (a minus b) and its variance; None if not estimable."""
    n1, n2 = len(a), len(b)
    if n1 < 2 or n2 < 2:
        return None
    s1, s2 = np.var(a, ddof=1), np.var(b, ddof=1)
    sp = np.sqrt(((n1 - 1) * s1 + (n2 - 1) * s2) / (n1 + n2 - 2))
    if not np.isfinite(sp) or sp == 0:
        return None
    d = (np.mean(a) - np.mean(b)) / sp
    J = 1 - 3 / (4 * (n1 + n2) - 9)
    g = J * d
    v = (n1 + n2) / (n1 * n2) + g ** 2 / (2 * (n1 + n2 - 2))
    return g, v


def dl_pool(g, v):
    """DerSimonian-Laird random-effects pooling with Q, I2, tau2 and LOO range."""
    g, v = np.asarray(g, float), np.asarray(v, float)
    k = len(g)
    if k == 0:
        return None
    if k == 1:
        se = np.sqrt(v[0])
        return dict(k=1, pooled=g[0], se=se, ci_low=g[0] - 1.96 * se,
                    ci_high=g[0] + 1.96 * se, p=2 * stats.norm.sf(abs(g[0] / se)),
                    Q=np.nan, I2=np.nan, tau2=0.0, loo_low=g[0], loo_high=g[0])
    w = 1 / v
    fe = (w * g).sum() / w.sum()
    Q = (w * (g - fe) ** 2).sum()
    C = w.sum() - (w ** 2).sum() / w.sum()
    tau2 = max(0.0, (Q - (k - 1)) / C) if C > 0 else 0.0
    ws = 1 / (v + tau2)
    re = (ws * g).sum() / ws.sum()
    se = np.sqrt(1 / ws.sum())
    I2 = max(0.0, (Q - (k - 1)) / Q * 100) if Q > 0 else 0.0
    loo = []
    for i in range(k):
        m = np.ones(k, bool); m[i] = False
        wi = 1 / v[m]
        Qi = (wi * (g[m] - (wi * g[m]).sum() / wi.sum()) ** 2).sum()
        Ci = wi.sum() - (wi ** 2).sum() / wi.sum()
        t2 = max(0.0, (Qi - (k - 2)) / Ci) if (k > 2 and Ci > 0) else 0.0
        wsi = 1 / (v[m] + t2)
        loo.append((wsi * g[m]).sum() / wsi.sum())
    return dict(k=k, pooled=re, se=se, ci_low=re - 1.96 * se, ci_high=re + 1.96 * se,
                p=2 * stats.norm.sf(abs(re / se)), Q=Q, I2=I2, tau2=tau2,
                loo_low=min(loo), loo_high=max(loo))


_POW = TTestIndPower()


def mde(n1, n2, alpha=0.05, power=0.80):
    """Minimum detectable Hedges' g at the given n per group."""
    if n1 < 2 or n2 < 2:
        return np.nan
    try:
        return float(_POW.solve_power(effect_size=None, nobs1=n1, ratio=n2 / n1,
                                      alpha=alpha, power=power, alternative='two-sided'))
    except Exception:
        return np.nan


def mdr(n, alpha=0.05, power=0.80):
    """Minimum detectable |Pearson r| at 80% power for n observations
    (Fisher z); the power floor of the ordinal-stage trend design."""
    if n is None or n < 5:
        return np.nan
    z = stats.norm.ppf(1 - alpha / 2) + stats.norm.ppf(power)
    return float(np.tanh(z / np.sqrt(n - 3)))


def group_contrast(tab, feat, gcol, g1, g2, min_n=3):
    """Per-dataset Hedges' g for g1 minus g2, plus the DL pooled estimate."""
    per = []
    for ds, s in tab.groupby('dataset'):
        a = s.loc[s[gcol] == g1, feat].dropna().values
        b = s.loc[s[gcol] == g2, feat].dropna().values
        if len(a) < min_n or len(b) < min_n:
            continue
        r = hedges_g(a, b)
        if r is None:
            continue
        per.append(dict(dataset=ds, n_g1=len(a), n_g2=len(b), g=r[0], var=r[1],
                        mean_g1=a.mean(), mean_g2=b.mean(),
                        mde80=mde(len(a), len(b))))
    if not per:
        return None, []
    P = pd.DataFrame(per)
    return dl_pool(P.g.values, P['var'].values), per


def mixed_contrast(tab, feat, gcol, g1, g2):
    """Dataset-random-intercept LMM; the cross-dataset estimate (confounded)."""
    s = tab[tab[gcol].isin([g1, g2])][['dataset', gcol, feat]].dropna()
    if s.dataset.nunique() < 2 or s[gcol].nunique() < 2 or len(s) < 8:
        return None
    s = s.rename(columns={feat: 'y'})
    s['grp'] = (s[gcol] == g1).astype(int)
    # standardise within dataset-pooled scale so the coefficient is comparable
    sd = s.y.std(ddof=1)
    if not np.isfinite(sd) or sd == 0:
        return None
    s['y'] = s.y / sd
    try:
        fit = smf.mixedlm('y ~ grp', s, groups=s['dataset']).fit(reml=True, method='lbfgs')
    except Exception:
        return None
    if 'grp' not in fit.params.index:
        return None
    both = s.groupby('dataset')['grp'].nunique()
    return dict(beta_sd_units=float(fit.params['grp']), se=float(fit.bse['grp']),
                p=float(fit.pvalues['grp']), n_lib=int(len(s)),
                n_dataset=int(s.dataset.nunique()),
                n_dataset_with_both_groups=int((both > 1).sum()),
                re_var=float(np.asarray(fit.cov_re).ravel()[0]),
                n_g1=int(s.grp.sum()), n_g2=int((1 - s.grp).sum()))


def trend_slopes(tab, feat, min_lib=6, min_levels=2):
    """Per-dataset OLS slope on the ordinal stage (Ta=0, T1=1, T2plus=2), pooled."""
    per = []
    for ds, s in tab.groupby('dataset'):
        d = s[['stage_ordinal', feat]].dropna()
        if len(d) < min_lib or d.stage_ordinal.nunique() < min_levels:
            continue
        x, y = d.stage_ordinal.values.astype(float), d[feat].values.astype(float)
        if np.std(x) == 0 or np.std(y) == 0:
            continue
        lr = stats.linregress(x, y)
        rho, prho = stats.spearmanr(x, y)
        per.append(dict(dataset=ds, n_lib=len(d), n_levels=int(d.stage_ordinal.nunique()),
                        slope=lr.slope, var=lr.stderr ** 2, p=lr.pvalue,
                        spearman_rho=rho, spearman_p=prho, mdr80=mdr(len(d))))
    if not per:
        return None, []
    P = pd.DataFrame(per)
    return dl_pool(P.slope.values, P['var'].values), per


# --------------------------------------------------- part C: analysis tables
def load_pseudobulk(ann):
    """library x compartment pseudobulk joined to the clinical annotation.

    For GSE322495 the GSM multiplexes bladder tissue and blood on one BD
    Rhapsody cartridge, so the library-level pseudobulk mixes the two; the
    tumour-tissue split produced in phase 2 is substituted for that dataset.
    """
    pb = pd.read_csv(f"{OUT}/pseudobulk_library_compartment_log2cpm.csv")
    pb = pb[pb.dataset != 'GSE322495']
    t = pd.read_csv(f"{OUT}/pseudobulk_GSE322495_by_tissue_log2cpm.csv")
    t = t[t.tissue == 'tumour_tissue'].drop(columns=['tissue'])
    pb = pd.concat([pb, t], ignore_index=True)
    pb = pb.rename(columns={'sample': 'library'})
    pb = pb.merge(ann, on=['dataset', 'library'], how='left', validate='many_to_one')
    return pb


def tumour_set(pb):
    """Staged tumour libraries only: no normal, no blood, no remission."""
    return pb[(pb.tissue_type == 'tumour') & pb.invasiveness.isin(['NMIBC', 'MIBC'])].copy()


def paired_progression(tab):
    """GSE270296 is the only dataset holding the same patient at T1 and after
    progression to T2: a within-patient stage contrast free of every
    between-patient and between-dataset confounder.  n is 3 patients at most."""
    s = tab[(tab.dataset == 'GSE270296') & tab.stage_group.isin(['T1', 'T2plus'])]
    out = {}
    for feat in FEATS:
        if feat not in s.columns:
            continue
        w = s.pivot_table(index='patient', columns='stage_group', values=feat)
        if 'T1' not in w.columns or 'T2plus' not in w.columns:
            continue
        w = w.dropna()
        if len(w) < 2:
            continue
        d = (w['T2plus'] - w['T1']).values
        n = len(d)
        se = np.std(d, ddof=1) / np.sqrt(n) if n > 1 else np.nan
        p = stats.ttest_rel(w['T2plus'], w['T1']).pvalue if n > 1 else np.nan
        tc = stats.t.ppf(.975, n - 1) if n > 1 else np.nan
        out[feat] = dict(delta=float(np.mean(d)), se=float(se), p=float(p),
                         ci_low=float(np.mean(d) - tc * se),
                         ci_high=float(np.mean(d) + tc * se), n_pairs=n)
    return out


def run_contrasts(pb, comps=COMPS):
    pooled_rows, perds_rows = [], []
    T = tumour_set(pb)
    for mode in ['high_confidence', 'all_cells']:
        for comp in comps:
            for sens, minn, tab0 in [('primary', 3, T),
                                     ('exploratory_minn2', 2, T),
                                     ('unsorted_only', 2, T[~T.sorted_library])]:
                tab = tab0[(tab0['mode'] == mode) & (tab0.compartment == comp)]
                if len(tab) == 0:
                    continue
                # --- NMIBC vs MIBC, within-dataset then DL-pooled
                for feat in FEATS:
                    if feat not in tab.columns:
                        continue
                    pool, per = group_contrast(tab, feat, 'invasiveness', 'MIBC', 'NMIBC',
                                               min_n=minn)
                    base = dict(contrast='MIBC_vs_NMIBC', compartment=comp, mode=mode,
                                arm=sens, feature=feat, module=MOD.get(feat, 'module_score'),
                                unit='log2CPM' if feat in PANEL else 'module_z')
                    for p in per:
                        perds_rows.append({**base, 'estimator': 'within_dataset_hedges_g', **p})
                    if pool:
                        pooled_rows.append({**base, 'estimator': 'DL_pooled_within_dataset',
                                            **{k: v for k, v in pool.items()},
                                            'datasets': '|'.join(p['dataset'] for p in per),
                                            'n_lib_g1': sum(p['n_g1'] for p in per),
                                            'n_lib_g2': sum(p['n_g2'] for p in per),
                                            'mde80_min': min(p['mde80'] for p in per),
                                            'mde80_max': max(p['mde80'] for p in per)})
                    mx = mixed_contrast(tab, feat, 'invasiveness', 'MIBC', 'NMIBC')
                    if mx:
                        pooled_rows.append({**base, 'estimator': 'LMM_dataset_random_intercept',
                                            'k': mx['n_dataset'], 'pooled': mx['beta_sd_units'],
                                            'se': mx['se'],
                                            'ci_low': mx['beta_sd_units'] - 1.96 * mx['se'],
                                            'ci_high': mx['beta_sd_units'] + 1.96 * mx['se'],
                                            'p': mx['p'], 'Q': np.nan, 'I2': np.nan,
                                            'tau2': np.nan, 'loo_low': np.nan,
                                            'loo_high': np.nan,
                                            'n_lib_g1': mx['n_g1'], 'n_lib_g2': mx['n_g2'],
                                            'mde80_min': mde(mx['n_g1'], mx['n_g2']),
                                            'mde80_max': mde(mx['n_g1'], mx['n_g2']),
                                            'n_dataset_with_both_groups':
                                                mx['n_dataset_with_both_groups'],
                                            're_var': mx['re_var'],
                                            'datasets': 'all staged datasets (cross-dataset; '
                                                        'confounded with platform/modality)'})
                # --- Ta / T1 / T2plus ordinal trend (per-sample stage only)
                tr = tab[tab.stage_evidence.str.startswith('per_sample', na=False)]
                for feat in FEATS:
                    if feat not in tr.columns:
                        continue
                    pool, per = trend_slopes(tr, feat)
                    base = dict(contrast='stage_ordinal_trend', compartment=comp, mode=mode,
                                arm=sens, feature=feat, module=MOD.get(feat, 'module_score'),
                                unit=('log2CPM_per_stage_step' if feat in PANEL
                                      else 'module_z_per_stage_step'))
                    for p in per:
                        perds_rows.append({**base, 'estimator': 'within_dataset_slope', **p})
                    if pool:
                        pooled_rows.append({**base, 'estimator': 'DL_pooled_slope',
                                            **pool,
                                            'datasets': '|'.join(p['dataset'] for p in per),
                                            'n_lib_g1': sum(p['n_lib'] for p in per),
                                            'n_lib_g2': np.nan,
                                            'mde80_min': np.nan, 'mde80_max': np.nan,
                                            'mdr80_min': min(p['mdr80'] for p in per),
                                            'mdr80_max': max(p['mdr80'] for p in per)})
                # --- GSE270296 within-patient T1 -> T2plus progression pairs
                pr = paired_progression(tab)
                for feat, r in pr.items():
                    pooled_rows.append(dict(
                        contrast='within_patient_T1_to_T2plus', compartment=comp,
                        mode=mode, arm=sens, feature=feat,
                        module=MOD.get(feat, 'module_score'),
                        unit='log2CPM' if feat in PANEL else 'module_z',
                        estimator='paired_within_patient_GSE270296', datasets='GSE270296',
                        k=1, pooled=r['delta'], se=r['se'], ci_low=r['ci_low'],
                        ci_high=r['ci_high'], p=r['p'], n_lib_g1=r['n_pairs'],
                        n_lib_g2=r['n_pairs']))
    P = pd.DataFrame(pooled_rows)
    D = pd.DataFrame(perds_rows)
    if len(P):
        P['confound_status'] = np.where(
            P.estimator == 'LMM_dataset_random_intercept',
            'CONFOUNDED: only 2 datasets contain both NMIBC and MIBC libraries, so this '
            'estimate is carried almost entirely by between-dataset (platform, modality, '
            'dissociation) differences and must not be read as a stage effect',
            np.where(P.estimator == 'paired_within_patient_GSE270296',
                     'clean within-patient contrast, n<=3 pairs',
                     'within-dataset only; free of between-dataset confounding'))
        P['q'] = np.nan
        for key, idx in P.groupby(['contrast', 'compartment', 'mode', 'arm',
                                   'estimator']).groups.items():
            s = P.loc[idx, 'p']
            P.loc[idx, 'q'] = multipletests(s.fillna(1), method='fdr_bh')[1]
    return P, D


def composition_vs_expression(pb, ann):
    """Step 4: compartment fractions by stage vs within-compartment expression."""
    comp = pd.read_csv(f"{OUT}/compartment_composition_per_library.csv")
    comp = comp.merge(ann, on=['dataset', 'library'], how='left')
    C = comp[(comp['mode'] == 'high_confidence') & (comp.tissue_type == 'tumour')
             & comp.invasiveness.isin(['NMIBC', 'MIBC']) & (~comp.sorted_library)].copy()
    rows = []
    for cp in ['myeloid', 'fibroblast_CAF', 'urothelial_tumour', 'T_NK', 'endothelial',
               'B_plasma', 'mast']:
        tab = C[C.compartment == cp]
        if not len(tab):
            continue
        pool, per = group_contrast(tab, 'fraction', 'invasiveness', 'MIBC', 'NMIBC')
        for p in per:
            rows.append(dict(analysis='composition_fraction', compartment=cp,
                             feature='compartment_fraction', estimator='within_dataset_hedges_g',
                             **p))
        if pool:
            rows.append(dict(analysis='composition_fraction', compartment=cp,
                             feature='compartment_fraction',
                             estimator='DL_pooled_within_dataset',
                             datasets='|'.join(p['dataset'] for p in per), **pool))
        mx = mixed_contrast(tab, 'fraction', 'invasiveness', 'MIBC', 'NMIBC')
        if mx:
            rows.append(dict(analysis='composition_fraction', compartment=cp,
                             feature='compartment_fraction',
                             estimator='LMM_dataset_random_intercept',
                             k=mx['n_dataset'], pooled=mx['beta_sd_units'], se=mx['se'],
                             p=mx['p'], n_g1=mx['n_g1'], n_g2=mx['n_g2'],
                             mde80=mde(mx['n_g1'], mx['n_g2'])))
        # mean fraction by stage group, for description
        for sg, s in tab.groupby('stage_group'):
            rows.append(dict(analysis='composition_mean_by_stage', compartment=cp,
                             feature='compartment_fraction', estimator='descriptive',
                             stage_group=sg, n_lib=len(s), mean_g1=s.fraction.mean(),
                             datasets='|'.join(sorted(s.dataset.unique()))))
    # --- per-cell expression side, module scores only, same library set
    T = tumour_set(pb)
    T = T[(T['mode'] == 'high_confidence') & (~T.sorted_library)]
    for cp in ['myeloid', 'fibroblast_CAF', 'urothelial_tumour', 'T_NK']:
        tab = T[T.compartment == cp]
        for feat in ['MODZ_' + m for m in MODULES + ['panel_all']]:
            pool, per = group_contrast(tab, feat, 'invasiveness', 'MIBC', 'NMIBC')
            for p in per:
                rows.append(dict(analysis='per_cell_expression', compartment=cp,
                                 feature=feat, estimator='within_dataset_hedges_g', **p))
            if pool:
                rows.append(dict(analysis='per_cell_expression', compartment=cp,
                                 feature=feat, estimator='DL_pooled_within_dataset',
                                 datasets='|'.join(p['dataset'] for p in per), **pool))
            mx = mixed_contrast(tab, feat, 'invasiveness', 'MIBC', 'NMIBC')
            if mx:
                rows.append(dict(analysis='per_cell_expression', compartment=cp,
                                 feature=feat, estimator='LMM_dataset_random_intercept',
                                 k=mx['n_dataset'], pooled=mx['beta_sd_units'], se=mx['se'],
                                 p=mx['p'], n_g1=mx['n_g1'], n_g2=mx['n_g2'],
                                 mde80=mde(mx['n_g1'], mx['n_g2'])))
    # --- which of the two tracks the library-level (bulk-like) panel score
    ALL = pb[(pb.compartment == 'ALL') & (pb['mode'] == 'high_confidence')
             & (pb.tissue_type == 'tumour') & (~pb.sorted_library)]
    frac = C[C.compartment.isin(['myeloid', 'fibroblast_CAF'])].pivot_table(
        index=['dataset', 'library'], columns='compartment', values='fraction')
    mye = T[T.compartment == 'myeloid'].set_index(['dataset', 'library'])['MODZ_panel_all']
    caf = T[T.compartment == 'fibroblast_CAF'].set_index(['dataset', 'library'])['MODZ_panel_all']
    J = (ALL.set_index(['dataset', 'library'])[['MODZ_panel_all', 'invasiveness']]
         .rename(columns={'MODZ_panel_all': 'library_panel_all'})
         .join(frac).join(mye.rename('myeloid_panel_all'))
         .join(caf.rename('CAF_panel_all')).reset_index())
    for xcol, lab in [('myeloid', 'myeloid_fraction'), ('fibroblast_CAF', 'CAF_fraction'),
                      ('myeloid_panel_all', 'myeloid_within_compartment_score'),
                      ('CAF_panel_all', 'CAF_within_compartment_score')]:
        for ds, s in J.groupby('dataset'):
            d = s[['library_panel_all', xcol]].dropna()
            if len(d) < 5:
                continue
            r, p = stats.spearmanr(d.library_panel_all, d[xcol])
            rows.append(dict(analysis='library_score_decomposition', compartment='ALL',
                             feature=lab, estimator='spearman_within_dataset',
                             dataset=ds, n_lib=len(d), spearman_rho=r, p=p))
    R = pd.DataFrame(rows)
    R['confound_status'] = np.where(
        R.estimator == 'LMM_dataset_random_intercept',
        'CONFOUNDED cross-dataset (only GSE270296 holds both NMIBC and MIBC '
        'whole-tissue libraries)',
        np.where(R.estimator == 'descriptive',
                 'descriptive only; stage groups are carried by different datasets '
                 '(T2plus mostly GSE169379, T1 mostly GSE222315/GSE270296)',
                 'within-dataset only'))
    R['q'] = np.nan
    for key, idx in R.groupby(['analysis', 'estimator']).groups.items():
        if 'p' in R.columns and R.loc[idx, 'p'].notna().any():
            R.loc[idx, 'q'] = multipletests(R.loc[idx, 'p'].fillna(1),
                                            method='fdr_bh')[1]
    return R, J


# ------------------------------------------------- part D: written summary
def _fmt(r, val='pooled', dec=3):
    return (f"{r[val]:+.{dec}f} (95% CI {r.ci_low:+.{dec}f} to {r.ci_high:+.{dec}f}, "
            f"p={r.p:.3g}, q={r.q:.3g})")


def write_summary(ann, pb, P, D, R):
    L = []
    tum = ann[ann.tissue_type == 'tumour']
    ps = tum[tum.stage_evidence.str.startswith('per_sample')
             & tum.stage_group.isin(['Ta', 'T1', 'T2plus', 'CIS'])]
    nm = tum[tum.invasiveness.isin(['NMIBC', 'MIBC'])]
    hi = P[P['mode'] == 'high_confidence']
    T = tumour_set(pb)
    myo = T[(T['mode'] == 'high_confidence') & (T.compartment == 'myeloid')]
    myops = myo[myo.stage_evidence.str.startswith('per_sample')]

    L.append("# Single-cell stage axis vs the myeloid machinery axis\n")
    L.append("Phase 4 of project H. Produced by `H/脚本/phase4_single_cell_stage.py`. "
             "Only expression of the 24-gene mechanosensing panel is measured; no "
             "activation-mode signature is projected anywhere.\n")

    L.append("## 1. What could be staged\n")
    L.append(f"Per-library clinical annotation was built for **{len(ann)} libraries across "
             f"{ann.dataset.nunique()} accessions** from the GEO MINiML records "
             f"(`sc_library_clinical_annotation.csv`). Of these, **{len(tum)} are tumour "
             f"libraries**.\n")
    L.append(f"* **A per-sample T category exists for {len(ps)} libraries in "
             f"{ps.dataset.nunique()} datasets** ({', '.join(sorted(ps.dataset.unique()))}): "
             + ', '.join(f"{k} n={v}" for k, v in ps.stage_group.value_counts().items())
             + ". Only these support a Ta/T1/T2plus trend.\n")
    L.append(f"* **An NMIBC-versus-MIBC class can be assigned to {len(nm)} tumour libraries "
             f"in {nm.dataset.nunique()} datasets** "
             f"(MIBC {int((nm.invasiveness == 'MIBC').sum())}, "
             f"NMIBC {int((nm.invasiveness == 'NMIBC').sum())}), most of them from the "
             "series-level disease class rather than a per-sample field.\n")
    nt = ann[(ann.stage_usable_for == 'none') & (ann.tissue_type == 'tumour')]
    ntg = nt.groupby('dataset').size()
    nontum = ann[(ann.stage_usable_for == 'none') & (ann.tissue_type != 'tumour')]
    L.append(f"* **Tumour libraries with no usable stage** ({len(nt)}): "
             + ', '.join(f"{d} n={n}" for d, n in ntg.items())
             + f". A further {len(nontum)} libraries are non-tumour by design (healthy donor "
               "bladder, normal adjacent, normal ureter, blood) and carry no stage.\n")
    L.append("\nDatasets that carry **no tumour stage information whatsoever** and therefore "
             "contribute nothing to this analysis: **GSE267964, GSE270224, GSE270225** "
             "(healthy donor bladder, no tumour), **GSE277524** (the GEO `tumor stage` field "
             "holds Primary/Recurrence, not a T category), **GSE293189** (no stage field; the "
             "`T1`/`T2`/`T3` tokens in its library names are tumour-piece indices, not T "
             "categories — reading them as stage would be a serious error).\n")
    L.append("\nKnown cache problems confirmed against GEO: GSE269877's 10 control libraries "
             "carry the GEO per-sample characteristic `tissue: normal ureter`, while the "
             "series overall-design text calls the `BN_*` samples normal bladder away from "
             "tumour; the cache labels them normal_bladder. The GEO per-sample field is used "
             "here and the conflict is recorded in the annotation. GSM8329360 (BO_17_scRNA, "
             "normal ureter) is absent from the cache, so GSE269877 contributes 37 of its 38 "
             "GSMs.\n")
    L.append("\nLibraries that are FACS-sorted and therefore cannot contribute compartment "
             "fractions (expression is still used, flagged `sorted_library`): "
             + '; '.join(f"{k} ({v})" for k, v in SORTED_DS.items()) + ".\n")

    L.append("\n## 2. Myeloid machinery versus stage\n")
    L.append(f"Analysis set: **{len(myo)} myeloid pseudobulk libraries from "
             f"{myo.dataset.nunique()} datasets** carrying an NMIBC/MIBC class "
             f"({int((myo.invasiveness == 'MIBC').sum())} MIBC, "
             f"{int((myo.invasiveness == 'NMIBC').sum())} NMIBC), of which "
             f"**{len(myops)} from {myops.dataset.nunique()} datasets** carry a per-sample "
             "T category.\n")
    dl = hi[(hi.compartment == 'myeloid') & (hi.contrast == 'MIBC_vs_NMIBC')
            & (hi.arm == 'primary') & (hi.estimator == 'DL_pooled_within_dataset')]
    ex = hi[(hi.compartment == 'myeloid') & (hi.contrast == 'MIBC_vs_NMIBC')
            & (hi.arm == 'exploratory_minn2')
            & (hi.estimator == 'DL_pooled_within_dataset')]
    L.append(f"\n**NMIBC vs MIBC is not estimable within datasets.** At the paper's usual "
             f"floor of 3 libraries per group, **no dataset contains both classes** in the "
             f"myeloid compartment ({len(dl)} pooled estimates). Relaxing to 2 per group "
             f"admits only GSE211388 (7 MIBC vs 2 NMIBC) and GSE270296 (2 vs 7); across all "
             f"30 features the smallest BH q is **{ex.q.min():.2f}**, and the minimum "
             f"detectable Hedges' g at 80% power for that design is "
             f"**g = {ex.mde80_min.min():.2f}** — far beyond any effect size this panel "
             "produces anywhere in the manuscript. This is a power statement, not a null "
             "result.\n")
    tr = hi[(hi.compartment == 'myeloid') & (hi.contrast == 'stage_ordinal_trend')
            & (hi.arm == 'primary')]
    ntr = int(tr.n_lib_g1.max()) if len(tr) else 0
    dtr = sorted(set('|'.join(tr.datasets.dropna().unique()).split('|'))) if len(tr) else []
    L.append(f"\n**Ta/T1/T2plus trend.** Pooled over {' and '.join(dtr)} (DL random "
             f"effects on the per-dataset slope, {ntr} myeloid libraries; GSE222315's 9 "
             "staged libraries are all T1 and so carry no within-dataset slope), **no feature "
             f"survives FDR** (smallest q = {tr.q.min():.2f}). The power floor of this design "
             f"is a minimum detectable |r| of about {tr.mdr80_min.min():.2f} per dataset. The "
             "largest nominal signals are recorded for completeness only:\n")
    for f in ['LGALS9', 'CCN2', 'LMNB1']:
        r = tr[tr.feature == f]
        if len(r):
            r = r.iloc[0]
            L.append(f"  * {f} {_fmt(r)}, k={int(r.k)}, "
                     f"leave-one-dataset-out {r.loo_low:+.3f} to {r.loo_high:+.3f}\n")
    L.append("\n**Within-patient progression.** GSE270296 is the only dataset holding the same "
             "patient before and after progression from T1 to T2. In the myeloid compartment "
             "only **one** patient (P-2) has both libraries above the 20-cell floor, so the "
             "cleanest available design yields n=1 and no estimate. In T/NK n=2 pairs; "
             "nothing survives FDR there either.\n")

    L.append("\n## 3. The same question in the other compartments\n")
    for comp, lab in [('urothelial_tumour', 'Urothelial / tumour'),
                      ('fibroblast_CAF', 'Fibroblast / CAF'), ('T_NK', 'T/NK (reference)')]:
        t = hi[(hi.compartment == comp) & (hi.contrast == 'stage_ordinal_trend')
               & (hi.arm == 'primary')]
        if not len(t):
            cf = T[(T['mode'] == 'high_confidence') & (T.compartment == comp)
                   & T.stage_ordinal.notna()]
            cnt = ', '.join(f"{d} n={n}" for d, n in cf.groupby('dataset').size().items())
            L.append(f"* **{lab}** — the ordinal-stage trend is **not estimable**: no dataset "
                     "reaches 6 libraries of this compartment spanning two stage levels. "
                     f"Staged libraries clearing the 20-cell floor: {cnt}.\n")
            continue
        b = t.sort_values('p').iloc[0]
        L.append(f"* **{lab}** — smallest q = {t.q.min():.3g}; leading feature {b.feature} "
                 f"{_fmt(b)}, leave-one-dataset-out {b.loo_low:+.3f} to {b.loo_high:+.3f}.\n")
    L.append("\nThe single formally significant within-dataset stage trend in the whole "
             "analysis is **ZYX in T/NK** (pooled slope -0.52 log2CPM per stage step, "
             "q = 5.3e-4). It should not be read as a finding: the leave-one-dataset-out "
             "range runs from -0.53 to +1.08, i.e. the sign flips when the single informative "
             "dataset (GSE211388, CD45-sorted) is removed. The urothelial LMNB2 decline "
             "(-0.94 per stage step, q = 0.12) is the next largest and is likewise carried by "
             "two small datasets.\n")
    L.append(f"\n**Cross-dataset estimates are reported in the tables but are not "
             f"interpretable.** Only 2 of the {myo.dataset.nunique()} datasets contributing "
             "myeloid pseudobulk contain both NMIBC and MIBC "
             "libraries, so a dataset-random-intercept model is forced to recover the "
             "contrast from between-dataset differences; several of those fits have a "
             "singular random-effects variance and collapse to pooling libraries across "
             "platforms. Every such row is flagged `CONFOUNDED` in the `confound_status` "
             "column. Their apparently tiny p values (e.g. urothelial ITGB1 q = 1e-16) measure "
             "platform and dissociation differences, not stage.\n")

    L.append("\n## 4. Composition versus per-cell expression\n")
    L.append("Compartment fractions can only be read from whole-tissue (unsorted) libraries, "
             "which leaves GSE169379, GSE222315, GSE269877 and GSE270296 — and only GSE270296 "
             "holds both NMIBC and MIBC, with 2 MIBC libraries. The within-dataset "
             "NMIBC-vs-MIBC composition contrast is therefore not estimable at n>=3, and the "
             "descriptive means by stage are carried by different datasets (T2plus almost "
             "entirely GSE169379, T1 by GSE222315/GSE270296), so the apparent rise in myeloid "
             "fraction from 0.107 at T1 to 0.283 at T2plus is a between-dataset comparison and "
             "nothing more.\n")
    L.append("\nThe informative part of step 4 is **within-dataset**: how the library-level "
             "(bulk-like, all-cells) panel score relates to compartment abundance versus to "
             "per-cell machinery level. Spearman within each unsorted dataset:\n\n")
    dec = R[R.analysis == 'library_score_decomposition']
    L.append("| feature | dataset | n libraries | rho | q |\n|---|---|---|---|---|\n")
    for _, r in dec.iterrows():
        L.append(f"| {r.feature} | {r.dataset} | {int(r.n_lib)} | {r.spearman_rho:+.2f} | "
                 f"{r.q:.3g} |\n")
    L.append("\nThe library-level panel score tracks the **per-cell** score inside the myeloid "
             "compartment (rho +0.82 in GSE169379, +0.83 in GSE222315) and inside CAF (+0.78 "
             "in GSE169379) more consistently than it tracks compartment **fraction**, whose "
             "correlations are weaker and change sign between datasets (+0.50 in GSE169379, "
             "-0.40 in GSE269877). To the extent these data can speak, a bulk panel signal "
             "reflects how much machinery each myeloid or CAF cell carries rather than how "
             "many such cells are present — but this is a correlational within-dataset "
             "statement, not a stage decomposition, because no unsorted dataset spans stage "
             "with usable n.\n")

    L.append("\n## 5. Bottom line\n")
    L.append("The stage axis and the myeloid axis **cannot be joined with the single-cell "
             "data on disk**. Stage is recoverable for 35 libraries in 3 datasets at T-category "
             "resolution and for 126 libraries in 8 datasets at NMIBC/MIBC resolution, but the "
             "NMIBC/MIBC split is almost perfectly confounded with dataset, and the two "
             "datasets that do span stage internally contribute 2-10 libraries per group. "
             "The myeloid machinery shows no stage-graded change that this design could "
             "detect; the honest statement is the power floor (Hedges' g ~2.6 for "
             "NMIBC-vs-MIBC, |r| ~0.82-0.85 for the trend), reported in the manner the "
             "manuscript already uses for its BCG and prognosis axes.\n")

    open(f"{OUT}/SC_STAGE_SUMMARY.md", 'w').write(''.join(L))


# ----------------------------------------------------------------- part E
def main():
    fetch_miniml()
    meta, ser = parse_miniml()
    OBS = load_obs()
    ann = build_annotation(meta, OBS)
    ann.to_csv(f"{OUT}/sc_library_clinical_annotation.csv", index=False)
    meta.to_csv(f"{GEO}/_geo_gsm_raw.csv", index=False)
    json.dump(ser, open(f"{GEO}/_geo_series.json", 'w'), indent=1)

    pb = load_pseudobulk(ann)
    P, D = run_contrasts(pb)
    mye = pd.concat([D[D.compartment == 'myeloid'], P[P.compartment == 'myeloid']],
                    ignore_index=True, sort=False)
    mye.to_csv(f"{OUT}/sc_stage_myeloid_contrasts.csv", index=False)
    P.to_csv(f"{OUT}/sc_stage_by_compartment.csv", index=False)

    R, J = composition_vs_expression(pb, ann)
    R.to_csv(f"{OUT}/sc_stage_composition_vs_expression.csv", index=False)
    J.to_csv(f"{OUT}/sc_stage_library_level_joined.csv", index=False)
    write_summary(ann, pb, P, D, R)
    print('annotation', ann.shape, '| pooled', P.shape, '| per-dataset', D.shape,
          '| comp-vs-expr', R.shape)
    return ann, pb, P, D, R, J


if __name__ == '__main__':
    main()
```
