## Supplementary material for "Mechanosensing machinery in human bladder tumors is a myeloid program": Analysis code: phase5_effect_scale_harmonisation.py

```
"""Project H — Phase 5: put polarization lean and tissue context on one effect-size scale.

Figure 9 (formerly Figure 8) previously compared |rho| (polarization) with |delta log2 CPM|
(tissue vs blood) on a shared axis.  Those are different units, so the comparison carried no
quantitative meaning.  Here both contrasts are recomputed as paired Cohen's dz, which is
unitless, from the same per-library tables the published contrasts were built from:

  polarization  : within a library, mean panel expression of M1-leaning minus M2-leaning
                  myeloid cells; one delta per library (k = 109 libraries)
  tissue context: within GSE322495, tumour tissue minus blood, paired by sample x compartment
                  (k = 63 pairs)

  dz = mean(delta) / sd(delta) ,  se(dz) = sqrt(1/k + dz^2/(2k))

The raw mean deltas are asserted against the published tables before anything is reported.

Scope lock: panel expression only; no macrophage-activation signature is projected here.

Output: H/数据/results_sc/polarisation_vs_tissue_dz.csv
"""
import os
import numpy as np
import pandas as pd
from scipy import stats

BASE = "/Users/zhaoqingcong/Documents/My Mac/Documents/Stony Brook/Code/Claude/bioinfo project/H"
RES = os.path.join(BASE, "数据", "results_sc")
PANEL = ["PIEZO1", "PIEZO2", "TRPV4", "CCN2", "CCN1", "ANKRD1", "AMOTL2", "THBS1",
         "ITGB1", "ITGA5", "ITGAV", "TLN1", "VCL", "PXN", "ZYX",
         "LMNA", "LMNB1", "LMNB2", "SUN1", "SUN2", "SYNE1", "LGALS1", "LGALS3", "LGALS9"]
MODULE = {g: m for m, gs in {
    "channels": ["PIEZO1", "PIEZO2", "TRPV4"],
    "yap_targets": ["CCN2", "CCN1", "ANKRD1", "AMOTL2", "THBS1"],
    "adhesome": ["ITGB1", "ITGA5", "ITGAV", "TLN1", "VCL", "PXN", "ZYX"],
    "nuclear": ["LMNA", "LMNB1", "LMNB2", "SUN1", "SUN2", "SYNE1"],
    "galectins": ["LGALS1", "LGALS3", "LGALS9"]}.items() for g in gs}


def dz_of(d):
    d = np.asarray(d, float)
    k = len(d)
    sd = d.std(ddof=1)
    if not np.isfinite(sd) or sd <= 0:
        return dict(k=k, mean_delta=float(d.mean()), sd_delta=float(sd), dz=np.nan,
                    dz_se=np.nan, dz_lo=np.nan, dz_hi=np.nan, p_ttest=np.nan)
    dz = float(d.mean() / sd)
    se = float(np.sqrt(1.0 / k + dz ** 2 / (2.0 * k)))
    return dict(k=k, mean_delta=float(d.mean()), sd_delta=float(sd), dz=dz, dz_se=se,
                dz_lo=dz - 1.96 * se, dz_hi=dz + 1.96 * se,
                p_ttest=float(stats.ttest_1samp(d, 0).pvalue))


# ---- polarization lean: M1-leaning minus M2-leaning, one delta per library ------------
pl = pd.read_csv(f"{RES}/polarisation_lean_library_means.csv")
pvt = pl.pivot_table(index=["dataset", "library"], columns="lean")
pol = {}
for f in PANEL:
    s = pvt[f][["M1_leaning", "M2_leaning"]].dropna()
    if len(s) < 10:
        continue
    pol[f] = dz_of((s["M1_leaning"] - s["M2_leaning"]).values)

# ---- tissue context: tumour tissue minus blood, paired by sample x compartment --------
pb = pd.read_csv(f"{RES}/pseudobulk_GSE322495_by_tissue_log2cpm.csv")
pb = pb[pb["mode"] == "high_confidence"]
pv = pb.pivot_table(index=["sample", "compartment"], columns="tissue", values=PANEL)
tis = {}
for f in PANEL:
    q = pv[f].dropna()
    if len(q) < 5:
        continue
    tis[f] = dz_of((q["tumour_tissue"] - q["blood"]).values)

# ---- regression check against the published contrast tables --------------------------
pub_p = pd.read_csv(f"{RES}/polarisation_lean_contrast.csv").set_index("feature")
pub_t = pd.read_csv(f"{RES}/GSE322495_tissue_vs_blood.csv").set_index("feature")
for f, r in pol.items():
    assert abs(r["mean_delta"] - pub_p.loc[f, "mean_delta_M1lean_minus_M2lean"]) < 1e-3, f
    assert r["k"] == pub_p.loc[f, "n_libraries"], f
for f, r in tis.items():
    assert abs(r["mean_delta"] - pub_t.loc[f, "mean_delta_tissue_minus_blood"]) < 1e-3, f
    assert r["k"] == pub_t.loc[f, "n_paired_library_compartments"], f
print(f"[check] recomputed mean deltas match the published tables "
      f"({len(pol)} polarization, {len(tis)} tissue features)")

rows = []
for f in PANEL:
    if f not in pol or f not in tis:
        continue
    a, b = pol[f], tis[f]
    rows.append(dict(
        feature=f, module=MODULE[f],
        k_polarisation=a["k"], mean_delta_polarisation_log2cpm=round(a["mean_delta"], 4),
        dz_polarisation=round(a["dz"], 4), dz_polarisation_lo=round(a["dz_lo"], 4),
        dz_polarisation_hi=round(a["dz_hi"], 4), p_polarisation=a["p_ttest"],
        k_tissue=b["k"], mean_delta_tissue_log2cpm=round(b["mean_delta"], 4),
        dz_tissue=round(b["dz"], 4), dz_tissue_lo=round(b["dz_lo"], 4),
        dz_tissue_hi=round(b["dz_hi"], 4), p_tissue=b["p_ttest"],
        abs_dz_ratio_tissue_over_polarisation=round(abs(b["dz"]) / abs(a["dz"]), 3)
        if a["dz"] and abs(a["dz"]) > 1e-9 else np.nan))
out = pd.DataFrame(rows).sort_values("dz_tissue", key=lambda s: s.abs(), ascending=False)
out.to_csv(f"{RES}/polarisation_vs_tissue_dz.csv", index=False)

n = len(out)
larger = int((out.dz_tissue.abs() > out.dz_polarisation.abs()).sum())
print(f"[out] polarisation_vs_tissue_dz.csv  {n} genes")
print(f"      median |dz| polarization {out.dz_polarisation.abs().median():.2f}, "
      f"tissue {out.dz_tissue.abs().median():.2f}")
print(f"      tissue larger in {larger}/{n} genes; "
      f"median ratio {out.abs_dz_ratio_tissue_over_polarisation.median():.2f}")
print("      polarization larger in: " + ", ".join(
    out.loc[out.dz_tissue.abs() <= out.dz_polarisation.abs(), "feature"]))
```
