## Supplementary material for "Mechanosensing machinery in human bladder tumors is a myeloid program": Analysis code: sc_common.py

```
"""Project H -- single-cell / spatial track: shared QC, compartment and immune-subset calling.

Everything downstream of this module is scanpy. Author annotations are preserved verbatim
under obs keys prefixed `author_`; marker-based calls live in `compartment` /
`immune_subset`; disagreements are recorded, never silently overridden.
"""
import os, re, json, gzip, warnings
os.environ.setdefault("NUMBA_CACHE_DIR", "/tmp/numba_cache")
os.makedirs("/tmp/numba_cache", exist_ok=True)
import numpy as np, pandas as pd, scipy.sparse as sp
import scanpy as sc
import anndata as ad

# scipy >=1.16 dropped .getnnz() from the sparse *array* classes while scanpy 1.11.5
# still calls it in neighbors/_common.py. Restore the exact removed semantics.
for _cls in (sp.csr_array, sp.csc_array, sp.coo_array):
    if not hasattr(_cls, "getnnz"):
        def _getnnz(self, axis=None, _c=_cls):
            if axis is None:
                return self.nnz
            m = self.tocsr() if _c is not sp.csr_array else self
            if axis == 1:
                return np.diff(m.indptr)
            return np.bincount(m.indices, minlength=m.shape[1])
        _cls.getnnz = _getnnz

H = "/Users/zhaoqingcong/Documents/My Mac/Documents/Stony Brook/Code/Claude/bioinfo project/H"
CACHE = H + "/数据/cache_sc"
PANEL = pd.read_csv(H + "/数据/gene_panel_v1.csv")
PANEL_SYMBOLS = list(PANEL.symbol)
PANEL_ALIASES = {r.symbol: ([r.alias] if isinstance(r.alias, str) else []) for r in PANEL.itertuples()}

# ---------------------------------------------------------------- marker sets
COMPARTMENT_MARKERS = {
    "urothelial_tumour": ["EPCAM", "KRT5", "KRT8", "KRT18", "KRT19", "KRT13", "KRT17",
                          "UPK1A", "UPK1B", "UPK2", "UPK3A", "PSCA", "CDH1", "KRT7"],
    "fibroblast_CAF":    ["COL1A1", "COL1A2", "COL3A1", "DCN", "LUM", "PDGFRA", "PDGFRB",
                          "FAP", "THY1", "ACTA2", "TAGLN", "RGS5", "MYH11", "NOTCH3"],
    "endothelial":       ["PECAM1", "VWF", "CDH5", "CLDN5", "PLVAP", "EGFL7", "RAMP2", "AQP1"],
    "myeloid":           ["LYZ", "CD68", "ITGAM", "CD14", "AIF1", "C1QA", "C1QB", "C1QC",
                          "CSF1R", "FCN1", "TYROBP", "FCER1G", "CD1C", "LILRA4"],
    "T_NK":              ["CD3D", "CD3E", "CD3G", "CD2", "TRAC", "TRBC2", "IL7R",
                          "NKG7", "GNLY", "KLRD1", "CD8A", "CCL5"],
    # secreted immunoglobulin (IGKC/IGHG1/JCHAIN) is the classic ambient-RNA offender in
    # dissociated tumour data and inflates the B score of unrelated clusters; the set is
    # restricted to lineage/membrane genes.
    "B_plasma":          ["MS4A1", "CD79A", "CD79B", "BANK1", "TNFRSF13B", "MZB1",
                          "DERL3", "TNFRSF17", "POU2AF1"],
    "mast":              ["TPSAB1", "TPSB2", "CPA3", "MS4A2", "KIT", "HPGDS"],
}
COMPARTMENTS = list(COMPARTMENT_MARKERS)

MYELOID_SUBSETS = {
    "TAM_like":   ["C1QA", "C1QB", "C1QC", "APOE", "APOC1", "TREM2", "MRC1", "SELENOP",
                   "SLC40A1", "MSR1", "CD163", "MAF"],
    "monocyte":   ["FCN1", "S100A8", "S100A9", "S100A12", "VCAN", "EREG", "LYZ", "CD300E"],
    "cDC":        ["CD1C", "FCER1A", "CLEC10A", "CLEC9A", "XCR1", "BATF3", "LAMP3", "CCR7", "FSCN1"],
    "pDC":        ["LILRA4", "IL3RA", "CLEC4C", "GZMB", "IRF7", "JCHAIN", "TCF4"],
    "neutrophil": ["FCGR3B", "CSF3R", "CXCR2", "S100A8", "SLC25A37"],
    "myeloid_proliferating": ["MKI67", "TOP2A", "STMN1", "TUBB"],
}
POLARISATION = {
    "M1_like": ["CXCL9", "CXCL10", "CXCL11", "IL1B", "TNF", "IDO1", "CD80", "CD86",
                "NOS2", "SOCS3", "STAT1", "GBP1", "IL6"],
    "M2_like": ["MRC1", "CD163", "MSR1", "STAB1", "F13A1", "SELENOP", "FOLR2",
                "CCL18", "TGFB1", "IL10", "MAF", "LYVE1"],
}
TNK_SUBSETS = {
    "CD8_effector":  ["CD8A", "CD8B", "GZMK", "GZMB", "GZMH", "PRF1", "NKG7", "IFNG", "KLRG1", "CCL4"],
    "CD8_exhausted": ["PDCD1", "HAVCR2", "LAG3", "TIGIT", "CTLA4", "TOX", "ENTPD1", "LAYN",
                      "CXCL13", "CD8A", "TNFRSF9"],
    "CD4_helper":    ["CD4", "IL7R", "CCR7", "SELL", "TCF7", "LTB", "ANXA1", "CD40LG"],
    "Treg":          ["FOXP3", "IL2RA", "IKZF2", "TNFRSF4", "TNFRSF18", "CTLA4", "BATF"],
    "NK":            ["KLRF1", "KLRD1", "NCAM1", "FCGR3A", "GNLY", "NKG7", "TYROBP",
                      "FCER1G", "KLRC1", "SPON2"],
    "T_proliferating": ["MKI67", "TOP2A", "STMN1", "TYMS"],
}

# author-label -> compartment, matched case-insensitively as a regular expression
AUTHOR_MAP = [
    (r"mast", "mast"),
    (r"plasma|b[ _-]?cell|b[ _-]?lymph|^b$|mzb1|germinal", "B_plasma"),
    (r"\bt\b|t[ _-]?cell|cd4|cd8|treg|\bnk\b|nkt|lymphocyt|tnk|\bilc\b", "T_NK"),
    (r"myeloid|macrophage|mono|dendrit|\bdc\d?\b|\bmp\d?\b|tam|neutrophil|granulocyt|"
     r"microglia|kupffer|langerhans|\bpdc\b|\bcdc\d?\b", "myeloid"),
    (r"endothel|lymphatic|vascular|\bec\b|venous|arterial|capillary", "endothelial"),
    (r"fibrobla|caf|stromal|myofibro|pericyt|smooth[ _-]?muscle|smc|vsmc|mural|schwann|"
     r"adipocyt|\bfb\d?\b", "fibroblast_CAF"),
    (r"urotheli|epitheli|tumou?r|cancer|malignant|basal|luminal|umbrella|intermediate|"
     r"krt\d|cdh12|squamous|upk", "urothelial_tumour"),
]


def map_author_label(lbl):
    if not isinstance(lbl, str) or not lbl.strip():
        return "unassigned"
    s = lbl.strip().lower()
    for pat, comp in AUTHOR_MAP:
        if re.search(pat, s):
            return comp
    return "unassigned"


# ---------------------------------------------------------------- utilities
def panel_coverage(adata):
    """Which of the 24 panel genes (incl. legacy aliases) are present in var_names."""
    present = set(map(str, adata.var_names))
    upper = {v.upper(): v for v in present}
    out = {}
    for sym in PANEL_SYMBOLS:
        cands = [sym] + PANEL_ALIASES[sym]
        hit = next((upper[c.upper()] for c in cands if c.upper() in upper), None)
        out[sym] = hit
    return out


def _score(adata, name, genes):
    g = [x for x in genes if x in adata.var_names]
    if len(g) < 2:
        adata.obs[name] = np.nan
        return 0
    sc.tl.score_genes(adata, g, score_name=name, ctrl_size=min(50, max(10, len(g) * 5)))
    return len(g)


def score_sets(adata, sets, prefix):
    used = {}
    for k, genes in sets.items():
        used[k] = _score(adata, f"{prefix}{k}", genes)
    return used


def marker_enrichment(adata, sets, cluster_key):
    """Per-cluster marker enrichment, one row per cluster and one column per signature.

    Each marker gene is standardised over *cells*, the z values are averaged within a
    signature, and the per-cluster mean of that average is the score. Scaling per gene
    (not per signature) makes signatures of different size and different absolute
    expression level comparable; scaling over cells rather than over clusters avoids
    two failure modes seen on these data -- centring across clusters inflates rare
    signatures (every cluster must top something) and simultaneously erases the
    dominant compartment of a skewed dataset, whose markers are high in nearly every
    cluster and therefore have near-zero cross-cluster z.
    """
    genes = sorted({g for v in sets.values() for g in v if g in adata.var_names})
    if not genes:
        return pd.DataFrame(), {}
    sub = adata[:, genes].X
    sub = sub.toarray() if sp.issparse(sub) else np.asarray(sub)
    sub = np.asarray(sub, dtype=np.float32)
    sd = sub.std(axis=0)
    sd[sd == 0] = np.nan
    zc = (sub - sub.mean(axis=0)) / sd
    df = pd.DataFrame(np.nan_to_num(zc), columns=genes)
    df["_cl"] = np.asarray(adata.obs[cluster_key].astype(str))
    z = df.groupby("_cl", observed=True).mean()
    out, used = {}, {}
    for k, v in sets.items():
        g = [x for x in v if x in genes]
        used[k] = len(g)
        out[k] = z[g].mean(axis=1) if g else np.nan
    return pd.DataFrame(out), used


def assign_by_cluster(adata, sets, cluster_key, out_key, unknown="unassigned",
                      min_score=0.25, min_margin=0.15):
    """Label every cell by the signature its cluster is most enriched for.

    Three outcomes, all recorded in `<out_key>_confidence`:

    * `high`                — the winning signature is clearly enriched (z >= `min_score`)
                              and clearly ahead of the runner-up (>= `min_margin`).
    * `low_margin`          — the winner is positively enriched but the win is narrow.
                              The label still stands; the flag says do not lean on it.
    * `no_marker_evidence`  — no signature is enriched above the dataset average in this
                              cluster, so the cells are left `unassigned`. This is common
                              in sorted libraries, where the dataset mean is itself the
                              sorted population, and in low-complexity clusters. Inventing
                              a label here is what produces absurdities such as a mast
                              compartment of 20 000 cells.
    """
    z, used = marker_enrichment(adata, sets, cluster_key)
    z = z.dropna(axis=1, how="all")
    if z.shape[1] == 0:
        adata.obs[out_key] = unknown
        adata.obs[out_key + "_confidence"] = unknown
        return pd.DataFrame(), used
    best = z.idxmax(axis=1).copy()
    top = z.max(axis=1)
    second = z.apply(lambda r: np.sort(r.values)[-2] if len(r) > 1 else -np.inf, axis=1)
    none = top <= 0
    narrow = (~none) & ((top < min_score) | ((top - second) < min_margin))
    best[none] = unknown
    conf = pd.Series(np.where(none, "no_marker_evidence",
                              np.where(narrow, "low_margin", "high")), index=z.index)
    cl = adata.obs[cluster_key].astype(str)
    adata.obs[out_key] = cl.map(best).fillna(unknown).astype(str)
    adata.obs[out_key + "_confidence"] = cl.map(conf).fillna("no_marker_evidence").values
    return z, used


def standard_qc(adata, sample_key, is_nucleus=False, min_genes=200, min_cells=3,
                max_pct_mt=None, doublets=True, tag="", log=None):
    """Returns (adata_filtered, qc_dict). Raw counts kept in .layers['counts']."""
    log = log if log is not None else []
    adata.var_names_make_unique()
    n0, g0 = adata.shape
    d = adata.X.data if sp.issparse(adata.X) else np.asarray(adata.X).ravel()
    samp = d[: min(len(d), 2_000_000)]
    prenorm = not np.allclose(samp % 1, 0, atol=1e-6)
    if prenorm:
        log.append(f"{tag}: submitted matrix is not integer counts (already normalised by the "
                   f"authors); normalisation and doublet detection skipped, QC metrics are "
                   f"relative not absolute")
        doublets = False
    if max_pct_mt is None:
        max_pct_mt = 5.0 if is_nucleus else 20.0
    adata.var["mt"] = adata.var_names.str.upper().str.startswith("MT-")
    adata.var["ribo"] = adata.var_names.str.upper().str.startswith(("RPS", "RPL"))
    sc.pp.calculate_qc_metrics(adata, qc_vars=["mt", "ribo"], inplace=True, log1p=False, percent_top=None)
    keep = (adata.obs.n_genes_by_counts >= min_genes) & (adata.obs.pct_counts_mt <= max_pct_mt)
    adata.obs["qc_pass"] = keep.values
    adata = adata[keep].copy()
    sc.pp.filter_genes(adata, min_cells=min_cells)
    n1, g1 = adata.shape

    adata.layers["counts"] = adata.X.copy()
    ndoub = -1
    if doublets and n1 > 500:
        try:
            bk = sample_key if (sample_key in adata.obs and adata.obs[sample_key].nunique() > 1) else None
            if bk is not None:
                vc = adata.obs[bk].value_counts()
                small = vc[vc < 50].index
                if len(small):
                    adata.obs["_scrbatch"] = adata.obs[bk].astype(str).where(
                        ~adata.obs[bk].isin(small), "_pooled_small")
                    bk = "_scrbatch"
            with warnings.catch_warnings():
                warnings.simplefilter("ignore")
                sc.pp.scrublet(adata, batch_key=bk)
            ndoub = int(adata.obs["predicted_doublet"].sum())
        except Exception as e:
            log.append(f"{tag}: scrublet failed ({type(e).__name__}: {str(e)[:120]}) - doublets not flagged")
            adata.obs["predicted_doublet"] = False
            adata.obs["doublet_score"] = np.nan
    else:
        adata.obs["predicted_doublet"] = False
        adata.obs["doublet_score"] = np.nan

    if not prenorm:
        sc.pp.normalize_total(adata, target_sum=1e4)
        sc.pp.log1p(adata)
    adata.uns["prenormalised"] = bool(prenorm)
    qc = dict(prenormalised_submission=bool(prenorm),
              n_cells_pre=int(n0), n_genes_pre=int(g0), n_cells_post=int(n1), n_genes_post=int(g1),
              min_genes=min_genes, max_pct_mt=max_pct_mt, n_doublets_flagged=ndoub,
              median_genes=float(np.median(adata.obs.n_genes_by_counts)),
              median_counts=float(np.median(adata.obs.total_counts)),
              median_pct_mt=float(np.median(adata.obs.pct_counts_mt)))
    return adata, qc


def cluster(adata, key="leiden", res=1.0, n_top=2000, batch_key=None, seed=0):
    adata.raw = adata
    sc.pp.highly_variable_genes(adata, n_top_genes=n_top, batch_key=batch_key, flavor="seurat")
    hv = adata[:, adata.var.highly_variable].copy()
    if hv.n_obs <= 150_000:                      # z-scoring densifies; skip it on huge objects
        sc.pp.scale(hv, max_value=10)
    sc.tl.pca(hv, n_comps=min(50, hv.shape[1] - 1, hv.shape[0] - 1), svd_solver="arpack", random_state=seed)
    adata.obsm["X_pca"] = hv.obsm["X_pca"]
    sc.pp.neighbors(adata, n_neighbors=15, n_pcs=min(40, adata.obsm["X_pca"].shape[1]), random_state=seed)
    sc.tl.leiden(adata, resolution=res, key_added=key, flavor="igraph", n_iterations=2,
                 directed=False, random_state=seed)
    del hv
    return adata


def compartment_call(adata, cluster_key="leiden"):
    score_sets(adata, COMPARTMENT_MARKERS, "score_comp_")   # kept in obs for downstream use
    keys = [f"score_comp_{k}" for k in COMPARTMENTS]
    z, used = assign_by_cluster(adata, COMPARTMENT_MARKERS, cluster_key, "compartment")
    # per-cell argmax as a second, cluster-free view
    arr = adata.obs[keys].to_numpy(dtype=float)
    ok = ~np.all(np.isnan(arr), axis=1)
    cell = np.array(["unassigned"] * adata.n_obs, dtype=object)
    if ok.any():
        cell[ok] = np.array(COMPARTMENTS)[np.nanargmax(arr[ok], axis=1)]
    adata.obs["compartment_cellwise"] = pd.Categorical(cell)
    adata.obs["compartment"] = pd.Categorical(adata.obs["compartment"])
    return used, z


def agreement(adata, author_col):
    """Cross-tab author-derived compartment vs marker compartment; returns (rate, table)."""
    if author_col is None or author_col not in adata.obs:
        return None, None
    a = adata.obs[author_col].map(map_author_label)
    adata.obs["author_compartment"] = pd.Categorical(a)
    m = adata.obs["compartment"].astype(str)
    ok = a != "unassigned"
    rate = float((a[ok] == m[ok]).mean()) if ok.sum() else float("nan")
    tab = pd.crosstab(a[ok], m[ok])
    adata.obs["author_marker_agree"] = pd.Categorical(
        np.where(~ok, "author_unmapped", np.where(a == m, "agree", "disagree")))
    return rate, tab


def immune_subsets(adata, log=None, seed=0):
    """Subcluster myeloid and T/NK in place; writes obs['immune_subset'] and polarisation scores."""
    log = log if log is not None else []
    adata.obs["immune_subset"] = "non_immune"
    info = {}
    for comp, sets, res in (("myeloid", MYELOID_SUBSETS, 1.0), ("T_NK", TNK_SUBSETS, 1.0)):
        idx = adata.obs_names[adata.obs["compartment"].astype(str) == comp]
        if len(idx) < 100:
            log.append(f"{comp}: only {len(idx)} cells - not subclustered")
            info[comp] = dict(n=len(idx), subclustered=False)
            continue
        sub = adata[idx].copy()
        if not adata.uns.get("prenormalised", False):
            sub.X = sub.layers["counts"].copy()
            sc.pp.normalize_total(sub, target_sum=1e4); sc.pp.log1p(sub)
        try:
            cluster(sub, key="subleiden", res=res, n_top=1500, seed=seed)
        except Exception as e:
            log.append(f"{comp}: subclustering failed ({str(e)[:100]})")
            info[comp] = dict(n=len(idx), subclustered=False)
            continue
        score_sets(sub, sets, "score_sub_")
        zsub, used = assign_by_cluster(sub, sets, "subleiden", "immune_subset")
        zsub.to_csv(f"{CACHE}/_qc/{adata.uns.get('gse','ds')}_{comp}_subset_enrichment.csv")
        if comp == "myeloid":
            score_sets(sub, POLARISATION, "score_")
            for k in POLARISATION:
                adata.obs.loc[idx, f"score_{k}"] = sub.obs[f"score_{k}"].values
            lean = sub.obs["score_M1_like"] - sub.obs["score_M2_like"]
            adata.obs.loc[idx, "polarisation_lean"] = np.where(
                lean.isna(), "NA", np.where(lean > 0.05, "M1_leaning",
                                            np.where(lean < -0.05, "M2_leaning", "intermediate")))
        adata.obs.loc[idx, "immune_subset"] = sub.obs["immune_subset"].values
        adata.obs.loc[idx, "immune_subcluster"] = comp + "_" + sub.obs["subleiden"].astype(str)
        info[comp] = dict(n=len(idx), subclustered=True,
                          n_clusters=int(sub.obs["subleiden"].nunique()),
                          markers_used={k: int(v) for k, v in used.items()},
                          counts={k: int(v) for k, v in sub.obs["immune_subset"].value_counts().items()})
        del sub
    adata.obs["immune_subset"] = pd.Categorical(adata.obs["immune_subset"])
    return info


def finalize(adata, out_h5ad, meta):
    for c in adata.obs.columns:
        if adata.obs[c].dtype == object:
            adata.obs[c] = adata.obs[c].astype(str)
    adata.uns["projectH"] = json.dumps(meta, default=str)
    adata.write_h5ad(out_h5ad, compression="gzip")
    return os.path.getsize(out_h5ad)
```
