## Supplementary material for "Mechanosensing machinery in human bladder tumors is a myeloid program": Analysis code: sc_export_seurat.R

```
#!/usr/bin/env Rscript
# Project H / track "single-cell & spatial"
# Export a Seurat .rds (v3 or v5) to a language-neutral bundle that scanpy can read:
#   matrix.mtx(.gz)  barcodes.tsv  features.tsv  cell_meta.csv  reductions_*.csv  slots.txt
# Usage: Rscript sc_export_seurat.R <in.rds|in.rds.gz> <outdir>
suppressPackageStartupMessages({library(Seurat); library(SeuratObject); library(Matrix)})
args <- commandArgs(trailingOnly = TRUE)
inp <- args[1]; outdir <- args[2]
dir.create(outdir, recursive = TRUE, showWarnings = FALSE)

cat("[read]", inp, "\n"); flush.console()
# Some GEO submissions are double-gzipped (the HTTP layer adds a second gzip wrapper).
read_any <- function(p) {
  r <- try(readRDS(p), silent = TRUE)
  if (!inherits(r, "try-error")) return(r)
  cat("[note] not a plain RDS; peeling one gzip layer\n"); flush.console()
  tmp <- tempfile(fileext = ".rds")
  con <- gzfile(p, "rb"); out <- file(tmp, "wb")
  repeat { b <- readBin(con, "raw", 2e7); if (!length(b)) break; writeBin(b, out) }
  close(con); close(out)
  r <- readRDS(tmp); unlink(tmp); r
}
obj <- read_any(inp)
cat("[class]", class(obj)[1], "\n")
if (!inherits(obj, "Seurat")) {
  # some submissions wrap the object in a list
  if (is.list(obj)) { k <- which(sapply(obj, function(x) inherits(x, "Seurat")))[1]
                      cat("[note] list input; taking element", k, "\n"); obj <- obj[[k]] }
}
stopifnot(inherits(obj, "Seurat"))

assays <- Assays(obj)
cat("[assays]", paste(assays, collapse = ","), "\n")
# prefer a gene-expression assay carrying raw counts
pref <- c("RNA", "originalexp", "Spatial", "SCT", "integrated")
use <- intersect(pref, assays); use <- if (length(use)) use[1] else assays[1]
cat("[use_assay]", use, "\n")
a <- obj[[use]]

getcounts <- function(a) {
  if (inherits(a, "Assay5")) {
    lay <- SeuratObject::Layers(a)
    cat("[layers]", paste(lay, collapse = ","), "\n")
    cl <- grep("^counts", lay, value = TRUE)
    if (length(cl) == 0) cl <- grep("^data", lay, value = TRUE)
    if (length(cl) == 1) return(list(m = SeuratObject::LayerData(a, cl), what = cl))
    # several per-sample layers -> join
    m <- SeuratObject::LayerData(a, cl[1])
    for (i in seq_along(cl)[-1]) {
      mi <- SeuratObject::LayerData(a, cl[i])
      g <- union(rownames(m), rownames(mi))
      pad <- function(x) { miss <- setdiff(g, rownames(x))
        if (length(miss)) { z <- Matrix(0, nrow = length(miss), ncol = ncol(x), sparse = TRUE)
                            rownames(z) <- miss; colnames(z) <- colnames(x); x <- rbind(x, z) }
        x[g, , drop = FALSE] }
      m <- cbind(pad(m), pad(mi))
    }
    return(list(m = m, what = paste(cl, collapse = "+")))
  }
  if (length(slot(a, "counts")) > 0 && nrow(slot(a, "counts")) > 0)
    return(list(m = slot(a, "counts"), what = "counts"))
  list(m = slot(a, "data"), what = "data")
}
cc <- getcounts(a); m <- cc$m
cat("[matrix]", cc$what, nrow(m), "x", ncol(m), "\n"); flush.console()
m <- as(as(m, "CsparseMatrix"), "generalMatrix")

# Pull everything we need out of the Seurat object, then drop it before writing:
# these submissions can be 30 GB in memory and the write itself needs headroom.
md <- obj@meta.data
md <- md[colnames(m), , drop = FALSE]
md[] <- lapply(md, function(x) if (is.factor(x)) as.character(x) else x)
idn <- Idents(obj); idv <- as.character(idn)[match(colnames(m), names(idn))]
idlev <- utils::head(levels(idn), 200)
rednames <- Reductions(obj)
embs <- list()
for (rd in rednames) { e <- Embeddings(obj, rd)
  if (nrow(e) == ncol(m)) embs[[rd]] <- e[colnames(m), , drop = FALSE] }
rm(obj, a); invisible(gc())
cat("[freed seurat object]\n"); flush.console()

Matrix::writeMM(m, file.path(outdir, "matrix.mtx"))
writeLines(colnames(m), file.path(outdir, "barcodes.tsv"))
writeLines(rownames(m), file.path(outdir, "features.tsv"))

write.csv(md, file.path(outdir, "cell_meta.csv"), row.names = TRUE)
cat("[meta_cols]", paste(colnames(md), collapse = "|"), "\n")

for (rd in names(embs))
  write.csv(embs[[rd]], file.path(outdir, paste0("reduction_", rd, ".csv")), row.names = TRUE)

writeLines(c(paste("assay_used", cc$what), paste("assays", paste(assays, collapse = ",")),
             paste("reductions", paste(rednames, collapse = ",")),
             paste("ncell", ncol(m)), paste("ngene", nrow(m)),
             paste("default_ident_levels", paste(idlev, collapse = "|"))),
           file.path(outdir, "slots.txt"))
# Idents as an extra column (often the published cluster label)
write.csv(data.frame(cell = colnames(m), ident = idv),
          file.path(outdir, "idents.csv"), row.names = FALSE)
cat("[done]\n")
```
