## Supplementary material for "Mechanosensing machinery in human bladder tumors is a myeloid program": Analysis code: sc_load.py

```
"""Project H -- loaders that turn each cached GEO submission into a raw-count AnnData.

Contract for every loader: X = raw counts (CSR float32), var_names = gene symbols,
obs['sample'] = library/GSM identifier, author annotation columns prefixed `author_`.
"""
import os, re, glob, gzip, shutil, io, json
import numpy as np, pandas as pd, scipy.sparse as sp
import anndata as ad
import scanpy as sc

H = "/Users/zhaoqingcong/Documents/My Mac/Documents/Stony Brook/Code/Claude/bioinfo project/H"
C = H + "/数据/cache_sc"
TMP = C + "/_tmp"
os.makedirs(TMP, exist_ok=True)
GEO = "https://ftp.ncbi.nlm.nih.gov/geo/series/{p}nnn/{g}/suppl/"
SKIPPED = []   # files that could not be parsed (recorded, never silently dropped)


def _gunzip(src, dst=None):
    dst = dst or os.path.join(TMP, os.path.basename(src)[:-3])
    if not os.path.exists(dst) or os.path.getsize(dst) == 0:
        with gzip.open(src, "rb") as i, open(dst, "wb") as o:
            shutil.copyfileobj(i, o, 1 << 22)
    return dst


def _read_tsv_col(path, ncol_expected):
    """Read a cellranger-style tsv that may carry a header row and CRLF line endings."""
    v = pd.read_csv(path, header=None, sep="\t", dtype=str)
    v = v.apply(lambda s: s.str.replace("\r", "", regex=False))
    col = v[1] if v.shape[1] > 1 else v[0]
    col = col.astype(str).values
    if len(col) == ncol_expected + 1 and str(col[0]).lower() in ("features", "barcodes", "genes", "x"):
        col = col[1:]
    return col


def _read_mtx_trio(mtx, bar, feat, sample, prefilter_min_genes=200):
    X = sc.read_mtx(mtx).X                      # features x cells as stored by cellranger
    ng, nc = X.shape
    b = _read_tsv_col(bar, nc)
    genes = _read_tsv_col(feat, ng)
    if X.shape == (len(genes), len(b)):
        X = X.T
    elif X.shape == (len(b), len(genes)):
        pass
    else:
        b2 = _read_tsv_col(bar, ng); g2 = _read_tsv_col(feat, nc)
        if X.shape == (len(g2), len(b2)):
            X, genes, b = X.T, g2, b2
        else:
            raise ValueError(f"shape {X.shape} vs {len(b)} cells / {len(genes)} genes in {mtx}")
    X = sp.csr_matrix(X, dtype=np.float32)
    if prefilter_min_genes and X.shape[0] > 50_000:      # unfiltered droplet matrix
        keep = np.asarray((X > 0).sum(axis=1)).ravel() >= prefilter_min_genes
        X, b = X[keep], np.asarray(b)[keep]
    a = ad.AnnData(X)
    a.obs_names = [f"{sample}|{x}" for x in b]
    a.var_names = genes
    a.obs["sample"] = sample
    a.var_names_make_unique()
    return a


def _concat(parts, label="sample"):
    out = ad.concat(parts, join="outer", label=None, index_unique=None, fill_value=0)
    out.X = sp.csr_matrix(out.X, dtype=np.float32)
    return out


# ------------------------------------------------------------------ loaders
def load_GSE169379():
    """snRNA, MIBC + non-tumour bladder; author h5ad with celltype / subtype columns."""
    a1 = ad.read_h5ad(_gunzip(f"{C}/GSE169379/GSE169379_MIBC_snSeq.h5ad.gz"))
    a2 = ad.read_h5ad(_gunzip(f"{C}/GSE169379/GSE169379_non_tumor_snSeq.h5ad.gz"))
    for a, tis in ((a1, "MIBC_tumour"), (a2, "non_tumour")):
        a.obs["tissue_group"] = tis
    a1.obs["author_celltype"] = a1.obs["subtype"].astype(str)
    a1.obs["author_celltype_coarse"] = a1.obs["celltype"].astype(str)
    a1.obs["author_initial_celltype"] = a1.obs["initial_celltype"].astype(str)
    a1.obs["sample"] = a1.obs["Patient"].astype(str)
    a2.obs["author_celltype"] = a2.obs["SubType_Normal"].astype(str)
    a2.obs["author_celltype_coarse"] = a2.obs["SubType_Normal"].astype(str)
    a2.obs["sample"] = "normal_" + a2.obs["batch"].astype(str)
    keep = ["sample", "tissue_group", "author_celltype", "author_celltype_coarse", "batch"]
    for a in (a1, a2):
        a.obs = a.obs[[c for c in keep if c in a.obs] +
                      [c for c in a.obs.columns if c in ("Patient", "author_initial_celltype", "hash_ID")]]
        a.obs_names = a.obs["sample"].astype(str) + "|" + a.obs_names
    out = _concat([a1, a2])
    out.obs_names_make_unique()
    return out, dict(modality="snRNA", is_nucleus=True, author_col="author_celltype",
                     source=GEO.format(p="GSE169", g="GSE169379"),
                     files="GSE169379_MIBC_snSeq.h5ad.gz + GSE169379_non_tumor_snSeq.h5ad.gz")


def load_GSE171351():
    """Visium MIBC, 4 sections, author-combined h5ad with spot coordinates."""
    a = ad.read_h5ad(_gunzip(f"{C}/GSE171351/GSE171351_combined_visium.h5ad.gz"))
    a.obs["sample"] = a.obs["sampleID"].astype(str)
    a.obs_names = a.obs["sample"].astype(str) + "|" + a.obs_names
    a.obs = a.obs[["sample", "Patient", "in_tissue", "array_row", "array_col"]]
    a.X = sp.csr_matrix(a.X, dtype=np.float32)
    return a, dict(modality="spatial_visium", is_nucleus=False, author_col=None,
                   source=GEO.format(p="GSE171", g="GSE171351"),
                   files="GSE171351_combined_visium.h5ad.gz")


def load_GSE211388():
    """scRNA CD45+/- sorted bladder cancer; dense text matrix + author cluster table."""
    ci = pd.read_csv(f"{C}/GSE211388/GSE211388_cell_info.txt.gz", sep="\t", index_col=0,
                     encoding="latin-1")
    mtx = _gunzip(f"{C}/GSE211388/GSE211388_count_matrix.txt.gz")
    df = pd.read_csv(mtx, sep="\t", index_col=0)
    X = sp.csr_matrix(df.T.values.astype(np.float32))
    a = ad.AnnData(X)
    a.obs_names = df.columns.astype(str)
    a.var_names = df.index.astype(str)
    del df
    ci = ci.reindex(a.obs_names)
    a.obs["sample"] = ci["sample"].astype(str).values
    a.obs["author_celltype"] = ci["minorcluster"].astype(str).values
    a.obs["author_celltype_coarse"] = ci["majorcluster"].astype(str).values
    a.var_names_make_unique()
    return a, dict(modality="scRNA", is_nucleus=False, author_col="author_celltype",
                   source=GEO.format(p="GSE211", g="GSE211388"),
                   files="GSE211388_count_matrix.txt.gz + cell_info + gene_info")


def load_GSE222315():
    """scRNA BCa/NAT pairs; per-sample dense tables with GeneID + Name header."""
    parts = []
    for f in sorted(glob.glob(f"{C}/GSE222315/*_expression.*.gz")):
        s = re.sub(r"_expression\..*$", "", os.path.basename(f))
        df = pd.read_csv(f, sep="\t", index_col=0, low_memory=False)
        name = df.pop("Name").astype(str)
        X = sp.csr_matrix(df.T.values.astype(np.float32))
        a = ad.AnnData(X)
        a.obs_names = [f"{s}|{c}" for c in df.columns]
        a.var_names = name.values
        a.obs["sample"] = s
        a.var_names_make_unique()
        parts.append(a)
        del df
    out = _concat(parts)
    out.obs["tissue_group"] = np.where(out.obs["sample"].str.contains("NAT"), "adjacent_normal", "tumour")
    return out, dict(modality="scRNA", is_nucleus=False, author_col=None,
                     source=GEO.format(p="GSE222", g="GSE222315"),
                     files=f"{len(parts)} per-sample *_expression.(txt|xls).gz")


def _mtx_dataset(gse, bar_suf="barcodes.tsv.gz",
                 feat_suf=("features.tsv.gz", "genes.tsv.gz"), mtx_suf="matrix.mtx.gz"):
    parts = []
    mtxs = sorted(glob.glob(f"{C}/{gse}/*{mtx_suf}"))
    for m in mtxs:
        stem = m[: -len(mtx_suf)]
        b = stem + bar_suf
        f = next((stem + s for s in feat_suf if os.path.exists(stem + s)), None)
        if not (os.path.exists(b) and f):
            continue
        s = re.sub(r"_$", "", os.path.basename(stem))
        try:
            parts.append(_read_mtx_trio(m, b, f, s))
        except Exception as e:
            SKIPPED.append(f"{gse}/{os.path.basename(m)}: {type(e).__name__}: {str(e)[:120]}")
    out = _concat(parts)
    return out, len(parts)


def load_GSE270296():
    """snRNA bladder cancer, 14 libraries (per-sample cellranger output;
    the 19 GB author-integrated Seurat object is not loadable on this machine)."""
    out, n = _mtx_dataset("GSE270296")
    return out, dict(modality="snRNA", is_nucleus=True, author_col=None,
                     source=GEO.format(p="GSE270", g="GSE270296"),
                     files=f"{n} per-sample cellranger trios (integrated .rds skipped, 19 GB)")


def load_GSE277524():
    out, n = _mtx_dataset("GSE277524")
    return out, dict(modality="scRNA", is_nucleus=False, author_col=None,
                     source=GEO.format(p="GSE277", g="GSE277524"),
                     files=f"{n} per-sample cellranger trios")


def load_GSE293860():
    out, n = _mtx_dataset("GSE293860")
    return out, dict(modality="scRNA", is_nucleus=False, author_col=None,
                     source=GEO.format(p="GSE293", g="GSE293860"),
                     files=f"{n} per-library cellranger trios (GEX only; TCR csv not loaded)")


def _normal_consortium(gse, metafile):
    out, n = _mtx_dataset(gse)
    md = pd.read_csv(f"{C}/{gse}/{metafile}")
    # barcodes.tsv carries the post-integration form, e.g. 'AAACGCTCAAATGCTC-1_1'
    md["join"] = (md["Orig.Ident"].astype(str) + "|" +
                  md["Original_Barcodes_Post-Integration"].astype(str))
    # obs_names are '<GSM>_<Library>|<barcode>'
    simple = out.obs_names.str.replace(r"^GSM\d+_", "", regex=True)
    lut = md.drop_duplicates("join").set_index("join")[["Cell_Type", "Cell_Type_Final"]]
    hit = lut.reindex(simple)
    out.obs["author_celltype"] = hit["Cell_Type_Final"].fillna("unannotated").values
    out.obs["author_celltype_coarse"] = hit["Cell_Type"].fillna("unannotated").values
    return out, n, float((hit["Cell_Type_Final"].notna()).mean())


def load_GSE270225():
    out, n, cov = _normal_consortium("GSE270225", "GSE270225_MultiDonor_AllNuc_All_Cell_Types_Barcodes_Metadata.csv.gz")
    return out, dict(modality="snRNA", is_nucleus=True, author_col="author_celltype",
                     source=GEO.format(p="GSE270", g="GSE270225"),
                     files=f"{n} per-sample trios + author barcode metadata (matched {cov:.1%})")


def load_GSE270224():
    out, n, cov = _normal_consortium("GSE270224", "GSE270224_MultiDonor_AllNuc_All_Cell_Types_Barcodes_Metadata.csv.gz")
    return out, dict(modality="snRNA", is_nucleus=True, author_col="author_celltype",
                     source=GEO.format(p="GSE270", g="GSE270224"),
                     files=f"{n} per-sample trios + author barcode metadata (matched {cov:.1%})")


def load_GSE267964():
    """Normal bladder scRNA/snRNA, per-sample matrices already split into
    immune / stromal / urothelial compartments by the authors."""
    parts = []
    for m in sorted(glob.glob(f"{C}/GSE267964/*matrix.mtx.gz")):
        stem = m[: -len("matrix.mtx.gz")]
        b, f = stem + "barcodes.tsv.gz", stem + "features.tsv.gz"
        if not (os.path.exists(b) and os.path.exists(f)):
            continue
        s = re.sub(r"_$", "", os.path.basename(stem))
        a = _read_mtx_trio(m, b, f, s)
        a.obs["author_compartment_file"] = re.search(r"_(immune|stromal|urothelial)$", s).group(1)
        a.obs["library"] = re.sub(r"^GSM\d+_", "", re.sub(r"_(immune|stromal|urothelial)$", "", s))
        parts.append(a)
    out = _concat(parts)
    # The submitted *_metadata.tsv.gz tables have their `cell_type` column populated with
    # the sample identity, not a cell type -- unusable. The authors' own annotation that
    # survives is the three-way compartment split encoded in the matrix file names.
    comp2lab = {"immune": "Immune", "stromal": "Stromal", "urothelial": "Urothelial"}
    out.obs["author_celltype"] = out.obs["author_compartment_file"].map(comp2lab).values
    out.obs["author_celltype_coarse"] = out.obs["author_celltype"]
    out.obs["sample"] = out.obs["library"].astype(str)
    return out, dict(modality="scRNA+snRNA", is_nucleus=False, author_col="author_celltype",
                     author_column_name="compartment encoded in matrix file name",
                     source=GEO.format(p="GSE267", g="GSE267964"),
                     files=f"{len(parts)} compartment-split trios; submitted cell_type column "
                           f"is mis-populated with sample identity and was not used")


def load_GSE293189():
    """Seq-Well S^3 digital gene-expression tables, one per library."""
    parts = []
    for f in sorted(glob.glob(f"{C}/GSE293189/*_dge.txt.gz")):
        s = re.sub(r"_dge\.txt\.gz$", "", os.path.basename(f))
        df = pd.read_csv(f, sep="\t", index_col=0, low_memory=False)
        if df.shape[1] < 20:
            continue
        a = ad.AnnData(sp.csr_matrix(df.T.values.astype(np.float32)))
        a.obs_names = [f"{s}|{c}" for c in df.columns]
        a.var_names = df.index.astype(str)
        a.obs["sample"] = s
        a.var_names_make_unique()
        parts.append(a)
        del df
    out = _concat(parts)
    return out, dict(modality="scRNA_SeqWell", is_nucleus=False, author_col=None,
                     source=GEO.format(p="GSE293", g="GSE293189"),
                     files=f"{len(parts)} per-library dge.txt.gz")


def load_GSE322495():
    """BD Rhapsody, 21 libraries, each a per-sample Seurat .rds exported by
    脚本/sc_export_seurat.R; tissue vs blood is encoded by the BD sample tag."""
    import scipy.io as sio
    tags = pd.read_csv(f"{C}/GSE322495/GSE322495_sample_tag_info.txt.gz", sep="\t")
    tags.columns = [c.strip().replace("\r", "") for c in tags.columns]
    for c in tags.columns:
        tags[c] = tags[c].astype(str).str.replace("\r", "", regex=False)
    tis = dict(zip(tags["Accession_number"], tags["Tissue_sample_tag"]))
    blo = dict(zip(tags["Accession_number"], tags["Blood_sample_tag"]))
    parts = []
    for d in sorted(glob.glob(f"{C}/_rexport/GSE322495/*/")):
        if not os.path.exists(d + "slots.txt"):
            continue
        s = os.path.basename(d.rstrip("/"))
        gsm = s.split("_")[0]
        X = sio.mmread(d + "matrix.mtx").tocsr()
        bar = pd.read_csv(d + "barcodes.tsv", header=None, dtype=str)[0].values
        feat = pd.read_csv(d + "features.tsv", header=None, dtype=str)[0].values
        a = ad.AnnData(sp.csr_matrix(X.T, dtype=np.float32))
        a.obs_names = [f"{gsm}|{b}" for b in bar]
        a.var_names = feat
        md = pd.read_csv(d + "cell_meta.csv", index_col=0, low_memory=False)
        md.index = [f"{gsm}|{i}" for i in md.index.astype(str)]
        md = md.reindex(a.obs_names)
        a.obs["sample"] = gsm
        ctcol = next((c for c in ("Cell_Type_Experimental", "Cell_Type", "cell_type")
                      if c in md.columns), None)
        a.obs["author_celltype"] = (md[ctcol].astype(str).values if ctcol else "unannotated")
        a.obs["author_celltype_coarse"] = a.obs["author_celltype"]
        if "Sample_Tag" in md.columns:
            st = md["Sample_Tag"].astype(str).values
            a.obs["tissue_group"] = np.where(st == tis.get(gsm, "?"), "tumour_tissue",
                                     np.where(st == blo.get(gsm, "?"), "blood", "undetermined"))
        else:
            st = np.array(["unknown"] * a.n_obs)
            a.obs["tissue_group"] = "undetermined"
            SKIPPED.append(f"GSE322495/{gsm}: no Sample_Tag column; tissue vs blood undetermined "
                           f"(meta columns: {','.join(map(str, md.columns))})")
        a.obs["sample_tag"] = st
        a.var_names_make_unique()
        parts.append(a)
    out = _concat(parts)
    return out, dict(modality="scRNA_BD_Rhapsody", is_nucleus=False, author_col="author_celltype",
                     author_column_name="Cell_Type_Experimental",
                     source=GEO.format(p="GSE322", g="GSE322495"),
                     files=f"{len(parts)} per-sample Seurat .rds exported via sc_export_seurat.R")


def load_GSE269877(arm="both"):
    """BCG-naive vs BCG-recurrent NMIBC scRNA; two series-level Seurat objects.
    The author cell-type label lives in meta.data$cell.names."""
    import scipy.io as sio
    parts = []
    used = []
    for tag, d in (("normal", f"{C}/_rexport/GSE269877_normal/"),
                   ("cancer", f"{C}/_rexport/GSE269877_cancer/")):
        if arm != "both" and arm != tag:
            continue
        if not os.path.exists(d + "slots.txt"):
            continue
        X = sio.mmread(d + "matrix.mtx").tocsr()
        bar = pd.read_csv(d + "barcodes.tsv", header=None, dtype=str)[0].values
        feat = pd.read_csv(d + "features.tsv", header=None, dtype=str)[0].values
        a = ad.AnnData(sp.csr_matrix(X.T, dtype=np.float32))
        a.obs_names = [f"{tag}|{b}" for b in bar]
        a.var_names = feat
        md = pd.read_csv(d + "cell_meta.csv", index_col=0, low_memory=False)
        md.index = [f"{tag}|{i}" for i in md.index.astype(str)]
        md = md.reindex(a.obs_names)
        a.obs["sample"] = md["orig.ident"].astype(str).values
        ctcol = next((c for c in ("cell.names", "celltype", "cell_type", "Cell_Type")
                      if c in md.columns), None)
        a.obs["author_celltype"] = (md[ctcol].astype(str).values if ctcol else "unannotated")
        a.obs["author_celltype_coarse"] = a.obs["author_celltype"]
        a.obs["tissue_group"] = "normal_bladder" if tag == "normal" else "NMIBC_tumour"
        # BCG arm and clinical annotation shipped with the cancer object
        for c in ("Tumor.Category", "Groups", "Grade", "Sex", "Age", "Patient",
                  "low_res_compartment", "is_doublet_or_low_quality_cell"):
            if c in md.columns:
                a.obs["meta_" + c.replace(".", "_")] = md[c].astype(str).values
        if "Tumor.Category" in md.columns:
            a.obs["bcg_arm"] = md["Tumor.Category"].astype(str).values
        else:
            a.obs["bcg_arm"] = "normal_bladder"
        if "low_res_compartment" in md.columns:
            a.obs["author_celltype_coarse"] = md["low_res_compartment"].astype(str).values
        a.var_names_make_unique()
        parts.append(a); used.append(tag)
    out = _concat(parts)
    return out, dict(modality="scRNA", is_nucleus=False, author_col="author_celltype",
                     author_column_name="cell.names",
                     source=GEO.format(p="GSE269", g="GSE269877"),
                     files=f"series-level Seurat objects exported via sc_export_seurat.R: {','.join(used)}")


def load_seurat_export(gse, outdir, author_candidates, sample_from=None, modality="scRNA",
                       is_nucleus=False, files="", extra=None):
    """Build AnnData from the bundle written by 脚本/sc_export_seurat.R."""
    import scipy.io as sio
    X = sio.mmread(os.path.join(outdir, "matrix.mtx")).tocsc()
    bar = pd.read_csv(os.path.join(outdir, "barcodes.tsv"), header=None)[0].astype(str).values
    feat = pd.read_csv(os.path.join(outdir, "features.tsv"), header=None)[0].astype(str).values
    a = ad.AnnData(sp.csr_matrix(X.T, dtype=np.float32))
    a.obs_names = bar
    a.var_names = feat
    md = pd.read_csv(os.path.join(outdir, "cell_meta.csv"), index_col=0, low_memory=False)
    md.index = md.index.astype(str)
    md = md.reindex(a.obs_names)
    for c in md.columns:
        a.obs["meta_" + c] = md[c].astype(str).values
    idp = os.path.join(outdir, "idents.csv")
    if os.path.exists(idp):
        idf = pd.read_csv(idp).set_index("cell")["ident"]
        a.obs["meta_Idents"] = idf.reindex(a.obs_names).astype(str).values
    chosen = next((c for c in author_candidates if "meta_" + c in a.obs), None)
    a.obs["author_celltype"] = a.obs["meta_" + chosen].astype(str) if chosen else "unannotated"
    a.obs["author_celltype_coarse"] = a.obs["author_celltype"]
    if sample_from and "meta_" + sample_from in a.obs:
        a.obs["sample"] = a.obs["meta_" + sample_from].astype(str)
    else:
        a.obs["sample"] = a.obs_names.str.split("|").str[0]
    a.var_names_make_unique()
    if extra:
        for k, v in extra.items():
            a.obs[k] = v
    return a, dict(modality=modality, is_nucleus=is_nucleus,
                   author_col="author_celltype" if chosen else None,
                   author_column_name=chosen,
                   source=GEO.format(p=gse[:6], g=gse), files=files)
```
