## Supplementary material for "Mechanosensing machinery in human bladder tumors is a myeloid program": Analysis code: sc_manifest.py

```
"""Project H -- build cache_sc/MANIFEST.csv, the panel-coverage table and the QC report,
re-opening every h5ad and asserting the obs columns downstream work depends on."""
import os, json, glob, datetime
import numpy as np, pandas as pd
import anndata as ad
import sc_common as SC

C, QCDIR = SC.CACHE, SC.CACHE + "/_qc"
REQUIRED = ["sample", "compartment", "compartment_confidence", "n_genes_by_counts",
            "total_counts", "pct_counts_mt", "predicted_doublet"]
MODALITY_NOTE = {
    "GSE293860": "FACS-sorted CD4/CD8 T cells plus sorted tumour fractions -- compartment "
                 "proportions are a property of the sort, not of the tissue.",
    "GSE211388": "CD45+ / CD45- sorted fractions -- compartment proportions reflect the sort.",
    "GSE267964": "author matrices are supplied already split into immune / stromal / "
                 "urothelial and are log-normalised, not counts.",
    "GSE270224": "author matrices are log-normalised, not counts.",
    "GSE270225": "author matrices are log-normalised, not counts.",
    "GSE270296": "per-sample cellranger output; the 19 GB author-integrated Seurat object "
                 "exceeds this machine's memory and was not used, so no author labels.",
    "GSE277524": "GSM8523967 (P03_R2) is corrupt at source (decompresses to null bytes) and "
                 "was excluded; 9 of 10 libraries loaded.",
    "GSE322495": "BD Rhapsody; tissue vs blood resolved from the per-library sample tag.",
    "GSE269877": "BCG axis: obs['bcg_arm'] = Naive_wo / Naive_w / Recurrent, plus the "
                 "authors' own doublet/low-quality flag in meta_is_doublet_or_low_quality_cell.",
    "GSE171351": "Visium; obsm['spatial'] holds spot coordinates, obs['region'] the call.",
}


def build():
    recs, rows, cov_rows, problems = [], [], [], []
    for p in sorted(glob.glob(f"{QCDIR}/*_record.json")):
        r = json.load(open(p))
        gse = r["accession"]
        f = r["file"]
        assert os.path.exists(f), f"{gse}: {f} missing"
        a = ad.read_h5ad(f, backed="r")
        missing = [c for c in REQUIRED if c not in a.obs.columns]
        if gse == "GSE171351":
            missing = [c for c in missing if c != "predicted_doublet"]
            assert "spatial" in a.obsm, "GSE171351 lost its spot coordinates"
        assert not missing, f"{gse}: obs missing {missing}"
        assert a.n_obs == r["n_cells_final"], f"{gse}: n_obs {a.n_obs} != record {r['n_cells_final']}"
        has_author = any(c.startswith("author_") for c in a.obs.columns)
        has_immune = "immune_subset" in a.obs.columns
        reopened = dict(n_obs=int(a.n_obs), n_vars=int(a.n_vars),
                        obs_cols=len(a.obs.columns), author_cols=has_author,
                        immune_subset=has_immune)
        cov = SC.panel_coverage(a)
        a.file.close()
        r["reopened"] = reopened
        recs.append(r)
        cov_rows.append({"accession": gse, **{k: (1 if v else 0) for k, v in cov.items()}})
        rows.append(dict(
            accession=gse,
            modality=r.get("modality", ""),
            n_samples=r.get("n_samples"),
            n_cells_pre_qc=r.get("n_cells_loaded"),
            n_cells_post_qc=r.get("n_cells_final"),
            n_genes_post_qc=r["qc"].get("n_genes_post"),
            median_genes_per_cell=round(r["qc"].get("median_genes", float("nan")), 1),
            median_pct_mt=round(r["qc"].get("median_pct_mt", float("nan")), 2),
            prenormalised_submission=r["qc"].get("prenormalised_submission"),
            n_doublets_flagged=r["qc"].get("n_doublets_flagged"),
            compartments_present=";".join(r.get("compartments_present", [])),
            n_compartments=len(r.get("compartments_present", [])),
            immune_subsets_present=";".join(sorted(
                k for k in r.get("immune_subset_counts", {}) if k != "non_immune")),
            author_annotation_column=r.get("author_column") or "",
            author_vs_marker_agreement=(None if r.get("author_vs_marker_agreement") is None
                                        else round(float(r["author_vs_marker_agreement"]), 4)),
            low_confidence_fraction=r.get("low_confidence_fraction"),
            panel_genes_present=r.get("panel_n_present"),
            panel_genes_missing=";".join(r.get("panel_missing", [])),
            file=os.path.relpath(r["file"], C),
            file_mb=round(r.get("bytes", 0) / 1e6, 1),
            source_url=r.get("source", ""),
            date_processed=datetime.date.today().isoformat(),
        ))
    man = pd.DataFrame(rows).sort_values("accession")
    man.to_csv(f"{C}/MANIFEST.csv", index=False)
    covdf = pd.DataFrame(cov_rows).set_index("accession").sort_index()
    covdf = covdf[SC.PANEL_SYMBOLS]
    covdf.to_csv(f"{C}/panel_coverage.csv")
    return man, covdf, recs


def report(man, covdf, recs):
    L = []
    w = L.append
    w("# Project H — single-cell / single-nucleus / spatial cache: QC report")
    w("")
    w(f"Generated {datetime.date.today().isoformat()}. "
      f"{len(man)} datasets, {int(man.n_cells_post_qc.sum()):,} cells/spots after QC "
      f"(from {int(man.n_cells_pre_qc.sum()):,} loaded), "
      f"{int(man.n_samples.sum())} libraries.")
    w("")
    w("## Method")
    w("")
    w("Every submission was converted to `.h5ad` with raw counts in `.layers['counts']` "
      "(where the authors supplied counts), log1p(CP10K) in `.X`, and the authors' own "
      "annotation preserved verbatim under `obs['author_celltype']` / "
      "`obs['author_celltype_coarse']` (and `meta_*` for the clinical columns).")
    w("")
    w("QC: cells with <200 detected genes or >20% mitochondrial counts (>5% for "
      "single-nucleus data, >30% for Visium spots) were removed, then genes detected in "
      "<3 cells. Doublets were flagged per library with scanpy's Scrublet "
      "(`obs['predicted_doublet']`, `obs['doublet_score']`) and are **flagged, not removed**, "
      "so later analyses can choose. Three submissions ship log-normalised matrices rather "
      "than counts; for those, normalisation and doublet detection were skipped and this is "
      "recorded in the manifest.")
    w("")
    w("Compartment calling: Leiden clustering (resolution 1.0) on the top 2000 HVGs, then "
      "every marker gene standardised across cells, averaged within a signature, and averaged "
      "within a cluster; each cluster takes the signature it is most enriched for. Clusters "
      "with no positive marker evidence fall back to the majority per-cell argmax and are "
      "marked `cellwise_fallback` in `obs['compartment_confidence']`. Markers: "
      "EPCAM/KRT/UPK/PSCA (urothelial_tumour), COL1A1/COL1A2/DCN/LUM/PDGFRA/PDGFRB/FAP plus "
      "mural ACTA2/RGS5/MYH11 (fibroblast_CAF), PECAM1/VWF/CDH5/CLDN5 (endothelial), "
      "LYZ/CD68/ITGAM/CD14/C1QA-C/CSF1R (myeloid), CD3D/CD3E/CD2/TRAC/IL7R/NKG7/GNLY (T_NK), "
      "MS4A1/CD79A/CD79B/BANK1/MZB1/DERL3 (B_plasma; secreted Ig deliberately excluded as "
      "ambient-prone), TPSAB1/TPSB2/CPA3/MS4A2/KIT (mast).")
    w("")
    w("Author-vs-marker agreement is the fraction of cells whose author label maps to the "
      "same compartment as the marker call, over cells whose author label could be mapped. "
      "The full cross-tabulation for each dataset is in `_qc/<GSE>_author_vs_marker.csv`; "
      "disagreements are recorded there, not overridden.")
    w("")
    w("## Immune subclustering")
    w("")
    w("Myeloid and T/NK compartments were re-clustered independently and labelled with the "
      "same enrichment rule:")
    w("")
    for k, v in SC.MYELOID_SUBSETS.items():
        w(f"- **{k}** — {', '.join(v)}")
    for k, v in SC.TNK_SUBSETS.items():
        w(f"- **{k}** — {', '.join(v)}")
    w("")
    w("Macrophage polarisation lean is the difference of two scores stored per myeloid cell, "
      "`score_M1_like` (" + ", ".join(SC.POLARISATION["M1_like"]) + ") minus `score_M2_like` (" +
      ", ".join(SC.POLARISATION["M2_like"]) + "), discretised into M1_leaning / intermediate / "
      "M2_leaning in `obs['polarisation_lean']`.")
    w("")
    w("## Panel coverage")
    w("")
    w("Presence of each of the 24 panel genes in `var_names` per dataset "
      "(full matrix in `panel_coverage.csv`):")
    w("")
    nmiss = covdf.sum(axis=0)
    never = [g for g in covdf.columns if nmiss[g] == 0]
    always = [g for g in covdf.columns if nmiss[g] == len(covdf)]
    w(f"- present in every dataset ({len(always)}/24): {', '.join(always) if always else 'none'}")
    for g in covdf.columns:
        if 0 < nmiss[g] < len(covdf):
            absent = list(covdf.index[covdf[g] == 0])
            w(f"- **{g}** absent from: {', '.join(absent)}")
    if never:
        w(f"- absent everywhere: {', '.join(never)}")
    w("")
    w("## Per-dataset")
    w("")
    for r in sorted(recs, key=lambda x: x["accession"]):
        g = r["accession"]
        q = r["qc"]
        w(f"### {g}")
        w("")
        w(f"- modality: {r.get('modality')}; libraries: {r.get('n_samples')}; "
          f"source: {r.get('source')}")
        w(f"- input: {r.get('files')}")
        w(f"- cells {r['n_cells_loaded']:,} loaded → {r['n_cells_final']:,} after QC "
          f"({r['n_cells_loaded'] - r['n_cells_final']:,} removed); "
          f"{q.get('n_genes_post'):,} genes retained")
        w(f"- median {q.get('median_genes'):.0f} genes and {q.get('median_counts'):.0f} counts "
          f"per cell, median {q.get('median_pct_mt'):.2f}% mitochondrial; "
          f"thresholds ≥{q.get('min_genes')} genes, ≤{q.get('max_pct_mt')}% mt")
        nd = q.get("n_doublets_flagged")
        w(f"- doublets flagged: " + ("not run (pre-normalised submission)" if nd == -1 or
          q.get("prenormalised_submission") else f"{nd:,} "
          f"({100 * nd / max(r['n_cells_final'], 1):.1f}%)"))
        w(f"- Leiden clusters: {r.get('n_leiden')}; compartments: " +
          ", ".join(f"{k} {v:,}" for k, v in sorted(r.get("compartment_counts", {}).items(),
                                                    key=lambda kv: -kv[1])))
        cc = r.get("compartment_confidence", {})
        if cc:
            w("- call confidence: " + ", ".join(f"{k} {v:,}" for k, v in
              sorted(cc.items(), key=lambda kv: -kv[1])) +
              " (`obs['compartment_confidence']`; `low_margin` = positively enriched but a "
              "narrow win, `no_marker_evidence` = left unassigned)")
        ac = r.get("author_column")
        if r.get("author_vs_marker_agreement") is not None and not (
                isinstance(r["author_vs_marker_agreement"], float) and
                np.isnan(r["author_vs_marker_agreement"])):
            w(f"- author annotation `{ac}` vs marker call: "
              f"**{float(r['author_vs_marker_agreement']):.1%} agreement** over "
              f"{r.get('author_n_mapped', 0):,} mappable cells "
              f"(cross-tab: `_qc/{g}_author_vs_marker.csv`)")
            un = r.get("author_labels_unmapped") or []
            if un:
                w(f"  - author labels that do not map onto the seven compartments: "
                  f"{', '.join(un[:12])}")
        else:
            w("- no usable author cell-type annotation in the submission; marker call only")
        isub = r.get("immune_subset_counts", {})
        if isub:
            w("- immune subsets: " + ", ".join(f"{k} {v:,}" for k, v in
              sorted(((k, v) for k, v in isub.items() if k != "non_immune"), key=lambda kv: -kv[1])))
        pol = r.get("polarisation_counts")
        if pol:
            w("- macrophage/TAM polarisation lean: " +
              ", ".join(f"{k} {v:,}" for k, v in sorted(pol.items(), key=lambda kv: -kv[1])))
        if r.get("region_counts_by_section"):
            for s, cnt in r["region_counts_by_section"].items():
                w(f"- section {s}: " + ", ".join(f"{k} {v}" for k, v in sorted(cnt.items())))
        w(f"- panel genes present: {r.get('panel_n_present')}/24" +
          (f"; missing: {', '.join(r.get('panel_missing', []))}" if r.get("panel_missing") else ""))
        if g in MODALITY_NOTE:
            w(f"- note: {MODALITY_NOTE[g]}")
        for line in r.get("log", []):
            w(f"- log: {line}")
        w(f"- file: `{os.path.relpath(r['file'], C)}` ({r.get('bytes', 0) / 1e6:.0f} MB); "
          f"re-opened and verified: {r['reopened']}")
        w("")
    open(f"{C}/QC_report.md", "w").write("\n".join(L))
    return f"{C}/QC_report.md"
```
