## Supplementary material for "Mechanosensing machinery in human bladder tumors is a myeloid program": Analysis code: sc_pipeline.py

```
"""Project H -- single-cell track driver: load -> QC -> compartments -> immune subsets -> h5ad."""
import os, json, time, gc, traceback
import numpy as np, pandas as pd
import matplotlib
matplotlib.use("Agg")
import matplotlib.pyplot as plt
import scanpy as sc
import sc_common as SC

C = SC.CACHE
QCDIR = C + "/_qc"
os.makedirs(QCDIR, exist_ok=True)


def qc_plot(adata, gse, qc):
    fig, axes = plt.subplots(1, 4, figsize=(17, 3.4))
    axes[0].hist(np.log10(adata.obs.total_counts + 1), bins=60, color="#4C72B0")
    axes[0].set_xlabel("log10 total counts"); axes[0].set_ylabel("cells")
    axes[1].hist(adata.obs.n_genes_by_counts, bins=60, color="#55A868")
    axes[1].set_xlabel("genes per cell")
    axes[2].hist(adata.obs.pct_counts_mt, bins=60, color="#C44E52")
    axes[2].set_xlabel("% mitochondrial")
    vc = adata.obs["compartment"].value_counts()
    axes[3].barh(vc.index.astype(str), vc.values, color="#8172B2")
    axes[3].set_xlabel("cells"); axes[3].set_title("compartment")
    fig.suptitle(f"{gse}  n={adata.n_obs} cells after QC "
                 f"(pre {qc['n_cells_pre']}), {adata.obs['sample'].nunique()} samples")
    fig.tight_layout()
    fig.savefig(f"{QCDIR}/{gse}_qc.png", dpi=150)
    plt.close(fig)


SPATIAL_REGIONS = {
    "tumour_nest": ["EPCAM", "KRT5", "KRT8", "KRT18", "KRT19", "KRT13", "KRT17", "UPK1A",
                    "UPK1B", "UPK2", "UPK3A", "PSCA", "CDH1", "S100P", "KRT7"],
    "stroma": ["COL1A1", "COL1A2", "COL3A1", "DCN", "LUM", "POSTN", "FN1", "SPARC",
               "PDGFRB", "ACTA2", "TAGLN", "MYH11", "DES"],
    "immune_infiltrated": ["PTPRC", "CD3D", "CD2", "CD8A", "MS4A1", "CD79A", "IGKC", "JCHAIN",
                           "LYZ", "CD68", "C1QA", "CXCL9", "CCL19", "CCL21"],
    "other": ["HBB", "HBA1", "HBA2", "MT1X", "MT2A", "NEAT1", "MALAT1"],
}


def process_spatial(gse, loader, res=1.0, min_genes=200, seed=0):
    """Visium sections: QC -> normalise -> cluster -> region label, spot coordinates kept."""
    t0, log = time.time(), []
    rec = {"accession": gse}
    adata, meta = loader()
    rec.update({k: v for k, v in meta.items() if k != "author_col"})
    rec["n_spots_loaded"] = int(adata.n_obs)
    rec["n_sections"] = int(adata.obs["sample"].nunique())
    cov = SC.panel_coverage(adata)
    rec["panel_present"] = sorted([k for k, v in cov.items() if v])
    rec["panel_missing"] = sorted([k for k, v in cov.items() if not v])
    rec["panel_n_present"] = len(rec["panel_present"])

    if "in_tissue" in adata.obs:
        n_out = int((adata.obs["in_tissue"].astype(int) == 0).sum())
        adata = adata[adata.obs["in_tissue"].astype(int) == 1].copy()
        log.append(f"{gse}: dropped {n_out} spots outside tissue")
    adata, qc = SC.standard_qc(adata, "sample", is_nucleus=False, min_genes=min_genes,
                               max_pct_mt=30.0, doublets=False, tag=gse, log=log)
    rec["qc"] = qc
    # Each section is clustered and labelled on its own: without integration a joint
    # clustering is confounded with section, and every section collapses to one region.
    adata.obs["leiden"] = ""
    adata.obs["region"] = ""
    adata.obs["region_confidence"] = ""
    zs, used = [], {}
    for s in adata.obs["sample"].astype(str).unique():
        idx = adata.obs_names[adata.obs["sample"].astype(str) == s]
        sub = adata[idx].copy()
        SC.cluster(sub, res=res, n_top=2000, seed=seed)
        SC.score_sets(sub, SPATIAL_REGIONS, "score_region_")
        z, used = SC.assign_by_cluster(sub, SPATIAL_REGIONS, "leiden", "region")
        z.index = [f"{s}_{i}" for i in z.index]
        zs.append(z)
        adata.obs.loc[idx, "leiden"] = s + "_" + sub.obs["leiden"].astype(str)
        adata.obs.loc[idx, "region"] = sub.obs["region"].values
        adata.obs.loc[idx, "region_confidence"] = sub.obs["region_confidence"].values
        for k in SPATIAL_REGIONS:
            adata.obs.loc[idx, f"score_region_{k}"] = sub.obs[f"score_region_{k}"].values
        del sub
    pd.concat(zs).to_csv(f"{QCDIR}/{gse}_region_enrichment.csv")
    rec["n_leiden"] = int(adata.obs["leiden"].nunique())
    rec["region_markers_used"] = {k: int(v) for k, v in used.items()}
    rec["clustering"] = "per-section Leiden (no cross-section integration)"
    adata.obs["compartment"] = adata.obs["region"]          # keeps qc_plot/manifest uniform
    adata.obs["compartment_confidence"] = adata.obs["region_confidence"]
    rec["compartment_confidence"] = {k: int(v) for k, v in
                                     adata.obs["region_confidence"].value_counts().items()}
    rec["low_confidence_fraction"] = round(float(
        (adata.obs["region_confidence"] != "high").mean()), 4)
    rec["region_counts"] = {k: int(v) for k, v in adata.obs["region"].value_counts().items()}
    rec["region_counts_by_section"] = {
        s: {k: int(v) for k, v in g["region"].value_counts().items()}
        for s, g in adata.obs.groupby("sample", observed=True)}
    rec["compartments_present"] = sorted(rec["region_counts"])
    rec["compartment_counts"] = rec["region_counts"]
    rec["has_spatial_coords"] = "spatial" in adata.obsm
    qc_plot(adata, gse, qc)

    fig, axes = plt.subplots(1, rec["n_sections"], figsize=(4.2 * rec["n_sections"], 4.2))
    axes = np.atleast_1d(axes)
    cols = {"tumour_nest": "#C44E52", "stroma": "#55A868",
            "immune_infiltrated": "#4C72B0", "other": "#BBBBBB", "unassigned": "#333333"}
    for ax, (s, g) in zip(axes, adata.obs.groupby("sample", observed=True)):
        xy = adata[g.index].obsm["spatial"]
        ax.scatter(xy[:, 0], -xy[:, 1], s=6,
                   c=[cols.get(r, "#999999") for r in g["region"]])
        ax.set_title(f"{s} (n={len(g)})"); ax.set_xticks([]); ax.set_yticks([])
    hs = [plt.Line2D([], [], marker="o", ls="", color=v, label=k) for k, v in cols.items()]
    axes[-1].legend(handles=hs, fontsize=7, loc="upper right")
    fig.suptitle(f"{gse} Visium region calls")
    fig.tight_layout(); fig.savefig(f"{QCDIR}/{gse}_regions.png", dpi=150); plt.close(fig)

    out = f"{C}/{gse}/{gse}_processed.h5ad"
    rec["file"] = out
    rec["bytes"] = SC.finalize(adata, out, dict(gse=gse, **{k: str(v) for k, v in meta.items()}))
    rec["n_cells_final"] = int(adata.n_obs)
    rec["n_cells_loaded"] = rec["n_spots_loaded"]
    rec["n_samples"] = rec["n_sections"]
    rec["author_vs_marker_agreement"] = None
    rec["log"] = log
    rec["seconds"] = round(time.time() - t0, 1)
    with open(f"{QCDIR}/{gse}_record.json", "w") as f:
        json.dump(rec, f, indent=1, default=str)
    return rec


def process(gse, loader, res=1.0, do_immune=True, min_genes=200, seed=0):
    t0 = time.time()
    log = []
    rec = {"accession": gse}
    adata, meta = loader()
    rec["n_cells_loaded"] = int(adata.n_obs)
    rec["n_genes_loaded"] = int(adata.n_vars)
    rec["n_samples"] = int(adata.obs["sample"].nunique())
    rec.update({k: v for k, v in meta.items() if k != "author_col"})

    cov = SC.panel_coverage(adata)
    rec["panel_present"] = sorted([k for k, v in cov.items() if v])
    rec["panel_missing"] = sorted([k for k, v in cov.items() if not v])
    rec["panel_n_present"] = len(rec["panel_present"])

    adata, qc = SC.standard_qc(adata, "sample", is_nucleus=meta["is_nucleus"],
                               min_genes=min_genes, tag=gse, log=log)
    rec["qc"] = qc
    adata.uns["gse"] = gse
    SC.cluster(adata, res=res, seed=seed)
    rec["n_leiden"] = int(adata.obs["leiden"].nunique())
    used, zc = SC.compartment_call(adata)
    zc.to_csv(f"{QCDIR}/{gse}_compartment_enrichment.csv")
    rec["compartment_markers_used"] = {k: int(v) for k, v in used.items()}
    rec["compartment_counts"] = {k: int(v) for k, v in
                                 adata.obs["compartment"].value_counts().items()}
    rec["compartments_present"] = sorted(rec["compartment_counts"])
    rec["compartment_confidence"] = {k: int(v) for k, v in
                                     adata.obs["compartment_confidence"].value_counts().items()}
    rec["low_confidence_fraction"] = round(float(
        (adata.obs["compartment_confidence"] != "high").mean()), 4)

    ac = meta.get("author_col")
    rate, tab = SC.agreement(adata, ac)
    rec["author_column"] = meta.get("author_column_name", ac)
    rec["author_vs_marker_agreement"] = rate
    if tab is not None and len(tab):
        tab.to_csv(f"{QCDIR}/{gse}_author_vs_marker.csv")
        off = tab.copy()
        np.fill_diagonal(off.values[:, [list(off.columns).index(i) if i in off.columns else 0
                                        for i in off.index]], 0)
        rec["author_vs_marker_table"] = f"{gse}_author_vs_marker.csv"
        rec["author_n_mapped"] = int((adata.obs["author_compartment"].astype(str) != "unassigned").sum())
        rec["author_labels_unmapped"] = sorted(set(
            adata.obs.loc[adata.obs["author_compartment"].astype(str) == "unassigned", ac]
            .astype(str).unique()))[:40]
    if do_immune:
        rec["immune"] = SC.immune_subsets(adata, log=log, seed=seed)
        rec["immune_subset_counts"] = {k: int(v) for k, v in
                                       adata.obs["immune_subset"].value_counts().items()}
        if "polarisation_lean" in adata.obs:
            rec["polarisation_counts"] = {k: int(v) for k, v in
                                          adata.obs["polarisation_lean"].value_counts().items()}
    qc_plot(adata, gse, qc)
    out = f"{C}/{gse}/{gse}_processed.h5ad"
    rec["file"] = out
    rec["bytes"] = SC.finalize(adata, out, dict(gse=gse, **{k: str(v) for k, v in meta.items()}))
    rec["n_cells_final"] = int(adata.n_obs)
    rec["log"] = log
    rec["seconds"] = round(time.time() - t0, 1)
    with open(f"{QCDIR}/{gse}_record.json", "w") as f:
        json.dump(rec, f, indent=1, default=str)
    del adata
    gc.collect()
    return rec
```
